# Late-life acceleration of liver ageing signatures is largely a change in myeloid content: implications for intervention readouts

**DOI:** 10.64898/2026.12.07.771890

**Authors:** Juehua Yu, Bang Fang, Shuai Zhou, Meng Liu, Chenghai Zhang, Yu-nan Li, Ying Li, Xia Ling, Hongjin Wu

## Abstract

Liver ageing signatures are used as readouts of lifespan interventions, but whether they report change within cells or in the cell mix is rarely tested. Re-analysing 16 public liver datasets, we found that ageing programmes steepen late, at 18-21 months in mice and at the oldest ages sampled in one disease-adjusted human cohort, where the bend was not detected in normal controls alone. Twenty mostly myeloid genes accelerated late in both species; the list comes from one cohort and is used here as a worked case. In a mouse single-nucleus dataset a direct decomposition placed at most 22% of its rise within cell types, and the myeloid rise was present in absolute nuclear counts. The published 2026 liver signatures behaved the same way over their late segment, though not over their full age span. Across 44 intervention arms the score moved with a myeloid marker score (slope +0.97), as their coupling in control animals predicts. Adjusting for that coupling removed or reversed the point estimate in 17 arms, and in 9 to 19 across its 95% interval; three lifespan-extending rapamycin arms in females remain reversed throughout. With three animals per sex per arm only 4 of 44 unadjusted intervals exclude zero, so the adjustment locates the apparent response in the cell mixture rather than showing it absent. Coupling to myeloid content ranged from about zero to unity across five signatures scored in the same controls, so composition loading is a property of the particular list. No rise was detected in healthy human nuclei, and a 22-gene declining arm fell within hepatocytes, with restoration above 25-30% excluded. Such readouts should report composition, the sexes separately, and the timing and later slope of the bend.

## 1. Introduction

Ageing signatures, gene sets and scores derived from age-related molecular change, are widely used. They serve as biomarker panels that estimate transcriptomic age and as a starting point for finding interventions that support healthy ageing [1]. They are also used to judge lifespan-extending interventions. Signatures of lifespan extension were built to screen candidate compounds [2], and interventions were shown to counteract ageing patterns across species [3]. The most recent synthesis combines ageing, lifespan-shortening models and longevity interventions into transcriptomic clocks of age and expected mortality [4]. In liver, biomarkers were sought early to monitor interventions proposed to alter ageing [5]. A bulk signature, however, does not show which cells account for the change or when the change happens. Hepatic macrophage numbers rise in aged liver, counted directly. Immunolabelling of rodent liver finds more macrophages per microscope field in old animals than in young ones, for markers of both polarisation states and without a shift between them[68, 69]. What has not been established is the shape of that accumulation over age, and the shape is what a signature reports when it is used as a readout.

In this study we take one such signature, derived from public data by the procedure in common use, and ask how far its readings diverge: whether its late rise is change inside cells or a change in the cell mixture, and whether the same reading governs what it reports when it is used to judge an intervention. We put both questions to the published liver signatures as well.

At programme level the literature is large and consistent. Censuses and meta-analyses agree that inflammatory and interferon programmes rise with age, while oxidative-phosphorylation and metabolic programmes fall [1, 5–8]. This pattern matches two hallmarks of ageing, chronic inflammation and mitochondrial dysfunction [9], and both are documented in liver [10]. Inflammatory responses are induced with age across mouse tissues [11]. Myeloid cells accumulate in the ageing liver, partly through recruitment [12], and take on new states [13], and periportal hepatocytes lose mitochondrial fitness [14]. In a companion harmonised re-analysis, the liver ageing multi-omics record was re-scored with fixed definitions, a direction was called only when its confidence interval excluded zero, and ten programmes were tested for replication. Methylation gains at developmental loci predominated, and inflammation, interferon signalling and the oxidative-phosphorylation decline were supported where the data allowed a test. Like most of the literature, these results rest on a linear estimand, either an average rate per unit of age or a young-versus-old contrast.

Three features of this literature complicate its interpretation. First, levels cannot be compared across studies. Platform, normalisation, age span and units differ, so an effect size from one dataset does not transfer to another, and the first cross-platform meta-analysis discarded effect sizes for this reason [7]. Second, bulk signal mixes two kinds of biology. A rising bulk trajectory can mean more transcript per cell or more of the cells that express it. Immune compartments in liver expand with age while the hepatocyte fraction falls [13, 15]. In brain, the one direct quantification attributed most age-related expression change to composition [16], whereas in liver the question has been posed but not resolved gene by gene [17]. Third, linear summaries hide timing. Human ageing is usually modelled linearly, but shorter-lived organisms show nonlinear responses [18], trajectories differ in onset and amplitude [8], and plasma proteome profiles change in waves [19]. A slope averages flat and steep segments, and a young-versus-old contrast cannot locate a change. Nonlinear methods have their own risk, because smoothers can produce waves that valid permutation tests do not support [20].

Here we compared studies through unit-free shape features: the direction of change, the position of the bend as a fraction of the sampled age range (relative age, as in cross-species methylation clocks [21]) and the steepening after the bend. Knots were treated as censored lower bounds, and bends were tested by permutation against a linear null. We asked three questions. First, do the age relations of the replicated programmes bend, and if so, do they bend in the same way across datasets? Second, do mouse and human liver share genes whose expression accelerates late in life when judged on these features? On linear effects the two species barely agree (per-gene ρ = +0.18). Third, is the late rise of these genes a change within cells or a change in cell composition? We found that the late rise of the shared candidate signature is largely a change in myeloid content, by which we mean the share of the tissue’s transcriptome contributed by myeloid cells rather than their number per unit of liver. This finding has two consequences for intervention studies. Because the signature moves with myeloid markers by construction, intervention effects need to be read against measured composition and reported by sex. In addition, the declining arm of the signature changes mostly within hepatocytes, and the interventions we examined did not restore it. From the shape analysis we derive a proposal for judging claims to slow ageing by the timing and slope of the bend. We also state a falsifiable prediction for an exact-age cohort, a prospective test in a field that has mostly validated signatures retrospectively [22].

## 2. Methods

### 2.1 Input resource

All analyses started from the frozen outputs of the companion harmonised re-analysis (see Data and code availability), and no raw data were re-pooled. That re-analysis assembled a census of the published liver ageing multi-omics record (66 dataset accessions from 44 studies) and fixed ten programme definitions before scoring. They are G1, immune/inflammatory response (up); G2, predominance of methylation gains; G3, oxidative phosphorylation (down); G4, complement and coagulation (up); G5, broad metabolic processes (down); G6, interferon response, type I (G6α) and type II (G6γ) (up); G7, unfolded-protein response/ER stress (up); G8, methylation gain at developmental genes; G9, Wnt-signalling epigenetic involvement (no direction); and G10, which was untestable. It scored 37 datasets into 319 programme-by-dataset cells, each an age effect with a 95% confidence interval. A gene-level pass scored the same definitions per gene in 30 datasets (149,020 gene-by-dataset rows), using a strict reciprocal 1:1 ortholog map (68,376 pairs). A correction to the identifier mapping of two proteome datasets was applied throughout. It changed one programme tally and no verdict. Where models were refitted here, per-sample scores were rebuilt with the frozen pipeline, and each rebuilt cell reproduced its frozen linear effect (|Δ| < 0.02).

#### Analysis governance

The definitions, scoring and direction calls of the companion re-analysis were fixed before scoring, and we refer to them as frozen. All analyses in this paper were specified and run afterwards, and none changed a frozen cell, verdict or definition. We call a rule of this paper pre-specified when it was fixed before the analysis it governs was run. For several rules, including the composition rules, this was after exploratory results had been seen. Three rule sets fixed after their results were seen (the composition rules, the optimisation thresholds and the 0.5 reference value in Section 3.5) are labelled post hoc where they are used (Supplementary Section S1.1). Supplementary Table S1 lists, for each headline number, the rule that produced it and its value under the rule as first specified.

### 2.2 Trajectory shape at programme level

For each dataset with exact ages or at least three distinct age values, we fitted every dataset-by-programme cell with a linear age model and with a continuous one-knot piecewise (hinge) model [23]. The knot was chosen by grid search over interior age quantiles, or over age-group ranks for grouped ages, and the two fits were compared by an F-test. Nominally significant cells were re-tested by 1,000 permutations of the age labels, re-selecting the knot in each permutation [24–26]. Supported cells were also tested by Freedman–Lane permutation [27] (10,000 permutations of linear-model residuals), whose null is a straight line. Because the hinge-versus-line F does not change when a linear function of age is added to the scores, the two schemes give nearly identical p values (Table S2), and we report the Freedman–Lane values. Neither scheme allows for variance shared within an age group. In grouped-age designs, where an age group can also be a harvest or processing cohort, a group-level departure from a line cannot be distinguished from a bend (Section 3.1). Non-linearity of a programme was called replicated when supported cells occurred in at least two independent datasets, and each supported cell was classified by the shape of its two segments. Sixteen datasets and 88 cells qualified (Supplementary Sections S1.2 and S2).

For display, four supported cells (mouse GSE314817 [28] G4; mouse single-nucleus GSE328206 [29] G7; mouse GSE132040 [8] G6α; human GSE61260 [30] G6α) were placed on a common relative-age scale (age divided by the dataset’s maximum age) and fitted with a single hinge. The same was done for all seven programmes in the two exact-age human expression datasets (GSE61260, n = 134; GSE107037 [31], n = 33).

### 2.3 Gene-level trajectory fits and the strict (BH) rule

In the three expression datasets with exact, well-spread ages and adequate size (GSE314817, GSE132040 and GSE61260), every gene was fitted with the same linear-versus-hinge comparison, with knots at interior age quantiles {0.25, 0.33, 0.5, 0.67, 0.75}. An accelerator was defined before fitting as a gene with hinge q < 0.05 (Benjamini–Hochberg within dataset), segment slopes of the same sign and a steeper post-knot segment. Other shape classes and the enrichment tests are described in Supplementary Section S1.3.

### 2.4 The trend rule: unit-free features, calibration and concordance

Raw slopes were not compared across datasets. Instead we used three unit-free features of each gene’s hinge fit: direction, relative knot (best knot divided by the dataset’s maximum age) and steepening ratio (post-knot over pre-knot slope, defined only where the pre-knot slope exceeds the dataset’s noise floor). A gene was called a trend accelerator if its hinge F-test had nominal p < 0.05, its two segments had the same sign and the second segment was steeper. Because this rule is uncorrected, we measured its false-positive content against two nulls. Age-label permutation estimates false positives among genes with no age association, and a list was considered count-certified when its observed count was extreme against this null. A linear benchmark, in which each gene follows its own linear fit plus resampled residuals, estimates how often linear trends are called bends (Section 2.9). The mouse set is the union of trend accelerators in the two mouse datasets, and the human set is the GSE61260 list. Cross-species concordance was tested on the direction-matched overlap of 1:1 orthologs, against the no-association expectation, against the linear benchmark generated in both species and against gene sets matched for myeloid specificity (Section 2.9).

### 2.5 Key-gene tiers and candidate pools

A tiering rule fixed before the table was generated selected 339 key genes from the trend outputs. These comprise a shape-consistency core (Tier A; mouse trend accelerators whose 1:1 human ortholog accelerates in the same direction), a mouse-replicated tier and an anchor-strong tier. From these genes we drew two candidate pools (mouse, 159 genes; human, 110; 49 shared), scored each gene on three bend axes per species and ranked genes by whether they passed at least two of the three. The thresholds and the two-of-three rule were set after the optimisation results had been seen and are post hoc. The 20 genes that pass in both species (intersection-20) and the 12 core genes are the 32 genes judged by the composition test. Box 1 lists all sets, and definitions are given in Supplementary Sections S1.5, S3 and S4.

#### Box 1.

**Gene sets used in this paper**

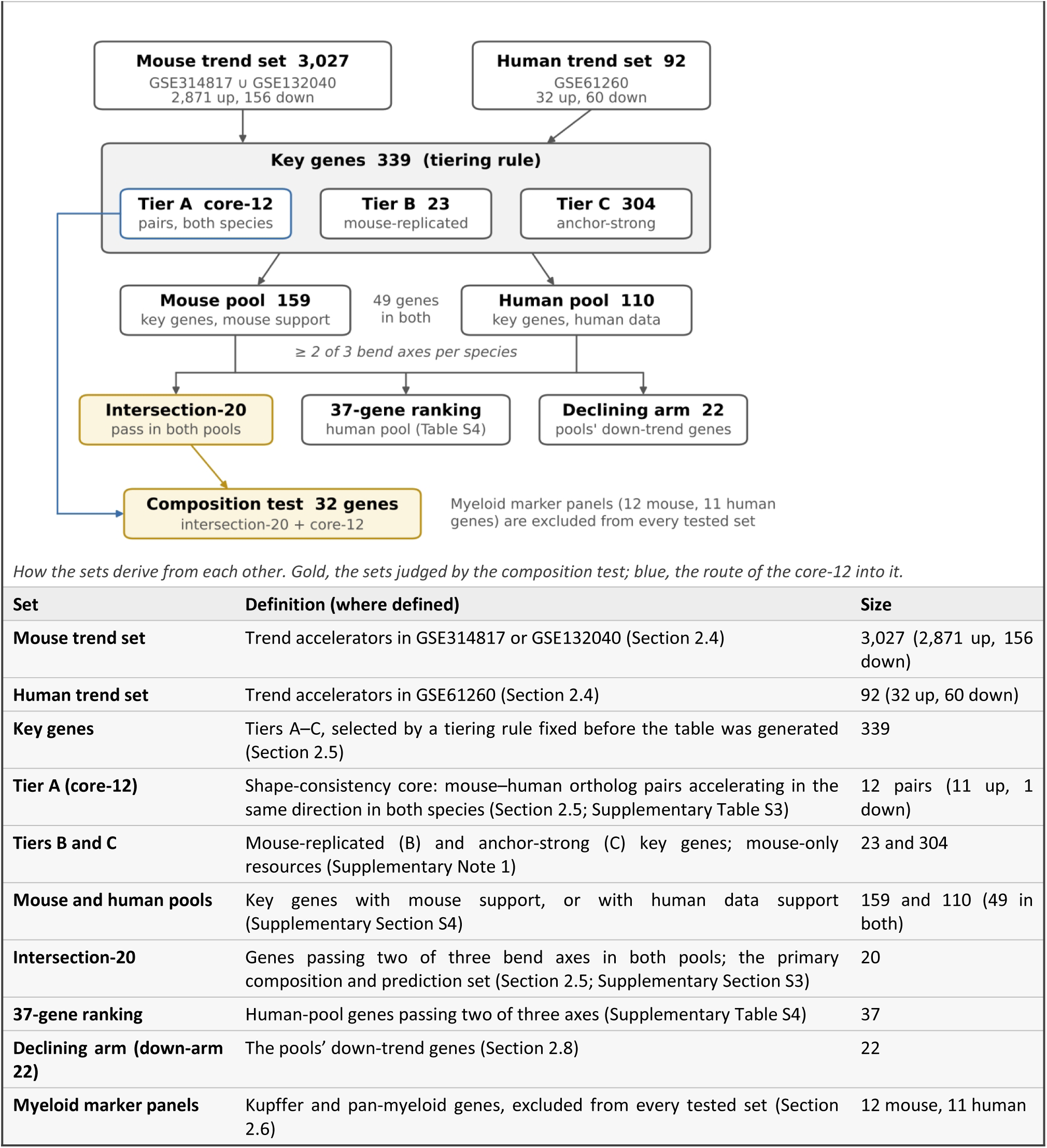

### 2.6 The composition test

The composition test asks whether a bulk late-life bend reflects expression change inside cells or a change in cell mix. Its rules were fixed on 3 December 2026, after the exploratory composition results had been seen. We used two lines of evidence, with the mouse arm primary. Line 1 (within cells) used GSE328206, which comprises C57BL/6JN mice from the NIA intramural colony in five age groups (11–15, 53, 80–82, 105 and 121–122 weeks; n = 8 per group, four per sex), processed in two batches that are not aligned with age group. We built per-animal pseudobulk profiles for each cell type in the depositors’ annotation (counts summed, then CPM, then log1p; at least 10 nuclei per animal and cell type) and estimated each gene’s within-compartment slope on age-group rank. Line 2 (bulk adjustment) refitted each gene’s hinge in GSE314817 with a myeloid marker score as a covariate. This score is the mean z-score over a Kupffer/pan-myeloid panel that excludes every tested gene, and it reflects total myeloid content with greater weight on Kupffer cells. A gene was called intrinsic when both lines were positive (line 2 was positive when the bend survived adjustment with less than 50% attenuation of F), composition when both lines were negative with at least 50% attenuation, mixed when the lines disagreed, and indeterminate otherwise. In the first, pre-specified version, line 1 was evaluated in Kupffer cells. Under the carrier rule, which was adopted after those results had been seen and is used for the results reported here, line 1 is evaluated in each gene’s carrier compartment, defined as the compartment with the highest mean expression per nucleus. This is not necessarily the compartment that contributes most of the gene’s bulk RNA. Because line 2 uses GSE314817, whose age axis is also its harvest-batch axis (Section 3.1), every verdict shares that limitation. We describe a gene as flat within cells only when the within-cell 95% interval excludes the whole-liver magnitude and includes zero. ‘Recruited’ refers to the annotated non-resident myeloid population and does not imply a particular origin. The human arm (GSE61260) was used as corroboration only.

A direct decomposition complemented the verdicts. Whole-liver pseudobulk CPM equals Σ s_k·e_k over compartments, where s_k is the share of the animal’s UMIs in compartment k and e_k is the within-compartment CPM. Counterfactual pseudobulks that hold e_k, or s_k, at the means of the youngest group split each score’s change across age-group rank into a composition term, a within-compartment term and their interaction, with 2,000 age-stratified animal bootstraps. The estimand (the rank slope, with the hinge increment at the middle group as a secondary estimand) and the decision rule (composition dominant if the upper 95% limit of the within-compartment share is below 50%) were fixed before the decomposition was run. Full rules and worked examples are given in Supplementary Sections S1.6 and S5. To separate the two compositional channels, the same counterfactual was run twice more, moving only the myeloid shares with the hepatocyte share held at its youngest-group mean, and moving only the hepatocyte share with the myeloid shares held at theirs, with the remaining compartments renormalised so that shares sum to one. Where a single-channel counterfactual is undefined, because the moved and held shares sum to more than one, the held shares were scaled down proportionally under the same closure convention, and the analysis was also run restricted to the animals for which the literal counterfactual is defined. The two channels do not partition the composition term, because the shares are closed, so their sum differs from 100% and the difference is reported as an overlap. The channel estimates used the same 2,000 age-stratified animal resamples, and the published composition term was reproduced exactly before the channels were reported.

Further analyses of the same frozen outputs (programme co-movement, cell-type localisation, a pooled linear backbone fitted within estimand classes, and boundary analyses of cross-species slope concordance, methylation–expression coupling, methylation-layer shapes, moderator meta-regression and a ratio/contrast test) are described in Supplementary Section S6 and reported in Supplementary Section S7.

### 2.7 Statistics and governance

All tests were two-sided, effect sizes are reported with p values, and nominal and adjusted values are labelled. Permutation p values at the 1,000- and 10,000-permutation floors are written as p ≤ 0.001 and p ≤ 0.0001. Multiplicity was handled within families, using Benjamini–Hochberg correction across census cells and within each dataset’s gene family, calibration for the trend rule, a permutation null for the verdict ensemble and Bonferroni correction within stated intervention families. No family-wise error rate is defined across families. All numbers were generated by code from the deposited outputs. Claude (Anthropic) and Muse (Meta) were used for code development, data analysis and statistical analysis. All analytical decisions were made, and all outputs were checked, by the authors (see Declarations).

### 2.8 Intervention-response analysis (exploratory)

This analysis was exploratory and post hoc. We computed the frozen scores (intersection-20, core-12, the 37-gene ranking, the myeloid marker score, G3 and the 22-gene declining arm) in three intervention datasets that were not used for discovery. These were GSE131754 [2] (lifespan interventions with matched littermate controls; n = 3 per group), GSE48333 [32] (rapamycin from 4 months, sampled at 25 months) and GSE292884 [4] (the 2026 ITP liver series, sampled at 22–23 months; old controls, n = 24 per sex; compound arms, n = 3 per sex). Scores are z-scores against the controls of each stratum, and effects are treated-minus-control differences (Δ). The composition-adjusted effect is Δ_adj = Δ − β·Δ_myeloid, with β estimated across the young and old controls of the stratum. It is an adjusted estimate and does not partition the signal. For the declining arm, β was estimated separately in old controls alone and in young and old controls together. In GSE292884, each compound was classified as lifespan-extending, neutral or detrimental from the ITP record before scoring. Specificity was tested as D, the difference between detrimental and extending class means, by permuting class labels. Arms sampled before the knot cannot show reversal and were counted neither way. The candidate sets were also overlapped, by direction, with the published liver gene lists of the 2026 study. Full specifications are given in Supplementary Sections S1.8 and S8.

### 2.9 Sensitivity and calibration analyses

All analyses in this subsection were specified after the main results had been seen. To estimate how often linear trends are called bends, we replaced each gene by its own linear fit (intercept, slope and residual standard deviation) and passed the synthetic data through the same code. This gives the expected number of trend-rule passes per dataset and, with gene identities kept in both species (100 replicates), the expected cross-species overlaps. A synthetic independent-noise benchmark (120,000 genes per dataset) was used to check the permutation null of the trend rule, and overlap p values were obtained from 200 joint age permutations. To ask whether the cross-species overlap exceeds what the myeloid content of the lists predicts, we drew gene sets matched to each list in myeloid specificity and expression level by stratified sampling (10,000 permutations), and repeated the test with the mouse list restricted to genes supported in GSE328206. In GSE328206, the supported cells were refitted with processing batch as a covariate. In GSE314817, where age and harvest batch coincide, 200 random gene sets matched in size to each programme served as negative controls. The GSE61260 G6α cell was refitted in the 38 Normal Control donors alone, with power estimated from 200 simulations.

For the composition test, the verdict pipeline was calibrated against its own permutation null, and each gene’s attenuation was given a donor-bootstrap 95% interval. As a positive control for line 1, we added within-Kupffer age slopes of known size to genes in the GSE328206 pseudobulk and estimated the probability that line 1 is positive as a function of slope (Supplementary Section S5). The pipeline was also applied to a probability sample of 30 genes from the 3,027-gene trend set, drawn under a design fixed in advance, and the verdicts were re-expressed as equivalence tests (TOST; Table S5). The five within-Kupffer declines were re-tested after excluding nuclei with low library size. To bound the contribution of ambient RNA from resident cells, the slope of each recruited-state gene in the non-resident pseudobulk was residualised on the Kupffer panel score measured in the same pseudobulk. The non-resident compartment was sub-annotated by argmax over marker programmes, and the marker score was replaced by each animal’s measured myeloid fraction (Table S6; Figure S1). Replication was attempted in GSE327303, in the Tabula Muris Senis droplet liver data (GSE149590) and in the human single-nucleus cohort GSE210077, each under rules fixed before scoring, with sex called from Xist and chrY expression and a minimum number of Kupffer cells per animal. In GSE210077, the GEO files of two donors are swapped and a third file duplicates another donor. We used the authors’ count matrix and annotation instead, repeated the analysis without the two swapped donors, and repeated it again with the GEO-deposited files. Ambient RNA in its Kupffer pseudobulk was quantified from three hepatocyte transcripts (ALB, APOA1 and HP), and the within-Kupffer slopes and the coupling of the score with the Kupffer share were recomputed after adjustment for this ambient index. Finally, the counterfactual decomposition was repeated separately for the segments before (age-group ranks 1–3) and after (ranks 3–5) the knot, with the knot group as the reference for the later segment and differences between segments computed within the same bootstrap replicates (Supplementary Section S5). To ask whether the composition result depends on how the candidate set was selected, we repeated the full-span and segmented decompositions, with the same decision rule, on the four liver lists of the 2026 study (age-up, age-down, lifespan-up and lifespan-down, split at adjusted p < 0.05 by slope sign as in Table S21). The same lists were also scored in the GSE292884 intervention arms. The published clocks of that study were not used, because their gene weights are not available in tabular form. Because the bulk line of every verdict comes from GSE314817, line 2 was also replaced by the decomposition classification in GSE328206 for the 21 judged genes with a per-gene decomposition. A replacement by GSE132040 would have required new per-gene adjusted fits in a dataset whose trend list is not count-certified, and was not done. In GSE328206, the sex of each animal was called from its own pseudobulk (Xist and the summed expression of Ddx3y, Kdm5d, Eif2s3y and Uty), with thresholds fixed before calling. The calls were checked against the four males and four females per age group of the deposited design. Trajectories by sex were reported descriptively.

For the interventions, the arm-level regression in Section 3.4 was compared with a pseudo-arm null of 10,000 sets of 44 pseudo-arms, each drawn from the controls of its stratum with the treated n of the real arm. Composition-adjusted effects were computed with the coupling coefficient estimated in pooled young and old controls and in old controls only, and its uncertainty was propagated by control bootstrap. Power to detect a 50% restoration of the declining arm was estimated per arm and for the pooled arms. Power for the shape standard was estimated by simulating two-arm studies, with the GSE328206 trajectory of the 20-gene score as the control arm and a delayed knot (τ = +3 or +6 months), a flatter post-knot slope (ρ = 0.7 or 0.5) or both in the treated arm, over grids of age points and animals per point. In each simulated study, τ and ρ were estimated in one joint fit, and each was tested against its null. The GSE131754 compounds were also scored in their 8-month arms, and two multi-age intervention series, GSE3150 (Ames dwarf mice) and GSE207865 (early-life rapamycin), were analysed with score-by-age models that include an arm interaction (Figure S2).

## 3. Results

### 3.1 Programme-level trajectories bend late, and the bend replicates

Of the 88 dataset-by-programme cells fitted across 16 datasets, 34 reached nominal significance for the hinge over the line, and 26 remained significant in the permutation test that accounts for knot selection. Seven of these 26 cells came from PXD009160 [33] and reflect its cohort structure (see below). Excluding that dataset, 19 of 81 cells were supported, compared with about 4 expected if the cells were independent tests at α = 0.05. The cells are not independent, because programmes share genes and the cells of one dataset share its age axis. Only 34 cells entered the permutation layer, so at that size at most 1.7 of them would reach support by chance, and the permutation exceedance rates of the 26 supported cells sum to 0.35 (0.33 over the 19 non-artefact cells), which is below one expected false cell. These are bounds under the per-cell null; no joint permutation of the whole census was run (Supplementary Section S15.8). All 19 cells also passed the Freedman–Lane test against a linear null (Table S2). By segment shape (Supplementary Table S2), 8 were same-sign steepenings (6 upward and 2 downward), and 7 turned a falling first segment into a steeper rise. Two decelerated, both in the small proteome PXD040722, and the 2 methylation cells had segments below the slope floor.

Non-linearity replicated in at least two datasets for the interferon arms (G6α and G6γ, four datasets each), complement/coagulation (G4, three datasets), inflammation (G1) and the unfolded-protein response (G7; two datasets each). Fewer programmes shared a shape. G1 and G4 showed same-sign late steepening in two datasets each, one of which was GSE314817, and G6α and G6γ showed a steeper rise after the knot in four datasets each. The two G7 cells differed, with a reversal in GSE328206 and a deceleration in PXD040722. G4 was the only programme supported in mouse expression, human expression and proteome data (PXD040722 [34]), although its proteome cell decelerated. The two supported G8 cells bent in opposite directions, upward in mouse methylation (GSE223748 [21]) and downward in human methylation (GSE107038 [31]). G3 and G5 were each supported in a single dataset.

In the largest mouse series (GSE314817, n = 101), the complement/coagulation score was flat until 21 months and rose steeply afterwards (+0.007 and +0.093 per month; permutation p < 0.001). In the Tabula Muris Senis bulk series (GSE132040 [8], n = 55), both interferon arms turned upward at 18 months (G6α, p = 0.035). In the single-nucleus dataset (GSE328206, 40 animals), G1, G6α, G6γ and G7 bent at the middle of the five age groups, three of them as reversals with a dip at that group. Because the two processing batches of this dataset alternate across age groups (01/02/01/02/01), we refitted these cells with batch as a covariate. The G1, G6α, G6γ and G7 bends became stronger (Freedman–Lane p 0.0004–0.0010) and the batch coefficients were positive, which indicates that batch had masked these bends rather than produced them. G5, the weakest of the 19 cells (p = 0.045), fell to p = 0.076, so that 18 of the 19 cells remained supported after batch adjustment. The middle group of GSE328206 was 80–82 weeks old (about 19 months), a relative age of about 0.66, which lies within the 18–21-month window of the bulk series. We refer to the steepening shapes, including reversals, as late-life acceleration. The term describes the best fit within the one-knot model family and does not imply a discontinuity. Overall, 15 of the 19 bends rose after the knot and four fell (Supplementary Section S1.9).

When placed on a common relative-age scale, the four highlighted cells each bent late, and the three mouse cells combined and the human cohort bent at nearly the same relative age, 0.667 and 0.694 (Figures 1 and 2). Because these cells were chosen for bending, the combined fit is a visual summary and has no p value; the fit pooling all four cells is reported in the Supplementary Information. The unselected pool of all 88 cells knotted at mid-life (relative age 0.46). In human liver, support at programme level came from one cell, the disease-adjusted G6α fit in GSE61260 (n = 134; Figure S3), which bent at 59 years, the last position on its grid (permutation p = 0.013). G6γ bent at the same age (p = 0.020) and G4 at 54 years (p = 0.040). This bend depended on the adjustment. Disease composition varies with age in this cohort, the unadjusted refit was null, and collapsing the six-level disease covariate removed the support, although the 59-year knot was the same under every adjusted specification. Knot positions should be read as bounds on the bend position. Thirty of the 88 fitted knots, and 7 of the 19 supported knots, sat at the last grid position and are lower bounds on how late the bends begin. Supported knots fell later than grid structure alone predicts (mean relative knot 0.636 vs. 0.562; p = 0.023), but not significantly later than all fitted knots (p = 0.055; Supplementary Section S1.9).

**Figure 1.**
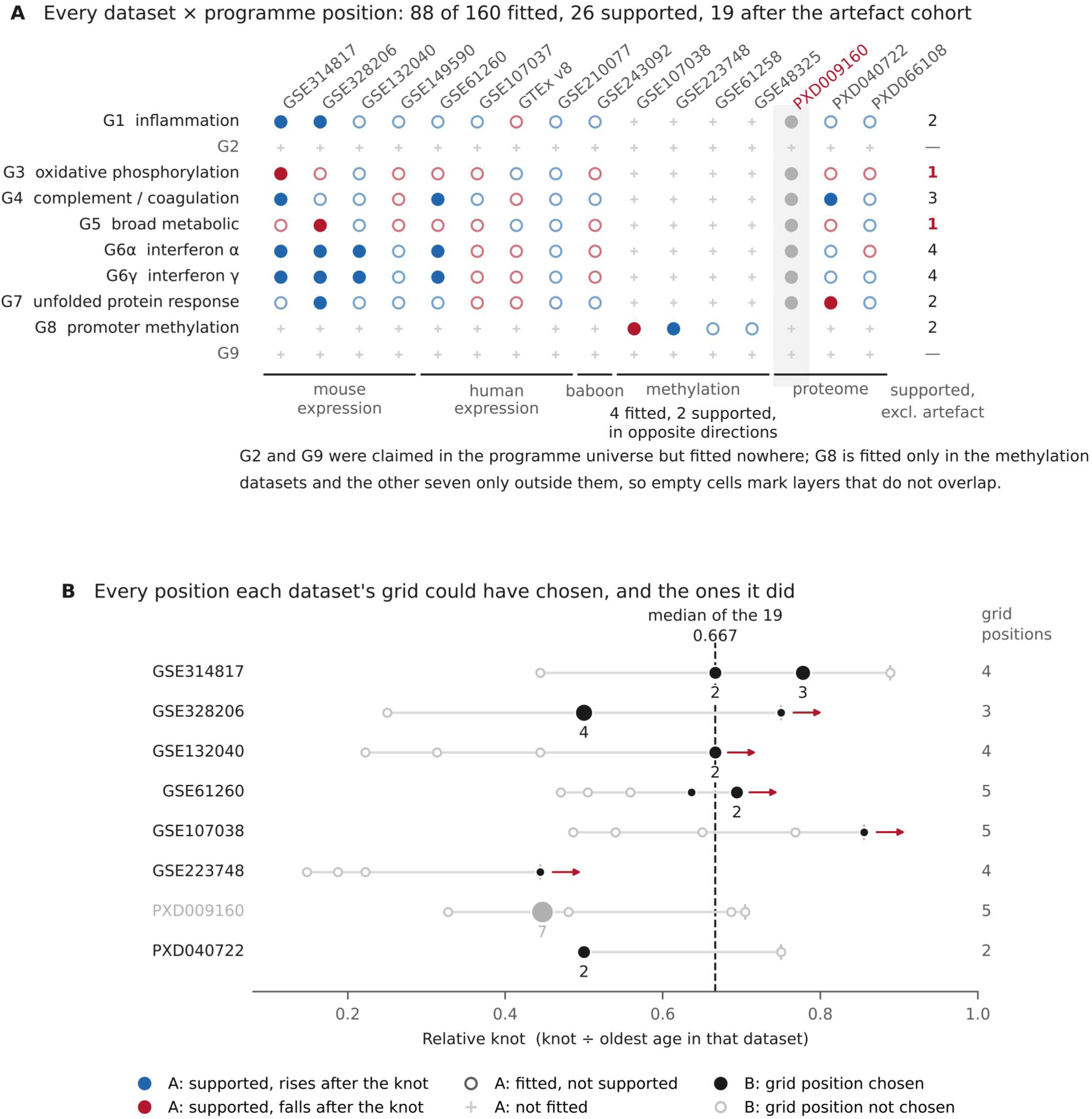
Census of the shape fits. **A** Every dataset × programme position (16 datasets × 10 programmes). Of these, 88 were fitted and 26 were supported by permutation (1,000 permutations, with the best-knot F recomputed in each). Excluding the PXD009160 artefact cohort (shaded) leaves 19 supported cells of 81 fitted. Filled circles mark supported cells, open circles fitted cells that were not supported, and grey crosses cells that were not fitted. Colour gives the direction of the post-knot segment (blue, up; red, down). The two PXD040722 cells are decelerations rather than late rises, and 7 of the 19 supported cells reverse a falling first segment (Section 2.1). Columns are grouped by measurement layer, and the counts at right are supported cells per programme after the exclusion. Empty rows reflect layer non-overlap, because G8 is fitted only in methylation datasets and the other programmes only outside them. **B** Candidate knot grid of each dataset with supported cells. Filled points mark positions chosen by a supported cell and are sized by the number of programmes. Red arrows mark knots at the last grid position. Of the 19 supported knots, 7 sit at this position, so the supported knots are right-censored, and their median (0.667, dashed) is a lower bound on the typical bend position (Section 2.1).

**Figure 2.**
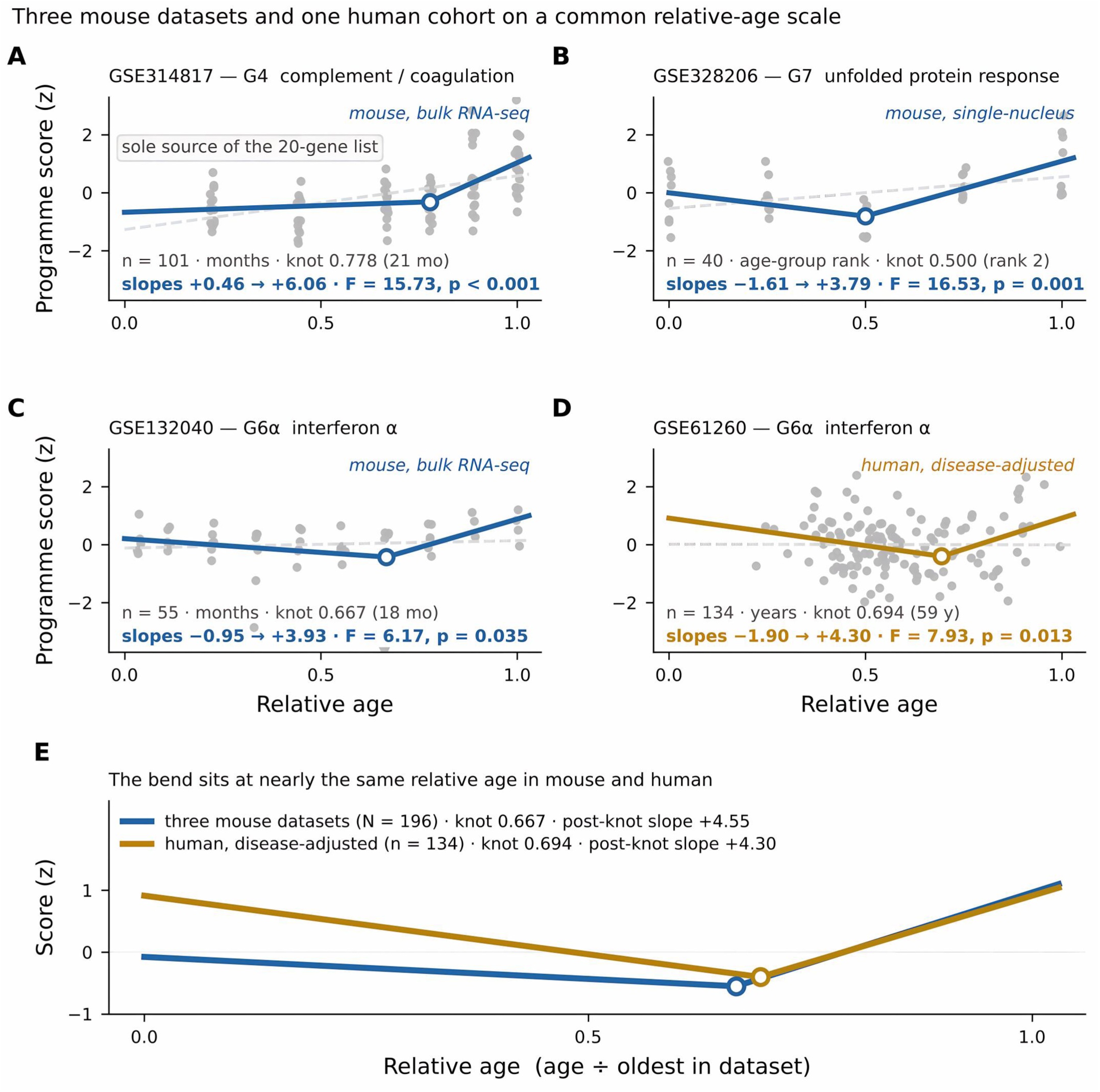
Late-life acceleration on a common relative-age scale. **A–D** Four supported cells (GSE314817 G4, GSE328206 G7, GSE132040 G6α and GSE61260 G6α), each in its own panel; line colour marks the species, blue for mouse and ochre for human. The x axis is age divided by the maximum age in the dataset (for GSE328206, age-group rank divided by the maximum rank), and the y axis is the programme score, z-scored within cell. Solid lines show the one-knot hinge with the knot marked, dashed lines the linear reference, and triangles points beyond the axis. Printed slopes are on this plotted scale; Table S3 gives them on the raw score scale. Printed F values are the frozen record’s, and each printed p is its Freedman–Lane permutation p against a linear null (Section 2.1). These four cells were selected because they bend, so the printed values are conditional on that selection. **A–C** The hinges refitted on this scale. **D** The disease-adjusted fit on the original age scale (knot 59 years), mapped onto this panel at the covariate means. Its points are the adjusted per-donor values, the residuals of that model with the fitted value at the covariate means added back, and its dashed line is the frozen linear model evaluated at the same means. **E** The three mouse cells combined (N = 196) and the human cohort (n = 134) on one axis: the bend sits at relative age 0.667 and 0.694 and the post-knot slope at +4.55 and +4.30. The cells were selected because they bend, so the combined mouse curve is a summary and has no p value, and relative-age alignment assumes comparable lifespan coverage across datasets, so panel E does not define a new estimand.

To test whether the adjustment created the human bend, we refitted the cell without covariates in the 62 donors without liver disease, under a decision rule fixed in advance. The fit gave a knot at 71 years and a positive post-knot slope (+0.0584 [+0.0120, +0.1048]) but was not significant (permutation p = 0.064). The healthy stratum alone does not support the bend. However, removing the adjustment made the late rise larger, not smaller, which is the opposite of what an adjustment artefact would produce. All 14 donors beyond the knot belong to the healthy stratum, so this analysis is a re-specification and not a replication. In the 38 Normal Control donors alone the fit was indeterminate (permutation p = 0.386; power 0.30 for the full-cohort effect).

The two exact-age human datasets were not pooled for inference. They differ in platform and in disease structure: the bend in GSE61260 appears only after adjustment for a six-level disease covariate, whereas GSE107037 has no comparable structure and was used to screen the human gene pool, so a merged fit would combine the discovery and the screening cohort. A merged fit also repeats each donor across the seven programmes, so its statistics describe the merged cloud rather than independent donors. The two further human resources in this record, GTEx v8 [35] and GSE210077 [36], give ages as bracket midpoints, and GTEx is post-mortem, which the cohort requirements of the prediction exclude for this purpose. A merged view is therefore shown in Supplementary Figure S8 as a visualisation, without an inferential statistic, and no conclusion about the presence or absence of a human bend should be drawn from it. In human liver, the shape is supported by the interferon and complement cells of one adjusted dataset.

Three datasets require caution, and all are reported. The mouse proteome PXD009160 placed the same knot (day 351) in all seven of its programmes with minute slopes, which reflects cohort structure rather than seven separate biological bends. No other dataset supported more than five programmes. The small proteome PXD040722 (n = 16) bent in the other direction, with an early rise followed by a plateau. In GSE314817, the six age groups are six harvest cohorts, so age and batch cannot be separated. Matched random gene sets also bent on this axis (34.5% of 200 sets reached the G6γ statistic), and only the G4 bend exceeded all 200 control sets. This dataset shows that a bend exists on its age axis, but it cannot attribute the bend to age or to a particular programme. Without GSE314817, G6α and G6γ still replicated in three datasets each and G4 in two, whereas G1 was supported in only one. Random-set controls were not run in the other grouped-age datasets.

Adding the myeloid marker score (Section 2.6) as a covariate was possible for 15 of the 26 supported cells, because the proteomes measure too few panel proteins and the methylation cells have no equivalent covariate. Seven cells kept a supported bend and eight lost it. In GSE314817, the G1, G6α and G6γ bends attenuated by 91–95% and were lost, whereas G4 (60% attenuation) and G3 (9%) remained. In GSE61260, all three supported cells attenuated by about 91%. In contrast, all five supported cells in GSE328206 remained after adjustment with the same score, which in that dataset tracks the measured myeloid fraction closely (r = 0.89; Section 3.3). For the interferon cells, this result is consistent with Section 3.3, where the interferon arms rise inside hepatocytes. The strong attenuation of the interferon bends in GSE314817 indicates that the covariate also absorbs signal that varies with myeloid content without being compositional. Thus, bulk adjustment alone cannot attribute a bend.

### 3.2 A late-life accelerator signature and the cohort it comes from

These genes come from one cohort. GSE314817 is the only dataset in the record with the size and age spread to support per-gene fits, and in it age and harvest batch coincide (Section 3.1). Removing it empties the strict accelerator class, because neither remaining dataset yields a Benjamini–Hochberg accelerator; it reduces the trend-accelerator union from 3,027 genes to 101; and it leaves no cross-species ortholog pair (observed 0, expected 0.21, p = 1.0; Supplementary Section S15.2). What follows is therefore hypothesis-generating. The list was derived by the procedure in common use, and we use it here as a worked case. The one check in this paper that does not depend on this cohort is the decomposition of the published signatures (Section 3.3).

With per-gene Benjamini–Hochberg control (Section 2.3), we identified 955 accelerators among 20,580 genes in GSE314817 (888 up, 67 down). Their knots fell at 18, 21 and 24 months, and their median post-knot slopes were about 15-fold steeper than their pre-knot slopes, whereas age-permuted refits gave a mean of 0.1 accelerators. The accelerators were enriched for the inflammatory programme (G1, q = 1.2e-6), oxidative phosphorylation (G3, q = 1.2e-6) and both interferon arms. They included accelerating declines of mitochondrial genes such as Uqcrc1 and Cyc1, which suggests that the oxidative-phosphorylation decline also steepens late. In GSE132040 and GSE61260 the strict class was empty, so strict replication across datasets and species was not possible (Supplementary Section S1.10).

The trend rule (Section 2.4) asks a weaker question that can be compared between datasets, namely whether a gene has same-sign segments that steepen after an interior knot (Supplementary Table S7). In GSE314817, the rule identified 2,949 trend accelerators (2,793 up, 156 down). None of 1,000 permutations reached this count (null mean 70.9; empirical p = 0.001), which corresponds to a false-positive content of about 2.4% relative to no age association, and the linear benchmark predicts 401 passes (13.6%). In GSE61260, the rule identified 92 genes (32 up, 60 down) against a null mean of 1.47 (empirical p = 0.002), a false-positive content of about 1.6%. A synthetic independent-noise benchmark gave 1.5% and 2.2% for the two datasets, indicating that the permutation null is not biased in one direction. Under the linear benchmark, however, 46.7 passes (50.7%) are expected in GSE61260, so about half of the human list could consist of linear trends called bends. We used the human list only through its overlap with the mouse lists, which far exceeds the linear benchmark (see below). In GSE132040, the rule identified 101 genes (all up) against an overdispersed null (empirical p = 0.104). This list is not count-certified, and we used it only through its overlap with GSE314817. The mouse set contains 3,027 genes (2,871 up, 156 down), including the 955 strict accelerators and 2,949 genes from certified datasets, and the human set contains 92 genes. Per-dataset counts and null distributions are given in Supplementary Table S8.

On these features, the sets of the two species agreed. The mouse–mouse overlap comprised 23 genes, all changing in the same direction, compared with 7.1 expected under no association and 0.69 under the linear benchmark (permutation p ≤ 0.005). This overlap depends on the uncertified GSE132040 list. Of 14,072 ortholog pairs fitted in both species, 17 were trend accelerators in both and 12 agreed in direction, compared with 5.1 expected under no association (p ≤ 0.005; 2.4-fold, Supplementary Table S7) and 0.42 under the linear benchmark. The 17 pairs exceeded all 100 benchmark replicates, and the expected size of the 20-gene intersection was zero, indicating that linear trends misread as bends do not explain the cross-species agreement. The agreement is, however, no larger than the myeloid content of the two lists predicts. Against gene sets matched to the lists in myeloid specificity and expression level (10,000 permutations), the 17 pairs lay at the 86.6th percentile of the null (mean 13.17; p = 0.134). The 12 direction-concordant pairs gave p = 0.062 (mean 7.99) and the 11 up-arm pairs p = 0.070 (mean 7.36). The 17 genes were typical members of the trend lists in myeloid specificity, and the result did not change when the mouse list was restricted to genes supported in GSE328206, so the overlap does not depend on genes found only in the batch-confounded GSE314817. The concordance indicates that the lists of both species favour late-rising myeloid genes. It does not show that the species share an ageing programme beyond that preference. The direction-aware counts show a tendency (p ≈ 0.06) that does not reach significance. The shapes were similar across the three datasets, with median relative knots of 0.778, 0.667 and 0.694 and median steepening ratios of 7.4, 12.6 and 6.9. Knot correspondence for individual pairs cannot be tested at this grid resolution.

The candidate sets were shifted within the trend-gene cloud and were not outliers (Supplementary Figure S4). They knotted one grid position earlier and steepened more than the median trend gene, and both shifts increased with selection stringency. In GSE61260, the bend depended largely on the oldest donors. Removing the oldest 5 donors left the G6α cell supported (permutation p = 0.020) but kept only 18 of the 92 trend genes, and removing the oldest 10 donors eliminated the cell (p = 0.31). The human bend, and the human list built on it, rest on the oldest donors of one cohort.

The tiering rule (Section 2.5) yielded 339 key genes (Table S3; Supplementary Figure S5). The shape-consistency core contains 12 ortholog pairs, 11 up (TNF, ICAM1, PYCARD, ADAP1, BACE2, EHD4, ELF3, KCNAB2, MVP, RAP2B and SLC30A1) and one down (ADHFE1). Seven of the 12 mouse genes were also strict accelerators in GSE314817, and five (Elf3, Icam1, Mvp, Slc30a1 and Tnf) passed only the trend rule. A strict-only analysis would have missed several of the best-known core members, including TNF. Where human steepening ratios could be computed (4 of 12 pairs), they were of the same order as in mouse (ICAM1, 13.78 vs. 3.65; RAP2B, 6.37 vs. 14.97; KCNAB2, 5.69 vs. 15.10; ELF3, 5.35 vs. 8.17).

Tier B (23 genes, all up) and Tier C (304 genes, 275 up) are mouse-only resources. None of their genes has an accelerating human ortholog, and Tier B also depends on the uncertified GSE132040 list (Supplementary Note 1). Across tiers, the acceleration was mostly upward and inflammatory or interferon-related, and 23 of the 29 down genes in Tier C were oxidative-phosphorylation genes. In these data, late liver ageing thus accelerates upward in inflammatory and interferon genes and downward in mitochondrial genes.

Within the pools, 37 human-pool genes passed at least two of the three bend axes, led by Btk, Nckap1l, Acvrl1, Kcnab2 and Spi1 (Table S4), and 20 genes passed in both species. We present this result as a ranking and not as a cut-off, because two of the three human axes come from the discovery dataset and only 13 genes have out-of-sample human support. Neither out-of-sample axis was certified against its chance baseline (empirical p = 0.203 and 0.139), so both provide only weak evidence (Supplementary Sections S1.10 and S3).

### 3.3 The late rise of the candidate genes is mostly a change in cell composition

Bulk liver changes its cellular composition with age. In the mouse single-nucleus dataset, the Kupffer fraction rose by 0.0217 and the non-resident myeloid fraction by 0.0181 per age-group rank, whereas the hepatocyte fraction fell by 0.0794 (Supplementary Section S7; Table S9). The programmes localised differently (Table S9). The inflammatory programme G1 rose inside all eight annotated cell types, and both interferon arms rose inside hepatocytes (G6α, +0.202 per rank; G6γ, +0.182) while remaining flat in Kupffer cells. This suggests that the interferon rise is partly a hepatocyte response. We therefore asked the composition question of the late-bending candidate genes and left the interferon programmes aside. Most of the 20 intersection genes are Kupffer and monocyte–macrophage genes, including Btk, C1qa, C1qb, Cybb, Hck, Nckap1l and Slamf8. Their bulk bends could reflect rising expression inside cells, an increase in myeloid cells, or both.

When each gene was judged in its carrier compartment (Section 2.6; Table S10), the verdicts for the 20 genes were composition for 16, mixed for 4 and intrinsic for none (Figure 3; Supplementary Table S11). These verdicts rest on the one single-nucleus dataset in the record that can judge them (40 animals, five age groups), and their bulk line comes from GSE314817, in which age and harvest batch coincide (Section 3.1). For 21 of the 32 genes, the bulk line could be replaced by the direct decomposition in GSE328206 (see below). Compared with Kupffer judging, 17 of the 21 verdicts were unchanged and the composition count stayed at 16. The four changes were as follows. Adhfe1, intrinsic under Kupffer judging, became mixed because its within-compartment term was small and not significant (+0.047 [−0.104, +0.207]). Msr1 became composition, and Actn1 and Hp became indeterminate because their whole-liver change in GSE328206 was not significant. These results indicate that the bulk of the composition count does not depend on the batch-confounded line, whereas the single intrinsic verdict did not hold under this replacement. Replication attempts in GSE327303 and in the Tabula Muris Senis droplet liver data [37] could not test the genes, because age was confounded with sex, with batch or with the few animals that had Kupffer cells. A human single-nucleus test was not possible either (see below). No gene passed both lines. Hp and Msr1 were mixed because they passed the bulk-adjustment line but were flat inside Kupffer cells. Msr1 was the strongest exception, with only 9% attenuation (adjusted p = 1.2e-4), but its human ortholog did not corroborate this result (85% attenuation in GSE61260). Rhog and Samhd1 rose inside the non-resident myeloid population that expresses them, while the covariate absorbed their bulk bends (69% and 94%). Plek and Prcp, which were mixed under Kupffer judging, became composition under the carrier rule. Both rose inside Kupffer cells, which are not their carrier compartment, and were flat in the non-resident population, which is. The verdicts are point classifications. For all 32 judged genes, the donor-bootstrap intervals on attenuation spanned the 50% boundary, but the verdict ensemble lay far outside the permutation null of the pipeline. We therefore interpret the verdicts as a set rather than one gene at a time.

**Figure 3.**
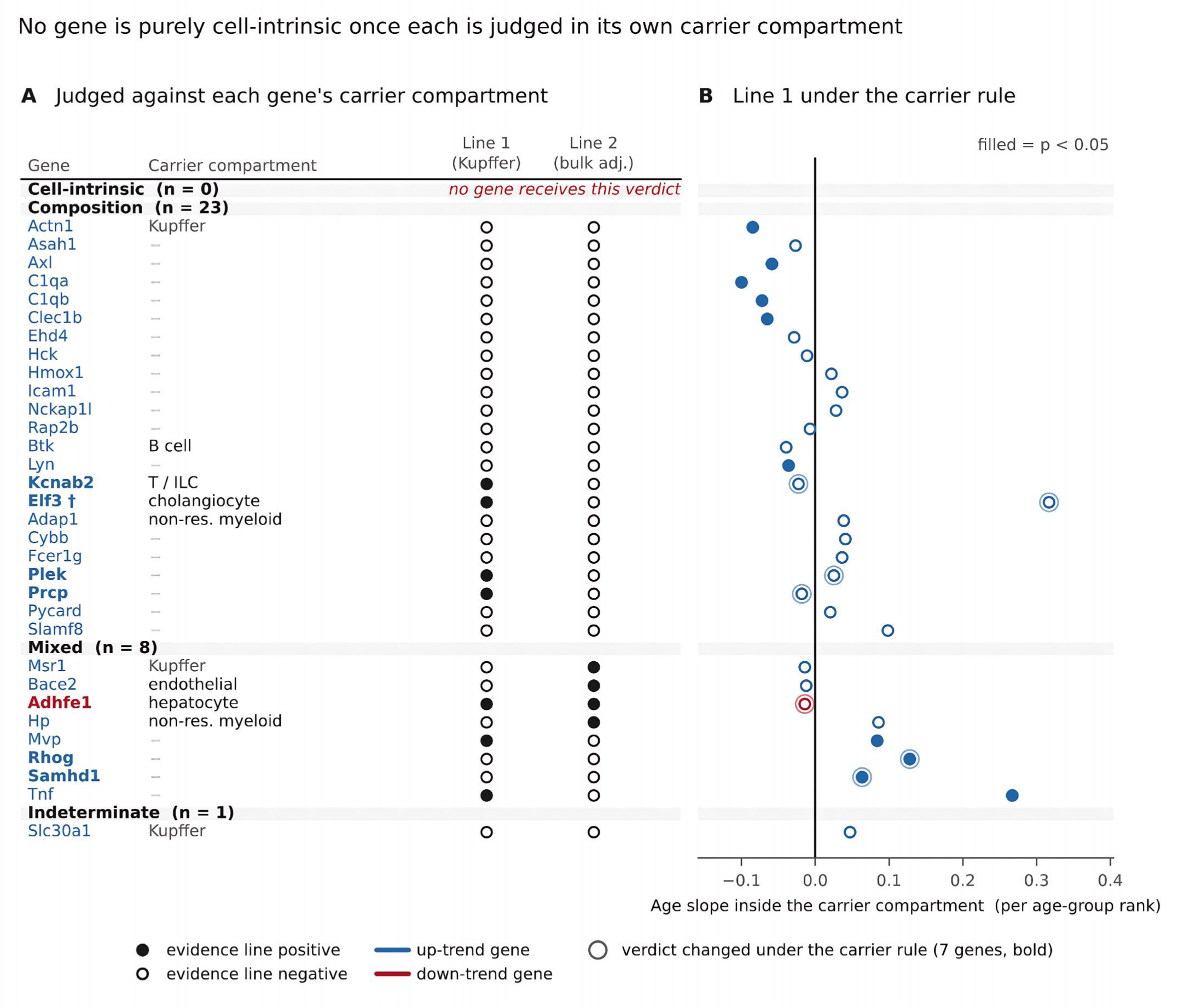
Composition verdicts for the 32 judged genes under the carrier rule. Rows are grouped by verdict: cell-intrinsic (n = 0), composition (23), mixed (8) and indeterminate (1). Each row names the carrier compartment of the gene in GSE328206. **A** Line 1 under Kupffer judging (within Kupffer cells) and line 2 (composition-adjusted bulk hinge), filled when positive. **B** Line 1 under the carrier rule, the within-carrier age slope per age-group rank, filled where p < 0.05. Seven genes, shown in bold, change verdict between the two judgings, and all have carrier compartments other than Kupffer cells. Only 10 of the 32 carrier slopes are significant, so most composition verdicts rest on slopes not detectably different from zero. The equivalence-testing sensitivity in Section 2.3 addresses this point. Under the verdict rule (Section 4.6), a gene is composition when both lines are negative with F attenuation of at least 50%, intrinsic when both are positive, mixed when the lines disagree and indeterminate otherwise. † Elf3 is the weakest row (carrier mean logCPM 1.44), and an expression floor moves it alone to indeterminate.

Because a composition verdict only requires both lines to be negative, a gene that cannot be decided at low power tends to be classified as composition. In an equivalence-testing (TOST) version of the rule, a composition verdict also requires the 90% confidence interval of the within-carrier slope to lie inside a set margin. The composition count then depended on the margin (1, 17, 20 and 21 of 32 genes at margins of ±0.05, ±0.10, ±0.15 and ±0.20 logCPM per rank, compared with 23 without a margin; Table S5), whereas the intrinsic count was zero at every margin. The absence of intrinsic verdicts does not depend on treating a non-significant result as no change, but the exact composition count does. Because the margins are absolute while whole-liver slopes range from +0.018 to +0.352 per rank, a given margin is stricter for some genes than for others (Table S12).

The 20-gene score was flat inside Kupffer cells (−0.042 per rank [−0.137, +0.052]), whereas its whole-liver slope in the same animals was +0.385 [+0.233, +0.538]. A paired animal bootstrap of the difference gave the same result (95% CI [+0.286, +0.564]). At gene level, 19 of the 20 within-Kupffer intervals excluded the bulk magnitude, and 12 genes were flat as defined in Section 2.6. Five genes declined inside Kupffer cells while rising in bulk (Actn1, Axl, C1qa, C1qb and Clec1b). Excluding nuclei with low library size attenuated these declines by 30–80% and removed their significance, so we do not interpret them as within-cell decreases. Plek and Prcp rose in Kupffer cells, but significantly less than in bulk. The exception was Hp, whose wide interval excluded neither zero nor the bulk value, so for Hp we can only say that no within-cell rise was detected (Table S12).

A direct decomposition measured the split without relying on the verdict rules (Section 2.6; Figure 4). In GSE328206, the counterfactual pseudobulks reproduced the observed whole-liver data exactly (largest relative error 7.8e-16), as well as the rank slope of the score (+0.386 [+0.254, +0.526]). The composition term accounted for 95.5% [86.3, 108.7] of this rise and the within-compartment term for 11.8% [−4.2, +21.8], with a negative interaction term making up the remainder (Figure 4A). The three terms sum to the observed change by construction, so this is an exact decomposition of a slope and not a partition of variance; a share may therefore exceed 100% when another share is negative. Because the upper limit lies well below the 50% threshold fixed in advance, our results indicate that the whole-liver rise of the 20-gene score is largely a change in cell mix. Myeloid compartments accounted for 85.4% of the composition term (Kupffer cells, 58.8%; non-resident myeloid cells, 26.5%), and lymphoid compartments, mainly B cells, accounted for 13.2% (Figure 4). Even if the overlap remainder were assigned entirely to the myeloid compartments, they would still account for 53.8%. The falling hepatocyte share also contributed (33.1%), but as the dilution through which the expanding compartments gain weight and not as a separate cause, so the shares do not sum to 100%. Because that split moves one compartment at a time, we repeated it with the compartments grouped, which asks directly whether the term is carried by myeloid expansion or by hepatocyte dilution. Moving the myeloid shares together, with the hepatocyte share held at its youngest-group mean, reproduced +0.2733 [+0.184, +0.363] of the composition term of +0.3680, that is 74.3% [70.7, 77.7] of it and 70.9% of the total rank slope, whereas moving the hepatocyte share alone reproduced +0.1458 [+0.090, +0.203], or 39.6% [32.2, 45.5]. The two channels sum to 113.9% and leave an overlap of −13.9% [−18.7, −8.9]; assigning the whole overlap to the myeloid channel still leaves it at 60.4%. This grouped estimand is more conservative than the one-at-a-time split shown in Figure 4C and gives the same ordering, so the rise of the score is not an arithmetic consequence of hepatocyte loss. For three aged animals the literal single-channel counterfactual is undefined, because the observed myeloid shares and the young hepatocyte mean sum to more than one; these are the three geriatric animals excluded in the sensitivity analysis below, and their shares were renormalised under the closure convention used throughout. Computed only where it is defined, the literal version gives the same ordering. For the secondary estimand, the hinge increment at the middle age group, the within-compartment share was larger but still a minority (24.8% [3.1, 42.7]). When the two segments were decomposed separately, the score did not change before the knot (−0.079, with an interval including zero). After the knot, the within-compartment term accounted for 23.1% of the rise, close to the hinge-increment estimate, which suggests that the lower full-span share reflects dilution by the flat pre-knot segment (Supplementary Section S5). After excluding the three geriatric animals with 32–46% myeloid nuclei, the total rise fell to +0.259 and the within-compartment share to −2.2%. The 22-gene declining arm showed the opposite pattern, with 77.9% [53.5, 91.7] of its whole-liver decline lying within compartments. In both arms, composition changed only after the knot. The hepatocyte share fell by 0.014 before the knot (not significant) and by 0.291 after it, and the myeloid share rose only after the knot.

**Figure 4.**
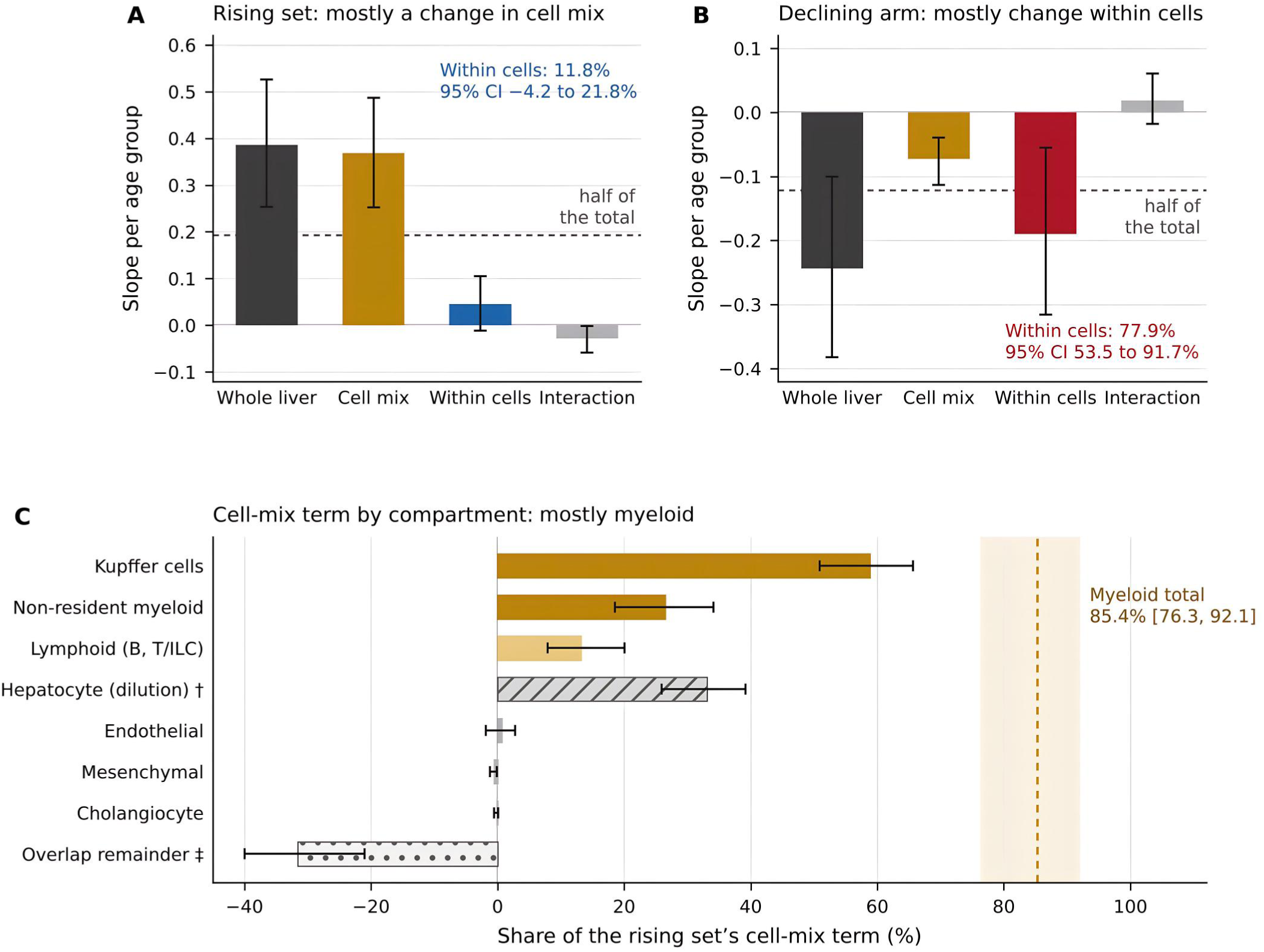
Direct decomposition of the late rise of the twenty-gene score in GSE328206. **A** Rank slope of the intersection-20 score in whole-liver pseudobulk of 40 animals (total +0.386 [+0.254, +0.526]), split into a cell-mix (composition) term (+0.368), a within-cell term (+0.046) and their interaction (−0.028). The terms come from counterfactual pseudobulks that hold within-compartment expression, or compartment UMI shares, at the means of the youngest group. The within-compartment share is 11.8% [−4.2, 21.8]. **B** The same decomposition for the 22-gene declining arm (total −0.243 [−0.382, −0.100]), whose within-compartment share is 77.9% [53.5, 91.7]. **C** The intersection-20 composition term split by compartment, with the share of each compartment changed one at a time. The myeloid compartments together account for 85.4% [76.3, 92.1] (dashed line and band). Bars show estimates with 95% intervals from 2,000 age-stratified animal bootstraps, and the dashed line marks half the total, the threshold fixed before the run. Colours: dark grey, whole liver; gold, cell mix; blue (A) or red (B), within cells; light grey, interaction. † The hepatocyte row is the dilution channel through which the falling hepatocyte share up-weights the other compartments; it is not an independent contribution. ‡ The remainder closes the overlap among the one-at-a-time contributions, so the rows are not additive. Per-gene values are given in Supplementary Table S13.

At gene level, 17 of the 18 genes with a resolved whole-liver rise had an upper within-compartment limit below one half (Supplementary Table S13). Six genes (Cybb, Hmox1, Nckap1l, Plek, Samhd1 and Slamf8) had a within-compartment rise whose interval excluded zero, each accounting for a minority share, and only Hmox1 reached one half (0.47 [0.14, 0.63]). In the declining arm, 12 of 22 genes fell significantly within compartments. For five oxidative-phosphorylation genes, a rising composition term offset this fall, so bulk liver understates their within-cell decline. Processing batch is orthogonal to age-group rank, and adding it as a covariate left the rank-slope decomposition unchanged. The hinge estimand is not orthogonal to batch and was not refitted.

The decomposition pools the sexes. Each animal’s sex was called from its own pseudobulk (Section 2.9), and the calls were unambiguous. The summed chrY genes reached 663–859 CPM in males and 0.15–0.94 CPM in females, and Xist 0.04–1.8 and 808–1,392 CPM. Every age group contained four males and four females, as in the deposited design. Described by sex, with four animals per sex and group, the late rise came mainly from females. The rank slope of the 20-gene score was +0.559 in females and +0.212 in males (+0.386 pooled). In females, the myeloid share of nuclei stayed between 0.066 and 0.079 in the three youngest groups, rose to 0.134 in the fourth and reached 0.335 in the oldest, where the score was +1.81. In males the trajectory was not monotonic. The myeloid share and the score were higher in the middle-aged (0.123; +0.31) and fourth groups (0.170; +0.70) than in the third (0.064; −0.84), and the oldest group fell back to 0.135 and +0.21. This pattern parallels the female specificity of the intervention effects (Section 3.4), but with four animals per sex and group it is a description and cannot serve as a test, and the pooled decomposition is unchanged.

Both myeloid compartments expanded with age, and inside the non-resident myeloid population the 20-gene score also rose (+0.181 per rank; p = 7.5e-6), linearly and without a bend (hinge p = 0.072). The pre-specified three-way split of within-cell change (Table S14; Supplementary Table S11) assigned 2 genes to resident-cell state change (Plek and Prcp), 8 to recruited-cell state change (rising inside the non-resident compartment) and 10 to expansion only. Ambient RNA could inflate the recruited-state group, because the score of the Kupffer panel also rose inside the non-resident pseudobulk (+0.196 per rank; p = 0.0007). After residualising on that score, three of the eight genes remained, each attenuated by 40–50%: C1qa (+0.188 per rank; p = 0.046), C1qb (+0.260; p = 0.0027) and Msr1 (+0.124; p = 0.019). Actn1, Hck, Hmox1, Rhog and Samhd1 did not remain. Evidence that ageing changes the state of non-resident cells, and not only their number, rests on three genes, with C1qb as the clearest case (+0.426 per rank; p = 4.3e-6). Within the non-resident compartment, the macrophage-like fraction increased with age (+0.020 per rank; p = 0.041), and state changes persisted within sub-populations (for example, Msr1 in DC-like cells, +0.80 per rank; p = 1.1e-4). These results suggest that both a shift in mix and a change in state occur, although the argmax sub-annotation is coarse. A composition verdict does not mean that a gene is an artefact. The expansion of myeloid cells and the change in state in the non-resident compartment are themselves features of late-life liver biology, and for most of these genes that is where the acceleration occurs.

The marker score also bent late in both bulk datasets, with knots at 18 months and 59 years. All three set scores bent before adjustment and retained a nominally significant bend after it, but the covariate absorbed a large share of each bend statistic (26–69%; Table S15). The residual bend is neither an upper nor a lower bound on a cell-intrinsic component, because a marker score cannot distinguish more cells from more expression per cell. In addition, the panel genes are not age-invariant inside Kupffer cells. Eight of the 12 showed nominal within-Kupffer age trends, and the marker score fell inside Kupffer cells (−0.217 per rank; p = 2.6e-4) while rising in whole liver (+0.260; p = 0.0021). The 20-gene set also bent inside the hepatocyte pseudobulk (permutation p = 0.010), but these are myeloid transcripts detected in hepatocyte droplets. Kupffer markers are present there at a low level (Clec4f, 1.57 vs. 6.68 logCPM in Kupffer pseudobulk), and ambient RNA from an expanding myeloid compartment would be expected to rise with the same late shape. We do not interpret this bend as hepatocyte-intrinsic.

In GSE328206, the marker score could be compared with a measured quantity. Across 40 animals (295,364 nuclei), it correlated with the measured myeloid fraction (r = 0.890 [0.801, 0.941]; Supplementary Table S6 and Figure S1). The correlation was closer for the Kupffer fraction (r = 0.878 [0.780, 0.934]) than for the non-resident myeloid fraction (r = 0.725 [0.535, 0.846]), although the intervals overlapped, so for the non-resident population the measured fraction is the better measure. Using the measured fraction as the covariate attenuated the whole-liver hinge more than the marker score did for 29 of the 32 judged genes (Btk, 65% vs. 48%). This indicates that the composition result does not depend on the marker score under-absorbing the composition signal. The bulk cohorts have no measured fractions.

Because every share reported here is a share of recovered nuclei, we also asked whether recovery itself drifts with age. Total post-QC nuclei per animal did not change across the five age groups (+96 per rank [−230, +450]; Spearman ρ = 0.015), so there is no global drift in recovery or quality filtering for the myeloid rise to ride on. The myeloid increase is also present in absolute recovered counts, not only in shares, rising from 456 to 1,851 nuclei per animal in group means (+332 per rank [+167, +532]) while hepatocyte nuclei fell (−560 per rank [−763, −339]). Mean RNA per hepatocyte nucleus rose with age (+105 UMI per rank [+62, +150]; relative to non-hepatocyte nuclei of the same animal, +0.026 per rank), as expected if hepatocyte ploidy rises with age. Sequencing depth does not account for that rise. Library size per animal did not trend with age (+164,577 counts per rank [−929,443, +1,351,456]; ρ = −0.017), and mean UMI per nucleus across all cells was flat (−6 per rank [−57, +47]; ρ = −0.04). Dividing each animal’s hepatocyte mean UMI by the same animal’s all-cell mean UMI removes any animal-level depth factor, and the rise strengthens under that normalisation (group means 1.057 to 1.214; +0.036 per rank [+0.024, +0.048]; ρ = 0.75; Supplementary Section S15.7). A compartment-specific change in capture per nucleus remains possible, because the deposit retains only pseudobulk sums. The ploidy direction inflates the hepatocyte share of transcripts and so makes the composition term conservative, and it does not affect nucleus-count fractions at all. The deposit records no tissue mass, nuclei loaded or spike-in, so nuclei per unit of input cannot be computed and compartment-specific differences in recovery efficiency are not excluded; these checks bound the concern without closing it. These are computed shares and counts of recovered nuclei, not cells counted in tissue. The direct measurement exists elsewhere and points the same way: immunolabelling of aged rodent liver reports more macrophages per microscope field than young liver[68, 69].

If the intersection-20 bend mainly reflects myeloid content, the marker panel alone might seem sufficient. Such scores should be compared with a simpler baseline as well as with a null, as Kendiukhov [38] did for single-cell foundation models that encode age above their permutation null but do not outperform a plain expression PCA. Here the candidate score outperformed the marker score, although modestly. Its hinge was stronger in both bulk datasets (GSE314817, p = 4.5e-4 vs. 0.0027, both knotting at 18 months; GSE61260, p = 6.2e-5 vs. 0.0011, both at 59 years), and in the ITP female controls its young-to-old gap was +0.813 compared with +0.338. The candidate score thus separates ages more sharply on the same axis and does not measure a different one. Removing the eight recruited-state genes left its bend and attenuation almost unchanged (attenuation 68.9% in mouse and 72.2% in human).

The shape-consistency core, judged by the same pipeline, gave 7 composition, 4 mixed, 0 intrinsic and 1 indeterminate verdicts under carrier judging (Supplementary Table S11; Kupffer judging, Table S16). Composition verdicts included Icam1, which was flat inside Kupffer cells, rose in neither myeloid population and showed 66% bulk attenuation, and Pycard (91% bulk attenuation). In this test, the bulk bend of the inflammasome adaptor reflects myeloid content. At set level, the core differed from the intersection. Its direction-aligned score rose inside Kupffer cells (+0.223 per rank; p = 1.3e-4), compared with a whole-liver slope of +0.367, indicating a within-cell component smaller than the bulk change.

Under Kupffer judging, one of the 32 genes passed both lines. ADHFE1, the only down gene in the core, fell inside Kupffer cells (−0.125 per rank; p = 0.004), and its bulk bend remained after adjustment (23% attenuation). This verdict did not hold in its carrier compartment. ADHFE1 is a hepatocyte gene (mean logCPM 5.34 in hepatocytes vs. 3.15 in Kupffer pseudobulk), and it was flat inside hepatocytes (−0.014 per rank; p = 0.56). Its signal in Kupffer cells tracked ambient hepatocyte RNA in the same droplets (r = +0.651; p = 5.5e-6) and lost significance once that signal was regressed out (−0.053 per rank; p = 0.123). Its carrier verdict was mixed, so none of the 32 judged genes showed a purely cell-intrinsic late acceleration in either direction. Of the 32 genes, 26 had a myeloid carrier compartment (Kupffer cells for 14 and non-resident myeloid cells for 12). The carrier compartments of the others were B cells (Btk and Lyn), T/ILC cells (Kcnab2), cholangiocytes (Elf3), endothelium (Bace2) and hepatocytes (Adhfe1). Two of these assignments are consistent with known biology. Elf3, an epithelial transcription factor, has cholangiocytes as its carrier compartment (a small compartment, so its verdict is less precise), and Kcnab2, which has no established role in hepatocytes, has T/ILC cells. All seven genes whose verdict changed between the two judgings had carrier compartments other than Kupffer cells.

In human bulk liver, composition judgements rest on the GSE61260 marker-score covariate and serve only as corroboration. The human arm agreed in direction for the set scores and disagreed for Msr1. We also ran a human single-nucleus test in GSE210077 [36, 39], which includes 36 healthy or normal donors in seven decade age bands, under rules fixed before scoring. The whole-liver intersection-20 score showed no detectable rise with age (−0.081 per band [−0.198, +0.036]), so by the pre-stated rule the composition test could not be run. The GEO-deposited files gave the same result (34 eligible donors; −0.052 per band [−0.182, +0.078]; p = 0.42), as did every other sensitivity analysis of this cohort. In an exploratory follow-up, the Kupffer and myeloid shares of nuclei did not rise with age either. Across donors, the score tracked the Kupffer share (r = +0.841), about as closely as the marker score tracks the myeloid fraction in mouse, and age band added almost nothing once the share was known (R² 0.711 vs. 0.095 for age band alone). Part of this coupling is expected because the score is built from myeloid genes, and a small rise in content cannot be excluded. Ambient RNA was a real exposure in this cohort. The hepatocyte transcript ALB reached a median of 7.74 logCPM [4.15, 9.21] in the Kupffer pseudobulk, about 1.1 below its whole-liver median. Adjusting for an ambient index, the donor mean of ALB, APOA1 and HP in the Kupffer pseudobulk, changed neither result in the 35 donors with an index. The within-Kupffer slope of the 20-gene score moved from −0.050 to −0.040 per band [−0.108, +0.028], and those of the G6α and core-12 scores also stayed at zero. After the ambient index was partialled out, the coupling of the score with the Kupffer share was +0.815 [0.659, 0.904] (+0.832 in the same donors before). These results indicate that the score reads myeloid content in healthy human liver as well. They do not test the composition result, because myeloid content did not rise in this cohort.

The pattern was not limited to the selected sets. In a probability sample of 30 genes from the 3,027-gene trend set, drawn under a design fixed in advance, the pipeline returned 16 composition, 12 mixed, 0 intrinsic and 2 indeterminate verdicts, with a larger mixed share (40%) than in the candidate sets. In the positive-control calibration, line 1 detected an added within-Kupffer slope with 50% probability at 0.050 and with 80% probability at 0.083 logCPM per rank, with a false-positive rate of 3.4% at zero slope. Slopes of the size of the within-compartment decline of the declining arm (0.18–0.30) were detected in at least 99% of cases. An intrinsic verdict also requires line 2, which only 4 of the 32 judged genes passed. For the other 28 genes, the absence of intrinsic verdicts therefore excludes large within-cell components but not small ones. Slopes below about 0.05 per rank are mostly missed at this sample size, and 27 of the 32 genes lie below the 80% detection threshold. Under Kupffer judging, the three non-intrinsic genes that passed line 2 had within-Kupffer slopes of +0.028, −0.014 and −0.104, at least threefold below the 80% detection threshold in the tested direction, so in the genes for which an intrinsic verdict was reachable, a large within-cell rise was not missed. The exception is Hp, whose within-Kupffer slope is too imprecise (standard error 0.073) to exclude a moderate within-cell component. The calibration applies to Kupffer cells, and power is likely to be lower in smaller carrier compartments.

The one out-of-sample check at set level was null. In GSE107037, the second exact-age human dataset, the intersection-20 score showed no bend (permutation p = 0.644; n = 33 donors). Because this dataset was used for screening, it does not test the prediction in Section 3.5. This section thus describes an internally selected set, and whether its composition split applies to other cohorts is the subject of that prediction.

Because the candidate set was selected through a funnel that favours late-rising inflammatory genes, a composition result for this set could partly reflect its construction. We therefore repeated the decomposition on the published liver signatures of the 2026 study, scoring its age-up (601 genes), age-down (671), lifespan-up (397) and lifespan-down (398) lists in GSE328206 with the same pipeline and the same decision rule (Section 2.9). Over the full age span, none of the four lists met the rule for a change that is mainly compositional. The within-compartment share was 45.7% [35.5, 55.5] for the age-up list, 43.3% [6.9, 63.7] for the age-down list and 50.4% [−14.5, 81.2] for the lifespan-down list, and the lifespan-up list showed no detectable change over the full span. The composition term was still the largest point estimate (66–69%), but the 20-gene score, with 11.8% within compartments, reads composition far more strongly than these signatures, as its selection would lead one to expect. When the segments before and after the knot were decomposed separately, the age signatures reproduced the order seen for the 20-gene score. Before the knot their change lay mainly within compartments (79.1% for the age-up list and nearly all of the change for the age-down list), and after the knot the composition term accounted for most of it. The within-compartment share of the post-knot rise of the age-up list was 27.5% [13.9, 37.0], which meets the rule for a mainly compositional change, and the post-knot fall of the age-down list was likewise mostly compositional. The difference between segments excluded zero for the two age lists and the lifespan-up list, but not for the lifespan-down list. The lifespan-up list did not follow this pattern, and 96.6% [76.9, 106.0] of its post-knot rise lay within compartments. In this dataset, which is independent of the lists, composition thus dominated the late segment of the standard age signatures as well as of our own. The full-span result, by contrast, was specific to the myeloid-built signature, and the signature of lifespan extension rose mainly within cells late in life.

### 3.4 Intervention responses follow myeloid content and do not restore the declining arm

We scored the frozen sets in three intervention datasets that were not used for discovery or screening (Section 2.8) and asked whether lifespan-extending interventions move the scores and whether the declining arm recovers. The analysis was exploratory, and its interpretation rules were set before the scores were examined (Supplementary Section S8; Figure 5). All comparisons are of levels at the sampled ages and do not describe trajectories.

**Figure 5.**
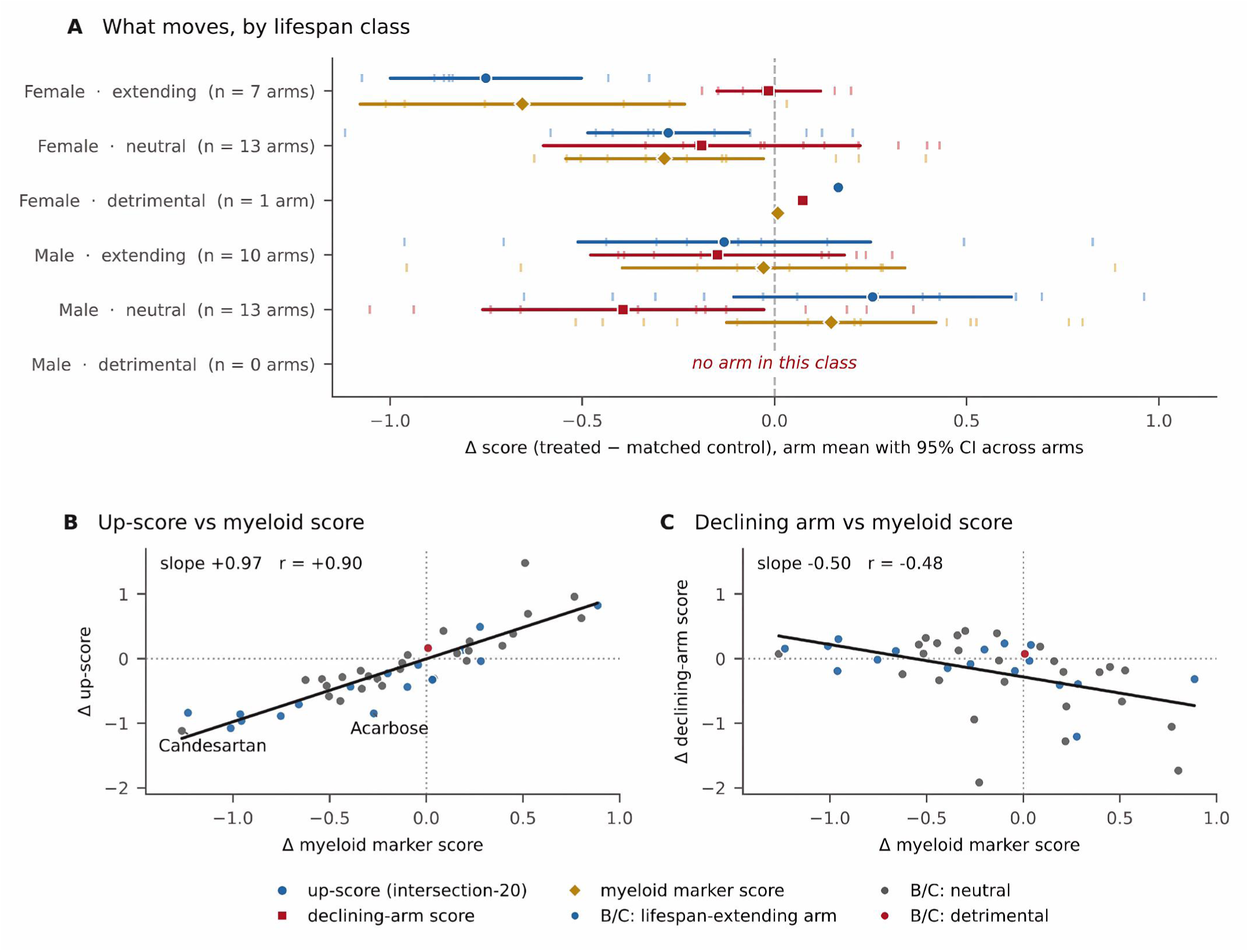
Intervention response of the frozen scores. Forty-four arms (21 female, 23 male) from GSE292884 (sampled at 22–23 months) and GSE131754 (20 months) were scored on the up-score (intersection-20), the declining arm and the myeloid marker score. **A** Mean treated-minus-control delta per sex and lifespan class, with 95% CI across arms. Ticks are arms (females, 7 extending, 13 neutral and 1 detrimental; males, 10 extending and 13 neutral). **B** Up-score delta against myeloid delta for each arm (slope +0.97; r = +0.90), with candesartan labeled at the extreme. **C** Declining-arm delta against myeloid delta (slope −0.50; r = −0.48). All panels compare levels at the ages sampled. Per-arm intervals are shown in Supplementary Figure S6.

#### Design

In GSE131754, the GEO age field turned out to be the age at the start of treatment. Caloric restriction, acarbose and rapamycin began at 12 months and were sampled at 20 months, and these are the late tests in this dataset (n = 3 per arm and sex, with matched littermate controls). The other arms were sampled young or before the knot (17α-estradiol and Protandim at 8 months, methionine restriction at 14 months and genetic models at 5 months). These arms cannot show reversal and are reported only in the Supplement. They are not inert, however. In the 8-month arms, the compounds moved the up-score in the ageing direction, opposite to their effect late in life (acarbose in females, +1.42 at 8 months vs. −0.85 late; 17α-estradiol, +0.78 in females and +0.92 in males, with no late arm; rapamycin in females, +0.40 vs. −0.43; caloric restriction in females, +0.04 vs. −0.89). We use the term reversal only for the late arms. In GSE292884, the ITP series, all arms were sampled at 22–23 months, at or after the knot, and compounds were classified by lifespan effect before scoring. In GSE48333, rapamycin was given from 4 months and the liver was sampled at 25 months.

#### The up-scores fall with the myeloid marker score

At 20 months in GSE131754, all three lifespan-extending interventions lowered all three up-scores in both sexes, with one small exception (rapamycin in males, core-12 score, Δ = +0.35). On the intersection-20 score, caloric restriction gave Δ = −0.89 in females and −0.96 in males, closing 72% and 113% of the control age gap, respectively, and acarbose and rapamycin moved the score in the same direction (Figure 5; Table S17). In males, caloric restriction overshot, with treated animals scoring below young controls. This suggests that the score is moved by something other than age, and we do not describe any of these changes as a reversal of the signature. Standardised effects were large (d ≈ −0.6 to −2.2), but intervals were wide at n = 3, so the result rests on a consistent direction across arms, sexes and scores. In most arms, the composition-adjusted deltas were smaller than the raw deltas (Table S17).

Across all 44 arms of the two late-sampled datasets, up-score deltas regressed on myeloid-marker deltas with a slope of +0.97 (r = +0.90; Figure 5B). This arm-level slope is a separate quantity from the within-animal coupling coefficient reported below, which it happens to match closely. This line mainly reflects the coupling of the two scores within animals and is not evidence of an intervention effect. In control animals, the two scores correlated at r = 0.92, and 10,000 sets of 44 pseudo-arms drawn from controls gave a median slope of 0.929 and a median r of 0.931. The observed slope (78.5th percentile) and r (10.3rd percentile) fell within this null, and the arms did not spread along the line more than expected from sampling noise (variance of myeloid deltas at the 60.3rd percentile and of up-score deltas at the 86.4th). Scatter around the line exceeded the null (residual variance at the 99.6th percentile; p = 0.0045), but a single arm, 1,3-butanediol in males (standardised residual +3.91), accounted for this excess. Without it p = 0.29, whereas removing any other arm left p ≤ 0.019. A null built from GSE292884 alone, whose controls are all old, gave the same result (p = 0.0001, and 0.23 without that arm). The regression shows that the score and the marker co-vary as their construction implies, and not that interventions act through myeloid content. Whether the interventions lowered myeloid content is a question about class means. Against the same null, female extending arms lowered the myeloid marker score (mean Δ = −0.656; p = 0.0021), whereas male extending arms did not (−0.028; 43rd percentile). In females, most of the fall in the up-score was predicted by this myeloid fall. The adjusted class mean was not significant with the pooled-control coefficient (p = 0.084) and was significant with the old-control coefficient (p = 0.041).

#### Specificity

In the ITP series, the female class means on the intersection-20 score (Table S18) followed the expected order, with extending −0.77, neutral −0.28 and detrimental (minocycline) +0.17, and the separation between extending and detrimental classes was D = 0.940 (10,000 label permutations; p = 0.0019). Because only one detrimental arm exists in females, this null depends mainly on which arm receives the detrimental label. The classification is sex-specific. Canagliflozin is neutral in females and extending in males, and minocycline is detrimental in females and neutral in males (Supplementary Section S8). Of the six female score-level D tests, the intersection-20 and bend-37 separations remained significant after Bonferroni correction (α = 0.0083), whereas the core-12 separation did not (p = 0.0148). In males, D is undefined because no male arm is detrimental. The three-class ordering occurred in 25.3% of random labellings and is reported only descriptively.

The largest single fall in the dataset came from candesartan, a lifespan-neutral angiotensin-receptor blocker (Δ = −1.117 in females, more than any extending arm; p = 0.16 as a single arm of three animals). In males, it moved the up-score and the marker score slightly upward together (+0.39 and +0.45). Myeloid adjustment absorbed its fall completely on all three up-scores, and the adjusted intersection-20 delta changed sign (+0.082; Table S19). Absorption above 100% arises from applying a coefficient estimated in controls to treated animals whose marker score moved further. Removing candesartan kept the class ordering and widened the gap between extending and neutral classes (0.498 to 0.568). On the adjusted intersection-20 score, the female extending arms averaged −0.02, the neutral arms −0.005 and the detrimental arm +0.16 (Table S18), indicating that the class separation comes from the myeloid marker score. Two arms moved beyond composition, although no null was available for them. Captopril, a lifespan-extending ACE inhibitor that acts on the same renin–angiotensin axis, lowered the intersection-20 score (Δ = −0.325) while its myeloid delta moved in the opposite direction, so its fall remained after adjustment (adjusted Δ = −0.355). In males its adjusted delta was near zero. In leave-one-animal-out analysis its raw delta ranged from −0.612 to −0.002, whereas its adjusted value was stable (−0.425 to −0.268). Acarbose in GSE131754 females was the second case (Δ = −0.85; adjusted Δ = −0.60).

Candesartan is not the only arm whose reading changes under the adjustment. Across all 44 arms, 17 met the same point-estimate standard, candesartan in females among them, and 11 met a stricter standard in which the unadjusted interval excludes zero and the adjusted interval includes it. The coefficient is estimated separately in the controls of each stratum (four values, 0.85 to 0.95). Across its 95% interval the point-estimate count ranges from 9 to 19 arms and the stricter count from 6 to 11. The reading that a substantial minority of arms have their apparent response located in the cell mixture holds down to 0.75 times the estimated coefficient, below the lower bound of that interval. A wider stress range is reported in Supplementary Section S15.5. The cases that bear on the use of these scores as readouts involve lifespan-extending regimens. In females, late-start rapamycin fell by 0.837 and reversed to +0.331 after adjustment, rapamycin with acarbose fell by 0.860 and was absorbed completely (+0.052), middle-start rapamycin with acarbose was 89% absorbed, and the two caloric-restriction arms of GSE131754 were 78% and 84% absorbed; late-start rapamycin and MIF098, both female, reversed sign. The three lifespan-extending rapamycin arms remain reversed across the whole 95% interval of their stratum coefficient, with reversal points at 0.538, 0.708 and 0.840 times its estimated value against a lower bound of 0.850, so the third is marginal. What is in question is not that these regimens extend lifespan but the reading of their effect on the score, which in these arms is almost entirely a myeloid movement rather than a reversal inside cells. Three cautions apply. With three animals per sex per arm, only 4 of the 44 arms have an unadjusted interval excluding zero, so these are point-estimate readings of the same strength as the candesartan example and not independent significant results. The adjustment applies a coupling estimated in control animals to treated arms whose myeloid scores moved further than controls vary. And an absorbed effect is not a null effect; it is an effect located in the cell mixture. Caloric restriction is independently reported to shift hepatic macrophage polarisation in aged animals[71], so an effect absorbed by the myeloid term in those arms is consistent with a real effect that sits in the cell mixture.

The four coefficients differ in how well they are determined, and the counts above depend on the weakest of them. Two of the four strata come from GSE131754, where each is estimated from six control animals, and in its male stratum the interval includes zero, so for arms in that stratum the coupling is not established. That stratum holds three arms and contributes one of the 17 point-estimate flags (caloric restriction in males) and none of the 11 under the interval standard. Removing it leaves 16 flags (9 to 18 across the coefficient interval) and 11 (6 to 11); removing GSE131754 altogether leaves 14 (9 to 16) and 11 (6 to 11). The interval-standard count is therefore independent of that cohort, each of its eleven decisions resting on the GSE292884 strata with 24 control animals each, whereas the point-estimate count depends on GSE131754 for three of its seventeen flags, namely caloric restriction in both sexes and rapamycin in females, each of which reverses within its own wide interval. Per-stratum counts are given in Supplementary Section S15.6.

The caloric-restriction overshoot in males and the candesartan result point in the same direction. Caloric restriction changes adiposity, liver fat and systemic inflammation, all of which affect the myeloid compartment, and candesartan affects that compartment pharmacologically without extending lifespan. In both cases, the score appears to follow a compartment that diet and drugs can move independently of lifespan.

The published signatures of the 2026 study gave a partly different picture in GSE292884. Because their lists were derived in part from the same animals, this comparison is descriptive. In control animals, the standard scores were coupled to the myeloid marker more weakly than the 20-gene score, so composition adjustment changed their class-level effects little. Pooled over the control animals of the intervention cohorts, the coefficient was 0.427 [0.239, 0.614] for the age-up list, −0.001 [−0.092, 0.090] for the age-down list, and 0.220 [0.077, 0.362] and 0.258 [0.117, 0.400] for the two lifespan lists, against 1.003 [0.903, 1.102] for the 20-gene score scored in the same 60 control animals. Each list’s own arms were adjusted with its own coefficient. The 20-gene score’s primary estimate, pooled over all strata of both intervention cohorts, is 0.967 [0.868, 1.066] (n = 72), and is the one used for the adjustments reported below. Adjusting each list with its own coefficient changed the reading of 3 of 38 arms for the age-up list and of no arm for the other three, against 17 of 44 for the 20-gene score. For the lifespan-up list, adjustment moved four additional arms’ intervals off zero (1 to 5 of 38), so where coupling is weak the adjustment uncovers effects rather than removing them. The four published lists were scored only in GSE292884, so their denominator is 38. The few changes they do show under the interval standard are mostly intervals moving off zero rather than effects absorbed. The share of an intervention response that composition can account for is therefore a property of the particular list, and it differs by an order of magnitude between lists in current use (Figure S14). The coefficient can be estimated in any study’s own controls, and we recommend reporting it (Box 2, item 1). The candesartan case was reproduced. In females, candesartan lowered the age-up score by 0.499. Adjustment absorbed 106.8% of this fall with the coefficient from pooled young and old controls and 78.9% with the coefficient from old controls, returning it inside the pseudo-arm null, as it did for the 20-gene score (107.3%). On the two lifespan scores, adjustment absorbed only 37–55% of the candesartan fall, and on the lifespan-down score the adjusted effect stayed in the lower tail of the pseudo-arm null (2nd–4th percentile).

#### Sex

The cohorts disagreed with respect to sex, so we make no sex-general claim for these scores. In GSE314817, the bends were male-led. Per-sex hinge fits were supported by permutation in males for all four scores (p = 0.002 to 0.006; Table S20) and were only nominal in females, with the same direction and knot. The ITP cohort showed the opposite pattern. Its female controls separated clearly (intersection-20 age gap +0.813), and the specificity result was found in females, whereas its male controls barely separated (age gap +0.117), leaving no male class pattern to test. Because males separated well in GSE314817 and in GSE131754 (age gap +0.852), the poor separation appears specific to the ITP males. We treat it as a limit on the scope of our results and as evidence against their generality.

#### Late rapamycin

In GSE48333, all animals were 25 months old, so no age gap could be computed. Lifelong rapamycin lowered the myeloid marker score in females (Δ = −0.54) but lowered the intersection-20 score much less (Δ = −0.16; adjusted Δ = +0.29), and in males both scores changed little (Table S17). This is the best-powered contrast in the record (21 treated vs. 16 control females), on an array platform, and in females it departs from the coupling line of the 44 late arms. It is not part of the 44-arm regression, which uses the two RNA-seq series sampled at 20–23 months (Supplementary Section S1.11).

#### The declining arm is not restored

In the 20-month arms of GSE131754, the G3 and declining-arm deltas straddled zero (Table S17). However, in the controls of this strain the arm had not yet fallen by 20 months, so there was little to restore. In GSE292884, the arm had fallen in female controls by 22–23 months (age gap −0.44). The extending arms did not detectably restore it, and there was no class separation (extending +0.03 vs. neutral −0.19; p = 0.78). This null is underpowered, because a true 50% restoration of the female deficit would have been detected with a probability of only 0.06–0.29 per arm and 0.28 for the pooled arms. No arm moved the declining arm upward beyond its interval. In males, the neutral arms sat below zero as a class (−0.39 [−0.76, −0.03]; Figure 5A), and 2 of the 44 arms excluded zero (late-start rapamycin in males and sulindac in females), about as many as expected by chance.

The declining arm is not independent of composition. Across the 44 arms, its deltas moved against the myeloid deltas (slope −0.50; r = −0.48; Figure 5C). This is expected if a falling myeloid share raises the hepatocyte share in which the arm is measured, and in that case arms that lowered myeloid content should also have raised the declining arm. Adjusting for composition, with the coupling coefficient of the arm estimated in controls, turned the null result into a bound. In GSE292884 females, the adjusted response of the extending arms excluded restoration of more than 25–30% of the age deficit, depending on whether the coefficient was estimated in old controls or in all controls (without adjustment, only restoration above 66% was excluded). The point estimate lay about one age deficit below the old controls (restoration fraction about −0.95). Across all female extending arms, the adjusted delta was −0.297 [−0.494, −0.100] (p = 0.009) with the old-control coefficient and −0.226 (p = 0.088) with the pooled coefficient. In rapamycin-containing female arms it was negative under both coefficients (−0.414, p = 0.014; −0.395, p = 0.035). In males, and in arms without rapamycin, it was zero. G3 followed this pattern only in females with the old-control coefficient (−0.158, p = 0.043). These values apply a control coupling to arms whose myeloid scores moved further than controls vary, and they are one of several sex-, coefficient- and score-specific tests. Our results indicate only that female extending regimens, particularly those containing rapamycin, left the declining arm below the level predicted from their myeloid change.

The decline of the arm with age is not a dilution effect. In the single-nucleus data, the 22-gene arm fell within hepatocytes (−0.205 per rank [−0.323, −0.087]; p = 0.0011), which accounts for about 84% of its whole-liver decline, and the decomposition placed 77.9% of the decline within compartments (Section 3.3). The G3 programme score, however, did not localise clearly (hepatocyte p = 0.056; Supplementary Section S7), and in GSE292884 females, myeloid adjustment attenuated 43% of the bulk age gap. In the published lists of the 2026 study, the declining arm was enriched among age-down genes (7 of 22 genes, 6.4-fold, p = 6.7e-5, significant after Bonferroni correction across 20 overlap tests; Table S21). None of its genes was in the lifespan-up list. Oxidative-phosphorylation genes were also absent from the lifespan-down list, however (0 of 196 vs. about 5.8 expected; p ≈ 0.003), which suggests that lifespan extension in that resource does not lower them. These lists and GSE292884 are derived from the same animals.

Taken together, these results suggest that the two halves of the candidate set are different objects located in different compartments. The up half reflects myeloid content and moves whenever the marker score moves, whereas the down half falls inside hepatocytes. A reduction in myeloid abundance in the ageing liver has precedent. In rat, caloric restriction reversed the age-related increase in infiltrating macrophages, neutrophils and plasma cells in liver [40], that is, in the recruited rather than the resident population. The down half fell with age in every resource, in line with the decline of mitochondrial and energy-metabolism genes [7] and of mitochondrial fitness in periportal hepatocytes [14], and the interventions did not detectably restore it at the ages and doses sampled. This was unexpected, because the 2019 common lifespan signature includes up-regulation of oxidative phosphorylation. ADHFE1, the only down gene in the core, belongs to this unrestored half. The two halves also differ in their support. The bend of the up half replicates across datasets, whereas the programme-level bend of the down half rests on one batch-bound dataset. The down-arm result rests on its localisation within hepatocytes and on an underpowered non-response.

#### Shape in the 2026 series

In the 2026 series, untreated controls are available at only two ages (4–6 and 22–23 months), so the late-life shape could not be tested.

### 3.5 A post hoc prediction for an independent cohort

Because the late bend of the leading candidates is mostly a property of the cell mix, a forward claim that ‘these genes will bend’ would treat a change in cell mix as gene regulation. We therefore state the prediction in a composition-first form, before any test cohort exists. Its object is the intersection-20 score (the 20 genes standardised within cohort, sign-aligned and averaged), together with the myeloid marker panels described in Section 2.6.

The prediction has two parts. **Gate.** In a new cohort that meets the requirements below, the best one-knot fit of the unadjusted intersection-20 score must outperform the linear fit under the same permutation scheme and bend in the late-steepening direction. If it does not, the prediction fails in that cohort. **Positive arm.** The myeloid marker score, scored in the same way, will also show late-life acceleration in the same cohort. A third quantity, the ratio of the composition-adjusted to the unadjusted post-knot slope increment, is reported with its bootstrap 95% interval but is not part of the prediction. In the discovery data this ratio is about one quarter (see below). If the interval in a test cohort lay entirely above 0.5, the cell-intrinsic share would be the larger one and our composition-first interpretation would be wrong. At the specified cohort size, however, the interval will almost always include 0.5, so the ratio is reported rather than tested.

The cohort requirements are part of the prediction. The cohort must have exact ages (no bracket midpoints), biopsy or surgical tissue rather than post-mortem material, at least 80 donors, and at least 20 donors above relative age 0.67, so that the late segment is sampled. Because the discovery bend was seen in a disease-adjusted cohort and not in healthy surgical tissue (Section 3.3), the disease composition of the test cohort must be reported, and a gate failure in healthy tissue alone would not bear on the composition result. GSE107037 cannot serve as the test cohort, because it was used to screen the human pool (Supplementary Section S3), and no other cohort in the present record qualifies. The requirements are not exotic, and a surgical or biopsy series with recorded exact ages and enough donors past 60 years would meet them; what the public record lacks is such a series with liver expression attached, rather than any unusual property. We state the prediction so that it can be tested when one appears, and we note that it cannot be tested today.

The 0.5 reference value was set after the discovery ratios had been seen (0.249 in mouse, bootstrap 95% CI [−0.187, 0.680]; 0.263 in human, [−0.150, 0.462]; Table S15), so it is post hoc. With the discovery effect size, an 80-donor cohort would pass the gate with a probability of 0.78. This effect was, however, estimated in the dataset that selected the set and is probably inflated. If the true effect is half as large, the power of the gate is 0.26 and reaches 0.8 only at about 330 donors, so a gate failure at 80 donors would say little about a halved effect. The ratio cannot be estimated precisely at 80 donors. When the true ratio is 0.6, its interval clears 0.5 with a probability of only about 0.09, and this probability reaches 80% only at about 800 donors. In the near term, the prediction can be tested through its gate and its positive arm (simulation details in Supplementary Section S1.12).

Existing types of data could test the composition result sooner. A second single-nucleus liver dataset with ordered or exact ages would allow the 32 verdicts to be re-judged outside GSE328206, spatial data would test the carrier assignments in tissue, and a bulk cohort with measured cell fractions would replace the marker-score covariate.

## 4. Discussion

We re-analysed 16 public liver datasets to ask whether ageing programmes change linearly, and then how far the readings of a late-life signature diverge: whether its rise is a change inside cells or a change in the cell mixture, and whether the same reading governs what the signature reports when it is used to judge an intervention. Our results show that the late rise of a cross-species candidate signature, which consists mostly of myeloid genes, is largely a change in myeloid content. In single-nucleus data, a direct decomposition placed at most 22% of the whole-liver rise within cell types, and no candidate gene was cell-intrinsic in the compartment that expresses it, although small within-cell changes could have been missed. In healthy human liver, we detected no rise in either myeloid content or the score. The interferon programmes were an exception, because they rose partly inside hepatocytes. As a new finding, we show that this pattern extends beyond our own signature. In the published liver age signatures of Tyshkovskiy et al. [4], composition also accounted for most of the change after the knot, although not over the full age span.

Two findings bear directly on intervention studies. First, the signature moved with the myeloid marker score to the extent that their coupling in control animals predicts, so this co-movement does not indicate a mechanism. Intervention effects appeared only in class means and only in females, in whom lifespan-extending regimens lowered the myeloid marker beyond sampling noise. Second, the declining arm changed mostly within hepatocytes and was not restored by the interventions we examined, and where the arm had fallen we could exclude restoration of more than 25–30%. Both halves follow trajectories that steepen late, at 18–21 months in mice and at or after 59 years in the one human dataset that resolves the timing. On published age equivalences, 21 mouse months correspond to roughly 55–63 human years [41, 42]. Several analyses gave null results. Strict per-gene replication was empty, neither out-of-sample screening axis was certified, and the methylation layer neither bent with expression nor was coupled to it.

When is the composition term a confounder, and when is it the outcome? The adjustment subtracts the part of a score’s movement that tracks myeloid content, and if an intervention acts by slowing age-associated myeloid accumulation, that part is the effect rather than a nuisance. The distinction is not statistical. It depends on the claim: a claim that an intervention slows ageing inside hepatocytes is confounded by composition, and the adjustment is the right correction, whereas a claim that an intervention reduces age-associated inflammation is a claim about composition, and the adjustment removes the finding. The present data cannot settle which claim an arm supports, because a single late age cannot separate a slower trajectory from a lower level. What the adjustment does establish is where the signal sits: for the intersection-20 score the treated-minus-control difference is largely a difference in myeloid content, whatever one concludes about mechanism. Two observations argue that it is not simply erasing real effects. For the weakly coupled published lists it moved intervals off zero more often than onto it, so it corrects in both directions rather than acting as a filter. And three lifespan-extending rapamycin arms in females stayed reversed across the whole coefficient interval, so it does not remove every effect in arms where lifespan extension is established.

Accounting for cell composition has been standard in blood epigenome studies since Jaffe and Irizarry [43] showed that composition explains much of the age-associated variation in methylation and that the problem arises in any heterogeneous tissue. For expression, Yu and He [16] found by deconvolution that changes in composition were the main factor in temporal transcriptome change across the human lifespan. Estimated proportions, however, cannot distinguish more cells from more transcript per cell, and the within-carrier test and the direct decomposition used here add that distinction. Comparable accounting has not been standard for liver expression. Our human single-nucleus data suggest a corollary, namely that a score that reads composition shows an age trend only where composition changes with age. Whether a signature appears to age may therefore depend on who was sampled, including disease status and how the tissue was obtained. A similar dependence has been reported in blood. There, retrotransposon transcripts did not track chronological age in three cross-sectional cohorts of about 1,700 people but did track inflammatory and senescence-associated signatures [44], and the age-associated chromatin accessibility signature of peripheral blood combines a falling share of naive CD8+ T cells with remodelling inside memory CD8+ T cells, two sources that only sorted subsets could separate [45]. In liver, ‘inflammaging’ appears to cover at least two processes, a myeloid compartment that expands and changes state late in life [13] and an interferon response inside hepatocytes, and the metabolic decline is a third. An inflammatory signature built mostly from myeloid genes and used as the readout of an anti-ageing intervention in liver is likely to read mainly myeloid content. Such a signature will move whenever an intervention moves that compartment, including drugs such as candesartan that do not extend lifespan, and it cannot be interpreted without a measurement of composition.

A share and a number are different quantities, and our data measure the first. A compartment’s share of a tissue rises either because that compartment expands or because another shrinks, and in GSE328206 the hepatocyte fraction fell by 0.0794 per age-group rank while the Kupffer and non-resident myeloid fractions rose by 0.0217 and 0.0181, so the largest single movement is the loss of hepatocytes. Grouping the compartments and moving them one group at a time showed that the myeloid shift nevertheless carries about twice what hepatocyte dilution carries (Section 3.3), so the score does not simply track hepatocyte dropout. For a bulk readout the distinction does not change what the score measures, because a bulk score reads shares whatever produces them. For the biology it matters, and the published evidence does not settle it. In the mouse ageing cell atlas the relative number of hepatocytes fell with age while the number of Kupffer cells quantified by staining for Clec4f did not change, and cells positive for both Clec4f and Il1b increased [37], a pattern in which a resident population of constant size comes to occupy a rising share and changes state. In primate liver the denominator behaves differently, with hepatocyte proportions unchanged and immune proportions rising, confirmed by immunostaining [46]. Shares and counts can be told apart only by counting cells per unit of tissue, which no dataset in this record provides.

One measurement issue runs underneath all of this. A share of nuclei is not a share of cells. Hepatocyte nuclei are large and often polyploid, nuclei release differs between parenchymal and immune populations, and aged liver is more fibrotic than young liver, so recovery efficiency can itself change with age and could in principle produce a rising myeloid share on its own. The checks the data allow argue against the simplest form of this threat (Section 3.3): recovery does not drift with age at the whole-library level, the myeloid rise is present in absolute recovered counts, and the ploidy proxy moves in the direction that makes the composition term conservative. What remains open is compartment-specific recovery, since the deposit carries no input denominator and no spike-in. The in situ count of Clec4f-positive cells in the mouse ageing cell atlas did not change with age [37], which is the more direct measurement and does not agree with an expanding resident compartment, so the disagreement between that count and our shares is not resolved.

The candesartan result could be taken to mean that the score is a non-specific inflammatory readout that any anti-inflammatory or renin–angiotensin-blocking drug can lower. We agree, and for this reason we do not regard the score as a measure of ageing or of the efficacy of an intervention against ageing. The argument would undermine only a claim that we do not make, namely that the score measures an ageing programme inside cells. The arms that moved beyond composition (captopril, and acarbose in females) showed small and fragile effects (Section 3.4). Tracking age does not show that a score measures the process after which it is named [47], and the metabolic arm should not be assumed to move with the inflammatory one. In our data, it fell with age in every resource and was not restored by the interventions sampled. Venet et al. [48] reached a similar conclusion for outcome signatures, most of which performed no better than random gene sets of the same size, and showed that an association alone does not establish a mechanism. This raises a broader question for the field. Is a change in cell composition alone a sufficient outcome for an intervention to count as slowing ageing, or should such a claim require a change inside cells? Our position is that it should not, on its own. A change in cell content is a real change in the tissue and may well be beneficial, but drugs and diets move the myeloid compartment without extending lifespan, so a compositional shift is evidence that the tissue has changed and not that its rate of ageing has. A claim of slower ageing should rest either on change inside cells or on a demonstrated displacement of the trajectory. Either way, liver ageing scores should be reported together with their composition accounting, stating what remains after adjustment and which half of the signature the score reads.

TNF illustrates how the two lines of evidence relate. Tnf rose inside Kupffer cells (+0.307 per age-group rank; p = 1.9e-5) and inside non-resident myeloid cells (+0.267; p = 0.042), and its within-Kupffer interval included the whole-liver slope, which indicates a real within-cell rise of bulk magnitude. Yet the composition covariate absorbed 99% of its bulk bend statistic (adjusted p = 0.83). Both results hold, because they answer different questions. Per-cell Tnf expression rises in both myeloid compartments, and the bulk curve is the product of more cells each expressing more, a product that the marker score tracks almost completely. ‘Intrinsic’ and ‘composition’ are thus two factors of one product, and the verdict classes record which factor the available data can detect. An intervention could move the same bulk curve either by lowering per-cell expression or by slowing the expansion of the compartment, and the two routes involve different biology.

Two explanations could account for the knot. The first is that the knot marks the point at which a different process begins to dominate the tissue signal, and does not mark the onset of ageing. In this view, change before the knot would be slow and largely within cells, and after the knot an expanding myeloid compartment would drive the bulk signature. The timing in our data is consistent with this explanation. The rise of the up half is mostly compositional, and its knot coincides with that of the myeloid marker score (18 months in GSE314817). When we decomposed the two segments separately, composition changed in both arms only after the knot, and the only change before it was a within-compartment decline in the declining arm (Section 3.3). However, we could not establish that within-cell change comes first and compositional change later. For the declining arm, the within-compartment share was 98.4% before the knot and the composition share was 48.8% after it, but the increase between segments had a wide interval (+47.0 percentage points [−90.0, +336.7]), and the total pre-knot change was not significant. Two further observations argue against a simple version of this explanation. The oxidative-phosphorylation decline also steepens late (Section 3.1), and most of the composition term comes from Kupffer cells, whereas monocyte recruitment would predict a larger contribution from the non-resident population (Section 3.3). The second explanation is a smooth convex change that our sampling turns into an apparent bend. With four or five candidate knot positions, we cannot distinguish a threshold, such as a self-reinforcing recruitment process, from such a smooth change. Densely sampled time courses with measured cell fractions, and recruitment-deficient mouse models, would allow a direct test of these explanations.

The declining half is harder to interpret. Its 22-gene arm falls inside hepatocytes and was not restored by the interventions sampled, whereas its programme score, G3, does not localise clearly and was higher at every age in long-lived Ames dwarf mice (see below). Two explanations are possible. The first is suppression. In females, the composition-adjusted responses of extending arms lay below the level predicted from their myeloid change (Section 3.4), but this estimate extrapolates a control coupling and holds only in females. The second, which our data cannot examine, is irreversibility. What the arm measures, for example lost mitochondrial mass, accumulated mitochondrial DNA damage or lost hepatocytes, may not be rebuilt on the timescale of an intervention. Distinguishing these explanations would require an intervention begun before the decline, or one that repairs the damage directly.

A third reading is worth stating, because it differs from the first in what it attributes to the knot rather than in what it predicts for the data. On the first reading the knot marks a change in which process dominates the tissue signal and not the onset of anything; on this one the compositional switch is the downstream consequence of a metabolic threshold being crossed, so that the knot does mark something about the tissue. Deregulated nutrient sensing and mitochondrial dysfunction are themselves hallmarks of ageing [9, 10], which places metabolic failure inside ageing rather than beside it as a confounder. Our data are compatible with such a sequence without establishing it. The declining arm falls inside hepatocytes, is the only change we detected before the knot and was not restored by any of the 44 arms, with restoration above 25–30% excluded; the rising arm is compositional, and the three regimens that absorb it, caloric restriction, rapamycin and acarbose, all act on nutrient sensing. The segment ordering that this reading requires is the one our data could not establish, since the increase in the composition share between segments had a wide interval and the pre-knot change was not significant. The reading also makes a prediction that our human data neither confirm nor contradict: if the bend requires metabolic failure, then old donors whose metabolism is preserved should lack it. That is consistent with the absence of a detectable rise in the 36 healthy or normal donors of GSE210077 [36, 39], but it is not evidence for it, since that cohort is underpowered. Cohorts stratified by metabolic phenotype, and young animals with diet-induced metabolic disease, would separate an age-dependent bend from the onset of metabolic failure.

We framed the prediction in Section 3.5 around composition on purpose. A claim about a gene list would treat a change in cell numbers as gene regulation, and it could be confirmed or refuted for the wrong reason. The prediction instead commits to a composition score that accelerates late, to a gate on the shared bend and to a reported ratio for what remains after adjustment. If the discovery effect holds, the gate passes with a probability of 0.78 at the specified cohort size, although selection has probably inflated this effect, and the ratio becomes precise only at about 800 donors. Signatures in this field are usually validated retrospectively in existing cohorts [22], and prospective tests of this kind are less common.

Living longer and ageing more slowly are different outcomes, and only the second can be read from a trajectory. Survival analysis separates a change in the Gompertz intercept, which reflects the level of risk, from a change in its slope, which reflects the rate of ageing [49]. In flies, dietary restriction lowers the level and reduces short-term risk within days at any age [50]. Pace-of-ageing measures address the rate directly. DunedinPACE was built from within-person decline over two decades [51], and in a randomised trial caloric restriction slowed it, whereas level-type clocks did not change significantly [52]. A one-knot trajectory adds a turning point. The treated trajectory can be written as the control trajectory shifted in time and level, f_T(t) = f_C(t − τ) + δ, with a post-knot slope multiplier ρ. A comparison at one age detects only the sum of these effects and of any change in cell mix. A pure offset (δ ≠ 0, τ = 0, ρ = 1) leaves the treated animal ageing at the untreated rate. A delayed bend (τ > 0) adds time before the late segment begins, and a flatter late segment (ρ < 1) slows the decline once it has begun. An intervention started after the bend can at most reset the level and flatten what follows. On a monotone curve, an offset and a time shift look the same at one age and can be distinguished only with ages on both sides of the knot (Figure 6). In this model, slowing ageing means delaying the bend or flattening the slope beyond it. A delay is measured in time, which can be compared between studies and species, whereas a flatter slope is measured in score units per unit of time.

**Figure 6.**
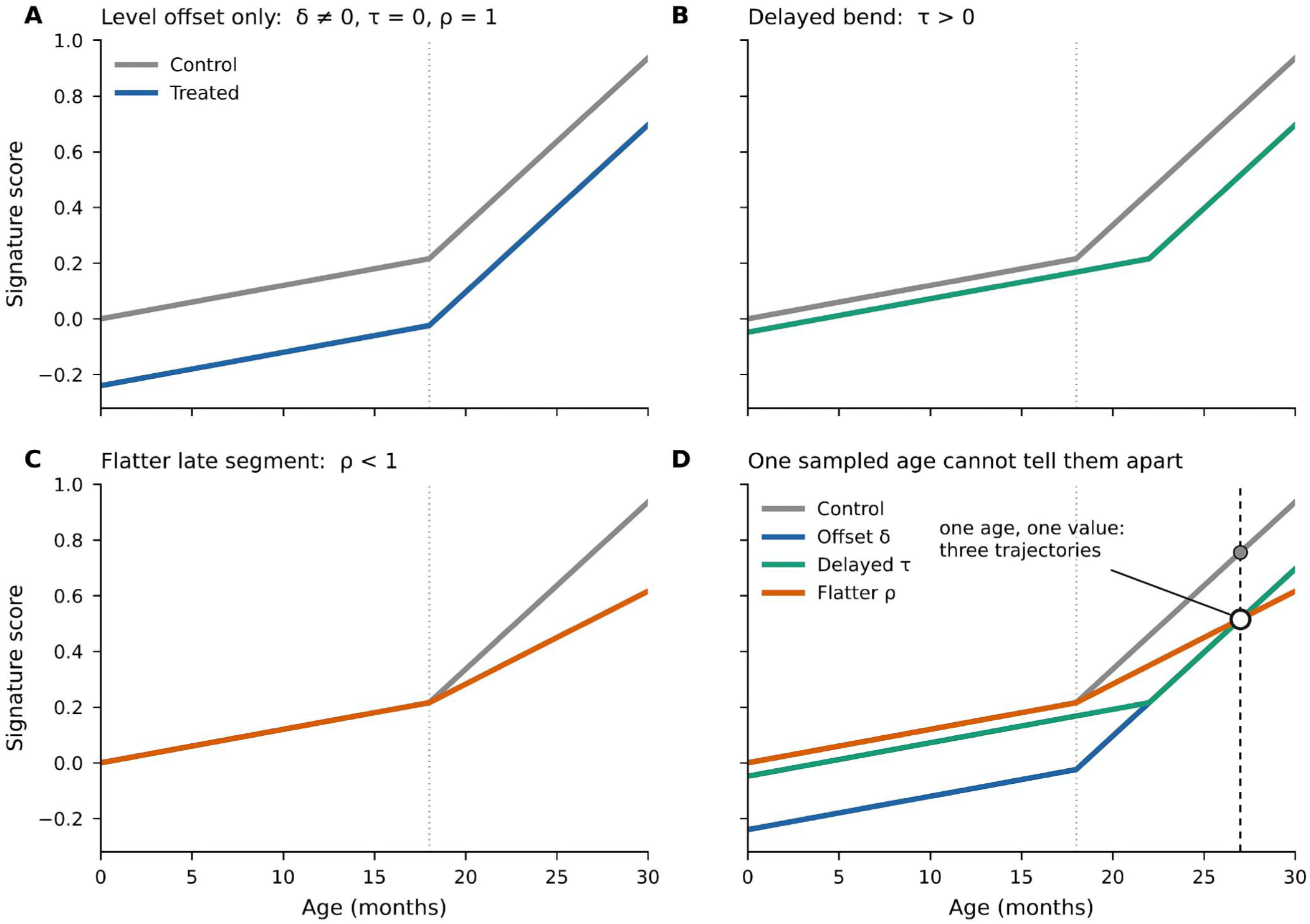
The shape standard (schematic; synthetic curves, not data). The control trajectory (grey) rises slowly before the knot at 18 months (0.012 per month) and about five times faster after it (0.06 per month), because ageing change continues before the bend and the knot marks where its rate changes (dotted line). Panels A–C show three treated forms of f_T(t) = f_C(t − τ) + δ, with a post-knot slope multiplier ρ. **A** A level offset only (δ = −0.24, τ = 0, ρ = 1). **B** A delayed bend (τ = +4 months). **C** A flatter late segment (ρ = 5/9). **D** At a single sampled age (27 months, dashed line), the three treated forms give the same value (0.52, compared with 0.76 in controls). A single-age comparison therefore cannot distinguish them, whereas ages on both sides of the knot can. Two further forms are not drawn. One is a downward reset after the bend, the most that an intervention begun after the knot can achieve. The other is a change in cell composition, which lowers a composition-sensitive score under any of these shapes and can be separated only by measuring composition (Section 2.3). Multi-age probes of the standard are shown in Supplementary Figure S2.

The value of a delay depends on which turning point moves. The up half of the candidate set reads myeloid content, which diet and drugs can move with or without an effect on lifespan (Section 3.4), so delaying its knot would delay an immune-demographic change whose functional meaning is unknown. The down half falls inside hepatocytes, but its programme-level bend rests on one batch-bound dataset, so no mitochondrial turning point has yet been established. Neither half has been shown to mediate lifespan.

Our analyses suggest three constraints on study design. First, a displacement test must sample beyond the displaced knot. With the human knot at or after 59 years in the adjusted cohort and at 71 years in the disease-free stratum, detecting a ten-year delay would require donors into their mid-eighties. Second, the knot grid must extend well beyond the expected knot, because 7 of the 19 supported knots here sat at their grid maximum. Third, locating a changepoint requires more data than detecting a change in slope. In the simulations described below, a two-arm study needed about 144 animals to detect a six-month delay of the knot with 80% power, compared with 80 donors for the gate in Section 3.5. This requirement is larger than that of the gate, although not by an order of magnitude, and it applies only to delays of about six months.

Two public intervention series sampled at several ages allow a first look (Figure S2). Neither could test displacement, because each has three ages with the knot fixed at the middle one, so only the post-knot slope can be compared. In long-lived Ames dwarf mice (GSE3150 [53]), the mitochondrial (G3) score declined at the same rate as in controls but was about 0.35 z higher throughout, already at the youngest age. Under the standard proposed here, this is an offset rather than a slowing, although a single-age comparison would have interpreted it as a younger liver. The series ends at 22–24 months, before the late life of the dwarf mice, and the intersection-20 score showed no late rise to slow. In mice given rapamycin early in life (GSE207865 [54]), the late rise of the intersection-20 score was about 36% shallower than in controls. However, the interval ranged from complete flattening to slight steepening (p = 0.27), the sexes were pooled although lifespan extension was reported in males, and the declining arm fell in parallel. We propose that claims to have slowed liver ageing report the displacement of the bend in years and the slope beyond it, together with the level. A level can still serve as a surrogate where it has been calibrated against lifespan, as lifespan signatures have been, but on its own it does not support a claim that ageing has slowed. Our data show neither displacement nor flattening. Box 2 lists the reporting items that follow from this analysis and from the composition results.

How large must an intervention study be to test these claims? We simulated two-arm studies in which the control arm followed the GSE328206 trajectory of the 20-gene score (knot at 18.6 months). The treated arm had a delayed knot (τ), a flatter post-knot slope (ρ) or both, and τ and ρ were estimated in one joint fit (Section 2.9; 105,000 simulated trials). A six-month delay was detected with 80% power by six age points with 12 animals per point and arm (144 animals in total; power 0.802 [0.776, 0.826]) or by five points with 16 (160 animals; 0.808). At the design of the discovery study, five points with 8 animals per point and arm, the power was 0.55, and adding age points helped more than adding animals per point. Halving the post-knot slope (ρ = 0.5) required five points with 12 animals (120 animals; 0.858). A three-month delay and a 30% flatter slope (ρ = 0.7) did not reach 80% anywhere on the grid (maximum 0.587 and 0.754), so effects of this size cannot be established at practical sizes. The two parameters were not symmetric. A pure six-month delay triggered the slope test with a power of at least 0.80 from 32 animals per arm, because a knot that has moved, read at a fixed knot, looks like a flatter slope. A pure slope change rarely triggered the delay test (power at most 0.24), and a concurrent slope change lowered the power of the delay test (maximum 0.788 with ρ = 0.7 and 0.730 with ρ = 0.5). Delay and slope therefore have to be estimated together, because a slope comparison at a fixed knot can mistake a delay for a slowing. The tests were conservative under the null (size 0.001–0.038), so these powers understate what a test of nominal size would achieve, but they assume the discovery effect sizes, which are probably inflated, and no batch, litter or sex structure.

### Box 2.

Reporting any liver ageing signature as an intervention readout

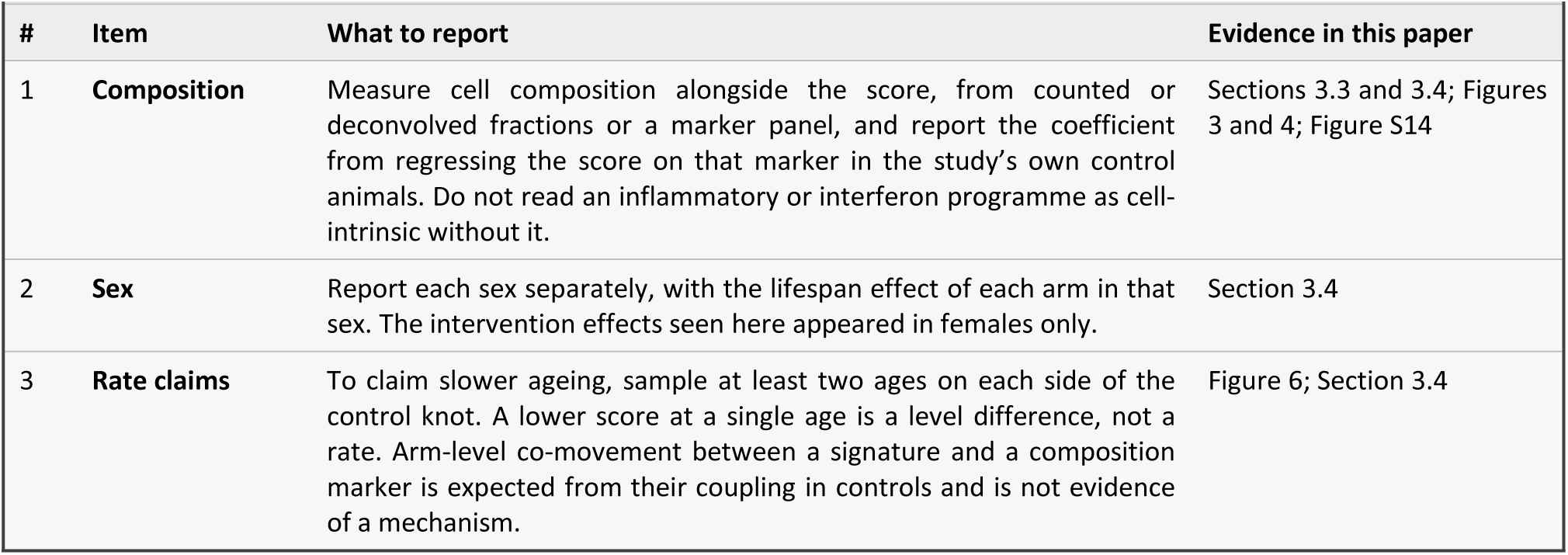

We compared studies by shape and not by slope, because effect sizes reflect the platform, normalisation, age range and units of each study. In our data they did not transfer between species, and the human–mouse per-gene concordance on raw effects was ρ = +0.18, with sign agreement at chance level. Direction, relative knot and steepening ratio are unit-free, and on these features the two species shared a small core that exceeded the no-association and linear expectations but not gene sets matched for myeloid content (Section 3.2). Rescaling age by its maximum follows the approach of methylation clocks [21]. The trend rule gives up per-gene certainty in exchange for this comparability, and we measured its false-positive content against both nulls (Section 3.2). Within a single study, slopes remain appropriate.

Late or non-linear ageing changes have been reported before. Schaum et al. [8], the source of GSE132040, described immune and inflammatory gene sets rising with age across mouse organs in coherent trajectory groups, and a four-study meta-analysis of mouse liver found a recurrent inflammatory set that increases early in ageing [5]. In GSE132040, gene-wise segmented regression placed the median liver breakpoint at 12 months [55], earlier than the 18–21-month knots found here, with breakpoints chosen by BIC and no permutation that accounts for their selection. In human plasma, proteome changes occurred in waves peaking at 34, 60 and 78 years [19], and multi-omic profiles showed transitions near 44 and 60 years [56]. The human liver knot in our data sits at the last grid position, 59 years, so it shows only that the bend begins at or after that age. In human muscle and brain, a longevity-pathway signature tracks age until about 60 years and then stops [18], and a multi-tissue proteome study reported an inflection near 50 years in donors up to 68 years old [57]. Replicated non-linear transitions have also been described in human brain-network ageing [58]. The strength of our approach is a joint analysis of late bends in one tissue across many datasets under a single frozen scoring, combined with a unit-free comparison and a composition accounting that earlier reports did not attempt.

Some of these reports have been challenged. Carbonneau et al. [20] showed by simulation that LOESS trajectory clustering and the DE-SWAN sliding window, the methods behind the wave and transition reports, can return non-linear patterns where none exist. The waves were also not robust to the age distribution of the sample and lacked valid permutation support. The PubMed Central record of Shen et al. [56] now includes an editor’s note (15 July 2026) questioning its peak-detection analyses. Our design addresses these problems in three ways. First, a bend is tested by comparing a one-knot hinge with a linear fit on the same data, a standard approach in the Alzheimer’s biomarker literature [59], rather than by counting changes in a sliding window. Second, the permutation null re-selects the best knot in every permutation, and the Freedman–Lane version permutes residuals of the linear fit, so its null is a straight line. Third, the knot is reported as a lower bound on a grid set by the ages actually sampled and is tested against a grid-opportunity null (Section 3.1).

The work closest to ours is from Tyshkovskiy and colleagues. They derived hepatic signatures of lifespan extension from eight longevity interventions in mice [2] and found that lifespan-extending interventions counteract ageing patterns, whereas signatures of long-lived species align with ageing [3]. Most recently, they integrated 4,539 rodent transcriptomes from 26 tissues and 79 interventions, together with primate data, into clocks of chronological age and expected mortality [4]. Our study differs from theirs in three ways. Their signatures and clocks model levels and treatment effects, whereas we model the shape of change with age. They achieved comparability by reprocessing raw data through one pipeline, whereas we compared only unit-free features, so the two approaches are complementary. Finally, their signatures are bulk quantities that are not decomposed into the cells that express them. Their cross-scale check applied bulk clocks to single-cell data and found that the programmes were not driven solely by composition. Our decomposition of their liver lists agrees with this result, because over the full age span about half of the change in their age signatures lay within cells. The two analyses differ in timing rather than in kind. After the knot, composition accounted for most of the change in their age signatures, as it did in ours, and their signature of lifespan extension was the one that rose mainly within cells late in life. A clock can be accurate while reading a change in composition, which matters little for prediction but considerably for claims about genes. Splitting bulk ageing signals into composition and within-cell change has precedents in methylation [43], in brain expression [16] and in single-cell studies that attributed immune signatures in ageing tissues to infiltration [15, 40]. We add a per-gene carrier judgement for a cross-species late-bending set and a composition analysis of intervention arms. Our verdicts are based on mouse data. In a human single-nucleus atlas [39], the test could not be run, although the score again tracked myeloid content (Section 3.3).

Our results differ from theirs on one point. The 2026 study reported pathway-specific intervention effects, with caloric restriction and Klotho deficiency moving mitochondrial and metabolic modules, whereas the declining arm in our analysis was not detectably restored. The two findings can be reconciled if what moves at module level is not what moves inside hepatocytes, because bulk co-expression modules can shift when the number of cells expressing them changes. This explanation predicts that their metabolic-module effects would attenuate under the same composition adjustment, a test their resource is large enough to perform. Their 2019 strict common signature (seven up- and five down-regulated genes) shares none of its 12 genes with our candidate sets, as expected for genes selected for intervention response rather than for age shape. At the level of gene lists, the agreement is partial (Section 3.4). Our declining arm is enriched among their age-down genes and absent from their lifespan-up list, but oxidative-phosphorylation genes are also absent from their lifespan-down list, and their lists and GSE292884 share animals.

Two further points follow. A study that reports inflammation, interferon and complement all rising with age may be reporting one observation three times. Our data describe at most two coordinated modules, an inflammatory module that accelerates upward and a metabolic module that accelerates downward. In addition, the most replicated molecular marks of liver ageing, methylation gains at developmental promoters, had no measurable expression counterpart in adult liver in our data.

The direction of the methylation bend agrees with Bacalini et al. [31], the source of both human datasets used here, who reported that age-associated methylation in human liver levels off after about 60 years. Our hinge on their methylation data showed a rise that turned down after a knot at 77 years, resting on the oldest nine donors (Supplementary Section S7). The expression layer bent in the other direction and later. Where both layers bend, they bend in opposite directions, and the candidate sets in this study are expression sets only.

## 5. Limitations and future directions

This study has several limitations. First, the main result rests on one mouse single-nucleus dataset (GSE328206; 40 animals in five age groups), and the same dataset assigns each gene’s carrier compartment, so a misassigned carrier and a within-carrier slope cannot check each other. Within this dataset the result was robust. A direct decomposition placed the within-cell share below 22%, the verdict pattern was reproduced in a probability sample of trend genes, and no gene was cell-intrinsic once genes were judged in their carrier compartment, a rule we adopted after Kupffer judging had returned one intrinsic gene. At n = 40, however, the within-cell line has limited power for slopes below about 0.08 logCPM per rank, and an intrinsic verdict also requires the bulk line, which only 4 of the 32 genes passed. The zero intrinsic count therefore excludes large within-cell components, but small ones may have been missed. The size of the full-span composition share is also specific to a signature built mostly from myeloid genes. In the published liver age signatures, about half of the full-span change lay within cells, and only the late-segment result held (Section 3.3). Two public mouse datasets could not be used for replication because of their design, and a multi-age, sex-balanced mouse atlas has not yet released its RNA data. In human liver, the verdicts have only covariate-based support in one bulk cohort, and the single-nucleus test in GSE210077 could not be run because no rise in the score was detected (Section 3.3). No human liver proteome was available. Ambient RNA deserves naming here. In single-nucleus data abundant transcripts are recovered in barcodes other than their own, and because the myeloid fraction rises with age the ambient contribution of myeloid transcripts to every other compartment rises with it. That inflates the apparent within-compartment expression of these genes in non-myeloid cells and therefore inflates the within-cell term, while the compartment shares that drive the composition term are estimated from the whole transcriptome and are little affected. The bias runs against the conclusion drawn here, so the within-cell share is at most the share reported. Consistent with this, excluding nuclei with low library size, which carry the highest ambient-to-native ratio, attenuated the apparent within-Kupffer declines by 30–80%. A formal correction such as CellBender or SoupX needs the per-nucleus count matrix together with empty droplets, which the frozen archive does not hold; running one would mean re-processing the public data outside the frozen pipeline and would no longer be the analysis reported here.

Second, all analyses beyond the frozen scoring of the companion re-analysis were post hoc, including the shape family, the trend rule, the tiering and the supporting analyses. Permutation calibration and the pre-stated tiering rule constrain the main claims, but the study should be regarded as hypothesis-generating. Third, the human evidence is limited. Exact-age human expression data comprise two datasets (n = 134 and 33) that cannot be pooled for inference (Section 3.3), and the human bend rests on the oldest donors of one disease-adjusted cohort, with 11 of the 12 human core knots on one grid value (59 years). Late-life change near 60 years has been reported in human liver in MASLD but not in controls [60], the 38 normal controls of GSE61260 gave an indeterminate result (power 0.30), and in 36 healthy donors with single-nucleus data no rise in the score was detected. The human late rise may therefore depend on disease, although the decade age bands and surgical tissue of the last cohort limit this inference. A comparison of knots between disease strata of one exact-age cohort would test this directly. All human cohorts were also cross-sectional, so between-person differences in genotype and inflammatory state, which inbred mice largely lack, add variance that repeated sampling of the same donors over time would remove.

Fourth, the data and design impose several constraints. The knot grids are coarse, with four or five interior quantiles per dataset, so ‘knot at 21 months’ means the best single break among 12, 18, 21 and 24 months, and with discrete age sampling a smooth convex curve cannot be distinguished from a sharp bend. Within that granularity the knot is stable to animal resampling. In GSE328206, across 10,000 bootstrap resamples of the 40 animals, the four supported cells fitted at 18.6 months re-select that grid point in 95 to 99% of resamples and place the bend at or after it in more than 99%. The fifth cell, G5, is diffuse (63.5% of resamples at its fitted 24.2 months, 31.8% at 18.6) and is also the cell that fails batch adjustment, so its bend is reported as lying in the late-life segment and not at a point (Supplementary Section S15.8). In GSE314817, age and harvest batch coincide (Section 3.1), and the gene-level results depend on this dataset, as stated where the list is introduced (Section 3.2). Removing it entirely leaves the census weakened but standing, with 14 of 74 non-artefact cells supported instead of 19 of 81 and five of six replicated programmes keeping two-dataset support (G1 falls to one). Every gene-level product falls: the strict accelerator list has no second source, the mouse trend set drops from 3,027 genes to 101, and the 17 cross-species ortholog pairs drop to none, so the core-12 and the intersection-20 lose their mouse-side basis; and because the bulk attenuation line is defined on this dataset, the 32 gene-level verdicts cannot be issued without it. The GSE328206 decomposition is untouched, having never used it. So the intersection-20 should be read as one cohort’s list rather than an established cross-species signature, and the probability sample of trend genes, drawn from the same trend set, is not an independent control; the only independent check on the composition result is the decomposition of the published signatures of the 2026 study, which supported the late-segment result. The phenomenon has one external confirmation, the gene list none. The decomposition also resolves cell types but not zones, and ageing affects the zones unequally [14], so a zonal shift inside the hepatocyte compartment would be read here as a change within hepatocytes. In the hepatocyte pseudobulk, however, the balance of pericentral (Glul, Cyp2e1) to periportal (Cps1, Hal, Sds) marker expression did not drift with age (−0.043 log1p(CPM) per age group [−0.133, +0.051]; Spearman ρ = −0.11), while markers on both sides declined. That is the pattern of a decline across the compartment rather than of one zone replacing another. That is a five-gene balance check and not a zonal deconvolution, so it bounds a zonal contribution rather than excluding one. The cross-species overlap does not exceed a null matched for myeloid specificity, so it shows that both lists favour late-rising myeloid genes and is not independent evidence of a shared ageing programme. Random-set controls were run only in GSE314817, and the other grouped-age datasets do not separate group-level variance from a bend, except for processing batch in GSE328206. The three gene-level datasets differ in per-gene signal, so the empty strict classes and the uncertified GSE132040 list reflect a lack of detection, and the out-of-sample optimisation axes were not certified, so the rankings are internal orderings and do not amount to replication. One proteome contributes seven supported cells through a single cohort-structure knot. These cells were excluded from all census counts and appear only in the census figure. Another small proteome bends in the other direction, and the post-mortem dataset is anti-concordant for reasons the data cannot resolve. Finally, methylation and expression come from different donors, so the null coupling between them applies to datasets and not to donors.

Future work should address four points. First, the bulk composition covariate is a marker score and not a measured fraction, so adjusted residues neither bound nor measure the intrinsic component, which only the single-nucleus decomposition measures. A bulk cohort with measured cell fractions, a second single-nucleus dataset with ordered ages, or spatial data would each test the composition result directly, and counts of resident and recruited macrophages per unit of liver across several adult ages would fix the magnitude and the shape of the rise. The distinction worth drawing is between counting and computing. A count of labelled cells in tissue is the direct measurement, and we do not have it; immunolabelling of aged rodent liver does, and reports more macrophages per microscope field in old animals than in young ones, for markers of both polarisation states[68, 69]. What is added here is not a better count but a different quantity: a composition term computed from data that already exist, which can be formed for any cohort with bulk liver RNA, including every published intervention arm. The counting literature establishes that what we compute corresponds to something in the tissue; the computation establishes what that something does to a readout. Neither gives counts per unit of liver mass. The published counts are numbers per microscope field, an area density rather than a number per unit of tissue, and hepatocyte enlargement in old liver can inflate such a density on its own. One study counted Kupffer cells in rat liver at three ages and reports the number per field rising from young to middle-aged to old [72]; the others compare two ages. Together they fix the direction and not the trajectory. The direction is not universal either: in chronically injured liver the number of hepatic macrophages has been reported to fall in old animals relative to younger ones[70], so what is said here concerns ageing without overt injury. Those counts were made periportally, while the balance between pericentral and periportal hepatocyte markers does not drift in these data, so a periportal count would misstate the whole-liver number if myeloid accumulation is zonally patterned; counting macrophages by zone across several ages would settle that. Second, the prediction in Section 3.5 has no test cohort yet, and at its specified size only the gate and the positive arm can be tested. Third, the shape standard proposed in Section 4 is untested, because the two multi-age intervention series could not test displacement and tested flattening only weakly. Fourth, our data do not explain why the interferon programmes rose partly inside hepatocytes. One candidate is derepression of retrotransposons, because cytoplasmic L1 cDNA triggers a type I interferon response in senescent cells [61] and endogenous retroviruses are reactivated in senescent cells and in aged tissues, including monkey and mouse liver [62]. A test would need repeat transcripts quantified by cell type in libraries that capture promoter-driven transcription, which the single-nucleus data used here do not provide, and ideally repeated samples from the same individuals. Despite these limitations, the study rests entirely on public data and deposited code, so each analysis can be repeated, and its central decomposition was checked against a probability sample of trend genes, against positive controls and against the field’s published liver signatures.

These recommendations differ greatly in cost, and we separate them so the cheapest is not lost behind the most expensive. First, at no cost: any study scoring a liver ageing signature already has the data to score a myeloid marker panel, and should report the two side by side; where they move together the signature may be reading cell content, and where they diverge the result is strengthened. This needs no extra sample, assay or change of design, and is the single step that would most improve the interpretability of this literature. Second, at the cost of one measurement: where tissue is available, report a measured composition, by histology or flow cytometry with absolute counts, and give effects before and after adjustment. Third, and only for studies claiming slower ageing rather than a lower level: sample enough ages to estimate the bend’s displacement and later slope together, about 144 animals for a six-month delay in our simulations. A study that cannot reach the third tier can still meet the first two, and should not describe a lower score at a single age as slower ageing.

## 6. Conclusion

This study examined the late-life rise of liver ageing signatures in public mouse and human data. We found that the rise is largely a change in myeloid content, and that the same term reads much of what these signatures report when they are used to judge interventions. In the one mouse single-nucleus dataset that could test it, at most 22% of the whole-liver rise of the 20-gene score occurred within cell types, and no candidate gene was cell-intrinsic in its carrier compartment. Composition also accounted for most of the late change in the field’s published liver age signatures, although not for the change over the full age span. In healthy human liver, we detected no rise in either myeloid content or the score, and the interferon programmes were an exception, rising partly inside hepatocytes. Because the signature moves with myeloid markers by construction, this co-movement does not indicate a mechanism, and the intervention effects that exceeded sampling noise appeared only in class means and only in females. The declining arm, in contrast, changed mostly within hepatocytes and was not restored by the interventions we examined. The underlying programme trajectories were not linear. Of 19 supported bends, 15 steepened after the knot, 7 of them by reversing direction, at 18–21 months in mice and at or after 59 years in one disease-adjusted human cohort. These findings suggest that studies using such signatures as intervention readouts should measure cell composition and report the sexes separately. Because a level measured at a single age cannot distinguish a delayed bend from a lower baseline or a changed cell mix, we propose that claims to slow liver ageing report the timing and the later slope of the bend, together with measured composition. Section 3.5 specifies the next test of these findings, in an exact-age human cohort.

## Declarations

### Ethics approval

This study analyzed only data already in the public domain, obtained from the Gene Expression Omnibus, PRIDE and GTEx under the accessions listed in Supplementary Section S2. No new human or animal work was undertaken, no identifiable human material or data were handled, and no institutional review board approval or informed consent was therefore required for the analyses reported here. Ethics approval and consent for each contributing datasets are the responsibility of, and are documented by, its original study.

### Consent to participate

Not applicable: no participants were recruited for this study.

### Consent for publication

Not applicable.

### Author contributions

HW, JY and SZ: Conceptualization, Methodology, Software, Formal analysis, Data curation, Visualization, Writing – original draft, Writing – review & editing. ML, YnL, CZ, BF, YL, XL: Data curation, Visualization, Writing – original draft, Writing – review & editing. HW: Funding acquisition, Supervision, Resources, Writing – review & editing. All authors read and approved the final manuscript.

### Use of AI tools

Claude (Anthropic) and Muse (Meta) were used for code development, data analysis and statistical analysis. The authors wrote the manuscript; Claude was used to draft revisions and edit the text at the authors’ direction, and every passage was checked and approved by the authors. Study design, analytical decisions, interpretation and all conclusions are the authors’ own, and the authors take full responsibility for the content.

## Acknowledgements

We thank the authors of the source studies for making their data public.

## Data and code availability

All datasets analysed here are public; accessions and provenance are listed in Supplementary Section S2. The analysis code, rule files, per-sample result tables and the frozen outputs of the companion harmonised re-analysis (gene-set definitions, dataset census, and per-dataset scores and verdicts, located as described in the README) are archived at Zenodo (version 3.9, doi:10.5281/zenodo.24877904). The archive also contains the per-gene decomposition behind Supplementary Table S13 and a Python utility, liver_composition_check.py, which scores the gene sets in bulk liver data, estimates raw and composition-adjusted intervention effects with a pseudo-arm null, and runs the hinge test with Freedman–Lane permutation. It also contains the analyses of the published 2026 liver signatures, the line-2 replacement, the sex calls and per-sex descriptives for GSE328206, the sensitivity and ambient-RNA tables for GSE210077 (Supplementary Section S5), and the power simulation for the shape standard (Supplementary Section S1.12).

## References

1. Palmer D, Fabris F, Doherty A, Freitas AA, de Magalhães JP. Ageing transcriptome meta-analysis reveals similarities and differences between key mammalian tissues. Aging (Albany NY). 2021;13(3):3313–3341. 10.18632/aging.202648.

2. Tyshkovskiy A, et al. Identification and application of gene expression signatures associated with lifespan extension. Cell Metab. 2019;30(3):573–593.e8. 10.1016/j.cmet.2019.06.018.

3. Tyshkovskiy A, et al. Distinct longevity mechanisms across and within species and their association with aging. Cell. 2023;186(13):2929–2949.e20. 10.1016/j.cell.2023.05.002.

4. Tyshkovskiy A, et al. Universal transcriptomic hallmarks of mammalian ageing and mortality. Nature. 2026;654(8117):173–188. 10.1038/s41586-026-10542-3.

5. Lee JS, et al. Meta-analysis of gene expression in the mouse liver reveals biomarkers associated with inflammation increased early during aging. Mech Ageing Dev. 2012;133(7):467–478. 10.1016/j.mad.2012.05.006.

6. Zahn JM, et al. AGEMAP: a gene expression database for aging in mice. PLoS Genet. 2007;3(11):e201. 10.1371/journal.pgen.0030201.

7. de Magalhães JP, Curado J, Church GM. Meta-analysis of age-related gene expression profiles identifies common signatures of aging. Bioinformatics. 2009;25(7):875–881. 10.1093/bioinformatics/btp073.

8. Schaum N, et al. Ageing hallmarks exhibit organ-specific temporal signatures. Nature. 2020;583(7817):596–602. 10.1038/s41586-020-2499-y.

9. López-Otín C, Blasco MA, Partridge L, Serrano M, Kroemer G. Hallmarks of aging: an expanding universe. Cell. 2023;186(2):243–278. 10.1016/j.cell.2022.11.001.

10. Hunt NJ, et al. Hallmarks of aging in the liver. Comput Struct Biotechnol J. 2019;17:1151–1161. 10.1016/j.csbj.2019.07.021.

11. Benayoun BA, et al. Remodeling of epigenome and transcriptome landscapes with aging in mice reveals widespread induction of inflammatory responses. Genome Res. 2019;29(4):697–709. 10.1101/gr.240093.118.

12. Stahl EC, et al. Macrophages in the aging liver and age-related liver disease. Front Immunol. 2018;9:2795. 10.3389/fimmu.2018.02795.

13. Liu Y, et al. Single-cell immune profiling of mouse liver aging reveals Cxcl2+ macrophages recruit neutrophils to aggravate liver injury. Hepatology. 2024;79(3):589–605. 10.1097/HEP.0000000000000590.

14. Nikopoulou C, et al. Spatial and single-cell profiling of the metabolome, transcriptome and epigenome of the aging mouse liver. Nat Aging. 2023;3(11):1430–1445. 10.1038/s43587-023-00513-y.

15. Mogilenko DA, et al. Comprehensive profiling of an aging immune system reveals clonal GZMK+ CD8+ T cells as conserved hallmark of inflammaging. Immunity. 2021;54(1):99–115. 10.1016/j.immuni.2020.11.005.

16. Yu Q, He Z. Comprehensive investigation of temporal and autism-associated cell type composition-dependent and independent gene expression changes in human brains. Sci Rep. 2017;7:4121. 10.1038/s41598-017-04356-7.

17. Izgi H, et al. Inter-tissue convergence of gene expression during ageing suggests age-related loss of tissue and cellular identity. eLife. 2022;11:e68048. 10.7554/eLife.68048.

18. Timmons JA, et al. Longevity-related molecular pathways are subject to midlife ‘switch’ in humans. Aging Cell. 2019;18(4):e12970. 10.1111/acel.12970.

19. Lehallier B, et al. Undulating changes in human plasma proteome profiles across the lifespan. Nat Med. 2019;25(12):1843–1850. 10.1038/s41591-019-0673-2.

20. Carbonneau M, Shutta KH, Miller JW, Snyder MP, Shen X, Quackenbush J. LOESS and DE-SWAN can induce artifactual ‘waves’ of molecular aging. bioRxiv [Preprint]. 2026 Jun 28. 10.64898/2026.06.24.734079.

21. Lu AT, et al. Universal DNA methylation age across mammalian tissues. Nat Aging. 2023;3(9):1144–1166. 10.1038/s43587-023-00462-6. [Erratum: Nat Aging 2023;3(11):1462. https://doi.org/10.1038/s43587-023-00499-7].

22. Oh HS, et al. Organ aging signatures in the plasma proteome track health and disease. Nature. 2023;624(7990):164–172. 10.1038/s41586-023-06802-1.

23. Muggeo VMR. Estimating regression models with unknown break-points. Stat Med. 2003;22(19):3055–3071. 10.1002/sim.1545.

24. Davies RB. Hypothesis testing when a nuisance parameter is present only under the alternative. Biometrika. 1987;74(1):33–43. 10.1093/biomet/74.1.33.

25. Davies RB. Hypothesis testing when a nuisance parameter is present only under the alternative: linear model case. Biometrika. 2002;89(2):484–489. 10.1093/biomet/89.2.484.

26. Hansen BE. Inference when a nuisance parameter is not identified under the null hypothesis. Econometrica. 1996;64(2):413–430. 10.2307/2171789.

27. Freedman D, Lane D. A nonstochastic interpretation of reported significance levels. J Bus Econ Stat. 1983;1(4):292–298. 10.1080/07350015.1983.10509354.

28. Shavlakadze T, et al. Multitissue, multi-time point transcriptomic atlas of aging in mice and rats. Sci Adv. 2026;12(16):eady8401. 10.1126/sciadv.ady8401.

29. National Institute on Aging Intramural Research Program, Laboratory of Genetics and Genomics. A lifespan-resolved multi-omic study reveals dynamic transcription factor networks and the regulatory logic of liver aging [Epi Multiome ATAC + Gene Expression] [Dataset]. Gene Expression Omnibus. 2026. Accession GSE328206. https://www.ncbi.nlm.nih.gov/geo/query/acc.cgi?acc=GSE328206.

30. Horvath S, et al. Obesity accelerates epigenetic aging of human liver. Proc Natl Acad Sci USA. 2014;111(43):15538–15543. 10.1073/pnas.1412759111.

31. Bacalini MG, et al. Molecular aging of human liver: an epigenetic/transcriptomic signature. J Gerontol A Biol Sci Med Sci. 2019;74(1):1–8. 10.1093/gerona/gly048.

32. Fok WC, et al. Mice fed rapamycin have an increase in lifespan associated with major changes in the liver transcriptome. PLoS One. 2014;9(1):e83988. 10.1371/journal.pone.0083988. [Erratum: PLoS One 2014;9(4):e92346]

33. Williams EG, et al. Multiomic profiling of the liver across diets and age in a diverse mouse population. Cell Syst. 2022;13(1):43–57.e6. 10.1016/j.cels.2021.09.005.

34. Takasugi M, et al. An atlas of the aging mouse proteome reveals the features of age-related post-transcriptional dysregulation. Nat Commun. 2024;15(1):8520. 10.1038/s41467-024-52845-x.

35. GTEx Consortium. The GTEx Consortium atlas of genetic regulatory effects across human tissues. Science. 2020;369(6509):1318–1330. 10.1126/science.aaz1776.

36. Watson BR, et al. Spatial transcriptomics of healthy and fibrotic human liver at single-cell resolution. Nat Commun. 2025;16(1):319. 10.1038/s41467-024-55325-4.

37. Tabula Muris Consortium. A single-cell transcriptomic atlas characterizes ageing tissues in the mouse. Nature. 2020;583(7817):590–595. 10.1038/s41586-020-2496-1.

38. Kendiukhov I. Inflammation-linked aging signals in frozen single-cell foundation models: donor-aware detection and robustness testing. Biogerontology. 2026;27(4):132. 10.1007/s10522-026-10471-8.

39. Rahman RU, et al. Single-cell transcriptomics reveals the impact of sex and age in the healthy human liver. JHEP Rep. 2026;8(5):101773. 10.1016/j.jhepr.2026.101773.

40. Ma S, et al. Caloric restriction reprograms the single-cell transcriptional landscape of Rattus norvegicus aging. Cell. 2020;180(5):984–1001.e22. 10.1016/j.cell.2020.02.008.

41. Flurkey K, Currer JM, Harrison DE. Mouse models in aging research. In: Fox JG, et al., editors. The Mouse in Biomedical Research. 2nd ed. Academic Press; 2007. pp. 637–672. 10.1016/B978-012369454-6/50074-1.

42. Dutta S, Sengupta P. Men and mice: relating their ages. Life Sci. 2016;152:244–248. 10.1016/j.lfs.2015.10.025.

43. Jaffe AE, Irizarry RA. Accounting for cellular heterogeneity is critical in epigenome-wide association studies. Genome Biol. 2014;15(2):R31. 10.1186/gb-2014-15-2-r31.

44. Tsai YT, et al. Expression of most retrotransposons in human blood correlates with biological aging. eLife. 2024;13:RP96575. 10.7554/eLife.96575.

45. Ucar D, et al. The chromatin accessibility signature of human immune aging stems from CD8+ T cells. J Exp Med. 2017;214(10):3123–3144. 10.1084/jem.20170416.

46. Yang S, et al. A single-nucleus transcriptomic atlas of primate liver aging uncovers the pro-senescence role of SREBP2 in hepatocytes. Protein Cell. 2024;15(2):98–120. 10.1093/procel/pwad039

47. Song S, Liang Q, Gao Q. Inferential boundaries of age prediction: why prediction does not establish biological age measurement. bioRxiv [Preprint]. 2026 Sep 29. 10.64898/2026.09.23.753690.

48. Venet D, Dumont JE, Detours V. Most random gene expression signatures are significantly associated with breast cancer outcome. PLoS Comput Biol. 2011;7(10):e1002240. 10.1371/journal.pcbi.1002240.

49. Pletcher SD, et al. Why do life spans differ? Partitioning mean longevity differences in terms of age-specific mortality parameters. J Gerontol A Biol Sci Med Sci. 2000;55(8):B381–B389. 10.1093/gerona/55.8.b381.

50. Mair W, et al. Demography of dietary restriction and death in Drosophila. Science. 2003;301(5640):1731–1733. 10.1126/science.1086016.

51. Belsky DW, et al. DunedinPACE, a DNA methylation biomarker of the pace of aging. eLife. 2022;11:e73420. 10.7554/eLife.73420.

52. Waziry R, et al. Effect of long-term caloric restriction on DNA methylation measures of biological aging in healthy adults from the CALERIE trial. Nat Aging. 2023;3(3):248–257. 10.1038/s43587-022-00357-y. [Correction: https://doi.org/10.1038/s43587-023-00432-y].

53. Boylston WH, DeFord JH, Papaconstantinou J. Identification of longevity-associated genes in long-lived Snell and Ames dwarf mice. Age (Dordr). 2006;28(2):125–144. 10.1007/s11357-006-9008-6.

54. Shindyapina AV, et al. Rapamycin treatment during development extends life span and health span of male mice and Daphnia magna. Sci Adv. 2022;8(37):eabo5482. 10.1126/sciadv.abo5482.

55. Ferreira M, et al. Integration of segmented regression analysis with weighted gene correlation network analysis identifies genes whose expression is remodeled throughout physiological aging in mouse tissues. Aging (Albany NY). 2021;13(14):18150–18190. 10.18632/aging.203379.

56. Shen X, et al. Nonlinear dynamics of multi-omics profiles during human aging. Nat Aging. 2024;4(11):1619–1634. 10.1038/s43587-024-00692-2.

57. Ding Y, et al. Comprehensive human proteome profiles across a 50-year lifespan reveal aging trajectories and signatures. Cell. 2025;188(20):5763–5784.e26. 10.1016/j.cell.2025.06.047.

58. Antal BB, et al. Brain aging shows nonlinear transitions, suggesting a midlife ‘critical window’ for metabolic intervention. Proc Natl Acad Sci USA. 2025;122(10):e2416433122. 10.1073/pnas.2416433122.

59. Hu M, et al. Breakpoints in Alzheimer’s disease biomarkers and cognition across the aging spectrum: the Mayo Clinic Study of Aging. Alzheimers Dement. 2026;22(4):e71227. 10.1002/alz.71227.

60. Wang T, et al. Integrated liver transcriptomic data reveal differences in aging-associated regulation between metabolic dysfunction-associated steatotic liver disease and normal liver aging. PLoS One. 2026;21(8):e0356820. 10.1371/journal.pone.0356820.

61. De Cecco M, et al. L1 drives IFN in senescent cells and promotes age-associated inflammation. Nature. 2019;566(7742):73–78. 10.1038/s41586-018-0784-9.

62. Liu X, et al. Resurrection of endogenous retroviruses during aging reinforces senescence. Cell. 2023;186(2):287–304.e26. 10.1016/j.cell.2022.12.017.

63. Ahrens M, et al. DNA methylation analysis in nonalcoholic fatty liver disease suggests distinct disease-specific and remodeling signatures after bariatric surgery. Cell Metab. 2013;18(2):296–302. 10.1016/j.cmet.2013.07.004.

64. Li GH, et al. A multi-omics molecular landscape of 30 tissues in aging female rhesus macaques. Nat Methods. 2025;22(12):2658–2669. 10.1038/s41592-025-02912-y.

65. Nishimura N, et al. Chitinase 3-like 1 is a profibrogenic factor overexpressed in the aging liver and in patients with liver cirrhosis. Proc Natl Acad Sci USA. 2021;118(17):e2019633118. 10.1073/pnas.2019633118.

66. Andrews TS, et al. Single-cell, single-nucleus, and spatial RNA sequencing of the human liver identifies cholangiocyte and mesenchymal heterogeneity. Hepatol Commun. 2022;6(4):821–840. 10.1002/hep4.1854.

67. Swindell WR. Gene expression profiling of long-lived dwarf mice: longevity-associated genes and relationships with diet, gender and aging. BMC Genomics. 2007;8:353. 10.1186/1471-2164-8-353.

68. Bloomer SA, Moyer ED, Brown KE, Kregel KC. Aging results in accumulation of M1 and M2 hepatic macrophages and a differential response to gadolinium chloride. Histochem Cell Biol. 2020;153(1):37–48. 10.1007/s00418-019-01827-y

69. Bloomer SA, Moyer ED. Hepatic macrophage abundance and phenotype in aging and liver iron accumulation. Int J Mol Sci. 2022;23(12):6502. 10.3390/ijms23126502

70. Collins BH, Holzknecht ZE, Lynn KA, Sempowski GD, Smith CC, Liu S, et al. Association of age-dependent liver injury and fibrosis with immune cell populations. Liver Int. 2013;33(8):1175–1186. 10.1111/liv.12202

71. Yao J, Li Y, Wang H. The roles of myeloid cells in aging-related liver diseases. Int J Biol Sci. 2023;19(5):1564–1578. 10.7150/ijbs.82352

72. Hilmer SN, Cogger VC, Le Couteur DG. Basal activity of Kupffer cells increases with old age. J Gerontol A Biol Sci Med Sci. 2007;62(9):973–8. 10.1093/gerona/62.9.973.

