## Supplementary Materials for "Late-life acceleration of liver ageing signatures is largely a change in myeloid content: implications for intervention readouts"

### Supplementary figures

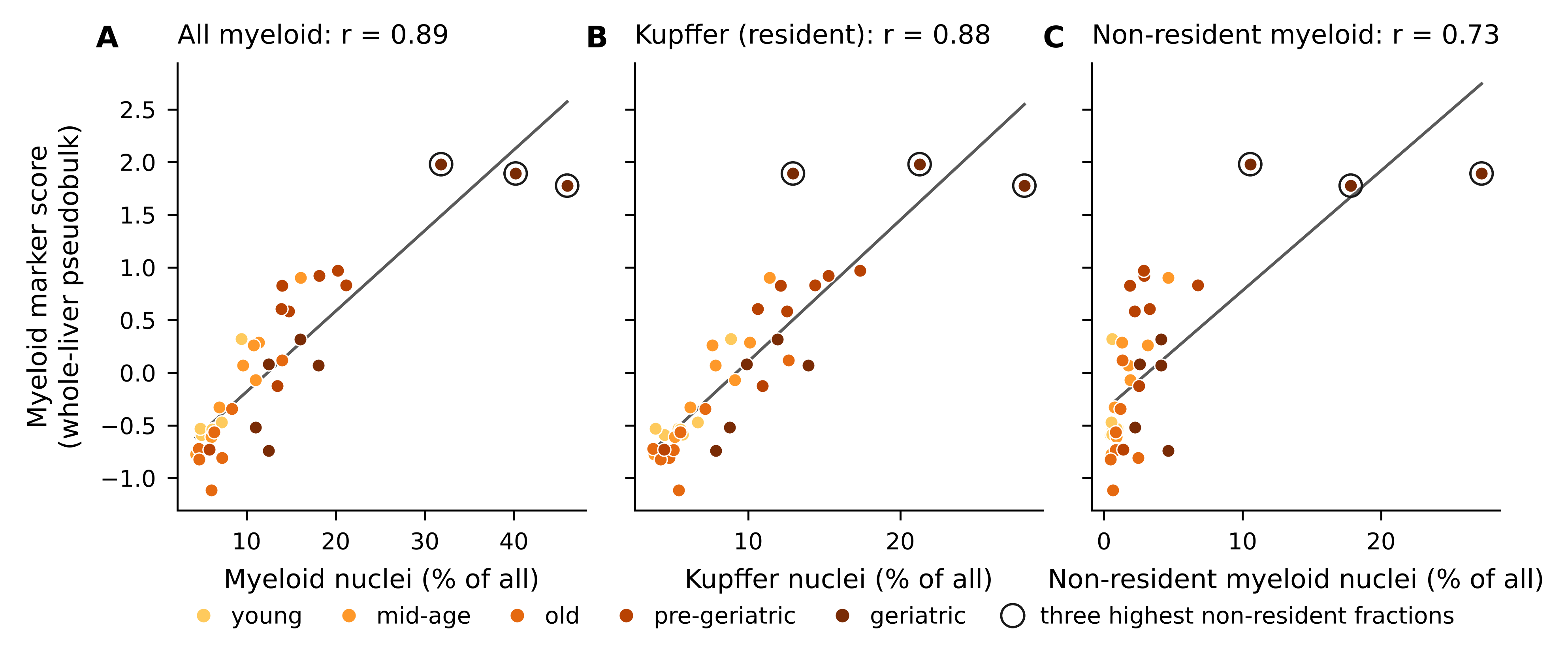

**Figure S1. The myeloid marker score tracks the counted myeloid fraction in GSE328206, most closely for Kupffer cells.** Each point is one animal (n = 40, eight per age group; 295,364 nuclei), coloured by age group. The panels show the percentage of the animal’s nuclei that are myeloid (**A**), Kupffer (resident) (**B**) or non-resident myeloid (**C**) against the frozen 12-gene marker score of Section 2.6 in the animal’s whole-liver pseudobulk. Lines are ordinary least-squares fits. Pearson r with Fisher-z 95% CI was 0.890 [0.801, 0.941] in A, 0.878 [0.780, 0.934] in B and 0.725 [0.535, 0.846] in C. Ringed points are the three geriatric animals with the highest non-resident fractions. Without them, r is 0.860, 0.882 and 0.599 [0.341, 0.773], so the non-resident correlation depends on these three animals, whereas the total and Kupffer correlations do not. Per-animal values are given in Table S6.

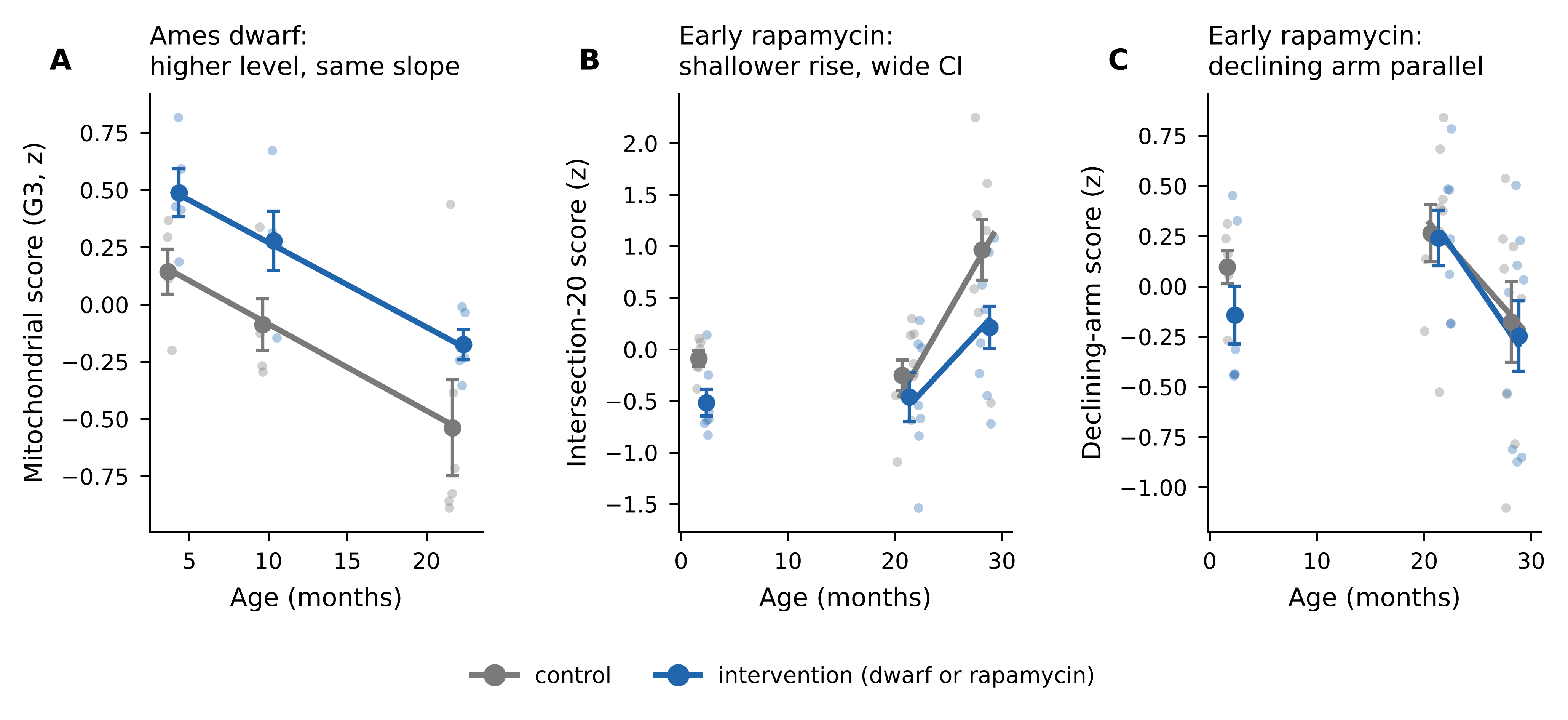

**Figure S2. Trajectory probes of the shape standard in two multi-age intervention series (main-text Section 2.9).** **A** Mitochondrial (G3) score in GSE3150, Ames dwarf and control livers at three ages (GEO labels 4, 10 and 22 months; Swindell [67] gives 6, 12 and 24 months, an equal spacing that leaves slopes unchanged). The dwarf line sits about 0.35 z higher at every age and falls at the same rate, a difference in level with an identical shape. **B, C** GSE207865, mice given rapamycin for the first 45 days of life and controls, at 2, 20–22 and 28–29 months: intersection-20 score (B) and declining-arm score (C). Lines are least-squares fits over the late ages (20 months and over), and the 2-month groups are shown for reference. In B, the treated late rise is about 36% shallower than the control rise, but the interaction interval includes both complete flattening and slight steepening (−0.059 [−0.166, +0.048] per month; p = 0.27). In C, the two arms fall in parallel. Small points are animals (jittered), and large points are group means ± SE. Scores are within-dataset z-scores of the frozen definitions. Per-sample values are given in the deposited table for this figure.

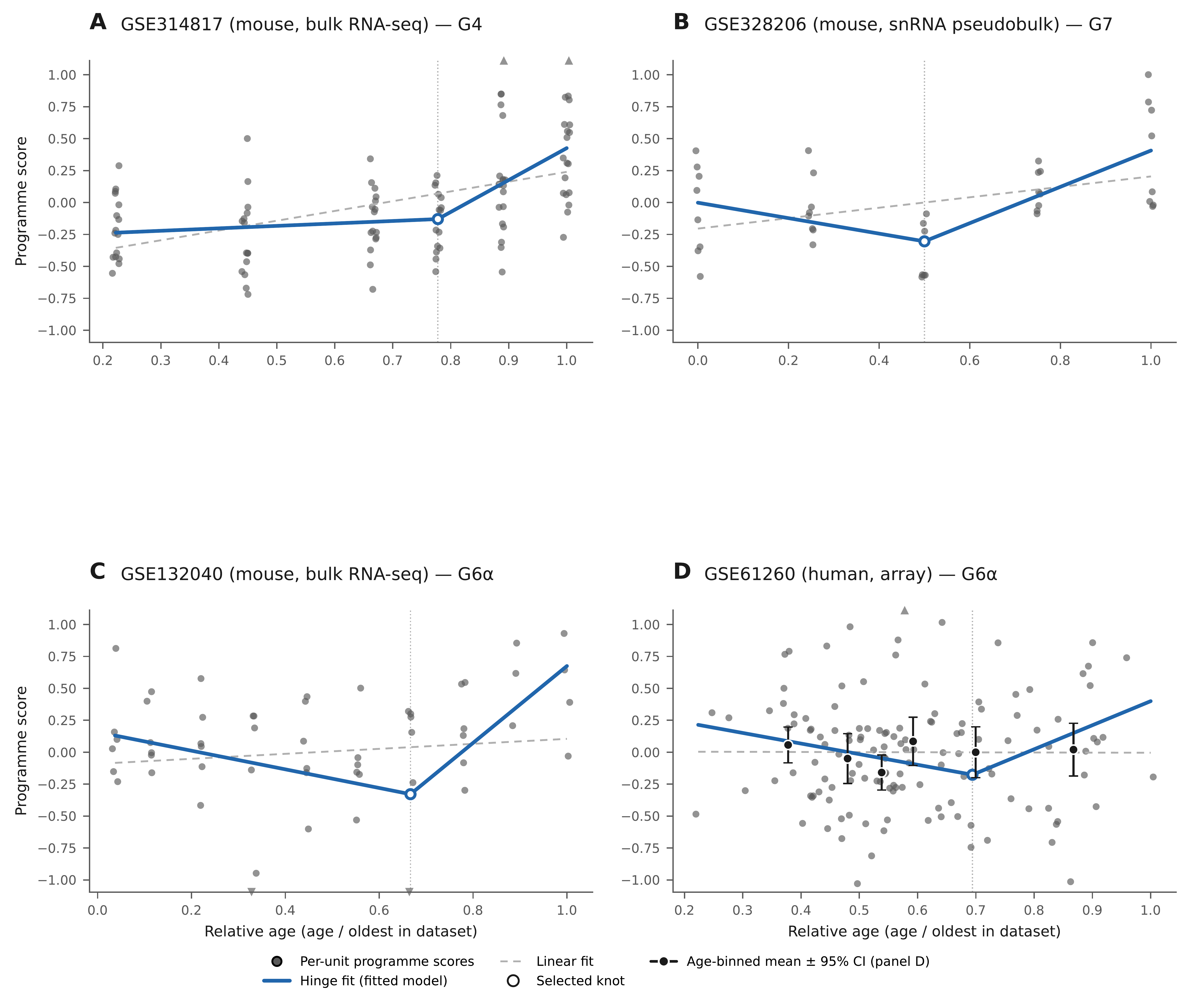

**Figure S3. Representative fits of late-life acceleration in programme trajectories.** The four cells are those of main-text Figure 2, drawn against relative age (age divided by the oldest age in the dataset; for panel B, age-group rank divided by the maximum rank), so that all panels share one age axis. **A** GSE314817 G4: knot 0.78 (21 months), n = 101, permutation p < 0.001, segment slopes +0.19 → +2.50 per unit relative age. **B** GSE328206 G7: knot 0.50 (rank 2, old), n = 40, permutation p = 0.001, slopes −0.61 → +1.42. **C** GSE132040 G6α: knot 0.67 (18 months), n = 55, permutation p = 0.035, slopes −0.73 → +3.01. **D** GSE61260 G6α: knot 0.69 (59 years), n = 134, permutation p = 0.013, slopes −0.83 → +1.88. Hinges and knots are the frozen shape-pass fits, and the permutation p values above are the Freedman–Lane values against a linear null (main-text Section 2.9). Points beyond the axis are drawn as triangles at the limit.

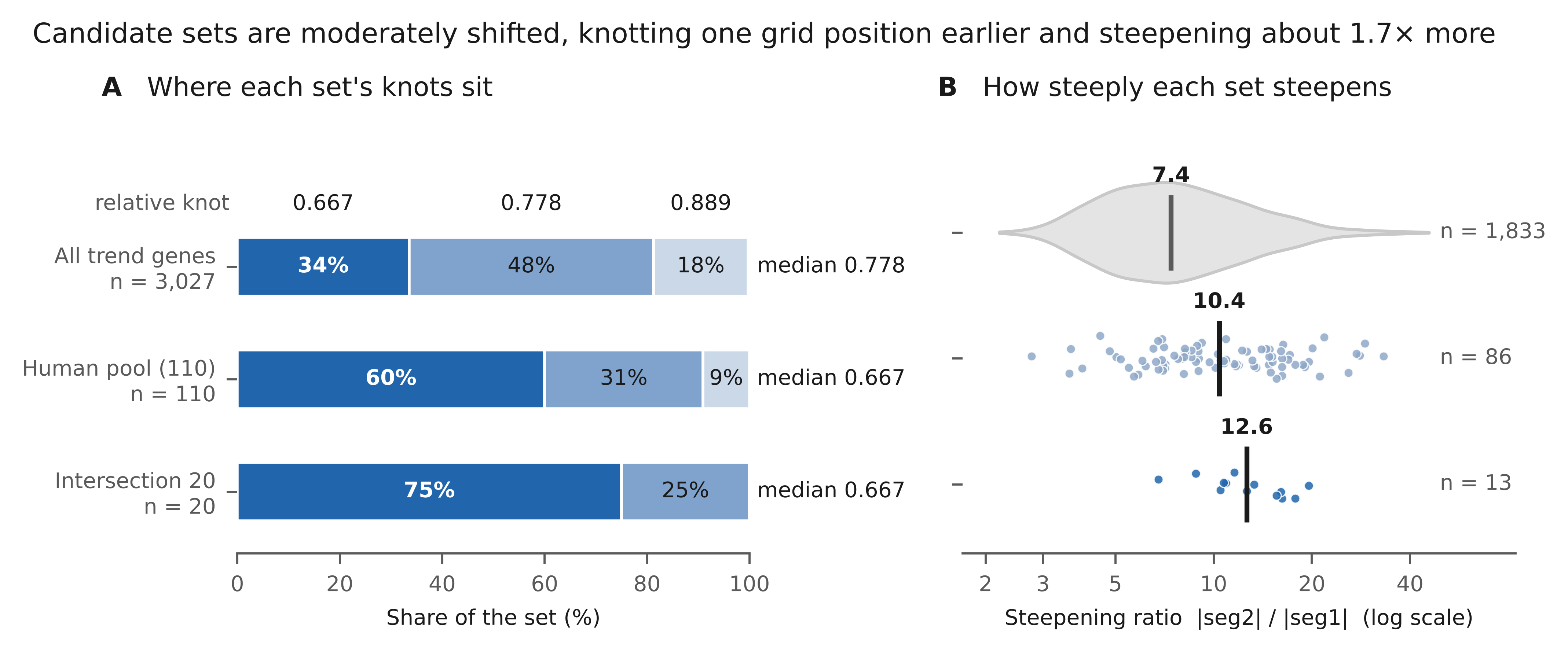

**Figure S4. Are the candidates typical? Feature-space census of the mouse trend genes.** All 3,027 mouse trend genes contribute a relative knot, and the 1,833 with a non-negligible pre-knot slope of the same sign also contribute a steepening ratio (coordinates from GSE314817, otherwise from GSE132040). **A** Share of each nested set (3,027 trend genes, 110 human-pool genes and 20 intersection genes) at each knot position. The share at 0.667 rises from 33.5% to 60.0% and 75.0%. **B** Steepening ratios on a log scale, with medians of 7.4 (n = 1,833), 10.4 (n = 86) and 12.6 (n = 13). Because the sets are nested, the two shifts reflect one selection seen on two features, and both lie well inside the trend-gene cloud.

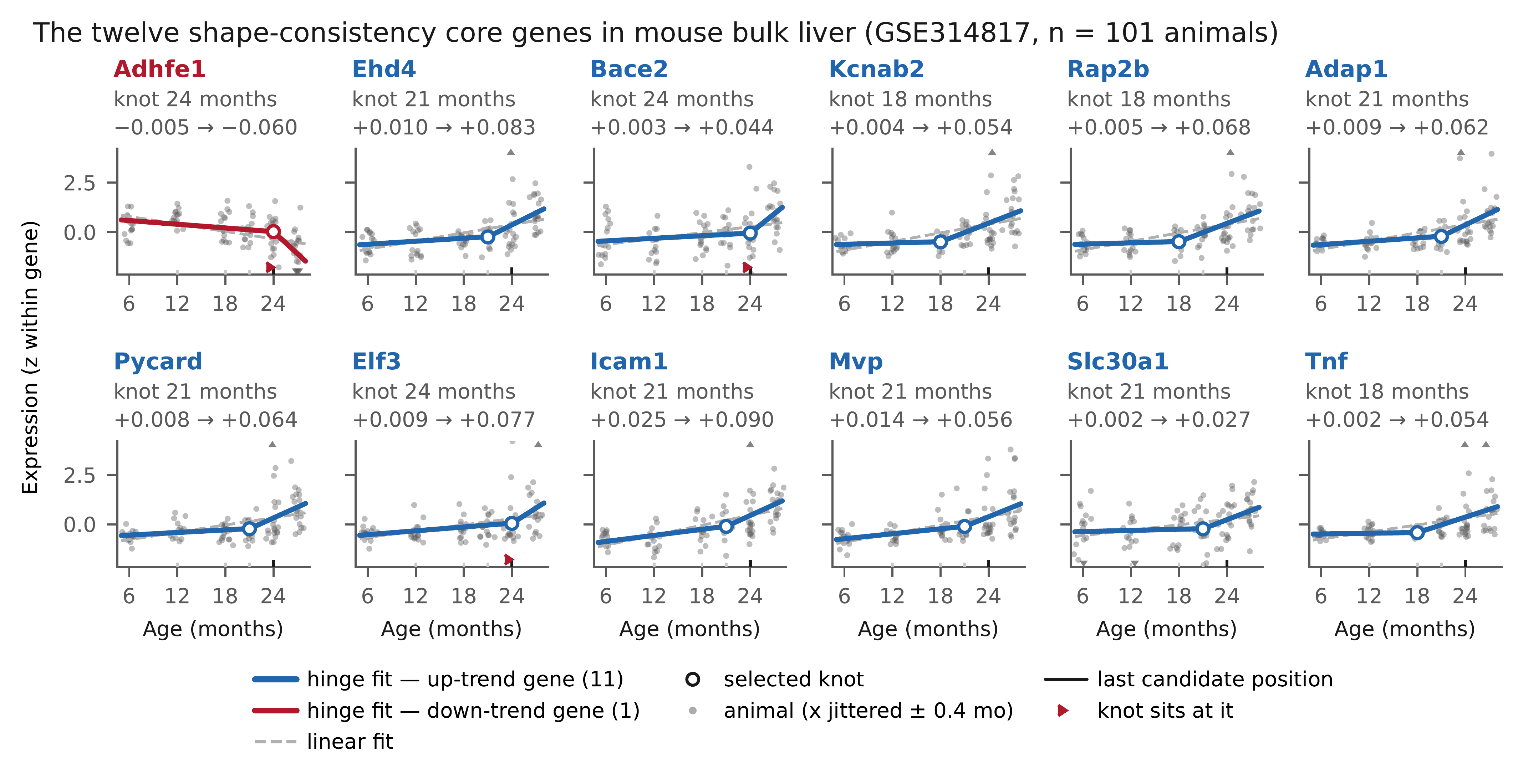

**Figure S5. Fitted trajectories of the shape-consistency core genes in mouse bulk liver.** One panel per core gene in GSE314817 (n = 101 animals, 6–27 months), with shared axes: age in months against expression z-scored within gene. Solid lines show the one-knot hinge fit of each gene (Section 2.3) and dashed lines the linear fit. The bar below each panel marks the knot grid {12, 18, 21, 24} months, and a red triangle marks a knot at the grid maximum (Adhfe1, Bace2 and Elf3), where the bend may begin later than the grid can show. Up-trend genes are blue. Adhfe1 (red) is the only down-trend gene and the only gene with an intrinsic verdict under the pre-specified Kupffer rule, which the carrier rule moves to mixed (main-text Figure 3). Points are animals, jittered by up to 0.4 months, and panel statistics are raw-scale slopes per month.

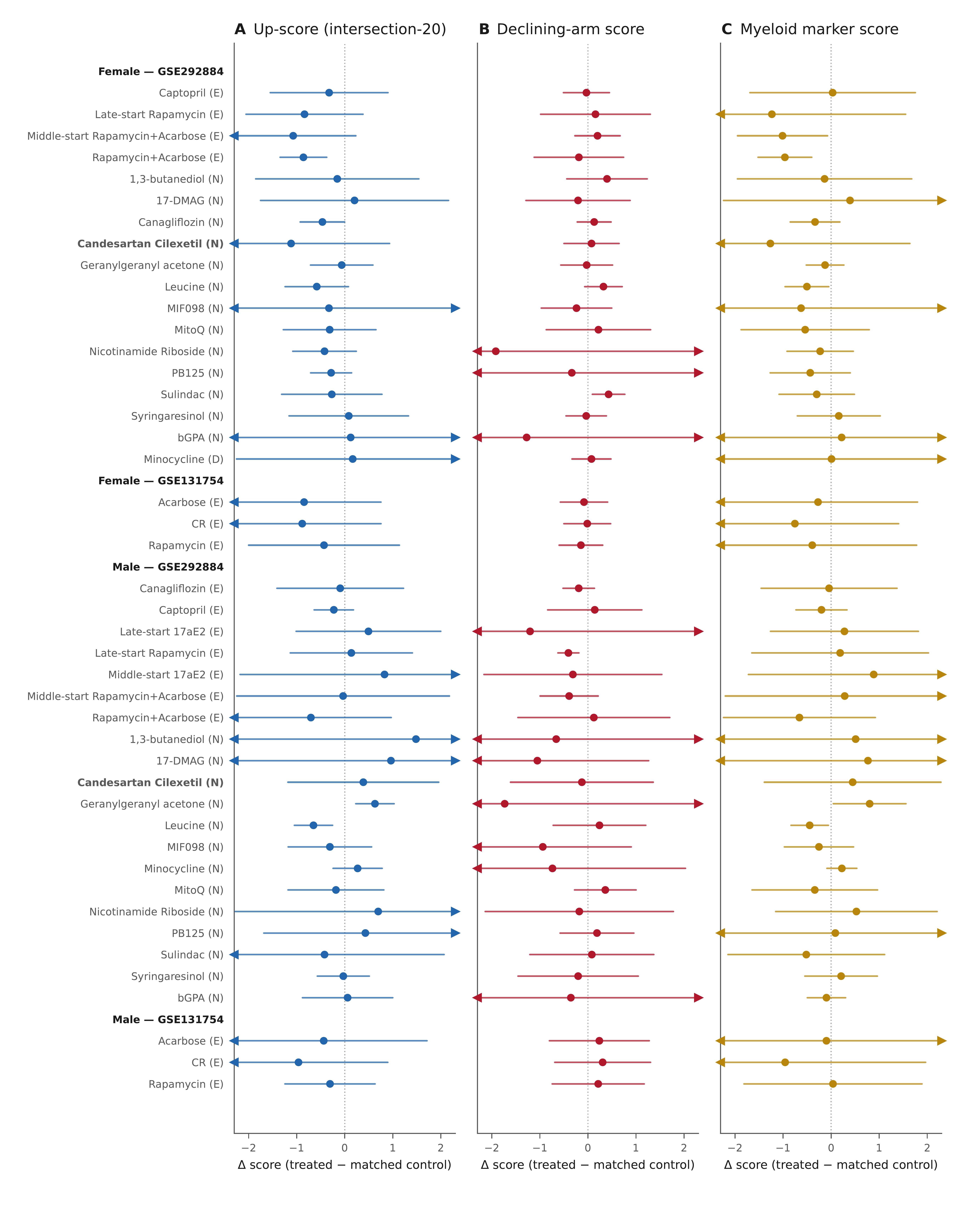

**Figure S6. Intervention response of the frozen scores per arm, the arm-level record behind main-text Figure 5.** All 44 intervention arms (21 female, 23 male) from GSE292884 (ITP liver, sampled at 22–23 months) and GSE131754 (sampled at 20 months), each scored against its matched control on the up-score (intersection-20; **A**), the declining-arm score (**B**) and the myeloid marker score (**C**). Arms are grouped by sex and dataset, and the letter after each arm gives its frozen lifespan class (E, lifespan-extending; N, neutral; D, detrimental). The classification is sex-specific, so minocycline is D in females and N in males, and canagliflozin is N in females and extending in males. Whiskers are per-arm 95% confidence intervals, clipped at the axis with arrowheads. Per-arm intervals are wide, and no single arm is powered (main-text Section 3.4). The class-level pattern is shown in main-text Figure 5. Candesartan (bold) is the arm whose up-score fall is fully absorbed by myeloid adjustment. All values are read from the saved arm-level table deposited with the analysis record.

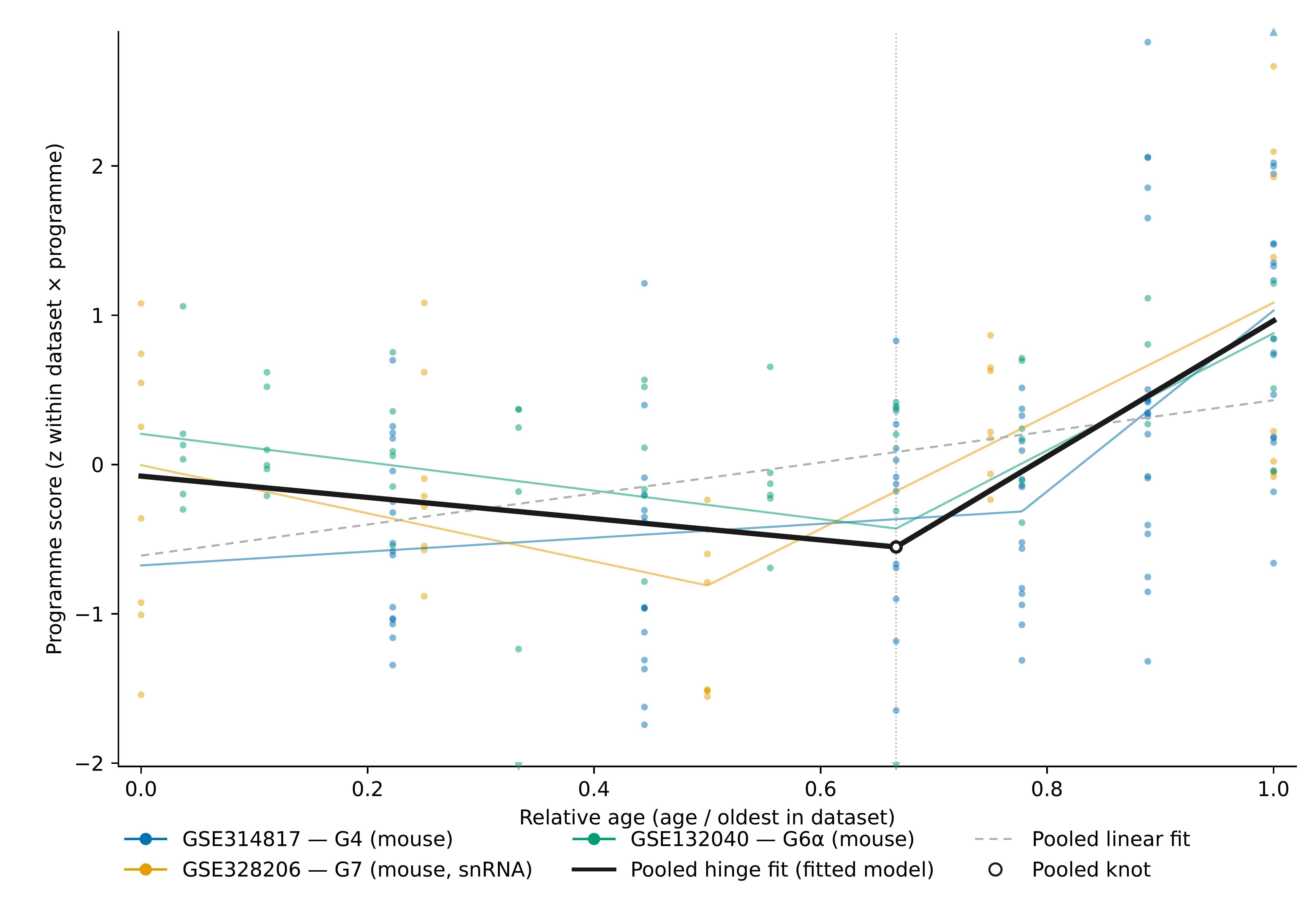

**Figure S7. Late-life acceleration of the three mouse cells on a common relative-age scale.** This is the pooled mouse fit of main-text Figure 2, drawn on its own as the pre-specified mouse-only sensitivity. The three mouse cells (GSE314817 G4, GSE328206 G7 and GSE132040 G6α) were z-scored within cell and pooled (N = 196). The pooled hinge sits at relative knot 0.667, with segment slopes −0.712 → +4.548, F = 38.40 and permutation p ≤ 0.001 (0 of 1,000 permutations reached the observed F). Points beyond the axis are drawn as triangles at the limit.

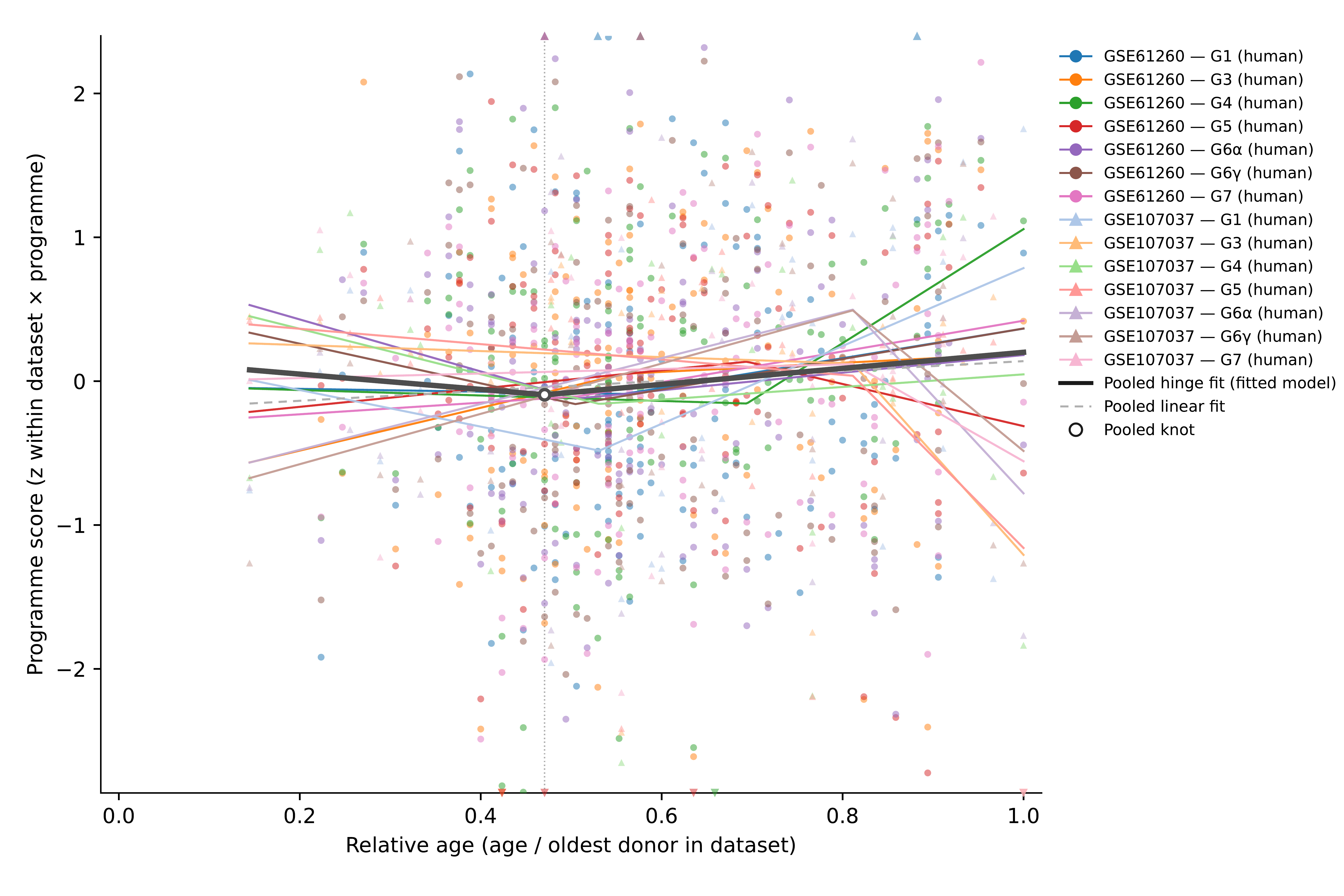

**Figure S8. Late-life acceleration on a common relative-age scale in human liver.** The figure pools across programmes within the only two human expression datasets with exact ages, GSE61260 and GSE107037. Fourteen cells, seven programmes in each dataset, are z-scored within cell and pooled (N = 1,169 programme-by-donor points). The pooled hinge (relative knot 0.471; segment slopes −0.531 → +0.558; F = 2.55) is not supported (permutation p = 0.2168; 216 of 1,000) and is drawn in grey as the fitted null. Donors repeat across programmes, so the pooled p describes the merged cloud and is not an inference over independent donors. Sensitivities at bracket midpoints, adding GTEx v8 and then GSE210077, give p = 0.301 and 0.115.

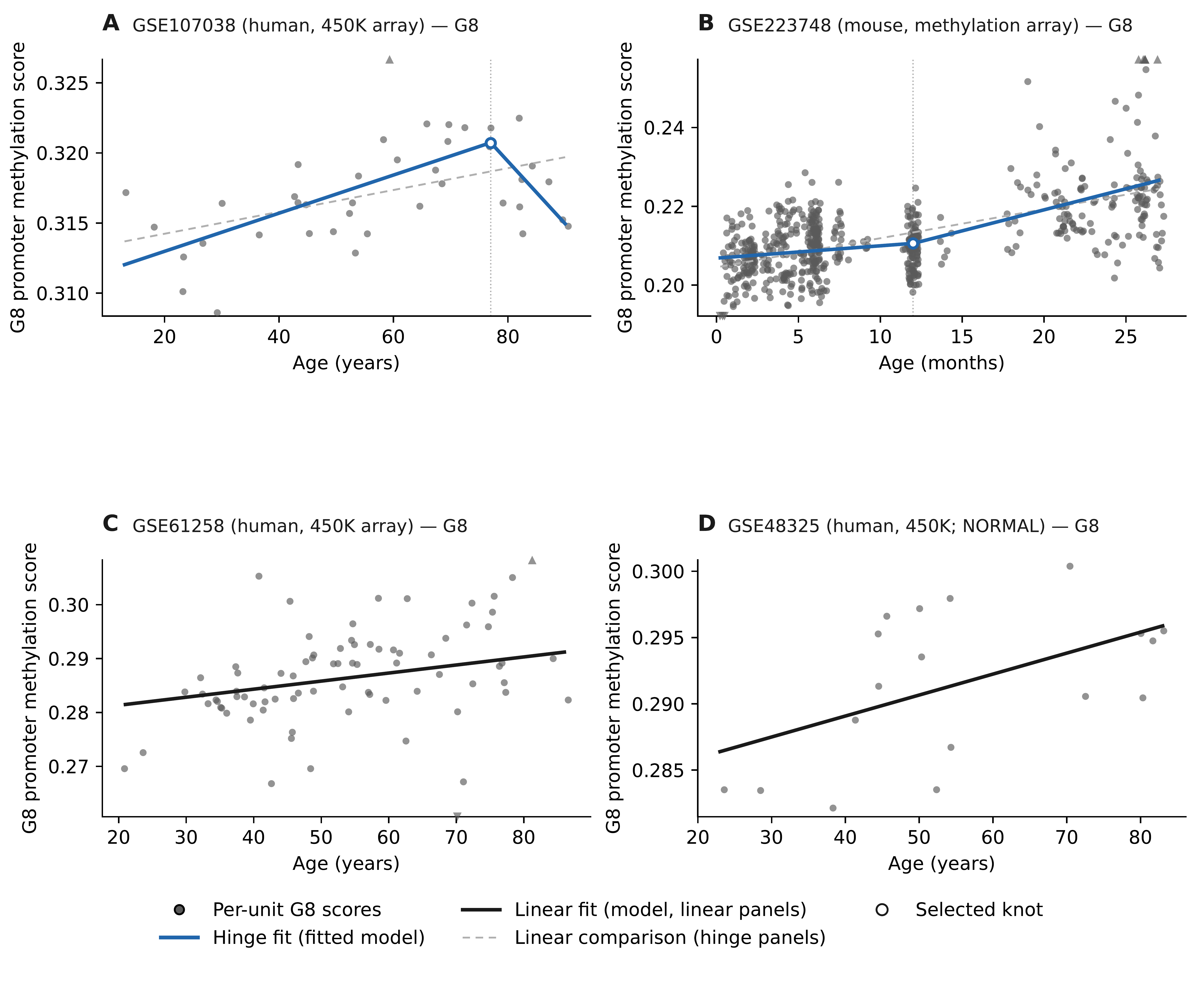

**Figure S9. Methylation-layer age trajectories (G8 promoter methylation score) in the four array datasets that the shape pass could fit.** **A** GSE107038 (human, 450K; n = 40): knot at 77 years, slopes +1.36e-04 then −4.45e-04 per year, permutation p = 0.006. The late decline rests on the oldest 9 donors. **B** GSE223748 (mouse; n = 613; ages in months): knot at 12 months, slopes +3.10e-04 then +1.07e-03 per month, permutation p = 0.001. **C** GSE61258 (human, 450K; n = 79; fitted with the frozen disease-status and fibrosis covariates, with the linear fit drawn at the covariate means): no hinge (nominal p = 0.624). **D** GSE48325 (human, 450K, normal subgroup; n = 18): no hinge (nominal p = 0.087). Solid lines are the fitted one-knot hinges with the knot marked, grey lines are linear fits, and no smoothing is drawn. Each y axis spans the 1st–99th percentile of the scores in that panel, and points outside it are drawn as triangles at the axis edge. In B, the fitted rise is about 0.02 beta units across the whole age range, small in absolute terms, and its axis is not comparable in scale with the expression figures. RRBS, WGBS and MBD-seq datasets were excluded because their G8 score uses a region-level construction.

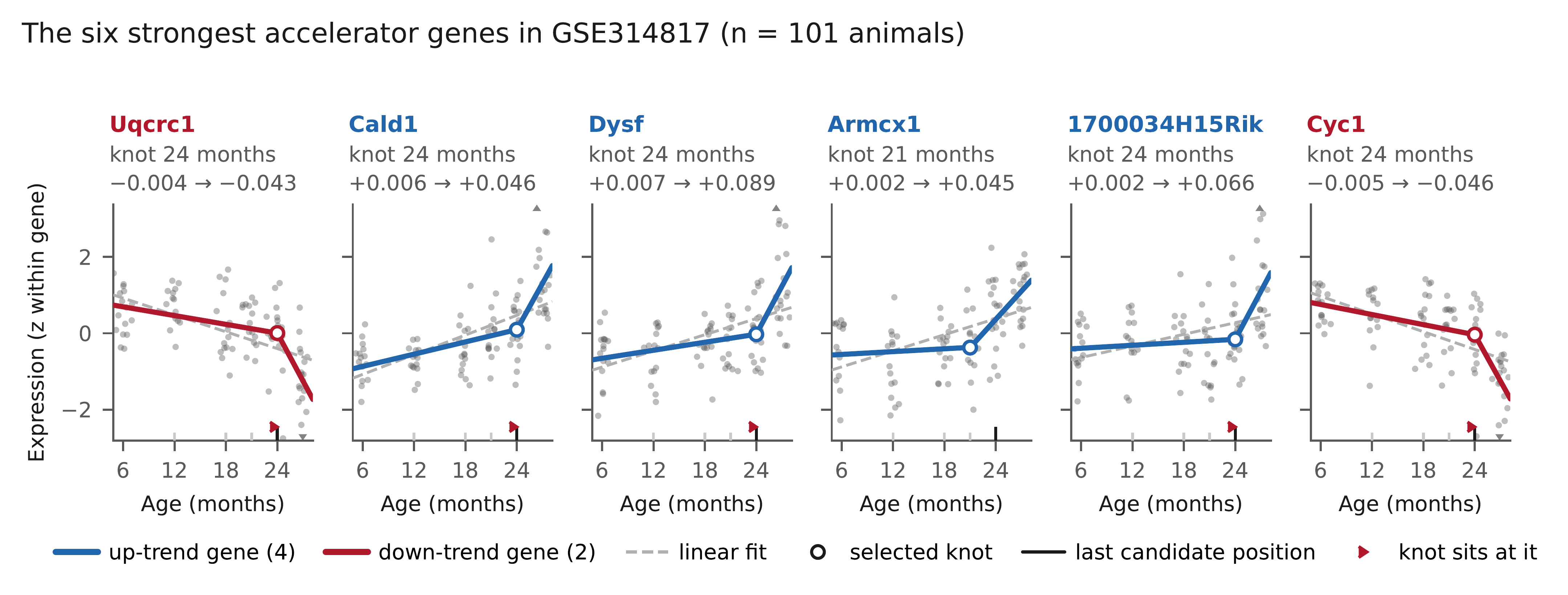

**Figure S10. The six leading accelerator genes in GSE314817 (mouse bulk RNA-seq, n = 101 animals, ages 6–27 months), ranked by BH q of the hinge-versus-linear F test and then by |post-knot slope|.** Points are per-animal expression, z-scored within gene, and each point is one animal, with its x position jittered by up to 0.4 months so that animals sharing a sampling age remain visible. Solid lines show the fitted one-knot hinge of each gene, two segments joined at the selected knot, and dashed lines the linear fit, an ordinary least-squares fit to the plotted z values. No smoothing curve is drawn. The bar beneath each panel marks the candidate knot grid {12, 18, 21, 24} months, with its last position in bold and a red triangle where the fitted knot sits at that position. Five of the six knots sit at the grid maximum (24 months), all except Armcx1 at 21 months, so these bends are best positions on the grid rather than located changepoints (main-text Section 3.1). Up-trend genes are blue, and the two down-trend genes, Uqcrc1 and Cyc1, both complex III subunits that reflect the late-steepening decline of the oxidative-phosphorylation programme, are red. Points beyond the y-axis range are drawn as triangles at the limit. Statistics under each panel title are those of the hinge model (raw-scale slopes per month). No gene reached the accelerator class at BH level in GSE132040 or GSE61260, so no panel shows cross-dataset replication. These are the strongest single-dataset accelerators, shown only as examples of the fitted shape.

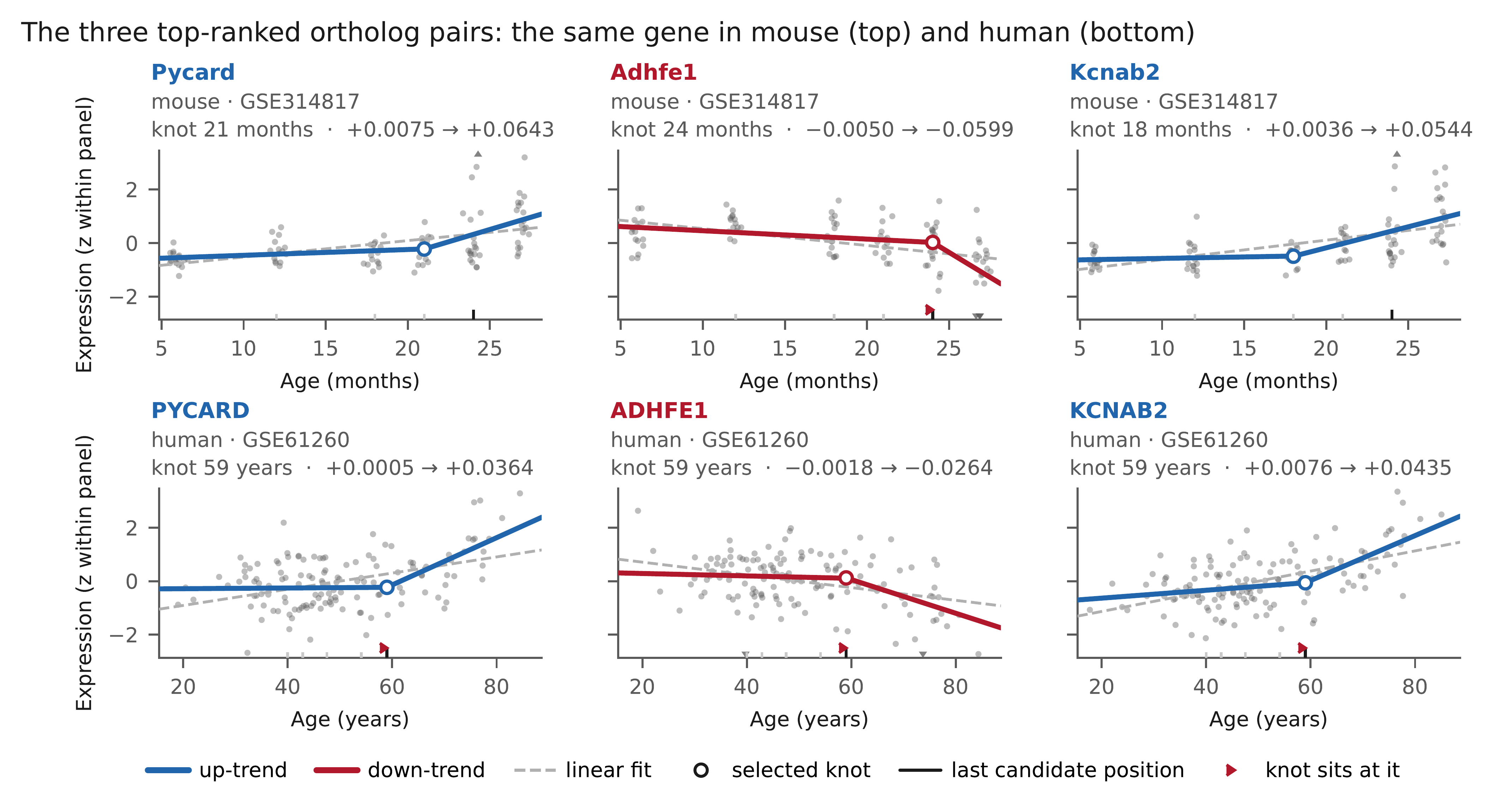

**Figure S11. Top 3 nominal ortholog pairs (uncorrected hinge p < 0.05 with accelerator geometry in both species, ranked by mouse p × human p).** Top row, the mouse gene in GSE314817. Bottom row, its 1:1 human ortholog in GSE61260 (disease-status-adjusted expression with the dummy contribution removed), plotted as adjusted values z-scored within panel. In each panel, the solid line is the fitted one-knot hinge, two segments joined at the selected knot, and the dashed line is the linear fit. No smoothing curve is drawn. In the human panels, the dashed line is an ordinary least-squares fit to the plotted adjusted values, whereas the human linear slope in the trajectory table comes from the joint design fit and differs from the plotted slope by about 0.001 per year. The bar beneath each panel marks the candidate knot grid of the dataset ({12, 18, 21, 24} months in mouse and {40, 42.89, 47.5, 54.11, 59} years in human), with its last position in bold and a red triangle where the fitted knot sits at that position. All three human knots sit at the grid maximum (59 years), as does one mouse knot (Adhfe1, 24 months), so these bends are best positions on the grid rather than located changepoints (main-text Section 3.1). The two segment slopes of each hinge are converted to the z scale by the conversion factor of the linear line in that panel (linear_slope_z / linear_slope), as in Figures S5 and S10. Points beyond the y-axis range are drawn as triangles at the limit. The 17 nominal pairs do not exceed the independence expectation (17 observed vs 11.8 expected; hypergeometric p = 0.073), so these panels illustrate shape resemblance at nominal level and do not show validated replication.

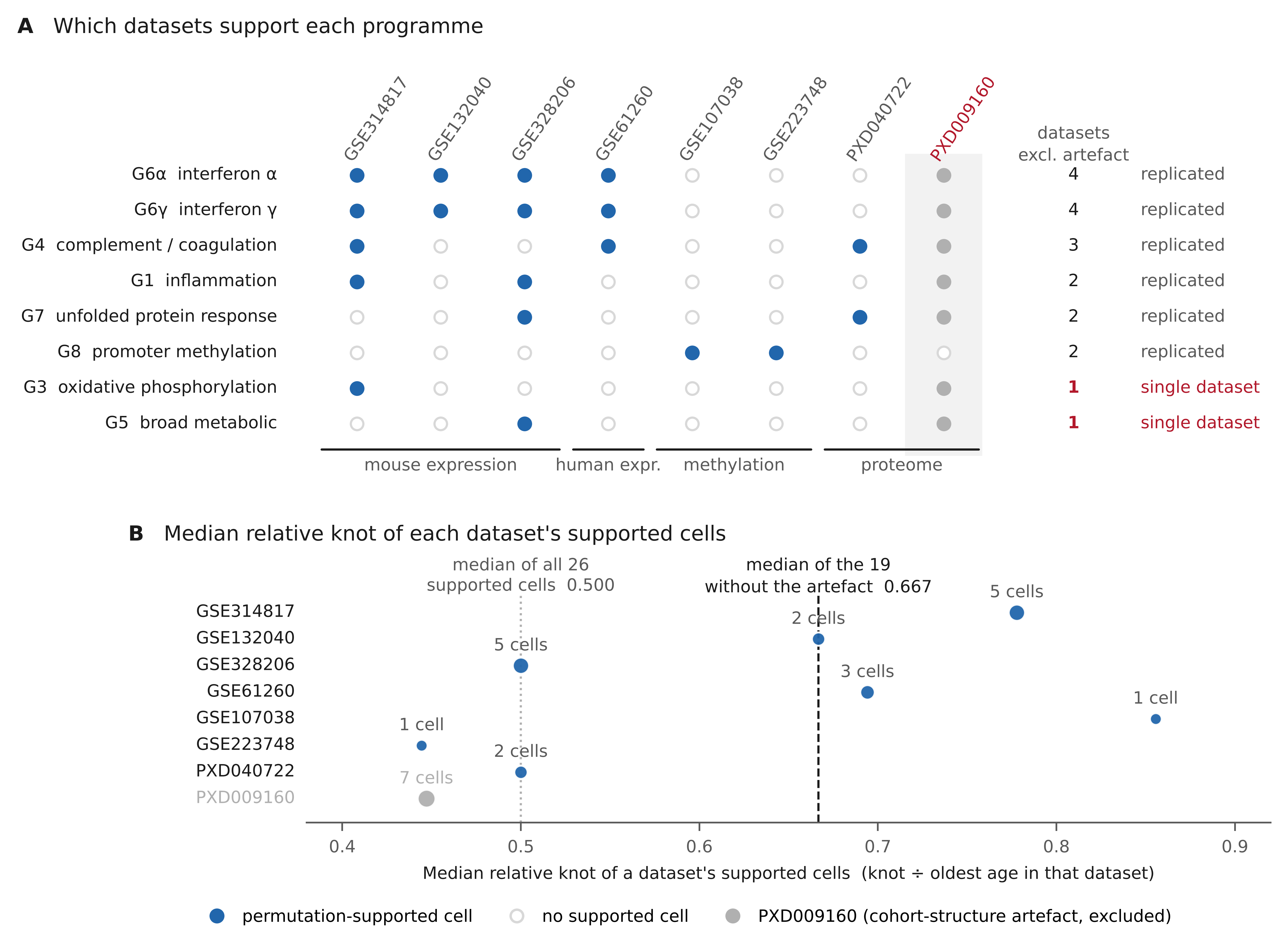

**Figure S12. The census summarised by dataset and by programme, a view of the replication structure of Figure 1.** **A** Datasets supporting each programme. A filled circle marks a dataset that holds at least one permutation-supported cell for that programme, and the counts at right are the supporting datasets per programme after exclusion of the PXD009160 artefact cohort (shaded column). G3 and G5 are flagged there as single-dataset programmes. Panel A marks only supported cells, so a blank position may be a fitted cell that was not supported or a combination that was never fitted. **B** Median relative knot of the supported cells in each dataset (fitted knot divided by the oldest age in that dataset), with the cell count at right. One proteome holds seven supported cells at a single knot and sets the overall median. Across all 26 supported cells the median relative knot is 0.500, and without the artefact cohort (19 supported cells of 81 fitted) it is 0.667. Source: the census tables deposited with the analysis record.

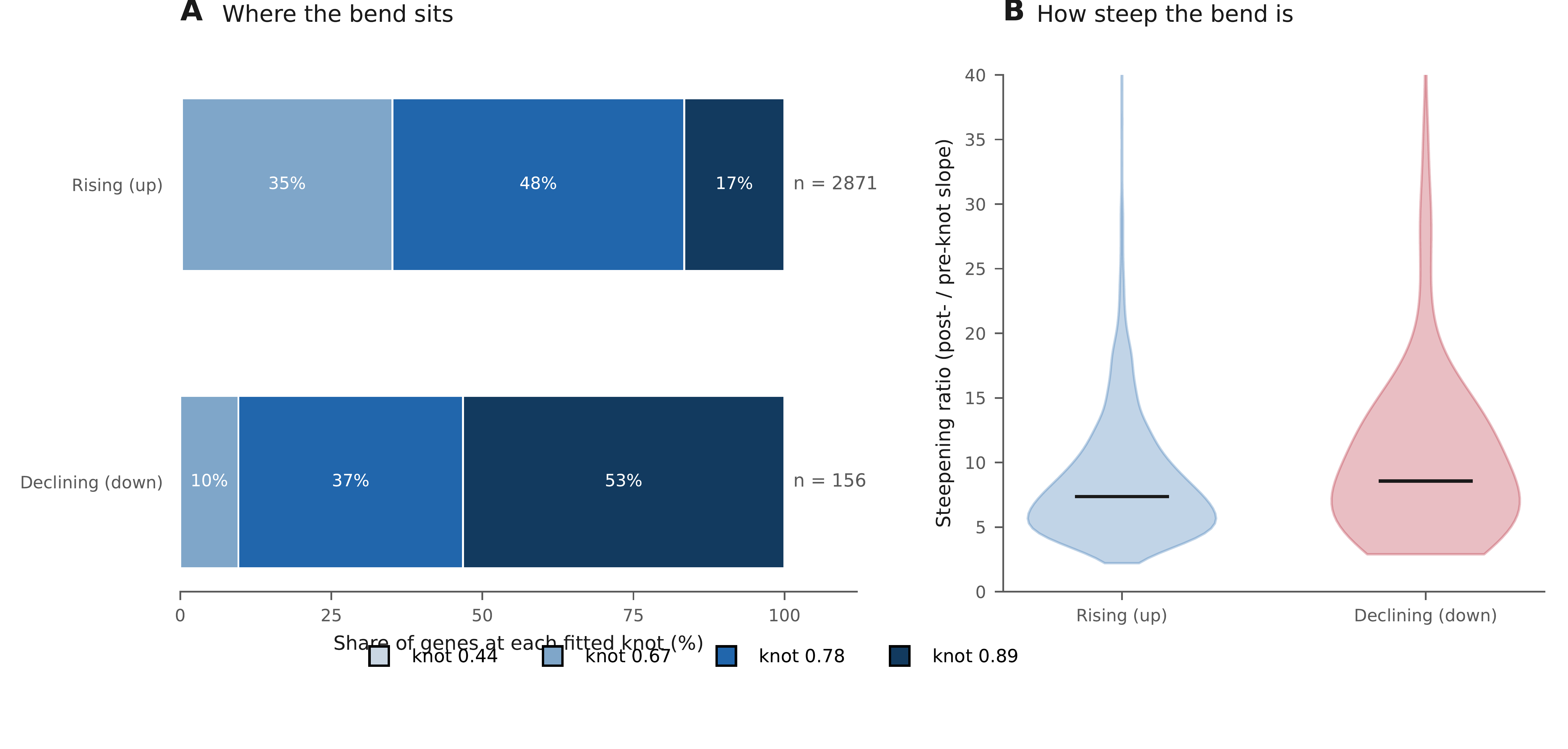

**Figure S13. The declining arm against the rising arm: shape coordinates of the mouse trend genes by direction.** **A** For each direction, the share of the set at each fitted knot position (declining, n = 156; rising, n = 2,871). **B** Distributions of the steepening ratio (|post-knot slope| / |pre-knot slope|; axis clipped at 40), defined for 87 declining and 1,746 rising genes. The ratio is undefined where the pre-knot slope is near zero or changes sign (1,194 genes). The declining arm bends later and slightly more steeply (median knot 0.889 against 0.778; median steepening 8.57 against 7.36). Because the declining arm is the smaller half of one screen (156 genes against 2,871 rising), the contrast describes the two halves of the screen and is not two independent results. All values are read from the saved figure-data table deposited with the analysis record (n = 3,027).

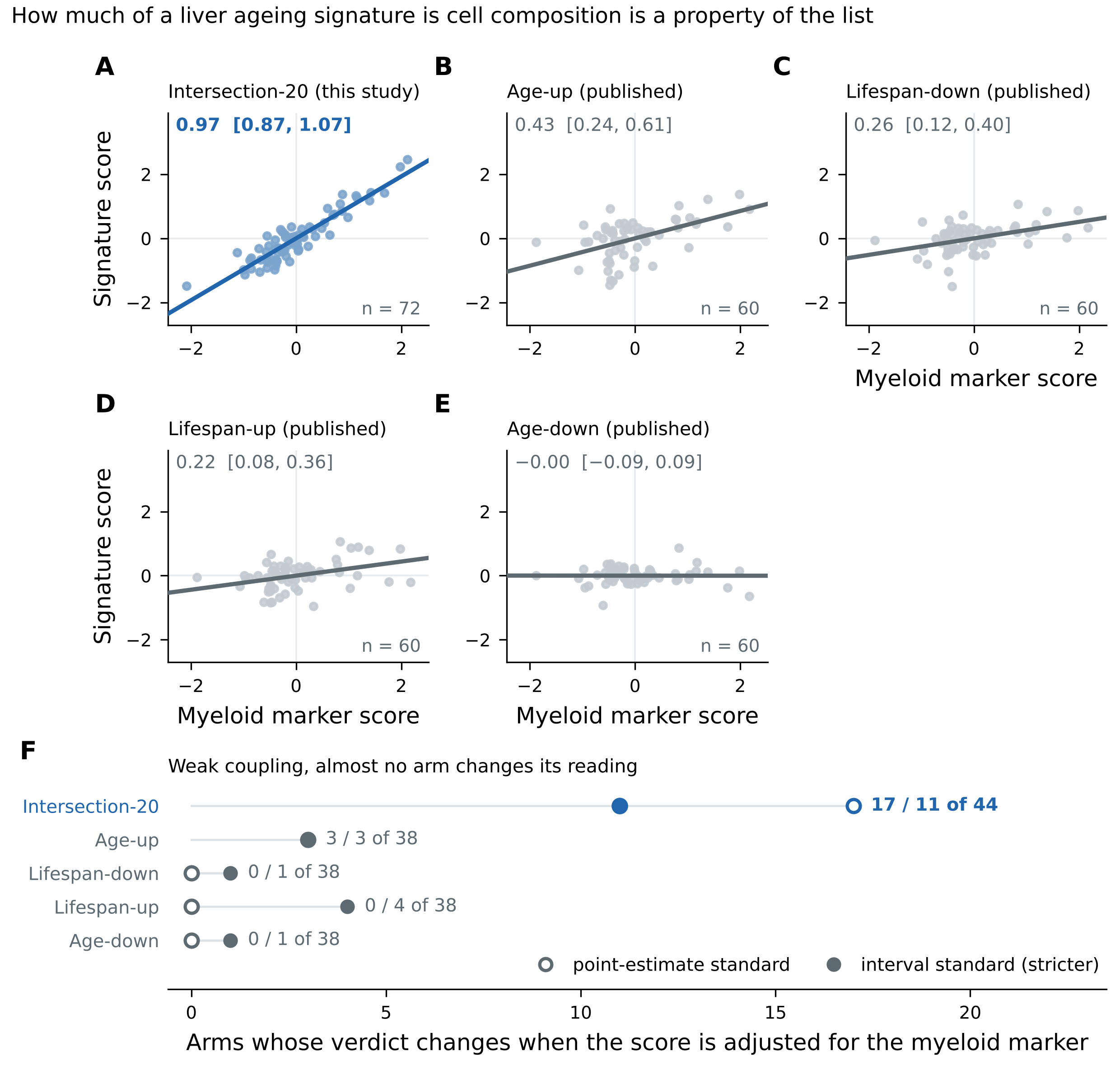

**Figure S14. How much of a liver ageing signature is cell composition is a property of the list.** **A−E** Control animals only; each panel regresses one signature score on the myeloid marker score and prints the fitted slope with its 95% interval (analytic OLS t interval). Both scores are centred. **A** The intersection-20 score of this paper, in Frame P (n = 72 control animals, demeaned within dataset × sex stratum; df = n − 5). **B−E** Four published ageing and lifespan gene lists scored in the control animals of the intervention cohorts, in Frame B (n = 60, demeaned within sex; df = n − 3): age-up 0.43 [0.24, 0.61], lifespan-down 0.26 [0.12, 0.40], lifespan-up 0.22 [0.08, 0.36] and age-down −0.00 [−0.09, 0.09], against 1.00 [0.90, 1.10] for the intersection-20 scored in the same 60 animals. Panel A shows the intersection-20 in Frame P, 0.97 [0.87, 1.07] in 72 animals, which is the estimate used for the adjustments in the main text. The coupling to myeloid content therefore differs by an order of magnitude between lists in current use. **F** Arms whose verdict changes when the score is adjusted for the myeloid marker, under the point-estimate standard (open circles) and the stricter interval standard (filled circles). The intersection-20 is scored in all 44 arms, the published lists only in the 38 arms of GSE292884, so the denominators differ and the counts are not directly comparable; for the published lists the interval-standard changes are mostly intervals moving off zero, not effects absorbed.

### Supplementary tables

**Table S1.** Status of each headline number in the Abstract: the rule that produced it, when that rule was fixed relative to the results it governs, and the value under the rule as first specified or under the main alternative. ‘Frozen’ in this supplement, as in the main text, refers to the companion re-analysis. The rules of this study are pre-specified at best, and several were fixed after exploratory results had been seen. The last two columns give the family of tests to which each claim belongs and the error control actually applied.

| **Headline number (Abstract)** | **Rule that produced it** | **When the rule was fixed** | **Value under the rule as first specified, or the alternative** | **Test family** | **Error control actually used** |
| --- | --- | --- | --- | --- | --- |
| 19 of 81 fits beat a linear null | Hinge versus line with knot re-selection; Freedman–Lane permutation against a linear null | Hinge test before fitting; Freedman–Lane added during revision | 19 of 81 under age-label permutation alone (the same cells); 18 of 81 with processing batch modelled in GSE328206 | 81 dataset × programme cells (artefact cohort excluded) | Per-cell permutation p < 0.05 (1,000 permutations, knot re-selected), no multiplicity correction; the count is compared with about 4 expected if the cells were independent, which they are not |
| 15 steepen after the knot, 7 by reversing direction | Shape classes from the signs of the two segments | Added during revision | Earlier text: 15 of 19 ‘rise after the knot’, without shape classes | The 19 supported cells | None; descriptive classification |
| Bends at 18–21 months; at or after 59 years | Grid knots at age quantiles; a knot at the grid maximum read as a lower bound | Grid before fitting | 7 of the 19 knots at their grid maximum, the human one included | Knot positions of the supported cells | None; descriptive, with knots at the grid maximum read as lower bounds |
| Twenty genes accelerated late in both species | Two-of-three bend-axis ranking in both candidate pools | After the optimisation results were seen (post hoc) | — | Trend lists (3,027 mouse, 92 human) and candidate pools (159, 110) | Trend rule at nominal p < 0.05 per gene, uncorrected; list counts certified against 1,000 age permutations (GSE132040 not certified); no error control for the two-of-three ranking; the cross-species overlap lies within a myeloid-matched null (p = 0.134) |
| None of 32 genes cell-intrinsic (23 composition, 8 mixed, 1 indeterminate) | Carrier rule: line 1 within each gene’s carrier compartment | After the Kupffer judging’s results were seen | Kupffer judging (fixed 3 December 2026): 21 composition, 9 mixed, 1 intrinsic (ADHFE1), 1 indeterminate | The 32 judged genes | Per-gene nominal tests for both lines, uncorrected; verdict ensemble calibrated against a permutation null; TOST sensitivity; positive control, 80% detection at 0.083 logCPM per rank |
| At most 22% of the twenty-gene score’s rise within cell types | Counterfactual decomposition, rank slope; decision threshold 50% | Estimand and threshold before the run, which was added during revision | Secondary estimand, hinge increment at the middle group: 24.8% [3.1, 42.7] | Single estimand fixed before the run | 95% interval from 2,000 age-stratified animal bootstraps against the 50% threshold; no multiplicity |
| Moved with a myeloid marker score (slope +0.97) as their coupling within controls predicts | Arm-level regression; pseudo-arm null from controls | Regression with the intervention analysis (exploratory); null added during revision | Earlier text: p = 1.8e-16 against zero and a joint interaction test, both withdrawn | Single arm-level regression (44 arms) | Pseudo-arm null of 10,000 sets drawn from controls |
| Extending regimens lowered the marker beyond noise only in females | Class means against the pseudo-arm null | Added during revision | Females p = 0.0021; males at the 43rd percentile of the null | Six female D tests (intersection-20, bend-37, core-12, myeloid, G3, declining arm), the complete family; D is undefined in males, which have no detrimental arm | 10,000 label permutations, Bonferroni α = 0.0083: intersection-20 (p = 0.0019) and bend-37 (p = 0.0049) pass, core-12 (p = 0.0148) does not |
| No rise in the score or myeloid content detected in healthy human nuclei | Pre-specified gate on the whole-liver score; post hoc follow-up | Rules fixed before scoring | Pre-specified outcome: cannot test | Single pre-stated gate | No multiplicity; the pre-specified outcome is cannot test |
| Restoration of more than 25–30% of the declining arm’s deficit excluded | Composition-adjusted response, coefficient estimated in old or in pooled controls | Added during revision | Unadjusted, only restoration above 66% is excluded; earlier text gave pooled power 0.28 | Female lifespan-extending arms of GSE292884 | 95% upper limit of the recoverable share after composition adjustment: 25.1% (pooled-control coefficient) and 29.9% (old-control coefficient), 65.7% unadjusted; intervals from adjusted effects with the coefficient re-estimated in each bootstrap; no multiplicity correction |

**Table S2.** All permutation-supported trajectory-shape cells (26 of 88 fitted cells; nominal F p < 0.05 and age-permutation p < 0.05; 19 of 81 after excluding the PXD009160 artefact cohort), with the unit-free features (relative knot, steepening ratio) ahead of the raw segment slopes. Knot and segment slopes are on the dataset's own age scale (months, years, days, or age-group ranks for GSE328206). The relative knot is the knot divided by the dataset's age-scale maximum. A dash for a steepening ratio means the pre-knot segment is below the noise floor, so the ratio is undefined. Age perm. p: 1,000 permutations of the age labels, knot re-selected in each. FL p: Freedman–Lane permutation against a linear null (10,000 permutations of the linear model's residuals, knot re-selected in each; seed 20261205; main-text Section 2.9), the p value reported in the main text. It was computed for the 19 cells outside the artefact cohort, all of which survive. BH q: Benjamini–Hochberg adjustment of the nominal F-test p values across all 88 fitted cells, for reference only. Under knot search the nominal p is anti-conservative, so q is not a calibrated false-discovery rate.

| **Dataset** | **Programme** | **n** | **Knot** | **Rel. knot** | **Steepening ratio** | **Segment slopes** | **Age perm. p** | **FL p** | **BH q (ref.)** |
| --- | --- | --- | --- | --- | --- | --- | --- | --- | --- |
| PXD009160 | G1 | 319 | 350.94 | 0.447 | — | -0.003 → +0.001 | ≤ 0.001 | — | 0.002 |
| GSE328206_GEX | G1 | 40 | 2 | 0.500 | 16.75 | +0.028 → +0.477 | 0.002 | 0.002 | 0.006 |
| GSE314817 | G1 | 101 | 18 | 0.667 | 8.56 | +0.010 → +0.088 | 0.012 | 0.011 | 0.022 |
| PXD009160 | G3 | 319 | 350.94 | 0.447 | — | -0.003 → +0.000 | 0.003 | — | 0.006 |
| GSE314817 | G3 | 101 | 21 | 0.778 | — | -0.003 → -0.060 | 0.030 | 0.034 | 0.051 |
| PXD040722 | G4 | 16 | 2 | 0.500 | 0.05 | +1.289 → +0.060 | 0.002 | 0.003 | 0.006 |
| PXD009160 | G4 | 319 | 350.94 | 0.447 | — | -0.003 → +0.001 | ≤ 0.001 | — | 0.002 |
| GSE314817 | G4 | 101 | 21 | 0.778 | 13.03 | +0.007 → +0.093 | ≤ 0.001 | 0.0005 | 0.002 |
| GSE61260 | G4 | 134 | 54.11 | 0.637 | — | -0.005 → +0.015 | 0.044 | 0.040 | 0.064 |
| PXD009160 | G5 | 319 | 350.94 | 0.447 | — | -0.003 → +0.000 | 0.003 | — | 0.006 |
| GSE328206_GEX | G5 | 40 | 3 | 0.750 | 13.29 | -0.020 → -0.272 | 0.046 | 0.045 | 0.067 |
| PXD009160 | G6_ALPHA | 319 | 350.94 | 0.447 | — | -0.003 → +0.001 | ≤ 0.001 | — | 0.001 |
| GSE328206_GEX | G6_ALPHA | 40 | 2 | 0.500 | 12.82 | -0.048 → +0.610 | 0.006 | 0.004 | 0.011 |
| GSE314817 | G6_ALPHA | 101 | 21 | 0.778 | 7.19 | +0.019 → +0.137 | 0.020 | 0.012 | 0.022 |
| GSE61260 | G6_ALPHA | 134 | 59 | 0.694 | 2.27 | -0.010 → +0.022 | 0.015 | 0.013 | 0.026 |
| GSE132040 | G6_ALPHA | 55 | 18 | 0.667 | 4.13 | -0.027 → +0.111 | 0.034 | 0.035 | 0.064 |
| PXD009160 | G6_GAMMA | 319 | 350.94 | 0.447 | — | -0.004 → +0.001 | 0.002 | — | 0.001 |
| GSE328206_GEX | G6_GAMMA | 40 | 2 | 0.500 | 18.16 | -0.033 → +0.598 | 0.002 | 0.003 | 0.006 |
| GSE314817 | G6_GAMMA | 101 | 18 | 0.667 | 14.05 | +0.007 → +0.101 | 0.011 | 0.012 | 0.020 |
| GSE61260 | G6_GAMMA | 134 | 59 | 0.694 | 4.11 | -0.005 → +0.021 | 0.017 | 0.020 | 0.037 |
| GSE132040 | G6_GAMMA | 55 | 18 | 0.667 | 4.71 | -0.022 → +0.102 | 0.043 | 0.044 | 0.067 |
| GSE328206_GEX | G7 | 40 | 2 | 0.500 | 2.35 | -0.151 → +0.356 | 0.002 | 0.0010 | 0.003 |
| PXD009160 | G7 | 319 | 350.94 | 0.447 | — | -0.003 → +0.001 | ≤ 0.001 | — | 0.002 |
| PXD040722 | G7 | 16 | 2 | 0.500 | 0.19 | +1.119 → -0.218 | 0.040 | 0.044 | 0.082 |
| GSE223748 | G8 | 613 | 12 | 0.444 | — | +0.000 → +0.001 | ≤ 0.001 | 0.0003 | 0.001 |
| GSE107038 | G8 | 40 | 77 | 0.856 | — | +0.000 → -0.000 | 0.006 | 0.007 | 0.013 |

Two cautions attach to this table (main text): PXD009160 places the same knot (day 351 of its series) in all seven of its programmes with minute slopes, a cohort-structure artefact, and PXD040722 (n = 16) bends in the opposite direction (early rise, then plateau) where it bends at all. GSE107038's supported hinge rests on slopes of order 0.000 per year (statistically supported, biologically negligible in magnitude) and on the oldest 9 donors above its knot. Support requires both permutation tests, age-label and Freedman–Lane (main-text Section 2.2). Of the 19 post-exclusion supported cells in this table, 13 also have a Benjamini–Hochberg q below 0.05, and the six that do not are GSE314817 G3 (q = 0.051), GSE61260 G4 (q = 0.064), GSE328206_GEX G5 (q = 0.067), GSE132040 G6α (q = 0.064) and G6γ (q = 0.067), and PXD040722 G7 (q = 0.082).

Shape classes. Each of the 19 supported cells outside PXD009160 is classified by the signs of its two segments, as the gene-level classes are. Same-sign steepening, 8 cells: GSE314817 G1, G3, G4, G6α and G6γ; GSE328206 G1 and G5; GSE61260 G4 (GSE314817 G3 and GSE61260 G4 have a pre-knot segment below the noise floor, read as flat). Reversal into a steeper rise, 7 cells: GSE328206 G6α, G6γ and G7; GSE132040 G6α and G6γ; GSE61260 G6α and G6γ. Deceleration, 2 cells: PXD040722 G4 and G7. Both segments below the slope floor, 2 cells: GSE223748 G8 and GSE107038 G8. By shape class, same-sign steepening occurs in two datasets for G1 (GSE314817, GSE328206) and G4 (GSE314817, GSE61260), and a steeper rise after the knot, by steepening or reversal, in four datasets each for G6α and G6γ. Classes are read from point estimates, and pre-knot slopes are not tested individually. GSE328206 knots are on an age-group-rank scale. Its groups are 11–15, 53, 80–82, 105 and 121–122 weeks old, so its middle-group knot lies at about 19 months.

**Table S3.** The shape-consistency core, the 12 cross-species concordant pairs, with mouse features and Kupffer composition verdicts (mouse arm primary). Relative knot, knot divided by the maximum age of the dataset. Eleven of the 12 human knots fall at relative age 0.694 (59 years) and the MVP knot at 0.559. A human steepening ratio is defined for four pairs (ICAM1, 13.78; RAP2B, 6.37; KCNAB2, 5.69; ELF3, 5.35) and is undefined for the others, whose pre-knot segments lie below the noise floor of the dataset. A dash for a steepening ratio indicates that the pre-knot segment is below the noise floor (flat, then steep). BH q is the strict-pass value of the mouse gene in GSE314817 where it is a strict accelerator.

| **Mouse** | **Human** | **Direction** | **Mouse rel. knot** | **Mouse ratio** | **BH q** | **Composition verdict** |
| --- | --- | --- | --- | --- | --- | --- |
| Adap1 | ADAP1 | up | 0.778 | 7.03 | 0.034 | composition |
| Adhfe1 | ADHFE1 | down | 0.889 | 11.94 | 0.014 | mixed (carrier; S11) |
| Bace2 | BACE2 | up | 0.889 | 14.84 | 0.028 | mixed |
| Ehd4 | EHD4 | up | 0.778 | 8.18 | 0.026 | composition |
| Elf3 | ELF3 | up | 0.889 | 8.17 | not BH | mixed |
| Icam1 | ICAM1 | up | 0.778 | 3.65 | not BH | composition |
| Kcnab2 | KCNAB2 | up | 0.667 | 15.10 | 0.028 | mixed |
| Mvp | MVP | up | 0.778 | 3.96 | not BH | mixed |
| Pycard | PYCARD | up | 0.778 | 8.54 | 0.045 | composition |
| Rap2b | RAP2B | up | 0.667 | 14.97 | 0.030 | composition |
| Slc30a1 | SLC30A1 | up | 0.778 | — | not BH | indeterminate |
| Tnf | TNF | up | 0.667 | — | not BH | mixed |

**Table S4.** The 37-gene human bend-strength ranking (genes passing at least two of axes A, B and C), with continuous axis values. This is a ranking and not a cut-off (see the independence caveat above).

| **Rank** | **Mouse** | **Human** | **Tier** | **A perm p** | **B hinge p** | **C stability** | **Axes passed** |
| --- | --- | --- | --- | --- | --- | --- | --- |
| 1 | Btk | BTK | C | 0.003 | 0.041 | 0.96 | 3 |
| 2 | Nckap1l | NCKAP1L | C | 0.005 | 0.00312 | 0.89 | 3 |
| 3 | Acvrl1 | ACVRL1 | C | 0.005 | 0.0328 | 0.87 | 3 |
| 4 | Kcnab2 | KCNAB2 | A | 0.00999 | 0.00611 | 0.90 | 3 |
| 5 | Spi1 | SPI1 | C | 0.00999 | 0.00597 | 0.92 | 3 |
| 6 | Samhd1 | SAMHD1 | C | 0.002 | 0.00174 | 0.96 | 2 |
| 7 | Cybb | CYBB | C | 0.003 | 0.224 | 0.90 | 2 |
| 8 | Msr1 | MSR1 | C | 0.003 | 0.65 | 0.94 | 2 |
| 9 | Asah1 | ASAH1 | C | 0.004 | 0.0574 | 0.90 | 2 |
| 10 | Fcer1g | FCER1G | C | 0.004 | 0.381 | 0.88 | 2 |
| 11 | Hck | HCK | C | 0.004 | 0.535 | 0.92 | 2 |
| 12 | Hp | HP | C | 0.005 | 0.0013 | 0.98 | 2 |
| 13 | Axl | AXL | C | 0.00599 | 0.589 | 0.91 | 2 |
| 14 | C1qa | C1QA | C | 0.00599 | 0.0788 | 0.97 | 2 |
| 15 | Hmox1 | HMOX1 | C | 0.00599 | 0.159 | 0.86 | 2 |
| 16 | Actn1 | ACTN1 | C | 0.00999 | 0.582 | 0.92 | 2 |
| 17 | C1qb | C1QB | C | 0.00999 | 0.161 | 0.93 | 2 |
| 18 | Lyn | LYN | C | 0.00999 | 0.513 | 0.82 | 2 |
| 19 | Plek | PLEK | C | 0.00999 | 0.634 | 0.84 | 2 |
| 20 | Prcp | PRCP | C | 0.013 | 0.544 | 0.81 | 2 |
| 21 | Clec1b | CLEC1B | C | 0.018 | 0.464 | 0.85 | 2 |
| 22 | Rhog | RHOG | C | 0.034 | 0.161 | 0.83 | 2 |
| 23 | Slamf8 | SLAMF8 | B | 0.037 | 0.134 | 0.83 | 2 |
| 24 | Pycard | PYCARD | A | 0.000999 | 0.0323 | 0.94 | 2 |
| 25 | Irf7 | IRF7 | C | 0.003 | 0.0405 | 0.93 | 2 |
| 26 | Oas2 | OAS2 | C | 0.004 | 0.502 | 0.92 | 2 |
| 27 | Cd86 | CD86 | C | 0.00899 | 0.26 | 0.86 | 2 |
| 28 | Elf4 | ELF4 | C | 0.00899 | 0.119 | 0.90 | 2 |
| 29 | Hpse | HPSE | C | 0.00899 | 0.354 | 0.82 | 2 |
| 30 | Ms4a4a | MS4A4A | B | 0.00999 | 0.465 | 0.89 | 2 |
| 31 | Cd48 | CD48 | C | 0.011 | 0.543 | 0.83 | 2 |
| 32 | Ifi27 | IFI27 | B | 0.012 | 0.0228 | 0.84 | 2 |
| 33 | P2ry12 | P2RY12 | C | 0.012 | 0.348 | 0.90 | 2 |
| 34 | Lcp2 | LCP2 | C | 0.015 | 0.282 | 0.82 | 2 |
| 35 | Ltbr | LTBR | C | 0.02 | 0.0249 | 0.80 | 2 |
| 36 | Cmklr1 | CMKLR1 | C | 0.026 | 0.0942 | 0.82 | 2 |
| 37 | Cps1 | CPS1 | C | 0.032 | 0.128 | 0.86 | 2 |

**Table S5.** Equivalence-testing (TOST) sensitivity of the 32 composition verdicts (specified after the verdicts were seen). Composition additionally requires the within-carrier slope's 90% confidence interval to sit inside the stated margin (TOST, α = 0.05). The first row (carrier rule, no margin) gives the counts reported in the main text (Table S11). Under the original Kupffer-only rule the counts are 21 composition, 9 mixed, 1 intrinsic and 1 indeterminate (Section S5).

| **Margin (logCPM per rank)** | **Composition** | **Mixed** | **Cell-intrinsic** | **Indeterminate** |
| --- | --- | --- | --- | --- |
| Carrier rule (no margin) | 23 | 8 | 0 | 1 |
| ± 0.05 | 1 | 6 | 0 | 25 |
| ± 0.10 | 17 | 7 | 0 | 8 |
| ± 0.15 | 20 | 7 | 0 | 5 |
| ± 0.20 | 21 | 8 | 0 | 3 |

Every row totals 32. The intrinsic count is 0 at every margin, and the first row (carrier rule, no margin) gives the counts reported in the main text.

**Table S6.** Per-animal calibration of the myeloid marker score against measured myeloid fractions in GSE328206 (40 animals, eight per age group; 295,364 nuclei; Sections 2.9 and 3.3). Fractions are each annotated compartment's nuclei over all of the animal's nuclei, so the myeloid fraction is the Kupffer and non-resident fractions summed. The marker score is the frozen 12-gene panel score of Section 2.6 in the animal's whole-liver pseudobulk. Age-group rank runs 0 to 4 in age order. Across the 40 animals, Pearson r with Fisher-z 95% CI (Spearman ρ): myeloid fraction 0.890 [0.801, 0.941] (0.872); Kupffer fraction 0.878 [0.780, 0.934] (0.891); non-resident myeloid fraction 0.725 [0.535, 0.846] (0.675).

| **Animal** | **Age-group rank** | **Nuclei** | **Kupffer nuclei** | **Non-resident myeloid nuclei** | **Kupffer fraction** | **Non-resident fraction** | **Myeloid fraction** | **Marker score** |
| --- | --- | --- | --- | --- | --- | --- | --- | --- |
| young_1 | 0 | 7,001 | 377 | 72 | 0.054 | 0.010 | 0.064 | −0.532 |
| young_2 | 0 | 6,390 | 356 | 56 | 0.056 | 0.009 | 0.064 | −0.563 |
| young_3 | 0 | 6,267 | 281 | 30 | 0.045 | 0.005 | 0.050 | −0.591 |
| young_4 | 0 | 3,973 | 155 | 36 | 0.039 | 0.009 | 0.048 | −0.529 |
| young_5 | 0 | 7,940 | 702 | 47 | 0.088 | 0.006 | 0.094 | 0.320 |
| young_6 | 0 | 8,698 | 480 | 54 | 0.055 | 0.006 | 0.061 | −0.537 |
| young_7 | 0 | 8,238 | 550 | 43 | 0.067 | 0.005 | 0.072 | −0.471 |
| young_8 | 0 | 6,544 | 372 | 38 | 0.057 | 0.006 | 0.063 | −0.588 |
| mid_age_1 | 1 | 8,698 | 878 | 113 | 0.101 | 0.013 | 0.114 | 0.289 |
| mid_age_2 | 1 | 5,915 | 452 | 186 | 0.076 | 0.031 | 0.108 | 0.262 |
| mid_age_3 | 1 | 6,784 | 619 | 129 | 0.091 | 0.019 | 0.110 | −0.070 |
| mid_age_4 | 1 | 2,865 | 327 | 133 | 0.114 | 0.046 | 0.161 | 0.903 |
| mid_age_5 | 1 | 7,222 | 275 | 38 | 0.038 | 0.005 | 0.043 | −0.773 |
| mid_age_6 | 1 | 8,880 | 696 | 155 | 0.078 | 0.017 | 0.096 | 0.069 |
| mid_age_7 | 1 | 8,580 | 444 | 77 | 0.052 | 0.009 | 0.061 | −0.611 |
| mid_age_8 | 1 | 7,901 | 489 | 60 | 0.062 | 0.008 | 0.069 | −0.329 |
| old_1 | 2 | 10,549 | 756 | 126 | 0.072 | 0.012 | 0.084 | −0.343 |
| old_2 | 2 | 10,960 | 594 | 70 | 0.054 | 0.006 | 0.061 | −1.115 |
| old_3 | 2 | 7,756 | 372 | 192 | 0.048 | 0.025 | 0.073 | −0.807 |
| old_4 | 2 | 5,845 | 219 | 51 | 0.037 | 0.009 | 0.046 | −0.722 |
| old_5 | 2 | 9,688 | 492 | 82 | 0.051 | 0.008 | 0.059 | −0.735 |
| old_6 | 2 | 7,911 | 334 | 37 | 0.042 | 0.005 | 0.047 | −0.824 |
| old_7 | 2 | 9,416 | 1,191 | 125 | 0.126 | 0.013 | 0.140 | 0.118 |
| old_8 | 2 | 5,377 | 297 | 46 | 0.055 | 0.009 | 0.064 | −0.565 |
| pre_ger_1 | 3 | 6,652 | 834 | 148 | 0.125 | 0.022 | 0.148 | 0.582 |
| pre_ger_2 | 3 | 6,847 | 1,045 | 198 | 0.153 | 0.029 | 0.182 | 0.922 |
| pre_ger_3 | 3 | 6,729 | 817 | 125 | 0.121 | 0.019 | 0.140 | 0.828 |
| pre_ger_4 | 3 | 8,188 | 1,178 | 554 | 0.144 | 0.068 | 0.212 | 0.830 |
| pre_ger_5 | 3 | 4,932 | 524 | 162 | 0.106 | 0.033 | 0.139 | 0.608 |
| pre_ger_6 | 3 | 3,099 | 138 | 43 | 0.045 | 0.014 | 0.058 | −0.727 |
| pre_ger_7 | 3 | 10,911 | 1,893 | 314 | 0.173 | 0.029 | 0.202 | 0.971 |
| pre_ger_8 | 3 | 9,977 | 1,091 | 253 | 0.109 | 0.025 | 0.135 | −0.126 |
| geriatric_1 | 4 | 6,588 | 518 | 305 | 0.079 | 0.046 | 0.125 | −0.741 |
| geriatric_2 | 4 | 6,118 | 537 | 137 | 0.088 | 0.022 | 0.110 | −0.519 |
| geriatric_3 | 4 | 7,870 | 1,674 | 831 | 0.213 | 0.106 | 0.318 | 1.980 |
| geriatric_4 | 4 | 7,949 | 947 | 328 | 0.119 | 0.041 | 0.160 | 0.316 |
| geriatric_5 | 4 | 10,458 | 2,945 | 1,863 | 0.282 | 0.178 | 0.460 | 1.776 |
| geriatric_6 | 4 | 6,704 | 663 | 174 | 0.099 | 0.026 | 0.125 | 0.080 |
| geriatric_7 | 4 | 6,988 | 904 | 1,905 | 0.129 | 0.273 | 0.402 | 1.891 |
| geriatric_8 | 4 | 5,956 | 830 | 246 | 0.139 | 0.041 | 0.181 | 0.070 |

**Table S7.** Merged candidate sets and cross-species concordance tests. Per-dataset outputs of the two rules, with permutation calibration and false-positive content, are in Table S8. A list is count-certified when its observed count is extreme against 1,000 age permutations (empirical p ≤ 0.05; main-text Section 2.4). Overlap p values come from 200 joint age permutations, and expected counts are hypergeometric expectations under no age association. Under the linear benchmark (100 replicates in both species), the expected counts are 0.69 for the mouse–mouse concordant set (fold 33.3×), 0.70 for overlapping ortholog pairs and 0.42 for concordant pairs (fold 28.6×), and 0 for the 20-gene intersection. Every observed count exceeds all 100 replicates. Against gene sets matched for myeloid specificity and expression level (10,000 permutations), the expected counts are 13.17 for overlapping ortholog pairs (p = 0.134), 7.99 for concordant pairs (p = 0.062) and 7.36 for up-arm pairs (p = 0.070; main-text Section 3.2).

| **Set or test** | **Count** | **Expected by chance** | **Fold** | **p** |
| --- | --- | --- | --- | --- |
| Mouse union set (trend rule, ≥1 mouse dataset) | 3,027 (2,871 up / 156 down) | — | — | — |
| Trend accelerators in both mouse datasets | 23 | — | — | — |
| Direction-concordant in both mouse datasets † | 23 of 23 | 7.1 | 3.2× | ≤ 0.005 |
| Cross-species concordant ortholog pairs | 12 | 5.1 | 2.4× | — |
| of which up-arm | 11 | 4.7 | 2.3× | ≤ 0.005 |
| of which down-arm | 1 | 0.4 | 2.5× | 0.32 |

† The mouse–mouse concordance inherits the GSE132040 trend list, which is not count-certified (Table S8). On certified datasets alone the overlap has no counterpart, and the claim is scoped to the uncertified basis (main-text Section 3.2).

**Table S8.** Per-dataset output of the two gene-level rules, with permutation calibration. Under the strict (Benjamini–Hochberg) rule the accelerator class is empty in two of the three datasets, whereas the trend rule returns count-certified pools in two of the three. A list is count-certified when its observed count is extreme against 1,000 age permutations (empirical p at or below 0.05; Section 2.4).

| **Dataset** | **Species** | **BH rule (q < 0.05)** | **Trend rule (total / up / down)** | **Permutation null (mean / max of 1,000)** | **Observed / null mean** | **Count certified (empirical p)** | **Estimated false-positive share** |
| --- | --- | --- | --- | --- | --- | --- | --- |
| GSE314817 | mouse | 955 | 2,949 / 2,793 / 156 | 70.9 / 1,485 | 41.6× | yes — p = 0.001 | ≈2.4% (6.6% at the null 95th percentile) |
| GSE132040 | mouse | 0 | 101 / 101 / 0 | 57.1 / 2,993 | 1.8× | no — p = 0.104 | — |
| GSE61260 | human | 0 | 92 / 32 / 60 | 1.47 / 100 | 62.7× | yes — p = 0.002 | ≈1.6% (5.4% at the null 95th percentile) |

False-positive arithmetic (permutation null mean / observed count): 70.9 / 2,949 = 2.4% for GSE314817 (6.6% at the null's 95th percentile); 1.47 / 92 = 1.6% for GSE61260 (5.4%). No share is estimated for GSE132040, its observed count does not certify against the 1,000-permutation null (empirical p = 0.104), and the list is used only through its overlap with the anchor dataset (Block B).

**Table S9.** Cell-type localisation in mouse GSE328206 (295,364 nuclei, 40 animals): per-age-rank effects for the inflammatory programme (G1, all eight cell types) and for the interferon arms in hepatocytes and Kupffer cells. Animals contribute to a cell type only with at least 10 nuclei in it.

| **Programme** | **Cell type** | **Animals** | **Effect per rank [95% CI]** | **Nominal p** | **BH q** |
| --- | --- | --- | --- | --- | --- |
| G1 | B cells | 40 | +0.118 [+0.085, +0.151] | ≤ 0.001 | 9.7e-08 |
| G1 | Kupffer | 40 | +0.107 [+0.069, +0.145] | ≤ 0.001 | 3e-06 |
| G1 | T/ILC cells | 40 | +0.108 [+0.073, +0.144] | ≤ 0.001 | 1.2e-06 |
| G1 | cholangiocyte | 37 | +0.080 [+0.036, +0.124] | ≤ 0.001 | 0.00089 |
| G1 | endothelial | 40 | +0.112 [+0.068, +0.157] | ≤ 0.001 | 1.3e-05 |
| G1 | hepatocyte | 40 | +0.125 [+0.048, +0.201] | 0.002 | 0.0022 |
| G1 | mesenchymal | 40 | +0.124 [+0.075, +0.172] | ≤ 0.001 | 1.3e-05 |
| G1 | non-resident myeloid | 40 | +0.129 [+0.086, +0.173] | ≤ 0.001 | 1.5e-06 |
| G6_ALPHA | Kupffer | 40 | +0.015 [-0.065, +0.095] | 0.703 | 0.7 |
| G6_ALPHA | hepatocyte | 40 | +0.202 [+0.104, +0.300] | ≤ 0.001 | 0.00098 |
| G6_GAMMA | Kupffer | 40 | +0.058 [-0.008, +0.123] | 0.082 | 0.082 |
| G6_GAMMA | hepatocyte | 40 | +0.182 [+0.095, +0.269] | ≤ 0.001 | 0.00023 |

Composition (nuclei fraction per animal against age rank):

- B cells: mean fraction 0.030, trend +0.0113 [+0.0052, +0.0174] per rank, p ≤ 0.001, BH q = 0.0011
- Kupffer: mean fraction 0.092, trend +0.0217 [+0.0123, +0.0312] per rank, p ≤ 0.001, BH q = 0.0001
- T/ILC cells: mean fraction 0.040, trend +0.0200 [+0.0118, +0.0282] per rank, p ≤ 0.001, BH q = 6.3e-05
- cholangiocyte: mean fraction 0.008, trend +0.0005 [-0.0027, +0.0036] per rank, p 0.759, BH q = 0.76
- endothelial: mean fraction 0.109, trend +0.0032 [-0.0059, +0.0124] per rank, p 0.483, BH q = 0.55
- hepatocyte: mean fraction 0.612, trend -0.0794 [-0.1058, -0.0529] per rank, p ≤ 0.001, BH q = 3.5e-06
- mesenchymal: mean fraction 0.077, trend +0.0046 [-0.0007, +0.0099] per rank, p 0.088, BH q = 0.12
- non-resident myeloid: mean fraction 0.032, trend +0.0181 [+0.0082, +0.0280] per rank, p ≤ 0.001, BH q = 0.0011

The oxidative-phosphorylation programme (G3) does not localise cleanly to any cell type, and its largest cell-type effect is in hepatocytes (−0.106 [−0.215, +0.003] per rank; nominal p = 0.056, q = 0.287). The human single-nucleus dataset (GSE210077) was not used for programme localisation. Its deposited GEO matrices are unsuitable for per-nucleus work (main-text Section 2.9), and the authors' annotated count matrix, which is suitable, entered only the pre-specified composition test of main-text Section 3.3.

**Table S10.** Carrier-compartment re-judging of the 32 composition verdicts. Carrier = the GSE328206 compartment with the highest mean expression of the gene. Only genes whose verdict changes are marked, and the full per-gene measurements are Tables S14 and S16.

| **Gene** | **Carrier compartment** | **Kupffer verdict** | **Carrier verdict** | **Changed** |
| --- | --- | --- | --- | --- |
| Actn1 | Kupffer | composition | composition | no |
| Asah1 | Kupffer | composition | composition | no |
| Axl | Kupffer | composition | composition | no |
| Btk | B cells | composition | composition | no |
| C1qa | Kupffer | composition | composition | no |
| C1qb | Kupffer | composition | composition | no |
| Clec1b | Kupffer | composition | composition | no |
| Cybb | non-resident myeloid | composition | composition | no |
| Fcer1g | non-resident myeloid | composition | composition | no |
| Hck | Kupffer | composition | composition | no |
| Hmox1 | Kupffer | composition | composition | no |
| Hp | non-resident myeloid | mixed | mixed | no |
| Lyn | B cells | composition | composition | no |
| Msr1 | Kupffer | mixed | mixed | no |
| Nckap1l | Kupffer | composition | composition | no |
| Plek | non-resident myeloid | mixed | composition | yes |
| Prcp | non-resident myeloid | mixed | composition | yes |
| Rhog | non-resident myeloid | composition | mixed | yes |
| Samhd1 | non-resident myeloid | composition | mixed | yes |
| Slamf8 | non-resident myeloid | composition | composition | no |
| Adhfe1 | hepatocyte | intrinsic | mixed | yes |
| Ehd4 | Kupffer | composition | composition | no |
| Bace2 | endothelial | mixed | mixed | no |
| Kcnab2 | T/ILC | mixed | composition | yes |
| Rap2b | Kupffer | composition | composition | no |
| Adap1 | non-resident myeloid | composition | composition | no |
| Pycard | non-resident myeloid | composition | composition | no |
| Elf3 | cholangiocyte | mixed | composition | yes |
| Icam1 | Kupffer | composition | composition | no |
| Mvp | non-resident myeloid | mixed | mixed | no |
| Slc30a1 | Kupffer | indeterminate | indeterminate | no |
| Tnf | non-resident myeloid | mixed | mixed | no |

**Table S11.** The 32 judged genes, the cross-pool intersection (20) and the shape-consistency core (12), grouped by their composition verdict under the carrier rule (mouse arm primary; Sections 2.6 and 3.3; Supplement, Section S11): each gene's within-cell line is taken against its carrier compartment instead of against Kupffer cells by default. The frozen-rule tabulation (21 composition, 9 mixed, 1 cell-intrinsic, 1 indeterminate) is Tables S14 and S16, and seven genes change verdict between the two judgings. Bands are sorted within each verdict band by F attenuation descending. Within-cell slopes are per age-group rank in GSE328206 pseudobulk. 'Within-cell rise located in' records the myeloid case: resident = a rise inside Kupffer cells only; non-resident = a rise inside the annotated non-resident myeloid population only; both; neither. Significance stars are nominal, two-sided (* p < 0.05, ** p < 0.01, *** p < 0.001). Full-precision p values are in Tables S12 (intersection) and S15 (core, with the corroborating human arm). †See the note under the table.

Of the 32 judged genes: 23 composition, 8 mixed, 0 cell-intrinsic, 1 indeterminate.

Of the 20 cross-pool intersection genes: 16 composition, 4 mixed, 0 cell-intrinsic.

Of the 12 shape-consistency core genes: 7 composition, 4 mixed, 0 cell-intrinsic, 1 indeterminate.

The permutation null applies to the verdict ensemble. Each row of this table is a point classification and is not individually certified. Per-gene verdicts are point-estimate classifications. Donor-bootstrap 95% intervals on the attenuation span the 50% boundary for all 32 genes (Sections 2.9 and 3.3), so a gene's band is less certain than the ensemble pattern, whose counts sit far outside the verdict pipeline's permutation null.

The verdict rule (frozen; Section 2.6, carrier-correct form): composition = the within-cell line negative, no direction-aligned rise inside the gene's carrier compartment, and the bulk-adjustment line negative with F attenuation ≥ 50%; cell-intrinsic = both lines positive (a nominally significant direction-aligned within-carrier rise, and attenuation < 50% with the adjusted hinge still nominally significant); mixed = the two lines disagree; indeterminate = the unadjusted hinge not nominally significant, a fit failed, or both lines negative with attenuation < 50%. A rise confined to the non-resident myeloid population enters the case distinction (resident / non-resident / both / neither), never the verdict lines.

| **Gene** | **Set** | **Dir** | **Kupffer slope** | **Non-res. myeloid slope** | **Within-cell rise located in** | **Mouse F unadj → adj** | **Attenuation %** |
| --- | --- | --- | --- | --- | --- | --- | --- |
| **Cell-intrinsic (n = 0)** |  |  |  |  |  |  |  |
| **Composition (n = 23)** |  |  |  |  |  |  |  |
| Clec1b | intersection 20 | up | −0.065*** | +0.002 | neither | 8.49 → 0.13 | 98 |
| Rap2b | core 12 | up | −0.007 | +0.231 | neither | 10.36 → 0.87 | 92 |
| Pycard | core 12 | up | +0.095 | +0.020 | neither | 8.41 → 0.79 | 91 |
| Asah1 | intersection 20 | up | −0.027 | +0.010 | neither | 9.86 → 0.97 | 90 |
| C1qb | intersection 20 | up | −0.072* | +0.426*** | non-resident | 10.64 → 1.05 | 90 |
| Lyn | intersection 20 | up | −0.021 | +0.006 | neither | 10.00 → 1.00 | 90 |
| Adap1 | core 12 | up | −0.008 | +0.039 | neither | 9.73 → 1.04 | 89 |
| Cybb | intersection 20 | up | +0.005 | +0.041 | neither | 11.02 → 1.46 | 87 |
| Hck | intersection 20 | up | −0.011 | +0.063* | non-resident | 10.48 → 1.39 | 87 |
| Prcp | intersection 20 | up | +0.050* | −0.018 | resident | 10.25 → 1.31 | 87 |
| Fcer1g | intersection 20 | up | −0.008 | +0.036 | neither | 11.11 → 1.51 | 86 |
| Hmox1 | intersection 20 | up | +0.022 | +0.312** | non-resident | 10.77 → 1.50 | 86 |
| Kcnab2 | core 12 | up | +0.087** | +0.028 | resident | 10.87 → 1.79 | 84 |
| Ehd4 | core 12 | up | −0.029 | +0.033 | neither | 11.14 → 2.07 | 81 |
| C1qa | intersection 20 | up | −0.100** | +0.364*** | non-resident | 11.89 → 2.55 | 79 |
| Slamf8 | intersection 20 | up | +0.081 | +0.098 | neither | 11.30 → 2.45 | 78 |
| Btk | intersection 20 | up | +0.018 | +0.026 | neither | 12.54 → 2.82 | 77 |
| Nckap1l | intersection 20 | up | +0.028 | +0.020 | neither | 12.47 → 2.98 | 76 |
| Axl | intersection 20 | up | −0.059* | +0.125 | neither | 13.46 → 4.40 | 67 |
| Icam1 | core 12 | up | +0.036 | +0.225 | neither | 7.29 → 2.52 | 66 |
| Actn1 | intersection 20 | up | −0.085*** | +0.152* | non-resident | 15.78 → 6.20 | 61 |
| Elf3 ‡ | core 12 | up | +0.047* | +0.084* | both | 5.87 → 2.47 | 58 |
| Plek | intersection 20 | up | +0.101** | +0.025 | resident | 13.20 → 5.72 | 57 |
| **Mixed (n = 8)** |  |  |  |  |  |  |  |
| Tnf | core 12 | up | +0.307*** | +0.267* | both | 6.79 → 0.05 | 99 |
| Samhd1 | intersection 20 | up | +0.014 | +0.063** | non-resident | 9.25 → 0.56 | 94 |
| Rhog | intersection 20 | up | −0.022 | +0.128* | non-resident | 9.75 → 3.05 | 69 |
| Bace2 | core 12 | up | −0.104 | +0.152* | non-resident | 10.87 → 5.93 | 45 |
| Mvp | core 12 | up | +0.077** | +0.084* | both | 5.14 → 2.99 | 42 |
| Hp | intersection 20 | up | +0.028 | +0.086 | neither | 9.30 → 5.61 | 40 |
| Adhfe1 | core 12 | down | −0.125**† | +0.126 | resident | 15.73 → 12.13 | 23 |
| Msr1 | intersection 20 | up | −0.014 | +0.203*** | non-resident | 17.84 → 16.16 | 9 |
| **Indeterminate (n = 1)** |  |  |  |  |  |  |  |
| Slc30a1 | core 12 | up | +0.047 | +0.197 | neither | 6.06 → 3.34 | 45 |

† ADHFE1 is the table's only declining gene. Its within-Kupffer slope is negative (−0.125 per rank) because the gene falls with age. Under the direction alignment of the pre-specified Kupffer rule, that negative slope counts as a positive within-Kupffer line, and with an F attenuation of 23% that rule returned the only cell-intrinsic verdict. Judged against its carrier compartment, hepatocytes, where it is flat, and against the ambient-signal analysis of main-text Section 2.9, the verdict is mixed, no judged gene is cell-intrinsic, and the row is banded accordingly. Read the slope sign of every other row directly, and that of this row after alignment.

‡ Expression-floor sensitivity (specified after the verdicts were seen): requiring the carrier compartment's mean logCPM ≥ 2 excludes Elf3 alone (1.44; the next lowest judged gene is Tnf at 2.63) and moves it from composition to indeterminate, giving 22 / 8 / 0 / 2. No other verdict changes. The floor is placed where it is because the widest gap in the carrier-logCPM distribution sits at its bottom, 1.19 between Elf3 and Tnf, against 0.96 for the next gap up (Tnf to Slc30a1, 3.59), so the threshold falls inside a gap of the distribution and was not tuned to the gene. Elf3 is also the only judged gene scored on fewer than 40 animals (n = 37), and its carrier-to-Kupffer ratio (19.79×) is computed against a near-zero Kupffer mean (0.073), so that ratio is reported as descriptive only. Table S11 stands as tabulated (23 / 8 / 0 / 1), and the sensitivity is given here in full.

§ Equivalence-testing sensitivity (specified after the verdicts were seen): reformulating the within-carrier line as an equivalence test (TOST, α = 0.05), composition additionally requiring the within-carrier slope's 90% confidence interval to sit inside a stated margin, gives composition counts of 1, 17, 20 and 21 at margins of ±0.05, ±0.10, ±0.15 and ±0.20 logCPM per rank (mixed 6, 7, 7 and 8; indeterminate 25, 8, 5 and 3), against the tabulated 23 / 8 / 0 / 1. The cell-intrinsic count is 0 at every margin (Section 3.3; Table S5). Table S11 is tabulated without this sensitivity, which is reported here in full.

**Table S12.** Confidence-interval criterion for the intersection-20 genes and their set score (GSE328206, Kupffer cells): the 95% interval of the within-Kupffer slope compared with the whole-liver slope in the same animals. A gene is described as flat only where the interval excludes the bulk magnitude and includes zero. Hp is the only gene for which the permitted wording is ‘no detectable within-cell rise’.

| **Gene / set** | **Within-Kupffer slope [95% CI]** | **Whole-liver slope** | **Permitted wording** |
| --- | --- | --- | --- |
| SET20 | −0.042 [−0.137, +0.052] | +0.385 | flat (CI excludes bulk magnitude, includes 0) |
| Actn1 | −0.085 [−0.126, −0.044] | +0.018 | declines within cell type (CI excludes 0 and the bulk magnitude) — within-cell direction is DOWN |
| Asah1 | −0.027 [−0.061, +0.007] | +0.134 | flat (CI excludes bulk magnitude, includes 0) |
| Axl | −0.059 [−0.105, −0.013] | +0.211 | declines within cell type (CI excludes 0 and the bulk magnitude) — within-cell direction is DOWN |
| Btk | +0.018 [−0.012, +0.048] | +0.301 | flat (CI excludes bulk magnitude, includes 0) |
| C1qa | −0.100 [−0.169, −0.031] | +0.178 | declines within cell type (CI excludes 0 and the bulk magnitude) — within-cell direction is DOWN |
| C1qb | −0.072 [−0.139, −0.006] | +0.198 | declines within cell type (CI excludes 0 and the bulk magnitude) — within-cell direction is DOWN |
| Clec1b | −0.065 [−0.101, −0.029] | +0.115 | declines within cell type (CI excludes 0 and the bulk magnitude) — within-cell direction is DOWN |
| Cybb | +0.005 [−0.027, +0.037] | +0.349 | flat (CI excludes bulk magnitude, includes 0) |
| Fcer1g | −0.008 [−0.088, +0.072] | +0.271 | flat (CI excludes bulk magnitude, includes 0) |
| Hck | −0.011 [−0.045, +0.023] | +0.312 | flat (CI excludes bulk magnitude, includes 0) |
| Hmox1 | +0.022 [−0.046, +0.089] | +0.252 | flat (CI excludes bulk magnitude, includes 0) |
| Hp | +0.028 [−0.119, +0.176] | +0.038 | no detectable within-cell rise (bulk magnitude NOT excluded) |
| Lyn | −0.021 [−0.049, +0.007] | +0.111 | flat (CI excludes bulk magnitude, includes 0) |
| Msr1 | −0.014 [−0.052, +0.023] | +0.162 | flat (CI excludes bulk magnitude, includes 0) |
| Nckap1l | +0.028 [−0.009, +0.065] | +0.336 | flat (CI excludes bulk magnitude, includes 0) |
| Plek | +0.101 [+0.036, +0.166] | +0.352 | rises within cell type, significantly below bulk magnitude |
| Prcp | +0.050 [+0.011, +0.089] | +0.152 | rises within cell type, significantly below bulk magnitude |
| Rhog | −0.022 [−0.090, +0.046] | +0.193 | flat (CI excludes bulk magnitude, includes 0) |
| Samhd1 | +0.014 [−0.026, +0.055] | +0.251 | flat (CI excludes bulk magnitude, includes 0) |
| Slamf8 | +0.081 [−0.017, +0.180] | +0.304 | flat (CI excludes bulk magnitude, includes 0) |

**Table S13.** Direct decomposition of each gene's whole-liver change in GSE328206 (40 animals; Sections 2.6 and 3.3). Whole-liver pseudobulk CPM is the sum over compartments of each compartment's UMI share times its within-compartment CPM. Counterfactual pseudobulks holding within-compartment expression, or compartment shares, at the youngest group's means split the change into a composition term, a within-compartment term and an interaction (not shown). Slopes are per age-group rank on the log scale of the score's input. Intervals are from 2,000 age-stratified animal bootstraps. Within share: within-compartment term over the whole-liver slope, shown only where the whole-liver interval excludes zero (—: ratio not interpretable). Three animals excluded: the geriatric animals with 32–46% myeloid nuclei. * within-compartment interval excludes zero. In the intersection-20, 17 of the 18 interpretable genes have an upper within-share limit below 0.5, and Hmox1 is the exception. In the declining arm, 12 genes fall significantly within compartments, and for five oxidative-phosphorylation genes (Cox6c, Cox7c, Ndufc2, Uqcr10, Uqcrh) a rising composition term offsets the within-compartment fall, so their whole-liver change is near zero.

| **Set** | **Gene** | **Whole-liver slope [95% CI]** | **Composition term [95% CI]** | **Within-compartment term [95% CI]** | **Within share [95% CI]** | **Within share, three animals excluded** |
| --- | --- | --- | --- | --- | --- | --- |
| Intersection-20 | Actn1 | +0.087 [-0.115, +0.275] | +0.262 [+0.160, +0.384] | -0.132 [-0.359, +0.075] | — | — |
| Intersection-20 | Asah1 | +0.409 [+0.239, +0.576] | +0.382 [+0.240, +0.539] | +0.090 [-0.020, +0.189] | 0.22 [-0.08, 0.38] | 0.22 [-0.38, 0.46] |
| Intersection-20 | Axl | +0.441 [+0.312, +0.575] | +0.477 [+0.327, +0.629] | +0.023 [-0.047, +0.091] | 0.05 [-0.12, 0.19] | -0.01 [-0.23, 0.16] |
| Intersection-20 | Btk | +0.483 [+0.343, +0.619] | +0.472 [+0.341, +0.599] | +0.040 [-0.004, +0.084] | 0.08 [-0.01, 0.16] | 0.05 [-0.07, 0.15] |
| Intersection-20 | C1qa | +0.316 [+0.127, +0.515] | +0.358 [+0.238, +0.484] | -0.016 [-0.168, +0.137] | -0.05 [-1.25, 0.29] | -0.73 [-5.84, 0.05] |
| Intersection-20 | C1qb | +0.331 [+0.149, +0.520] | +0.337 [+0.224, +0.458] | +0.004 [-0.141, +0.152] | 0.01 [-0.93, 0.32] | -0.54 [-3.89, 0.10] |
| Intersection-20 | Clec1b | +0.261 [+0.060, +0.456] | +0.355 [+0.208, +0.517] | -0.075 [-0.181, +0.036] | -0.29 [-2.40, 0.10] | — |
| Intersection-20 | Cybb | +0.487 [+0.335, +0.643] | +0.405 [+0.287, +0.525] | +0.119 [+0.038, +0.230] * | 0.24 [0.10, 0.38] | 0.08 [-0.00, 0.16] |
| Intersection-20 | Fcer1g | +0.390 [+0.211, +0.572] | +0.379 [+0.267, +0.497] | +0.082 [-0.050, +0.220] | 0.21 [-0.23, 0.41] | -0.05 [-0.90, 0.30] |
| Intersection-20 | Hck | +0.482 [+0.331, +0.623] | +0.426 [+0.295, +0.556] | +0.046 [-0.002, +0.099] | 0.09 [-0.01, 0.17] | 0.05 [-0.05, 0.13] |
| Intersection-20 | Hmox1 | +0.404 [+0.223, +0.577] | +0.275 [+0.179, +0.377] | +0.189 [+0.036, +0.333] * | 0.47 [0.14, 0.63] | 0.40 [-0.21, 0.69] |
| Intersection-20 | Hp | +0.093 [-0.073, +0.264] | -0.003 [-0.045, +0.038] | +0.110 [-0.055, +0.276] | — | — |
| Intersection-20 | Lyn | +0.413 [+0.238, +0.593] | +0.461 [+0.293, +0.637] | -0.072 [-0.162, +0.004] | -0.17 [-0.50, 0.01] | -0.30 [-0.93, 0.06] |
| Intersection-20 | Msr1 | +0.311 [+0.103, +0.524] | +0.305 [+0.182, +0.444] | -0.035 [-0.173, +0.100] | -0.11 [-1.44, 0.21] | -0.80 [-6.79, -0.08] |
| Intersection-20 | Nckap1l | +0.503 [+0.366, +0.650] | +0.461 [+0.339, +0.582] | +0.077 [+0.025, +0.131] * | 0.15 [0.06, 0.22] | 0.12 [0.01, 0.21] |
| Intersection-20 | Plek | +0.517 [+0.380, +0.658] | +0.417 [+0.298, +0.539] | +0.128 [+0.060, +0.207] * | 0.25 [0.14, 0.34] | 0.16 [0.05, 0.27] |
| Intersection-20 | Prcp | +0.443 [+0.278, +0.611] | +0.449 [+0.275, +0.634] | +0.048 [-0.023, +0.122] | 0.11 [-0.08, 0.23] | 0.07 [-0.25, 0.27] |
| Intersection-20 | Rhog | +0.384 [+0.215, +0.556] | +0.333 [+0.221, +0.453] | +0.057 [-0.046, +0.174] | 0.15 [-0.19, 0.34] | 0.04 [-0.86, 0.33] |
| Intersection-20 | Samhd1 | +0.468 [+0.315, +0.628] | +0.407 [+0.286, +0.531] | +0.091 [+0.005, +0.196] * | 0.19 [0.01, 0.35] | 0.12 [-0.12, 0.28] |
| Intersection-20 | Slamf8 | +0.485 [+0.351, +0.622] | +0.404 [+0.252, +0.557] | +0.140 [+0.039, +0.238] * | 0.29 [0.10, 0.42] | 0.27 [-0.01, 0.44] |
| Declining arm | Abat | -0.348 [-0.533, -0.173] | -0.160 [-0.228, -0.097] | -0.188 [-0.383, -0.011] * | 0.54 [0.05, 0.78] | 0.66 [-0.62, 0.85] |
| Declining arm | Adhfe1 | -0.356 [-0.574, -0.155] | -0.290 [-0.412, -0.174] | -0.047 [-0.207, +0.104] | 0.13 [-0.54, 0.41] | 0.02 [-3.83, 0.54] |
| Declining arm | Adipor2 | -0.439 [-0.610, -0.273] | -0.247 [-0.349, -0.153] | -0.210 [-0.336, -0.084] * | 0.48 [0.28, 0.61] | 0.47 [0.05, 0.66] |
| Declining arm | Aifm1 | -0.397 [-0.579, -0.217] | -0.284 [-0.405, -0.177] | -0.109 [-0.233, +0.020] | 0.28 [-0.08, 0.47] | 0.29 [-0.48, 0.54] |
| Declining arm | Ass1 | -0.348 [-0.555, -0.154] | -0.147 [-0.231, -0.075] | -0.149 [-0.312, -0.002] * | 0.43 [0.01, 0.69] | 0.68 [0.16, 0.84] |
| Declining arm | Cox6c | -0.146 [-0.378, +0.074] | +0.110 [+0.066, +0.160] | -0.303 [-0.524, -0.089] * | — | — |
| Declining arm | Cox7c | -0.131 [-0.365, +0.110] | +0.112 [+0.066, +0.163] | -0.261 [-0.474, -0.036] * | — | — |
| Declining arm | Cps1 | -0.396 [-0.583, -0.214] | -0.252 [-0.368, -0.148] | -0.092 [-0.215, +0.037] | 0.23 [-0.15, 0.45] | 0.39 [-0.14, 0.60] |
| Declining arm | Cyc1 | -0.278 [-0.501, -0.047] | +0.013 [-0.019, +0.044] | -0.352 [-0.579, -0.119] * | 1.27 [1.05, 2.16] | 1.15 [0.99, 2.20] |
| Declining arm | Dlst | -0.156 [-0.354, +0.044] | -0.129 [-0.222, -0.060] | -0.121 [-0.351, +0.121] | — | — |
| Declining arm | Foxo3 | -0.259 [-0.489, -0.036] | -0.181 [-0.286, -0.092] | -0.095 [-0.313, +0.117] | 0.37 [-1.63, 0.74] | — |
| Declining arm | Glrx5 | -0.284 [-0.487, -0.065] | -0.031 [-0.080, +0.012] | -0.244 [-0.440, -0.026] * | 0.86 [0.43, 0.98] | 0.88 [0.48, 0.99] |
| Declining arm | Mdh1 | -0.395 [-0.600, -0.176] | -0.082 [-0.154, -0.023] | -0.347 [-0.554, -0.140] * | 0.88 [0.59, 1.16] | 0.88 [0.69, 1.07] |
| Declining arm | Ndufc2 | -0.021 [-0.274, +0.228] | +0.103 [+0.035, +0.178] | -0.177 [-0.402, +0.052] | — | — |
| Declining arm | Ndufs1 | -0.163 [-0.343, +0.018] | -0.173 [-0.247, -0.108] | -0.010 [-0.186, +0.165] | — | — |
| Declining arm | Sdha | -0.138 [-0.330, +0.051] | -0.060 [-0.133, -0.006] | -0.034 [-0.210, +0.139] | — | — |
| Declining arm | Sdhb | -0.230 [-0.462, +0.027] | -0.017 [-0.064, +0.026] | -0.253 [-0.493, -0.002] * | — | — |
| Declining arm | Sdhd | -0.261 [-0.486, -0.025] | -0.042 [-0.111, +0.013] | -0.305 [-0.534, -0.061] * | 1.17 [0.93, 1.89] | 0.95 [0.63, 1.22] |
| Declining arm | Uqcr10 | -0.104 [-0.336, +0.130] | +0.073 [+0.040, +0.107] | -0.194 [-0.408, +0.029] | — | — |
| Declining arm | Uqcrc1 | -0.283 [-0.521, -0.031] | +0.017 [-0.036, +0.065] | -0.322 [-0.540, -0.088] * | 1.14 [0.96, 2.10] | 1.07 [0.93, 1.84] |
| Declining arm | Uqcrc2 | -0.187 [-0.445, +0.056] | -0.058 [-0.106, -0.020] | -0.117 [-0.370, +0.119] | — | — |
| Declining arm | Uqcrh | -0.033 [-0.274, +0.203] | +0.130 [+0.078, +0.184] | -0.239 [-0.439, -0.029] * | — | — |

**Table S14.** The cross-pool intersection (20 genes): within-cell-type slopes in GSE328206 pseudobulk, the three-way myeloid classification, the mouse bulk-adjustment line and the verdicts. Case a, resident (Kupffer) state change; case b, recruited-cell (non-resident myeloid) state change; case c, numeric expansion only. Case b is the pre-specified classification. After correction for ambient RNA (main-text Section 2.9), three of its eight genes remain (C1qa, C1qb and Msr1). Kupffer verdict, line 1 in Kupffer cells; carrier verdict, line 1 in the gene’s carrier compartment, as reported in the main text (Section S5).

| **Gene** | **Kupffer slope (p)** | **Non-res. myeloid slope (p)** | **Case** | **Mouse F unadj → adj** | **Attenuation %** | **Kupffer verdict** | **Carrier verdict** |
| --- | --- | --- | --- | --- | --- | --- | --- |
| Actn1 | −0.085 (0.000155) | +0.152 (0.0367) | b | 15.78 → 6.20 | 61 | composition | composition |
| Asah1 | −0.027 (0.117) | +0.010 (0.565) | c | 9.86 → 0.97 | 90 | composition | composition |
| Axl | −0.059 (0.0131) | +0.125 (0.23) | c | 13.46 → 4.40 | 67 | composition | composition |
| Btk | +0.018 (0.225) | +0.026 (0.439) | c | 12.54 → 2.82 | 77 | composition | composition |
| C1qa | −0.100 (0.00558) | +0.364 (0.000401) | b | 11.89 → 2.55 | 79 | composition | composition |
| C1qb | −0.072 (0.0338) | +0.426 (4.29e-6) | b | 10.64 → 1.05 | 90 | composition | composition |
| Clec1b | −0.065 (0.000745) | +0.002 (0.986) | c | 8.49 → 0.13 | 98 | composition | composition |
| Cybb | +0.005 (0.739) | +0.041 (0.106) | c | 11.02 → 1.46 | 87 | composition | composition |
| Fcer1g | −0.008 (0.84) | +0.036 (0.258) | c | 11.11 → 1.51 | 86 | composition | composition |
| Hck | −0.011 (0.508) | +0.063 (0.0138) | b | 10.48 → 1.39 | 87 | composition | composition |
| Hmox1 | +0.022 (0.519) | +0.312 (0.00497) | b | 10.77 → 1.50 | 86 | composition | composition |
| Hp | +0.028 (0.7) | +0.086 (0.162) | c | 9.30 → 5.61 | 40 | mixed | mixed |
| Lyn | −0.021 (0.136) | +0.006 (0.636) | c | 10.00 → 1.00 | 90 | composition | composition |
| Msr1 | −0.014 (0.438) | +0.203 (0.000258) | b | 17.84 → 16.16 | 9 | mixed | mixed |
| Nckap1l | +0.028 (0.132) | +0.020 (0.401) | c | 12.47 → 2.98 | 76 | composition | composition |
| Plek | +0.101 (0.00327) | +0.025 (0.446) | a | 13.20 → 5.72 | 57 | mixed | composition |
| Prcp | +0.050 (0.0139) | −0.018 (0.495) | a | 10.25 → 1.31 | 87 | mixed | composition |
| Rhog | −0.022 (0.514) | +0.128 (0.0259) | b | 9.75 → 3.05 | 69 | composition | mixed |
| Samhd1 | +0.014 (0.479) | +0.063 (0.00147) | b | 9.25 → 0.56 | 94 | composition | mixed |
| Slamf8 | +0.081 (0.102) | +0.098 (0.412) | c | 11.30 → 2.45 | 78 | composition | composition |

**Table S15.** Set-level scores: hinge fits before and after myeloid adjustment in both bulk datasets. All three scores bend before adjustment in both datasets and remain nominally significant after it, and the absorbed share of the bend statistic is largest for the intersection-20 score, which contains the most myeloid genes. The coefficient-ratio column is on the hinge-coefficient scale used in main-text Section 3.5 (the adjusted post-knot slope increment divided by the unadjusted one). This is a different quantity from the F-scale attenuation shown beside it, and the Section 3.5 ratio applies to the intersection-20 score only.

| **Dataset** | **Set score** | **F unadj (p)** | **Knot unadj** | **F adj (p)** | **Knot adj** | **Attenuation %** | **Coefficient ratio** |
| --- | --- | --- | --- | --- | --- | --- | --- |
| GSE314817 | shape-consistency core 12 | 21.61 (1.04e-5) | 21 | 14.06 (0.000301) | 24 | 35 | 1.076 |
| GSE314817 | intersection 20 | 13.18 (0.000453) | 18 | 4.35 (0.0396) | 21 | 67 | 0.249 |
| GSE314817 | 37-gene ranking set | 18.18 (4.63e-5) | 24 | 13.52 (0.000387) | 24 | 26 | 0.625 |
| GSE61260 | shape-consistency core 12 | 10.74 (0.00136) | 59 | 5.68 (0.0187) | 59 | 47 | 0.736 |
| GSE61260 | intersection 20 | 17.17 (6.21e-5) | 59 | 6.61 (0.0113) | 59 | 62 | 0.263 |
| GSE61260 | 37-gene ranking set | 14.83 (0.000186) | 59 | 4.56 (0.0348) | 54 | 69 | 0.389 |

**Table S16.** The shape-consistency core (12 genes) judged by the same pipeline, direction-aligned (Adhfe1 is the down gene). Human attenuation is shown as corroboration only. Kupffer and carrier verdicts are defined as in Table S14. The intrinsic Kupffer verdict for Adhfe1 becomes mixed under the carrier rule (Section S11).

| **Gene** | **Human** | **Dir** | **Kupffer slope (p)** | **Non-res. myeloid slope (p)** | **Case** | **Mouse F unadj → adj** | **Mouse attenuation %** | **Human attenuation %** | **Kupffer verdict** | **Carrier verdict** |
| --- | --- | --- | --- | --- | --- | --- | --- | --- | --- | --- |
| Adhfe1 | ADHFE1 | down | −0.125 (0.00404) | +0.126 (0.315) | a | 15.73 → 12.13 | 23 | 31 | intrinsic | mixed |
| Ehd4 | EHD4 | up | −0.029 (0.212) | +0.033 (0.357) | c | 11.14 → 2.07 | 81 | 63 | composition | composition |
| Bace2 | BACE2 | up | −0.104 (0.191) | +0.152 (0.0333) | b | 10.87 → 5.93 | 45 | 84 | mixed | mixed |
| Kcnab2 | KCNAB2 | up | +0.087 (0.00354) | +0.028 (0.736) | a | 10.87 → 1.79 | 84 | 68 | mixed | composition |
| Rap2b | RAP2B | up | −0.007 (0.843) | +0.231 (0.061) | c | 10.36 → 0.87 | 92 | 52 | composition | composition |
| Adap1 | ADAP1 | up | −0.008 (0.677) | +0.039 (0.324) | c | 9.73 → 1.04 | 89 | 83 | composition | composition |
| Pycard | PYCARD | up | +0.095 (0.0551) | +0.020 (0.655) | c | 8.41 → 0.79 | 91 | 75 | composition | composition |
| Elf3 | ELF3 | up | +0.047 (0.0152) | +0.084 (0.0371) | a+b | 5.87 → 2.47 | 58 | 43 | mixed | composition |
| Icam1 | ICAM1 | up | +0.036 (0.338) | +0.225 (0.0794) | c | 7.29 → 2.52 | 66 | 73 | composition | composition |
| Mvp | MVP | up | +0.077 (0.00294) | +0.084 (0.0328) | a+b | 5.14 → 2.99 | 42 | 32 | mixed | mixed |
| Slc30a1 | SLC30A1 | up | +0.047 (0.0954) | +0.197 (0.155) | c | 6.06 → 3.34 | 45 | -6 | indeterminate | indeterminate |
| Tnf | TNF | up | +0.307 (1.94e-5) | +0.267 (0.0421) | a+b | 6.79 → 0.05 | 99 | 58 | mixed | mixed |

**Table S17.** Late-segment intervention effects on the frozen scores (treated minus matched controls, in score units). Δ_adj, myeloid-adjusted delta (main-text Section 2.8). The age-gap fraction places the treated old mean between the young-control and old-control means of the stratum and exceeds 1 where the treated mean falls below the young controls. In GSE131754, arms were begun at 12 months and sampled at 20 months (the GEO age field in this series is the age at treatment start). In GSE48333, rapamycin was given from 4 months and the liver sampled at 25 months. This series has no young control group, so no gap fraction is defined.

| **Dataset** | **Arm** | **Sex** | **n (treated / control)** | **Δ intersection-20** | **Δ core-12** | **Δ bend-37** | **Δ myeloid** | **Δ_adj (intersection-20)** | **Age gap closed (intersection-20)** |
| --- | --- | --- | --- | --- | --- | --- | --- | --- | --- |
| GSE131754 | CR | Female | 3 / 3 | −0.89 | −0.53 | −0.96 | −0.75 | −0.20 | 0.72 |
| GSE131754 | CR | Male | 3 / 3 | −0.96 | −0.56 | −0.81 | −0.96 | −0.15 | 1.13 |
| GSE131754 | Acarbose | Female | 3 / 3 | −0.85 | −0.45 | −0.85 | −0.27 | −0.60 | 0.69 |
| GSE131754 | Acarbose | Male | 3 / 3 | −0.44 | −0.03 | −0.26 | −0.10 | −0.35 | 0.51 |
| GSE131754 | Rapamycin | Female | 3 / 3 | −0.43 | −0.67 | −0.44 | −0.39 | −0.07 | 0.35 |
| GSE131754 | Rapamycin | Male | 3 / 3 | −0.31 | +0.35 | −0.12 | +0.04 | −0.34 | 0.36 |
| GSE48333 | Rapamycin | Female | 21 / 16 | −0.16 | −0.55 | −0.15 | −0.54 | +0.29 | — |
| GSE48333 | Rapamycin | Male | 13 / 19 | +0.20 | −0.01 | +0.12 | +0.14 | +0.08 | — |

**Table S18.** GSE292884, females: per-compound deltas on the intersection-20 score against pooled old controls of the same sex (n = 24), with the ITP lifespan class fixed before scoring. All arms were sampled at 22–23 months, and compound arms have n = 3 (canagliflozin, n = 7). Rows are ordered by delta.

| **Compound** | **ITP class** | **Δ intersection-20** | **d** | **95% CI** | **Nominal p** | **Δ myeloid** | **Δ adjusted** |
| --- | --- | --- | --- | --- | --- | --- | --- |
| Candesartan Cilexetil | neutral | −1.12 | −1.24 | [-3.17, +0.93] | 0.1642 | −1.26 | +0.08 |
| Middle-start Rapamycin+Acarbose | extending | −1.07 | −1.19 | [-2.38, +0.23] | 0.07954 | −1.01 | −0.11 |
| Rapamycin+Acarbose | extending | −0.86 | −0.95 | [-1.35, −0.37] | 0.002029 | −0.96 | +0.05 |
| Late-start Rapamycin | extending | −0.84 | −0.93 | [-2.05, +0.38] | 0.1195 | −1.23 | +0.33 |
| Leucine | neutral | −0.58 | −0.65 | [-1.24, +0.08] | 0.07452 | −0.50 | −0.10 |
| Canagliflozin | neutral | −0.46 | −0.52 | [-0.93, −0.00] | 0.04907 | −0.33 | −0.15 |
| Nicotinamide Riboside | neutral | −0.42 | −0.47 | [-1.08, +0.24] | 0.1721 | −0.23 | −0.20 |
| MIF098 | neutral | −0.33 | −0.36 | [-5.79, +5.13] | 0.8255 | −0.63 | +0.26 |
| Captopril | extending | −0.33 | −0.36 | [-1.55, +0.90] | 0.4713 | +0.03 | −0.36 |
| MitoQ | neutral | −0.31 | −0.35 | [-1.28, +0.65] | 0.4136 | −0.54 | +0.20 |
| PB125 | neutral | −0.28 | −0.31 | [-0.71, +0.14] | 0.1814 | −0.43 | +0.13 |
| Sulindac | neutral | −0.27 | −0.30 | [-1.31, +0.77] | 0.4999 | −0.30 | +0.01 |
| 1,3-butanediol | neutral | −0.16 | −0.17 | [-1.85, +1.54] | 0.7767 | −0.14 | −0.03 |
| Geranylgeranyl acetone | neutral | −0.06 | −0.07 | [-0.71, +0.59] | 0.8226 | −0.13 | +0.06 |
| Syringaresinol | neutral | +0.08 | +0.09 | [-1.16, +1.33] | 0.8482 | +0.16 | −0.07 |
| bGPA | neutral | +0.12 | +0.14 | [-4.51, +4.75] | 0.9225 | +0.22 | −0.08 |
| Minocycline | detrimental | +0.17 | +0.18 | [-2.25, +2.58] | 0.8192 | +0.01 | +0.16 |
| 17-DMAG | neutral | +0.20 | +0.23 | [-1.75, +2.16] | 0.741 | +0.39 | −0.17 |

**Table S19.** Raw and myeloid-adjusted deltas for the three named contrasts (females). Absorption = 100 × (1 − Δ_adj/Δ). The fall in candesartan is fully absorbed on all three scores. The fall in captopril remains in full, because its myeloid delta moves in the opposite direction, and the fall in acarbose (GSE131754) remains in part.

| **Contrast** | **Score** | **Δ** | **Δ myeloid** | **Δ adjusted** | **Absorption (%)** |
| --- | --- | --- | --- | --- | --- |
| Candesartan Cilexetil (GSE292884, Female) | intersection-20 | −1.12 | −1.26 | +0.08 | 107.3 |
| Candesartan Cilexetil (GSE292884, Female) | core-12 | −0.71 | −1.26 | +0.20 | 128.3 |
| Candesartan Cilexetil (GSE292884, Female) | bend-37 | −0.96 | −1.26 | +0.15 | 116.1 |
| Captopril (GSE292884, Female) | intersection-20 | −0.33 | +0.03 | −0.36 | −9.3 |
| Captopril (GSE292884, Female) | core-12 | −0.30 | +0.03 | −0.32 | −7.7 |
| Captopril (GSE292884, Female) | bend-37 | −0.27 | +0.03 | −0.30 | −10.3 |
| Acarbose (GSE131754, Female) | intersection-20 | −0.85 | −0.27 | −0.60 | 29.4 |
| Acarbose (GSE131754, Female) | core-12 | −0.45 | −0.27 | −0.24 | 46.8 |
| Acarbose (GSE131754, Female) | bend-37 | −0.85 | −0.27 | −0.62 | 27.8 |

**Table S20.** Per-sex hinge fits of the four scores in the discovery dataset GSE314817 (n = 101; 50 females and 51 males), with 1,000 age permutations within sex. Bend direction and knot placement agree between the sexes, but bend strength does not. Every male bend is supported by permutation, every female bend is nominal only, and the female myeloid bend is not supported.

| **Sex** | **Score** | **n** | **F** | **Knot (months)** | **Segment slopes** | **Hinge p** | **Permutation p** |
| --- | --- | --- | --- | --- | --- | --- | --- |
| Female | intersection-20 | 50 | 4.28 | 18 | +0.01 → +0.09 | 0.04412 | 0.1349 |
| Female | core-12 | 50 | 5.67 | 21 | +0.02 → +0.13 | 0.02137 | 0.06593 |
| Female | bend-37 | 50 | 5.30 | 24 | +0.03 → +0.22 | 0.02582 | 0.07493 |
| Female | myeloid | 50 | 2.16 | 18 | −0.00 → +0.07 | 0.1486 | 0.3566 |
| Male | intersection-20 | 51 | 11.36 | 21 | +0.03 → +0.29 | 0.001488 | 0.005994 |
| Male | core-12 | 51 | 17.03 | 18 | −0.01 → +0.19 | 0.00015 | 0.001998 |
| Male | bend-37 | 51 | 15.53 | 21 | +0.00 → +0.26 | 0.00026 | 0.001998 |
| Male | myeloid | 51 | 11.17 | 21 | +0.01 → +0.25 | 0.001618 | 0.003996 |

**Table S21.** Direction-aware overlap of the candidate sets with the published liver lists of the 2026 study (Supplementary Table 2 of Tyshkovskiy et al. [4]; universe, 13,421 genes). Lists were split at adjusted p < 0.05 by slope sign: lifespan-up, 397 genes; lifespan-down, 398; age-up, 601; age-down, 671. The strict common signature of the 2019 study (seven up- and five down-regulated genes; its Table S26A) is too small for a set-overlap test. Compared gene by gene, none of its 12 genes falls in any of our candidate sets, so the formal overlap was computed against the 2026 lists. The table shows the full family of 20 direction-aware tests (5 candidate sets × 2 directions × 2 list families). The age-down overlap reported in main-text Section 3.4 remains significant after Bonferroni correction across this family.

| **List** | **Our set** | **Their direction** | **Overlap** | **Our genes in universe** | **Expected** | **Fold** | **Hypergeometric p** | **Overlapping genes** |
| --- | --- | --- | --- | --- | --- | --- | --- | --- |
| ITP maximum lifespan (2026, sheet F) | intersection-20 | up | 0 | 20 | 0.59 | 0.00 | 1 | — |
| ITP maximum lifespan (2026, sheet F) | intersection-20 | down | 1 | 20 | 0.59 | 1.69 | 0.4526 | Actn1 |
| ITP maximum lifespan (2026, sheet F) | core-12 | up | 0 | 11 | 0.33 | 0.00 | 1 | — |
| ITP maximum lifespan (2026, sheet F) | core-12 | down | 0 | 11 | 0.33 | 0.00 | 1 | — |
| ITP maximum lifespan (2026, sheet F) | bend-37 | up | 0 | 36 | 1.06 | 0.00 | 1 | — |
| ITP maximum lifespan (2026, sheet F) | bend-37 | down | 2 | 36 | 1.07 | 1.87 | 0.2895 | Actn1;Hpse |
| ITP maximum lifespan (2026, sheet F) | down arm (22 genes) | up | 0 | 22 | 0.65 | 0.00 | 1 | — |
| ITP maximum lifespan (2026, sheet F) | down arm (22 genes) | down | 0 | 22 | 0.65 | 0.00 | 1 | — |
| ITP maximum lifespan (2026, sheet F) | G3 programme | up | 7 | 196 | 5.80 | 1.21 | 0.3605 | Cox15;Cycs;Gpx4;Hccs;Ndufb6;Phyh;Retsat |
| ITP maximum lifespan (2026, sheet F) | G3 programme | down | 0 | 196 | 5.81 | 0.00 | 1 | — |
| ITP chronological age (2026, sheet A) | intersection-20 | up | 1 | 20 | 0.90 | 1.12 | 0.6003 | Slamf8 |
| ITP chronological age (2026, sheet A) | intersection-20 | down | 0 | 20 | 1.00 | 0.00 | 1 | — |
| ITP chronological age (2026, sheet A) | core-12 | up | 1 | 11 | 0.49 | 2.03 | 0.396 | Rap2b |
| ITP chronological age (2026, sheet A) | core-12 | down | 0 | 11 | 0.55 | 0.00 | 1 | — |
| ITP chronological age (2026, sheet A) | bend-37 | up | 2 | 36 | 1.61 | 1.24 | 0.4837 | Ifi27;Slamf8 |
| ITP chronological age (2026, sheet A) | bend-37 | down | 0 | 36 | 1.80 | 0.00 | 1 | — |
| ITP chronological age (2026, sheet A) | down arm (22 genes) | up | 0 | 22 | 0.99 | 0.00 | 1 | — |
| ITP chronological age (2026, sheet A) | down arm (22 genes) | down | 7 | 22 | 1.10 | 6.36 | 6.7e-5 | Cyc1;Dlst;Foxo3;Ndufs1;Uqcr10;Uqcrc1;Uqcrc2 |
| ITP chronological age (2026, sheet A) | G3 programme | up | 2 | 196 | 8.78 | 0.23 | 0.9988 | Dlat;Slc25a4 |
| ITP chronological age (2026, sheet A) | G3 programme | down | 41 | 196 | 9.80 | 4.18 | 2.9e-15 | Acaa2;Acadsb;Acadvl;Afg3l2;Atp5f1a;Atp5f1b;Atp5me;Bckdha;Cox10;Cox5a;Cox7a2;Cyc1;Dlst;Etfb;Fdx1;Fh1;Grpel1;Hsd17b10;Hspa9;Immt;Lrpprc;Mrpl35;Mrps15;Mrps30;Ndufa1;Ndufb3;Ndufs1;Ndufs2;Ndufv1;Pdhb;Por;Sucla2;Suclg1;Supv3l1;Timm10;Timm17a;Timm50;Timm9;Uqcr10;Uqcrc1;Uqcrc2 |

**Table S22.** The continuous-metrics master table: every gene of the mouse pool (S22a, 159 genes) and the human pool (S22b, 110 genes), with continuous axis values and, for the 32 genes judged by the composition test, the composition verdict under the pre-specified Kupffer rule and the myeloid case (Section S5; the carrier-rule verdicts the main text reports are in Tables S11, S14 and S16). 'Not judged' means no per-gene composition test was run for that gene. The full machine-readable table, with all further per-axis fields (knots, segment slopes, steepening ratios, proteome annotations), is the saved master file.

**Table S22a.** Mouse pool (159 genes).

| **Mouse gene** | **Human** | **Tier** | **Dir** | **Support score** | **E perm p** | **E F** | **F hinge p (GSE132040)** | **G stability** | **Composition verdict** | **Myeloid case** |
| --- | --- | --- | --- | --- | --- | --- | --- | --- | --- | --- |
| Actn1 | ACTN1 | C | up | 5 | 0.000999 | 15.78 | 0.00401 | 1.00 | composition | b |
| Ndufs1 | NDUFS1 | C | down | 5 | 0.002 | 11.70 | 0.0493 | 0.94 | not judged | — |
| Nckap1l | NCKAP1L | C | up | 5 | 0.003 | 12.47 | 0.0209 | 0.98 | composition | c |
| Adar | ADAR | C | up | 5 | 0.00599 | 8.99 | 0.00906 | 0.95 | not judged | — |
| Nup93 | NUP93 | C | up | 5 | 0.00599 | 10.13 | 0.015 | 0.94 | not judged | — |
| Agfg1 | AGFG1 | C | up | 5 | 0.00799 | 8.08 | 0.0255 | 0.91 | not judged | — |
| Nid1 | NID1 | C | up | 5 | 0.00999 | 10.29 | 0.017 | 0.93 | not judged | — |
| Pkn1 | PKN1 | C | up | 5 | 0.018 | 8.77 | 0.0125 | 0.89 | not judged | — |
| Clic4 | CLIC4 | C | up | 5 | 0.000999 | 14.11 | 0.0491 | 0.98 | not judged | — |
| Coro1c | CORO1C | C | up | 5 | 0.000999 | 17.42 | 0.0333 | 0.99 | not judged | — |
| Stat2 | STAT2 | C | up | 5 | 0.002 | 11.40 | 0.0496 | 0.95 | not judged | — |
| Tpd52 | TPD52 | C | up | 5 | 0.002 | 12.67 | 0.0165 | 0.96 | not judged | — |
| Actr3 | ACTR3 | C | up | 5 | 0.003 | 10.35 | 0.0459 | 0.96 | not judged | — |
| Dpysl3 | DPYSL3 | C | up | 5 | 0.004 | 12.26 | 0.0208 | 0.97 | not judged | — |
| Oxct1 | OXCT1 | C | up | 5 | 0.004 | 10.39 | 0.0377 | 0.94 | not judged | — |
| Cybb | CYBB | C | up | 5 | 0.00599 | 11.02 | 0.0356 | 0.97 | composition | c |
| Lyn | LYN | C | up | 5 | 0.00599 | 10.00 | 0.0282 | 0.95 | composition | c |
| Pld4 | PLD4 | C | up | 5 | 0.00599 | 10.04 | 0.0203 | 0.94 | not judged | — |
| Rap1b | RAP1B | C | up | 5 | 0.00599 | 9.42 | 0.0456 | 0.94 | not judged | — |
| Trim28 | TRIM28 | C | up | 5 | 0.00799 | 10.91 | 0.05 | 0.90 | not judged | — |
| Gusb | GUSB | C | up | 5 | 0.00899 | 10.55 | 0.0177 | 0.97 | not judged | — |
| Arhgef2 | ARHGEF2 | C | up | 5 | 0.00999 | 9.47 | 0.037 | 0.91 | not judged | — |
| Samhd1 | SAMHD1 | C | up | 5 | 0.011 | 9.25 | 0.0119 | 0.91 | composition | b |
| Pbrm1 | PBRM1 | C | up | 5 | 0.014 | 8.82 | 0.0316 | 0.92 | not judged | — |
| Prmt1 | PRMT1 | C | up | 5 | 0.014 | 8.55 | 0.0107 | 0.90 | not judged | — |
| Isg15 | ISG15 | C | up | 5 | 0.016 | 8.20 | 0.00216 | 0.92 | not judged | — |
| Mthfd1l | MTHFD1L | B | up | 5 | 0.016 | 7.58 | 0.00701 | 0.90 | not judged | — |
| Plcg2 | PLCG2 | C | up | 5 | 0.016 | 8.05 | 0.0091 | 0.88 | not judged | — |
| Pfkp | PFKP | B | up | 5 | 0.019 | 7.48 | 0.0394 | 0.88 | not judged | — |
| Aifm1 | AIFM1 | C | down | 5 | 0.000999 | 12.52 | 0.0406 | 0.97 | not judged | — |
| Cyc1 | CYC1 | C | down | 5 | 0.000999 | 21.29 | 0.0485 | 0.99 | not judged | — |
| Ifit2 | IFIT2 | C | up | 5 | 0.000999 | 17.42 | 0.000448 | 0.99 | not judged | — |
| Lamc1 | LAMC1 | C | up | 5 | 0.000999 | 11.97 | 0.0198 | 0.98 | not judged | — |
| Msr1 | MSR1 | C | up | 5 | 0.000999 | 17.84 | 0.0214 | 1.00 | mixed | b |
| Nck2 | NCK2 | C | up | 5 | 0.000999 | 14.00 | 0.0102 | 0.99 | not judged | — |
| Rilpl1 | RILPL1 | C | up | 5 | 0.000999 | 19.74 | 0.0169 | 0.99 | not judged | — |
| Slamf8 | SLAMF8 | B | up | 5 | 0.000999 | 11.30 | 0.0449 | 0.96 | composition | c |
| Uqcrc1 | UQCRC1 | C | down | 5 | 0.000999 | 22.90 | 0.0488 | 0.99 | not judged | — |
| Vcam1 | VCAM1 | C | up | 5 | 0.000999 | 16.99 | 0.0216 | 0.99 | not judged | — |
| Ankrd27 | ANKRD27 | C | up | 5 | 0.002 | 12.90 | 0.038 | 0.95 | not judged | — |
| Dnmt1 | DNMT1 | C | up | 5 | 0.002 | 11.53 | 0.0121 | 0.94 | not judged | — |
| Itga2b | ITGA2B | C | up | 5 | 0.002 | 13.37 | 0.00276 | 0.97 | not judged | — |
| Ndufc2 | NDUFC2 | C | down | 5 | 0.002 | 14.70 | 0.0299 | 0.99 | not judged | — |
| Plod3 | PLOD3 | C | up | 5 | 0.002 | 10.48 | 0.0231 | 0.93 | not judged | — |
| Ptgs1 | PTGS1 | C | up | 5 | 0.003 | 10.84 | 0.00982 | 0.95 | not judged | — |
| Myo9b | MYO9B | C | up | 5 | 0.004 | 11.96 | 0.0317 | 0.97 | not judged | — |
| Sirpa | SIRPA | C | up | 5 | 0.004 | 11.24 | 0.0254 | 0.96 | not judged | — |
| Sparc | SPARC | C | up | 5 | 0.004 | 9.75 | 0.00126 | 0.93 | not judged | — |
| Ly9 | LY9 | B | up | 6 | 0.005 | 11.45 | 0.0388 | 0.95 | not judged | — |
| Sec24b | SEC24B | C | up | 5 | 0.00599 | 8.76 | 0.0374 | 0.92 | not judged | — |
| Vasp | VASP | C | up | 5 | 0.00599 | 9.33 | 0.00487 | 0.92 | not judged | — |
| Abr | ABR | B | up | 6 | 0.00799 | 9.96 | 0.0403 | 0.94 | not judged | — |
| Hck | HCK | C | up | 5 | 0.00799 | 10.48 | 0.0328 | 0.96 | composition | b |
| Plvap | PLVAP | C | up | 5 | 0.00799 | 9.43 | 0.0158 | 0.91 | not judged | — |
| Plxna1 | PLXNA1 | C | up | 5 | 0.00799 | 8.63 | 0.0187 | 0.88 | not judged | — |
| Eif2ak2 | EIF2AK2 | C | up | 5 | 0.00999 | 8.98 | 0.00273 | 0.92 | not judged | — |
| Fgr | FGR | C | up | 5 | 0.00999 | 9.17 | 0.0267 | 0.94 | not judged | — |
| Tlr1 | TLR1 | B | up | 5 | 0.013 | 8.65 | 0.0355 | 0.90 | not judged | — |
| Cdh5 | CDH5 | C | up | 5 | 0.015 | 8.07 | 0.0333 | 0.88 | not judged | — |
| Casp1 | CASP1 | C | up | 5 | 0.016 | 8.65 | 0.0329 | 0.90 | not judged | — |
| Ezr | EZR | C | up | 5 | 0.002 | 10.62 | 0.0604 | 0.95 | not judged | — |
| Gnb1 | GNB1 | C | up | 5 | 0.003 | 11.40 | 0.109 | 0.95 | not judged | — |
| Marcks | MARCKS | C | up | 5 | 0.004 | 13.60 | 0.288 | 0.98 | not judged | — |
| Bax | BAX | C | up | 5 | 0.005 | 12.15 | 0.0546 | 0.98 | not judged | — |
| Sdhd | SDHD | C | down | 5 | 0.00599 | 9.31 | 0.0651 | 0.82 | not judged | — |
| Tgfbi | TGFBI | C | up | 5 | 0.00599 | 11.57 | 0.0703 | 0.96 | not judged | — |
| Picalm | PICALM | C | up | 5 | 0.012 | 8.56 | 0.154 | 0.94 | not judged | — |
| Crip2 | CRIP2 | C | up | 5 | 0.013 | 8.72 | 0.163 | 0.94 | not judged | — |
| Cox6c | COX6C | C | down | 5 | 0.015 | 8.83 | 0.211 | 0.90 | not judged | — |
| Anp32b | ANP32B | C | up | 5 | 0.002 | 10.87 | 0.0599 | 0.96 | not judged | — |
| Hmox1 | HMOX1 | C | up | 5 | 0.002 | 10.77 | 0.166 | 0.96 | composition | b |
| Plek | PLEK | C | up | 5 | 0.002 | 13.20 | 0.153 | 0.98 | mixed | a |
| Btk | BTK | C | up | 5 | 0.003 | 12.54 | 0.109 | 0.98 | composition | c |
| Cd38 | CD38 | C | up | 5 | 0.003 | 12.50 | 0.0544 | 0.98 | not judged | — |
| Iqgap1 | IQGAP1 | C | up | 5 | 0.003 | 12.11 | 0.107 | 0.98 | not judged | — |
| C1qa | C1QA | C | up | 5 | 0.004 | 11.89 | 0.0683 | 0.97 | composition | b |
| Fabp7 | FABP7 | C | up | 5 | 0.004 | 13.81 | 0.111 | 1.00 | not judged | — |
| Fnbp1 | FNBP1 | C | up | 5 | 0.004 | 11.60 | 0.0753 | 0.96 | not judged | — |
| Lgals3 | LGALS3 | C | up | 5 | 0.004 | 11.63 | 0.0501 | 0.97 | not judged | — |
| Basp1 | BASP1 | C | up | 5 | 0.005 | 10.14 | 0.385 | 0.94 | not judged | — |
| Dusp3 | DUSP3 | C | up | 5 | 0.005 | 10.86 | 0.0767 | 0.96 | not judged | — |
| Hexa | HEXA | C | up | 5 | 0.005 | 11.51 | 0.0798 | 0.99 | not judged | — |
| Mcm2 | MCM2 | C | up | 5 | 0.005 | 9.88 | 0.179 | 0.94 | not judged | — |
| Msn | MSN | C | up | 5 | 0.005 | 9.28 | 0.0613 | 0.94 | not judged | — |
| Rhog | RHOG | C | up | 5 | 0.005 | 9.75 | 0.0577 | 0.94 | composition | b |
| Tmod3 | TMOD3 | C | up | 5 | 0.005 | 10.72 | 0.123 | 0.94 | not judged | — |
| Cfi | CFI | C | up | 5 | 0.00599 | 12.17 | 0.0698 | 0.98 | not judged | — |
| C1qb | C1QB | C | up | 5 | 0.00699 | 10.64 | 0.102 | 0.95 | composition | b |
| Hp | HP | C | up | 5 | 0.00699 | 9.30 | 0.0509 | 0.88 | mixed | c |
| Rab18 | RAB18 | C | up | 5 | 0.00699 | 10.69 | 0.0523 | 0.95 | not judged | — |
| Tgm2 | TGM2 | C | up | 5 | 0.00799 | 9.63 | 0.0872 | 0.98 | not judged | — |
| Ptprc | PTPRC | C | up | 5 | 0.00899 | 8.72 | 0.115 | 0.88 | not judged | — |
| Cnot2 | CNOT2 | C | up | 5 | 0.00999 | 8.93 | 0.061 | 0.82 | not judged | — |
| Gna13 | GNA13 | C | up | 5 | 0.00999 | 8.69 | 0.0841 | 0.93 | not judged | — |
| Plcl2 | PLCL2 | C | up | 5 | 0.00999 | 9.48 | 0.0815 | 0.92 | not judged | — |
| Pter | PTER | C | up | 5 | 0.00999 | 9.16 | 0.16 | 0.88 | not judged | — |
| Ufm1 | UFM1 | C | up | 5 | 0.00999 | 8.49 | 0.153 | 0.86 | not judged | — |
| Glg1 | GLG1 | C | up | 5 | 0.011 | 8.57 | 0.0534 | 0.92 | not judged | — |
| Asah1 | ASAH1 | C | up | 5 | 0.012 | 9.86 | 0.0723 | 0.93 | composition | c |
| Npm1 | NPM1 | C | up | 5 | 0.012 | 8.81 | 0.115 | 0.85 | not judged | — |
| Phgdh | PHGDH | C | up | 5 | 0.012 | 9.02 | 0.0531 | 0.84 | not judged | — |
| Strap | STRAP | C | up | 5 | 0.012 | 9.30 | 0.0761 | 0.85 | not judged | — |
| Stxbp3 | STXBP3 | C | up | 5 | 0.012 | 8.64 | 0.0515 | 0.85 | not judged | — |
| Chtop | CHTOP | C | up | 5 | 0.013 | 8.41 | 0.106 | 0.85 | not judged | — |
| Flot1 | FLOT1 | C | up | 5 | 0.013 | 8.26 | 0.0274 | 0.79 | not judged | — |
| Cyfip2 | CYFIP2 | C | up | 5 | 0.016 | 8.24 | 0.0511 | 0.88 | not judged | — |
| Dock10 | DOCK10 | C | up | 5 | 0.017 | 8.06 | 0.0519 | 0.88 | not judged | — |
| Atp1b2 | ATP1B2 | C | up | 5 | 0.019 | 8.31 | 0.0555 | 0.94 | not judged | — |
| Adam10 | ADAM10 | C | up | 5 | 0.000999 | 14.64 | 0.275 | 1.00 | not judged | — |
| Llgl1 | LLGL1 | C | up | 5 | 0.000999 | 13.42 | 0.109 | 0.98 | not judged | — |
| Mdh1 | MDH1 | C | down | 5 | 0.000999 | 16.75 | 0.0726 | 0.98 | not judged | — |
| Sdha | SDHA | C | down | 5 | 0.000999 | 15.64 | 0.087 | 0.99 | not judged | — |
| Abat | ABAT | C | down | 5 | 0.002 | 12.15 | 0.101 | 0.98 | not judged | — |
| Ass1 | ASS1 | C | down | 5 | 0.002 | 17.25 | 0.114 | 0.96 | not judged | — |
| Axl | AXL | C | up | 5 | 0.002 | 13.46 | 0.0556 | 0.98 | composition | c |
| Foxo3 | FOXO3 | C | down | 5 | 0.002 | 13.83 | 0.236 | 0.98 | not judged | — |
| Il6st | IL6ST | C | up | 5 | 0.002 | 12.85 | 0.169 | 0.97 | not judged | — |
| Rasa1 | RASA1 | C | up | 5 | 0.002 | 13.19 | 0.121 | 0.97 | not judged | — |
| Uqcrc2 | UQCRC2 | C | down | 5 | 0.002 | 11.44 | 0.0863 | 0.97 | not judged | — |
| Ppp1r9b | PPP1R9B | C | up | 5 | 0.003 | 11.13 | 0.117 | 0.95 | not judged | — |
| Prex2 | PREX2 | C | up | 5 | 0.003 | 13.10 | 0.252 | 0.97 | not judged | — |
| Sdhb | SDHB | C | down | 5 | 0.003 | 17.12 | 0.0781 | 0.99 | not judged | — |
| Soat1 | SOAT1 | C | up | 5 | 0.003 | 12.27 | 0.115 | 0.97 | not judged | — |
| Fcer1g | FCER1G | C | up | 5 | 0.004 | 11.11 | 0.153 | 0.97 | composition | c |
| Fndc3b | FNDC3B | C | up | 5 | 0.004 | 9.95 | 0.129 | 0.95 | not judged | — |
| Jak1 | JAK1 | C | up | 5 | 0.004 | 9.43 | 0.0569 | 0.97 | not judged | — |
| Rock1 | ROCK1 | C | up | 5 | 0.004 | 10.56 | 0.237 | 0.95 | not judged | — |
| Vav1 | VAV1 | C | up | 5 | 0.004 | 10.69 | 0.13 | 0.96 | not judged | — |
| Dlst | DLST | C | down | 5 | 0.005 | 12.22 | 0.0597 | 0.95 | not judged | — |
| Dock11 | DOCK11 | C | up | 5 | 0.005 | 10.99 | 0.0778 | 0.97 | not judged | — |
| Fgl2 | FGL2 | C | up | 5 | 0.005 | 9.58 | 0.0797 | 0.91 | not judged | — |
| Glrx5 | GLRX5 | C | down | 5 | 0.005 | 9.81 | 0.0669 | 0.94 | not judged | — |
| Rassf2 | RASSF2 | C | up | 5 | 0.005 | 9.46 | 0.496 | 0.94 | not judged | — |
| Rcn1 | RCN1 | C | up | 5 | 0.005 | 9.44 | 0.0728 | 0.91 | not judged | — |
| Ripk3 | RIPK3 | C | up | 5 | 0.005 | 9.90 | 0.0533 | 0.95 | not judged | — |
| Abcc1 | ABCC1 | C | up | 5 | 0.00599 | 10.53 | 0.236 | 0.97 | not judged | — |
| Cbl | CBL | C | up | 5 | 0.00599 | 10.26 | 0.0564 | 0.94 | not judged | — |
| Filip1l | FILIP1L | C | up | 5 | 0.00599 | 9.62 | 0.103 | 0.94 | not judged | — |
| Rnasel | RNASEL | C | up | 5 | 0.00599 | 11.24 | 0.0716 | 0.96 | not judged | — |
| Sp110 | SP110 | C | up | 5 | 0.00599 | 9.79 | 0.17 | 0.93 | not judged | — |
| Prcp | PRCP | C | up | 5 | 0.00699 | 10.25 | 0.174 | 0.95 | mixed | a |
| Abcc9 | ABCC9 | C | up | 5 | 0.00799 | 10.60 | 0.473 | 0.93 | not judged | — |
| Ap1s2 | AP1S2 | C | up | 5 | 0.00899 | 8.82 | 0.202 | 0.92 | not judged | — |
| Arhgap4 | ARHGAP4 | C | up | 5 | 0.00999 | 9.10 | 0.116 | 0.94 | not judged | — |
| Itga9 | ITGA9 | C | up | 5 | 0.00999 | 9.78 | 0.0987 | 0.94 | not judged | — |
| Map3k3 | MAP3K3 | C | up | 5 | 0.00999 | 8.51 | 0.0634 | 0.88 | not judged | — |
| Mbd2 | MBD2 | C | up | 5 | 0.00999 | 9.50 | 0.0918 | 0.89 | not judged | — |
| Uhrf2 | UHRF2 | C | up | 5 | 0.00999 | 9.29 | 0.109 | 0.83 | not judged | — |
| Stk4 | STK4 | C | up | 5 | 0.011 | 8.99 | 0.0657 | 0.91 | not judged | — |
| Uqcrh | UQCRH | C | down | 5 | 0.011 | 10.06 | 0.251 | 0.92 | not judged | — |
| Cox7c | COX7C | C | down | 5 | 0.012 | 8.68 | 0.376 | 0.93 | not judged | — |
| Syk | SYK | C | up | 5 | 0.013 | 9.00 | 0.188 | 0.92 | not judged | — |
| Gp1ba | GP1BA | C | up | 5 | 0.015 | 8.35 | 0.331 | 0.90 | not judged | — |
| Tubb1 | TUBB1 | C | up | 5 | 0.015 | 8.77 | 0.129 | 0.89 | not judged | — |
| Clec1b | CLEC1B | C | up | 5 | 0.016 | 8.49 | 0.127 | 0.91 | composition | c |
| Pla2g4a | PLA2G4A | C | up | 5 | 0.016 | 8.29 | 0.219 | 0.92 | not judged | — |
| Uqcr10 | UQCR10 | C | down | 5 | 0.018 | 8.49 | 0.207 | 0.88 | not judged | — |
| Vil1 | VIL1 | C | up | 5 | 0.014 | 8.46 | 0.234 | 0.78 | not judged | — |
| Sf3b6 | SF3B6 | C | up | 5 | 0.016 | 8.04 | 0.113 | 0.76 | not judged | — |

**Table S22b.** Human pool (110 genes).

| **Human gene** | **Mouse** | **Tier** | **Dir** | **Human level** | **A perm p** | **A F** | **B hinge p (GSE107037)** | **C stability** | **Composition verdict** | **Myeloid case** |
| --- | --- | --- | --- | --- | --- | --- | --- | --- | --- | --- |
| BTK | Btk | C | up | H2 | 0.003 | 11.70 | 0.041 | 0.96 | composition | c |
| NCKAP1L | Nckap1l | C | up | H2 | 0.005 | 8.88 | 0.00312 | 0.89 | composition | c |
| ACVRL1 | Acvrl1 | C | up | H2 | 0.005 | 9.88 | 0.0328 | 0.87 | not judged | — |
| KCNAB2 | Kcnab2 | A | up | H1 | 0.00999 | 8.73 | 0.00611 | 0.90 | mixed | a |
| SPI1 | Spi1 | C | up | H2 | 0.00999 | 9.76 | 0.00597 | 0.92 | not judged | — |
| SAMHD1 | Samhd1 | C | up | H2 | 0.002 | 14.06 | 0.00174 | 0.96 | composition | b |
| CYBB | Cybb | C | up | H2 | 0.003 | 10.38 | 0.224 | 0.90 | composition | c |
| MSR1 | Msr1 | C | up | H2 | 0.003 | 12.48 | 0.65 | 0.94 | mixed | b |
| ASAH1 | Asah1 | C | up | H2 | 0.004 | 11.49 | 0.0574 | 0.90 | composition | c |
| FCER1G | Fcer1g | C | up | H2 | 0.004 | 9.65 | 0.381 | 0.88 | composition | c |
| HCK | Hck | C | up | H2 | 0.004 | 11.75 | 0.535 | 0.92 | composition | b |
| HP | Hp | C | up | H2 | 0.005 | 13.57 | 0.0013 | 0.98 | mixed | c |
| AXL | Axl | C | up | H2 | 0.00599 | 9.58 | 0.589 | 0.91 | composition | c |
| C1QA | C1qa | C | up | H2 | 0.00599 | 10.86 | 0.0788 | 0.97 | composition | b |
| HMOX1 | Hmox1 | C | up | H2 | 0.00599 | 10.41 | 0.159 | 0.86 | composition | b |
| ACTN1 | Actn1 | C | up | H2 | 0.00999 | 8.71 | 0.582 | 0.92 | composition | b |
| C1QB | C1qb | C | up | H2 | 0.00999 | 8.61 | 0.161 | 0.93 | composition | b |
| LYN | Lyn | C | up | H2 | 0.00999 | 8.76 | 0.513 | 0.82 | composition | c |
| PLEK | Plek | C | up | H2 | 0.00999 | 8.24 | 0.634 | 0.84 | mixed | a |
| PRCP | Prcp | C | up | H2 | 0.013 | 7.86 | 0.544 | 0.81 | mixed | a |
| CLEC1B | Clec1b | C | up | H2 | 0.018 | 7.18 | 0.464 | 0.85 | composition | c |
| RHOG | Rhog | C | up | H2 | 0.034 | 6.37 | 0.161 | 0.83 | composition | b |
| SLAMF8 | Slamf8 | B | up | H2 | 0.037 | 6.18 | 0.134 | 0.83 | composition | c |
| PYCARD | Pycard | A | up | H1 | 0.000999 | 12.48 | 0.0323 | 0.94 | composition | c |
| IRF7 | Irf7 | C | up | H2 | 0.003 | 10.41 | 0.0405 | 0.93 | not judged | — |
| OAS2 | Oas2 | C | up | H2 | 0.004 | 9.66 | 0.502 | 0.92 | not judged | — |
| CD86 | Cd86 | C | up | H2 | 0.00899 | 8.44 | 0.26 | 0.86 | not judged | — |
| ELF4 | Elf4 | C | up | H2 | 0.00899 | 10.01 | 0.119 | 0.90 | not judged | — |
| HPSE | Hpse | C | up | H2 | 0.00899 | 9.67 | 0.354 | 0.82 | not judged | — |
| MS4A4A | Ms4a4a | B | up | H2 | 0.00999 | 8.43 | 0.465 | 0.89 | not judged | — |
| CD48 | Cd48 | C | up | H2 | 0.011 | 8.53 | 0.543 | 0.83 | not judged | — |
| IFI27 | Ifi27 | B | up | H2 | 0.012 | 7.63 | 0.0228 | 0.84 | not judged | — |
| P2RY12 | P2ry12 | C | up | H2 | 0.012 | 7.71 | 0.348 | 0.90 | not judged | — |
| LCP2 | Lcp2 | C | up | H2 | 0.015 | 7.35 | 0.282 | 0.82 | not judged | — |
| LTBR | Ltbr | C | up | H2 | 0.02 | 7.16 | 0.0249 | 0.80 | not judged | — |
| CMKLR1 | Cmklr1 | C | up | H2 | 0.026 | 6.34 | 0.0942 | 0.82 | not judged | — |
| CPS1 | Cps1 | C | down | H2 | 0.032 | 6.88 | 0.128 | 0.86 | not judged | — |
| AP1S2 | Ap1s2 | C | up | H2 | 0.011 | 8.37 | 0.104 | 0.78 | not judged | — |
| VAV1 | Vav1 | C | up | H2 | 0.016 | 7.67 | 0.183 | 0.78 | not judged | — |
| FGL2 | Fgl2 | C | up | H2 | 0.036 | 6.01 | 0.153 | 0.71 | not judged | — |
| LGALS3 | Lgals3 | C | up | H2 | 0.036 | 6.30 | 0.853 | 0.73 | not judged | — |
| PLA2G4A | Pla2g4a | C | up | H2 | 0.037 | 6.02 | 0.157 | 0.75 | not judged | — |
| CASP1 | Casp1 | C | up | H2 | 0.044 | 5.81 | 0.151 | 0.71 | not judged | — |
| CDH5 | Cdh5 | C | up | H2 | 0.046 | 5.00 | 0.677 | 0.69 | not judged | — |
| PTGS1 | Ptgs1 | C | up | H2 | 0.049 | 5.19 | 0.124 | 0.72 | not judged | — |
| SIRPA | Sirpa | C | up | H2 | 0.049 | 5.41 | 0.0849 | 0.75 | not judged | — |
| PPP1R9B | Ppp1r9b | C | up | H3 | 0.299 | 1.92 | 0.0053 | 0.06 | not judged | — |
| UQCRC1 | Uqcrc1 | C | down | H3 | 0.688 | 0.61 | 0.0354 | 0.11 | not judged | — |
| PLVAP | Plvap | C | up | H3 | 0.944 | 0.13 | 0.0307 | 0.09 | not judged | — |
| GCNT1 | Gcnt1 | C | up | H2 | 0.021 | 6.88 | 0.0379 | 0.79 | not judged | — |
| CCNB1 | Ccnb1 | C | up | H2 | 0.023 | 7.06 | 0.139 | 0.79 | not judged | — |
| TLR4 | Tlr4 | C | up | H2 | 0.029 | 6.07 | 0.482 | 0.71 | not judged | — |
| MX1 | Mx1 | C | up | H2 | 0.036 | 5.85 | 0.228 | 0.79 | not judged | — |
| GIMAP6 | Gimap6 | C | up | H2 | 0.037 | 5.87 | 0.566 | 0.69 | not judged | — |
| TYROBP | Tyrobp | C | up | H2 | 0.039 | 5.92 | 0.369 | 0.77 | not judged | — |
| AIM2 | Aim2 | C | up | H3 | 0.049 | 5.25 | 0.357 | 0.78 | not judged | — |
| TREM2 | Trem2 | C | up | H2 | 0.0819 | 4.45 | 0.047 | 0.65 | not judged | — |
| MMP13 | Mmp13 | C | up | H3 | 0.186 | 2.87 | 0.0407 | 0.37 | not judged | — |
| PLEKHO1 | Plekho1 | C | up | H3 | 0.449 | 1.33 | 0.049 | 0.21 | not judged | — |
| PADI2 | Padi2 | B | up | H3 | 0.854 | 0.28 | 0.0386 | 0.13 | not judged | — |
| BACE2 | Bace2 | A | up | H1 | 0.026 | 6.20 | 0.117 | 0.78 | mixed | b |
| SLC30A1 | Slc30a1 | A | up | H1 | 0.037 | 6.67 | 0.0248 | 0.72 | indeterminate | c |
| TNF | Tnf | A | up | H1 | 0.038 | 6.16 | 0.147 | 0.75 | mixed | a+b |
| TMEM26 | Tmem26 | B | up | H2 | 0.039 | 6.26 | 0.243 | 0.73 | not judged | — |
| PLA2G7 | Pla2g7 | B | up | H2 | 0.05 | 5.78 | 0.438 | 0.70 | not judged | — |
| ABR | Abr | B | up | H3 | 0.13 | 3.62 | 0.0903 | 0.64 | not judged | — |
| PTPRC | Ptprc | C | up | H2 | 0.0639 | 4.76 | 0.201 | 0.66 | not judged | — |
| CD38 | Cd38 | C | up | H2 | 0.0759 | 4.41 | 0.484 | 0.58 | not judged | — |
| ACTR3 | Actr3 | C | up | H2 | 0.0789 | 4.24 | 0.00272 | 0.56 | not judged | — |
| ARHGAP4 | Arhgap4 | C | up | H3 | 0.0919 | 3.82 | 0.255 | 0.59 | not judged | — |
| CYFIP2 | Cyfip2 | C | up | H3 | 0.111 | 4.04 | 0.145 | 0.26 | not judged | — |
| RIPK3 | Ripk3 | C | up | H3 | 0.121 | 3.58 | 0.0858 | 0.42 | not judged | — |
| MSN | Msn | C | up | H3 | 0.159 | 3.12 | 0.0223 | 0.52 | not judged | — |
| TGM2 | Tgm2 | C | up | H3 | 0.293 | 2.06 | 0.0593 | 0.36 | not judged | — |
| FLOT1 | Flot1 | C | up | H3 | 0.297 | 1.86 | 0.147 | 0.30 | not judged | — |
| BAX | Bax | C | up | H3 | 0.45 | 1.31 | 0.056 | 0.04 | not judged | — |
| FABP7 | Fabp7 | C | up | H3 | 0.478 | 1.19 | 0.173 | 0.21 | not judged | — |
| EZR | Ezr | C | up | H3 | 0.507 | 1.10 | 0.0433 | 0.23 | not judged | — |
| GUSB | Gusb | C | up | H3 | 0.835 | 0.31 | 0.109 | 0.15 | not judged | — |
| VASP | Vasp | C | up | H3 | 0.929 | 0.16 | 0.512 | 0.16 | not judged | — |
| ABAT | Abat | C | down | H3 | 0.947 | 0.13 | 0.224 | 0.09 | not judged | — |
| MCM2 | Mcm2 | C | up | H3 | 0.948 | 0.12 | 0.311 | 0.09 | not judged | — |
| NFAM1 | Nfam1 | C | up | H2 | 0.0569 | 5.09 | 0.135 | 0.67 | not judged | — |
| TNFRSF11A | Tnfrsf11a | C | up | H2 | 0.0669 | 4.78 | 0.282 | 0.64 | not judged | — |
| MVP | Mvp | A | up | H1 | 0.0699 | 4.42 | 0.13 | 0.67 | mixed | a+b |
| EVI2B | Evi2b | C | up | H2 | 0.0739 | 4.72 | 0.741 | 0.68 | not judged | — |
| IL10RA | Il10ra | C | up | H2 | 0.0759 | 4.71 | 0.101 | 0.70 | not judged | — |
| ICAM1 | Icam1 | A | up | H1 | 0.0769 | 4.81 | 0.185 | 0.59 | composition | c |
| EHD4 | Ehd4 | A | up | H1 | 0.0839 | 4.34 | 0.113 | 0.56 | composition | c |
| RAP2B | Rap2b | A | up | H1 | 0.0899 | 4.18 | 0.0906 | 0.58 | composition | c |
| CD300LF | Cd300lf | C | up | H2 | 0.0929 | 4.09 | 0.139 | 0.64 | not judged | — |
| NCOA7 | Ncoa7 | C | up | H2 | 0.106 | 4.02 | 0.0158 | 0.58 | not judged | — |
| TIMP1 | Timp1 | C | up | H3 | 0.119 | 3.82 | 0.2 | 0.59 | not judged | — |
| SLC39A1 | Slc39a1 | C | up | H3 | 0.122 | 3.73 | 0.103 | 0.58 | not judged | — |
| IKZF1 | Ikzf1 | C | up | H3 | 0.128 | 3.46 | 0.329 | 0.59 | not judged | — |
| PTGER2 | Ptger2 | C | up | H3 | 0.128 | 3.44 | 0.15 | 0.47 | not judged | — |
| CMTM7 | Cmtm7 | C | up | H3 | 0.14 | 3.49 | 0.17 | 0.60 | not judged | — |
| LDHA | Ldha | C | up | H3 | 0.167 | 2.82 | 0.0951 | 0.41 | not judged | — |
| POMGNT1 | Pomgnt1 | C | up | H3 | 0.225 | 2.55 | 0.733 | 0.35 | not judged | — |
| IL2RG | Il2rg | B | up | H3 | 0.308 | 2.02 | 0.239 | 0.48 | not judged | — |
| CPEB1 | Cpeb1 | B | up | H3 | 0.418 | 1.48 | 0.154 | 0.28 | not judged | — |
| ADIPOR2 | Adipor2 | C | down | H3 | 0.555 | 0.89 | 0.553 | 0.14 | not judged | — |
| RUNX1 | Runx1 | C | up | H3 | 0.694 | 0.64 | — | 0.10 | not judged | — |
| PHC2 | Phc2 | C | up | H3 | 0.727 | 0.55 | 0.279 | 0.20 | not judged | — |
| IRF1 | Irf1 | C | up | H3 | 0.733 | 0.53 | 0.0459 | 0.12 | not judged | — |
| RASGRP1 | Rasgrp1 | C | up | H3 | 0.778 | 0.43 | 0.313 | 0.19 | not judged | — |
| FES | Fes | B | up | H3 | 0.979 | 0.07 | 0.0986 | 0.03 | not judged | — |
| ADHFE1 | Adhfe1 | A | down | H1 | 0.0589 | 4.86 | 0.405 | 0.68 | mixed (carrier; S11) | a |
| ADAP1 | Adap1 | A | up | H1 | 0.0659 | 5.24 | 0.247 | 0.69 | composition | c |
| ELF3 | Elf3 | A | up | H1 | 0.112 | 4.23 | 0.151 | 0.56 | mixed | a+b |

**Table S23.** The shape-consistency core: continuous optimisation-axis values for the 12 pairs (human ortholog axes). Only Kcnab2 (three axes) and Pycard (axes A and C) appear in the 37-gene ranking. A significant axis-B bend in the direction opposite to the mouse gene counts as not passing the axis. PYCARD is such a case (B hinge p = 0.0323, direction not agreeing), and its place in the ranking rests on axes A and C.

| **Mouse** | **Human** | **Dir** | **A perm p (GSE61260)** | **A F** | **B hinge p (GSE107037)** | **B direction agrees** | **C stability** |
| --- | --- | --- | --- | --- | --- | --- | --- |
| Pycard | PYCARD | up | 0.000999 | 12.48 | 0.0323 | no | 0.94 |
| Kcnab2 | KCNAB2 | up | 0.00999 | 8.73 | 0.00611 | yes | 0.90 |
| Bace2 | BACE2 | up | 0.026 | 6.20 | 0.117 | no | 0.78 |
| Slc30a1 | SLC30A1 | up | 0.037 | 6.67 | 0.0248 | no | 0.72 |
| Tnf | TNF | up | 0.038 | 6.16 | 0.147 | yes | 0.75 |
| Adhfe1 | ADHFE1 | down | 0.0589 | 4.86 | 0.405 | no | 0.68 |
| Adap1 | ADAP1 | up | 0.0659 | 5.24 | 0.247 | yes | 0.69 |
| Mvp | MVP | up | 0.0699 | 4.42 | 0.13 | yes | 0.67 |
| Icam1 | ICAM1 | up | 0.0769 | 4.81 | 0.185 | yes | 0.59 |
| Ehd4 | EHD4 | up | 0.0839 | 4.34 | 0.113 | yes | 0.56 |
| Rap2b | RAP2B | up | 0.0899 | 4.18 | 0.0906 | no | 0.58 |
| Elf3 | ELF3 | up | 0.112 | 4.23 | 0.151 | no | 0.56 |

**Table S24.** Programme pairs surviving Benjamini–Hochberg correction (q < 0.05) in the all-datasets stratum of the co-movement analysis, raw signed scores (Spearman ρ across datasets containing both programmes).

| **Programme pair** | **ρ [95% CI]** | **Datasets** | **BH q** |
| --- | --- | --- | --- |
| G6_ALPHA ~ G6_GAMMA | +0.99 [+0.97, +1.00] | 18 | 1.5e-13 |
| G1 ~ G6_GAMMA | +0.94 [+0.84, +0.98] | 18 | 8.2e-08 |
| G1 ~ G6_ALPHA | +0.92 [+0.80, +0.97] | 18 | 3.7e-07 |
| G1 ~ G4 | +0.71 [+0.41, +0.87] | 22 | 0.0012 |
| G4 ~ G5 | +0.67 [+0.35, +0.85] | 22 | 0.0027 |
| G4 ~ G6_GAMMA | +0.70 [+0.34, +0.88] | 18 | 0.005 |
| G4 ~ G6_ALPHA | +0.68 [+0.31, +0.87] | 18 | 0.0068 |
| G5 ~ G6_ALPHA | +0.59 [+0.17, +0.83] | 18 | 0.031 |
| G5 ~ G6_GAMMA | +0.58 [+0.15, +0.82] | 18 | 0.033 |
| G3 ~ G5 | +0.50 [+0.10, +0.76] | 22 | 0.04 |
| G5 ~ G7 | +0.50 [+0.10, +0.76] | 22 | 0.04 |
| G6_GAMMA ~ G7 | +0.53 [+0.08, +0.80] | 18 | 0.049 |

In the direction-aligned sensitivity (the declining programmes G3 and G5 sign-flipped so every score points in its claimed direction), the metabolic module separates from the inflammatory module, with aligned G5 ~ G4 ρ = −0.67, G5 ~ G6α ρ = −0.59, G5 ~ G6γ ρ = −0.58, and aligned G3 ~ G5 ρ = +0.50. Positive co-movement across datasets can partly index dataset informativeness (a dataset powerful enough to resolve one programme tends to resolve others). The negative aligned correlations cannot be produced by that mechanism. In the methylation stratum (9 datasets) no pair survives correction, a low-powered null, reported as absence of detectable co-movement.

**Table S25.** Random-effects (REML) pooled effects, primary pool per programme (the slope class where it exists; the designated class otherwise), all datasets. Pools are computed within homogeneous estimand classes only. I² is the heterogeneity fraction.

| **Programme** | **Estimand** | **k** | **Pooled effect [95% CI]** | **p** | **I²** | **Verdict** |
| --- | --- | --- | --- | --- | --- | --- |
| G1 | slope | 8 | +0.112 [+0.032, +0.192] | 0.006 | 0.76 | supports |
| G2 | fraction_logit | 8 | +0.613 [+0.418, +0.777] | 0.255 | 1.00 | indeterminate |
| G3 | slope | 8 | -0.103 [-0.206, -0.000] | 0.050 | 0.74 | supports |
| G4 | slope | 8 | +0.068 [-0.034, +0.170] | 0.190 | 0.82 | indeterminate |
| G5 | slope | 8 | -0.027 [-0.071, +0.016] | 0.220 | 0.57 | indeterminate |
| G6_ALPHA | slope | 6 | +0.132 [-0.007, +0.272] | 0.063 | 0.81 | indeterminate |
| G6_GAMMA | slope | 6 | +0.144 [+0.027, +0.260] | 0.016 | 0.79 | supports |
| G7 | slope | 8 | +0.070 [-0.012, +0.153] | 0.095 | 0.71 | indeterminate |
| G8 | slope | 9 | +0.003 [+0.002, +0.004] | ≤ 0.001 | 0.88 | supports |
| G9 | logOR | 9 | +2.188 [+1.803, +2.655] | ≤ 0.001 | 0.50 | supports |

At gene level, 1,599 gene-by-programme rows with at least three independent dataset effects were pooled, and 460 pooled intervals exclude zero, including 343 of the 1,059 multi-supported genes pooled. Five programmes whose vote-count tallies showed support majorities (G2, G4, G5, G6α, G7) are downgraded by their primary pools once heterogeneity is priced in. The disagreements between the tally layer and the synthesis layer are reported, and neither is rewritten.

**Table S26.** Moderator meta-regressions (slope-class cells): the three univariate moderators surviving Benjamini–Hochberg correction within the family. All other univariate moderators are null after correction and are listed in the analysis output.

| **Programme** | **Moderator** | **k** | **β [95% CI]** | **Nominal p** | **BH q** | **R² analog** |
| --- | --- | --- | --- | --- | --- | --- |
| G8 | log10_n | 9 | +0.003 [+0.001, +0.004] | ≤ 0.001 | 0.008 | 0.79 |
| G6_GAMMA | log10_span | 6 | -0.147 [-0.232, -0.062] | ≤ 0.001 | 0.010 | 0.92 |
| G6_ALPHA | log10_span | 6 | -0.171 [-0.283, -0.059] | 0.003 | 0.027 | 0.84 |

The cross-group multivariable model (61 slope cells, 17 datasets, programme fixed effects) gives: human (versus mouse/other) β = −0.153 [−0.298, −0.007], nominal p = 0.040, cluster-robust p = 0.004; proteome layer β = −0.076 [−0.157, +0.005], p = 0.067; log10 n β = +0.043 [−0.026, +0.113], p = 0.222; log10 age span β = +0.060 [−0.034, +0.154], p = 0.210; the moderators plus group effects give an R² analog of 0.40. The G8 ~ log10 n moderator is confounded with platform (the n = 613 mammalian-array dataset is the extreme) and is hypothesis only. GTEx case study: the GTEx v8 G1 cell is −0.091 [−0.152, −0.031] (n = 226 donors, bracket ages), the matrix's only opposite direct G1 cell. On the signed-z scale across all 22 G1 direct cells its indicator has β = −5.24 (HC3 p = 0.044) after adjustment for human, ordinal class and log n, but with one dataset the indicator is fully aliased with post-mortem source, bracket ages, bulk TPM and size, and cannot be separated within the matrix.

**Table S27.** Human–mouse per-gene concordance by programme (expression layer, median aggregate per species; Spearman ρ).

| **Programme** | **Genes** | **ρ [95% CI]** | **Nominal p** | **BH q** |
| --- | --- | --- | --- | --- |
| G1 | 197 | +0.18 [+0.04, +0.31] | 0.011 | 0.044 |
| G3 | 183 | +0.10 [-0.05, +0.24] | 0.189 | 0.379 |
| G4 | 73 | -0.08 [-0.30, +0.16] | 0.525 | 0.701 |
| G5 | 568 | +0.13 [+0.05, +0.21] | 0.002 | 0.015 |
| G6_ALPHA | 89 | +0.09 [-0.12, +0.29] | 0.396 | 0.633 |
| G6_GAMMA | 185 | +0.17 [+0.03, +0.31] | 0.019 | 0.051 |
| G7 | 107 | +0.02 [-0.17, +0.21] | 0.832 | 0.909 |
| G9 | 181 | +0.01 [-0.14, +0.15] | 0.909 | 0.909 |

Across all 1,583 programme–gene rows the human–mouse correlation is ρ = +0.18 [+0.13, +0.23] with sign concordance 0.50, and the mean-aggregate sensitivity is ρ = +0.02 [−0.03, +0.07] (n = 1,467), because a few datasets have effect scales orders of magnitude larger than the rest. Of 887 multi-supported gene–programme rows with both aggregates, the mouse aggregate is in the claimed direction in 0.84 of rows and the human aggregate in 0.57, and the two agree in sign in 0.53. The GTEx-only human G1 aggregate is anti-concordant with mouse (ρ = −0.13 [−0.26, +0.01], n = 196 genes; 0.88 of its gene effects negative). Removing GTEx lifts the human–mouse G1 correlation from +0.18 to +0.25. Macaque enters through one proteome dataset and is reported for orientation only. Against human expression ρ = +0.13 [+0.06, +0.20] (n = 785), against mouse expression ρ = +0.27 [+0.20, +0.33] (n = 749), against mouse proteome ρ = +0.24 [+0.17, +0.31] (n = 706). Dataset E-MTAB-12579 [14] is labelled pig in the gene matrix and mouse in the sample cards. Reassigning it to mouse leaves the headline at ρ = +0.16 [+0.11, +0.21] (n = 1,590).

**Table S28.** Dataset-level (ecological) methylation–expression coupling across genes. No donor is shared between the methylation and expression sides, so this bounds dataset-level coupling only.

| **Stratum** | **Methylation measure** | **Genes** | **ρ [95% CI]** | **Nominal p** | **BH q** |
| --- | --- | --- | --- | --- | --- |
| overall | G8 promoter slope | 414 | -0.06 [-0.16, +0.03] | 0.208 | 0.623 |
| overall | G2 net-gain fraction | 1098 | +0.02 [-0.04, +0.07] | 0.605 | 0.907 |
| human | G8 promoter slope | 412 | +0.00 [-0.10, +0.10] | 0.985 | 0.985 |
| human | G2 net-gain fraction | 1064 | +0.07 [+0.01, +0.13] | 0.019 | 0.113 |
| mouse | G8 promoter slope | 331 | +0.05 [-0.05, +0.16] | 0.331 | 0.662 |
| mouse | G2 net-gain fraction | 193 | -0.02 [-0.16, +0.12] | 0.789 | 0.947 |

The frozen 16-gene developmental panel: the methylation-gain (G2) fraction is 1.00 for all 16 genes, and all 13 panel genes with a measurable G8 promoter slope have a positive aggregate slope (the remaining three have G2 counts only). Only 2 of the 16 genes have any measurable expression effect in the human expression datasets, both near zero (ANK1 +0.009; CTNND2 +0.001). With only one gene having both measures in each species, the panel-level correlation is not computable.

### S1. Extended methods and results

This section gives the full methods and results that the main text summarises. Each subsection is labelled with the main-text section it extends.

#### S1.1 Analysis governance (main-text Section 2.1)

The definitions, scoring and direction calls of the companion re-analysis were specified before scoring. All other analyses were specified and run for this study after that scoring was complete, and none of them changed a frozen cell, verdict or definition. Three rule sets were fixed after the corresponding results had been seen, and each is labelled post hoc where it is used. These are the composition rules (fixed on 3 December 2026, after the exploratory composition results; main-text Section 2.6), the optimisation thresholds and the two-of-three rule (fixed after the optimisation results; Section S3), and the 0.5 reference value of the prediction in main-text Section 3.5 (set after the discovery values were seen and before any test cohort exists). The intervention checks were also run after the results had been seen and before the text was written (Section S8). Sensitivity analyses specified after their results are identified as such where they are reported, for example the expression-floor sensitivity in Table S11 and the equivalence-testing sensitivity in main-text Section 3.3.

#### S1.2 Programme-level shape fits (main-text Section 2.2)

For every dataset with exact ages or at least three distinct age values, per-sample programme scores were rebuilt with the frozen pipeline, and each dataset-by-programme cell was fitted with a linear age model and with a continuous one-knot piecewise (hinge) model [23]. The knot was chosen by grid search over interior age quantiles, or over age-group ranks for grouped ages. The two fits were compared by an F-test, and Benjamini–Hochberg adjustment was applied across all fitted cells. Each nominally significant cell was re-tested by 1,000 permutations of the age labels, with the knot re-selected in each permutation, which is the standard approach when a knot chosen by search is subsequently tested [24–26]. Because permutation of age tests for any age association rather than for departure from a line, each supported cell was also tested against a linear null by Freedman–Lane permutation [27]. This test used 10,000 permutations of the residuals of the linear model, added back to its fitted values, with the knot re-selected each time.

Support required both tests, and the p values reported for supported cells are the Freedman–Lane values. Benjamini–Hochberg q values on the nominal F-test p values across all 88 fitted cells are given in Table S2 for reference only. Under knot search the nominal p is anti-conservative, so these q values are not calibrated false-discovery rates. Non-linearity of a programme was called replicated when supported cells occurred in at least two independent datasets. Sixteen datasets and 88 cells qualified. The dataset inventory (Section S2) also includes the human methylation series GSE48325 [63] and the macaque proteome PXD066108 [64]. A young-versus-old expression array (GSE152738 [65]) has no continuous ages and was excluded. Region-level methylation datasets (RRBS, WGBS and MBD-seq) were not analysed, because their developmental-programme construction differs from the promoter-score construction used elsewhere. One human dataset (GSE185477 [66]) could not support a shape fit, because it has two overlapping age bands and an unresolved donor count (four donor codes for five stated donors).

For display, four supported cells (mouse GSE314817 [28] G4; mouse single-nucleus GSE328206 [29] G7; mouse GSE132040 [8] G6α; human GSE61260 [30] G6α) were placed on a common scale. Relative age (age divided by the maximum age of the dataset, or age-group rank divided by the maximum rank for the grouped dataset) was plotted against the programme score standardised within each cell. A single hinge and a single line were fitted to the merged data, and the hinge was tested by the same permutation scheme. The same was done for the mouse cells alone and, for human, across all seven programmes in the two exact-age human expression datasets (GSE61260, n = 134 donors, ages 19–85 years; GSE107037 [31], n = 33 donors, ages 13–90 years). The merged human fit is unadjusted by construction. In a sensitivity analysis, the GSE61260 scores were residualised on the frozen disease-status covariates of that dataset before merging.

#### S1.3 Gene-level fits and the strict rule (main-text Section 2.3)

In the three expression datasets with exact, well-spread ages and adequate size (GSE314817, GSE132040 and GSE61260; Section S9), every gene was fitted with the same linear-versus-hinge comparison. The fits used the per-unit expression values of the frozen pipeline, the frozen adjustment set of each dataset and a knot grid at interior age quantiles {0.25, 0.33, 0.5, 0.67, 0.75}. GSE328206 was excluded, because its ages are group ranks and are too coarse for per-gene knot placement. Shape classes were fixed before fitting. An accelerator has hinge q < 0.05 (Benjamini–Hochberg correction of the hinge F-test within dataset), segment slopes of the same sign and a post-knot slope that is steeper in magnitude. A bend or reversal has q < 0.05 and segments of opposite sign, and a decelerating or plateau gene has q < 0.05, the same sign and a post-knot slope that is not steeper. A linear-only gene has hinge q ≥ 0.05 and a linear age term with q < 0.05 in its own correction family, and a gene with no age signal meets neither criterion. Programme enrichment of the accelerator class was tested against the fitted background by hypergeometric tests, with Benjamini–Hochberg correction across the ten programmes.

#### S1.4 Trend rule (main-text Section 2.4)

Raw slopes were not compared across datasets. Instead, we compared three unit-free features of each gene’s hinge fit: direction (the sign of the post-knot slope), relative knot (the best knot divided by the maximum age of the dataset, which was 27 months, 27 months and 85 years, respectively) and steepening ratio (post-knot slope divided by pre-knot slope). The ratio was computed only where the pre-knot slope exceeded the noise floor of the dataset, defined as the median absolute pre-knot slope among fitted genes with hinge p > 0.5 (Section S9). Below the floor the ratio was left undefined, and such genes were described by their direction and knot.

A gene was called a trend accelerator in a dataset when the nominal p of its hinge F-test was below 0.05 (without multiplicity correction; the false-positive cost was estimated by calibration), its two segment slopes had the same sign, its post-knot slope was steeper in magnitude, and its best knot was interior, which the grid guarantees. The trend rule is identical to the nominal-accelerator definition of the strict pass, so its counts can be compared directly with the Benjamini–Hochberg counts. A list was considered count-certified when its observed count was extreme against the age-permutation null (empirical p ≤ 0.05), and the false-positive content is reported in either case (Section S9). Age permutation estimates false positives among genes with no age association. A gene with a real linear trend passes the p value stage at the same rate but is much less constrained by the shape conditions, so false positives were also estimated against a linear benchmark in which each gene follows its own linear fit plus resampled residuals (main-text Section 2.9). The cross-species overlap was tested against the same benchmark generated in both species.

The mouse set is the union of trend accelerators in the two mouse datasets, and the human set is the GSE61260 trend list. Concordance between datasets was tested on the fitted universes by hypergeometric tests. The direction-matched overlap was the primary comparison, as specified by the trend framing, and the overlap ignoring direction is reported alongside it. Shape similarity was summarised by the distributions of relative knots and steepening ratios in each species (Section S9).

#### S1.5 Key-gene tiers, pools and axes (main-text Section 2.5)

Key genes were selected from the trend-rule outputs by a tiering rule that was fixed before the table was generated and applied by code, and no gene was added by hand. Tier A (the shape-consistency core) contains mouse trend accelerators whose frozen 1:1 human ortholog is a trend accelerator in GSE61260 in the same direction. The name of this tier refers only to agreement in trajectory shape class between species and says nothing about bend magnitude, stability or cellular origin. Tier B (mouse-replicated) contains genes that are trend accelerators in both mouse datasets in the same direction, excluding Tier A. Tier C (anchor-strong) contains Benjamini–Hochberg accelerators in GSE314817 that belong to at least one programme enriched among the accelerators of that dataset (G1, G3, G6α, G6γ or G8), excluding Tiers A and B, ranked by q and then by steepening ratio.

Two candidate pools, one per species, were then drawn from the 339 key genes for the optimisation and composition analyses. The mouse pool (159 genes) contains key genes that meet at least 5 of 6 mouse-only evidence criteria, and the human pool (110 genes) contains key genes whose frozen 1:1 ortholog has at least one grade of human data support (H1–H4). The pools were derived mouse-first, so human data could remove candidates but never add them. The two pools share 49 genes, and the human pool is not the 92-gene trend list. Both definitions are documented in Section S4, and Section S10 follows one gene, SLAMF8, through both. The pools are provided as candidate resources with continuous per-gene metrics (Table S22), and neither pool membership nor rank within a pool is a finding on its own. The composition test judged 32 of these genes, the 12 Tier A core genes and the 20 cross-pool intersection genes, and all other pool genes are recorded as not judged.

**Optimisation axes.** Each pool gene was scored on three bend axes per species, namely bend credibility in the discovery dataset, a bend echo in a second, out-of-sample dataset and bend stability under resampling, and genes were ranked by the number of axes passed. The leading ranking is the set of genes passing at least two of the three. Two of the six axes are out-of-sample. The other four are computed on the discovery datasets and measure internal robustness rather than replication. After the rankings were made, the two out-of-sample axes were tested against permutation baselines. Axis definitions, thresholds and baselines are given in Section S3. The thresholds and the two-of-three rule were fixed after the optimisation results had been seen and are post hoc.

#### S1.6 Composition test (main-text Section 2.6)

The composition test asks whether the bulk late-life bend of a judged gene reflects expression change inside cells or a change in cell mix. Its rules were fixed on 3 December 2026, after the exploratory composition results had been seen, and are deposited with the analysis record. The test uses two lines of evidence, with the mouse arm primary. For line 1 (within cells), per-animal pseudobulk profiles were computed for each cell type in GSE328206 (counts summed, then CPM, then log1p; an animal contributes to a cell type when it has at least 10 nuclei of that type). The age trend of each gene within a compartment was estimated as the least-squares slope on age-group rank, with its nominal p. For the single down gene, a direction-aligned form of this line was used. For line 2 (bulk adjustment), each gene’s hinge fit in GSE314817 was refitted with a myeloid marker score as a covariate, because no deconvolution estimates are available for these bulk cohorts. The marker score is the mean z-score over a Kupffer/pan-myeloid panel that excludes every gene in any tested set (Section S5). In the single-nucleus dataset, the score tracks the measured myeloid fraction across animals (r = 0.890; main-text Section 3.3), and we interpret it as total myeloid content with greater weight on Kupffer cells. The human arm (GSE61260, with its frozen covariates plus the marker score) was used as corroboration only.

In the pre-specified version of the test, line 1 is the resident line. It is positive when the direction-aligned slope inside resident Kupffer cells is nominally significant, and a rise confined to the non-resident myeloid population enters only the case classification below. Under the carrier rule, which we adopted after these results had been seen and which is used for the results reported in the main text, line 1 is evaluated in the gene’s carrier compartment instead (Section S11). Line 2 is positive when the unadjusted and adjusted hinges are both nominally significant and F attenuation is below 50%. Verdicts are intrinsic when both lines are positive, composition when both are negative with at least 50% attenuation, mixed when the lines disagree, and indeterminate when the unadjusted bend is not nominally significant, a fit fails, or both lines are negative with less than 50% attenuation. Msr1 (Table S11) illustrates the resident line. Its slope in Kupffer cells is flat (−0.014 per rank; p = 0.438), whereas it rises in the non-resident population (+0.203 per rank; p = 2.6e-4), so line 1 is negative. Its bulk bend remains after adjustment (9% attenuation), so line 2 is positive, and the verdict is mixed.

Two further rules govern wording and classification. A gene may be described as flat within cells only when the 95% confidence interval of its within-cell slope excludes the magnitude of the whole-liver slope and includes zero. Otherwise we write ‘no detectable within-cell rise’. A three-way myeloid classification separates a rise inside resident Kupffer cells only (case a, resident-cell state change), a rise inside the annotated non-resident myeloid population only (case b, recruited-cell state change), rises in both (case a+b) and a rise in neither (case c, numeric expansion of the carrier compartments). ‘Recruited’ refers to the annotated non-resident myeloid population of the single-nucleus dataset. Ontogeny and trafficking were not measured, and the term implies nothing about the origin of these cells. The distinction between resident and non-resident cells follows the annotation deposited by the authors, without re-gating. The annotated Kupffer compartment is the population high in resident markers (mean logCPM in its pseudobulk: Clec4f, 6.68; Timd4, 5.84; Vsig4, 6.52), and Kupffer-like cells that the annotators placed outside this gate belong to the non-resident population.

The verdicts are accompanied by the carrier re-judging and the equivalence-testing sensitivity (Section S11), and by a donor bootstrap of the attenuation, whose intervals determine how much certainty a per-gene verdict can have (main-text Section 2.9). Set-level scores (the shape-consistency core, the cross-pool intersection and the leading human ranking) were hinge-fitted with and without adjustment in both bulk datasets. The judged sets are the 20 cross-pool intersection genes and the 12 core genes, all judged by the same pipeline, and all other pool genes are recorded as not judged. A composition verdict locates the change and does not dismiss the signal.

#### S1.7 Statistics (main-text Section 2.7)

All tests were two-sided. Effect sizes are reported with p values, and nominal and adjusted values are labelled. Empirical p values from 1,000 permutations are written as p ≤ 0.001 at the floor, and those from 10,000 Freedman–Lane permutations as p ≤ 0.0001. Multiplicity was handled within families. Benjamini–Hochberg adjustment was applied across the fitted census cells and within the gene-level family of each dataset. The false-positive content of the trend rule was estimated by calibration in each dataset rather than corrected, the verdict ensemble was tested against its own permutation null, and Bonferroni correction was applied within stated intervention families (the six female specificity tests and the 20 overlap tests). No error rate is controlled across these families. With 88 census cells, a 3,027-gene trend list, 32 verdicts and 44 intervention arms scored on three scores, a single family-wise error rate is not defined for this exploratory analysis, and none should be inferred from the per-family values. Every summary step checks its expected input counts and stops on a mismatch, and the checked counts are reported with the results. All numbers were generated by code from the deposited outputs, and all gene lists from the deposited set files.

#### S1.8 Intervention analysis (main-text Section 2.8)

This analysis was exploratory and post hoc. The frozen scores (the intersection-20 score, the core-12 score, the score of the 37-gene ranking, the myeloid marker score, the G3 programme score and the 22-gene declining-arm score) were computed in three public intervention datasets that were not used for discovery or screening. GSE131754 [2] is mouse liver RNA-seq of lifespan interventions with age-, sex- and strain-matched littermate controls (78 samples; n = 3 per group). GSE48333 [32] is C57BL/6J liver microarray data from mice given rapamycin (14 ppm) from 4 months and sampled at 25 months (69 samples). GSE292884 [4] is the liver series of the 2026 ITP resource, from UM-HET3 mice given compounds in food and sampled at 22–23 months (182 samples; old controls, n = 24 per sex; compound arms, n = 3 per sex, except canagliflozin, n = 7). In GSE131754 the GEO age field is the age at treatment start rather than at sacrifice. We resolved sacrifice ages from the sample characteristics and treated only arms sampled in the late segment, at or after the knot, as reversal tests.

Scores are mean z-scores within dataset. Each gene was standardised against all control samples of its strain-by-sex stratum, with ages pooled, so that young, old and treated samples share one scale. RNA-seq counts were transformed to log2(CPM + 1), with Ensembl identifiers summed per gene symbol, and array probes were collapsed to genes by the median. Effects are treated-minus-control differences (Δ) in score units, reported with Cohen’s d, Welch 95% confidence intervals and two-sided p values. At n = 3 per arm, the effect sizes are the primary result. The composition-adjusted effect is Δ_adj = Δ_score − β·Δ_myeloid, where β is the least-squares slope of the score on the myeloid marker score across the controls of the stratum. Δ_adj is an adjusted estimate. It is not a partition and does not bound a within-cell effect in either direction, because a marker score cannot distinguish more cells from more expression per cell (main-text Section 3.3). The fraction of the age gap closed places the treated old mean between the young-control and old-control means of the stratum.

In GSE292884, each compound was classified from the ITP record as lifespan-extending, neutral or detrimental before any score was computed. Specificity was measured as D, the difference between the mean deltas of the detrimental and extending classes, and tested by 10,000 permutations of the class labels across arms with class sizes fixed. The permutation frequency of the strict three-class ordering is reported descriptively. Because the set scores are flat before the knot, results in young or pre-knot groups cannot show reversal and were counted neither for nor against it. The candidate sets were also overlapped, by direction, with the published liver gene lists of the 2026 study, which report associations with model-based expected maximum lifespan and with chronological age. Each list was split at adjusted p < 0.05 by slope sign, and overlaps were tested by hypergeometric tests against the 13,421-gene universe of the table. The clock models of the 2026 study are distributed as serialised Python objects and were not loaded. We used the GEO counts of the same samples instead. In GSE292884 the core-12 score was computed on 11 of its 12 genes, because Tnf is absent from the processed counts, and in GSE48333 the intersection-20 score covers 18 of its 20 genes, because Sdha has no annotated probe.

#### S1.9 Programme-level results (main-text Section 3.1)

Of the 88 dataset-by-programme cells fitted across 16 datasets, 34 reached nominal significance for the hinge over the line, and 26 remained significant in the permutation test that accounts for knot selection. Seven of these 26 cells are the cohort-structure artefact cells of PXD009160 [33] described in the main text. Excluding that dataset, 19 of 81 cells were supported, and these 19 cells are the ones counted throughout (about 4 supported cells would be expected by chance at α = 0.05). All 19 cells also passed the Freedman–Lane test against a linear null (p = 0.0003 to 0.045; Table S2). The three cells closest to the threshold were G5 in GSE328206 (0.045), G6γ in GSE132040 (0.044) and G7 in PXD040722 (0.044). Thirteen of the 19 cells also had a Benjamini–Hochberg q below 0.05 on the nominal F-test p values. The other six rest on the permutation tests alone (Table S2): G3 in GSE314817 (q = 0.051), G4 in GSE61260 (q = 0.064), G5 in GSE328206 (q = 0.067), both interferon arms in GSE132040 (q = 0.064 and 0.067) and G7 in PXD040722 [34] (q = 0.082).

Non-linearity replicated for the interferon arms in four datasets each (G6α and G6γ), for complement/coagulation (G4) in three and for inflammation (G1) and the unfolded-protein response (G7) in two each, the second dataset for G1 being GSE314817. G4 replicated across the widest range of data types. It was the only programme supported in mouse expression (GSE314817), human expression (GSE61260) and proteome data (PXD040722), whereas the four datasets for the interferon arms are all expression series (three mouse and one human). The two supported G8 cells disagreed in direction. The mouse methylation series (GSE223748 [21]) bent upward at relative age 0.444, and the human series (GSE107038 [31]) bent downward at 0.856. The two cells agree only that the layer is non-linear, so G8 is counted as non-linearity without a shared trend. The human direction agrees with Bacalini et al. [31], who reported that age-associated methylation in human liver levels off after about 60 years. After the artefact exclusion, G3 and G5 were each supported in a single dataset (GSE314817 and GSE328206, respectively). The single supported G3 cell is a decline. The other mouse expression fit, in GSE132040, bent upward without reaching support, and of the ten unsupported G3 fits, seven were declines and three were rises.

Where the bend appeared in mouse expression series, it had the same shape, with a flat or shallow first segment followed by a several-fold steeper second segment beginning at 18 to 21 months. In the largest mouse series (GSE314817, n = 101), the complement/coagulation programme was flat until 21 months (+0.007 per month) and steep afterwards (+0.093 per month; F = 15.73; permutation p < 0.001). The same dataset placed knots at 18 months for G1 and G6γ and at 21 months for G6α and G3, the last an accelerating decline (segment slopes −0.003 and −0.060 per month). The Tabula Muris Senis bulk series (GSE132040 [8], n = 55) bent both interferon arms at 18 months (G6α, −0.027 and +0.111 per month; F = 6.17; permutation p = 0.035). The mouse single-nucleus dataset (GSE328206, 40 animals, grouped ages) bent G1, G6α, G6γ and G7 at the middle age-group rank.

On a common relative-age scale, the four highlighted cells showed a late pooled bend in mouse and a weaker one in human (main-text Figures 1 and 2). The pooled hinge over the four cells (N = 330 samples) sat at relative age 0.778, with segment slopes of −0.069 before and +5.026 after the knot (z units per unit relative age; F = 25.92; permutation p ≤ 0.0001), compared with a pooled linear slope of +0.881. This pooled shape describes the four cells selected for bending rather than the census. The same construction over all 88 fitted cells (N = 7,918 points) still rejected the line (F = 54.12; permutation p = 0.001 under dataset-stratified permutation), but with a mid-life knot (0.460) and less steepening (segment slopes −0.44 and +0.79). The mouse-only pooled fit (N = 196) was stronger, with a knot at relative age 0.667, segment slopes of −0.712 and +4.548, F = 38.40 and permutation p ≤ 0.0001.

In human liver, programme-level support came from one cell, the disease-adjusted G6α fit in GSE61260 (n = 134; Figure S3), which bent at 59 years from −0.010 to +0.022 per year (F = 7.93; permutation p = 0.013). G6γ bent at the same age in the same dataset (F = 7.19; permutation p = 0.020) and G4 at 54.11 years (permutation p = 0.040). The human bend depended on adjustment. On the relative-age scale of main-text Figure 2, the unadjusted refit of the same cell was null (knot 0.505; F = 1.28), so our human shape claims are limited to this adjusted cohort. The dependence is on the full resolution of the adjustment set rather than on adjustment as such. The frozen set is a single characteristic, disease status in six levels (Normal Control, Healthy Obese, PBC, NASH, PSC and NAFLD). Collapsing it removed the permutation support of the cell (control vs. rest, p = 0.090; three groups, p = 0.099; liver disease vs. no liver disease, nominal p = 0.062), whereas extending the full set with sex or body-mass index kept it (p = 0.010 and 0.024). The fitted knot was 59 years under every adjusted specification.

The supported knots of individual cells (main-text Figure 1) did not cluster at the pooled values. Among the 19 cells, they spread across the age range with a median relative knot of 0.667 (7 cells at relative age 0.44–0.50 and 12 at 0.60–0.86). Thirty of the 88 fitted knots, seven of them among the 19 supported cells, sat at the last position on the grid of their dataset, so the fitted values are censored from above. We compared the supported knots with two reference distributions. Against a null in which each of the 19 cells draws uniformly from the candidate grid of its dataset (20,000 draws), supported knots fell later than grid structure alone predicts. The mean relative knot was 0.636 vs. 0.562 (one-sided p = 0.023), the median 0.667 vs. 0.564 (p = 0.20), and the fraction at or above 0.6 was 0.632 vs. 0.459 (p = 0.077). All three statistics point in the same direction, but only the mean reached the conventional threshold. This comparison calibrates knot location against grid structure, but it does not show that supported bends sit later than the fitted population. Against the stricter reference, in which the supported label was permuted among the 81 fitted cells to respect the dependence between knot position and fit strength, supported knots were later in the same direction but not significantly so (mean difference +0.073, p = 0.055; median difference +0.136, p = 0.12). The reported knots are therefore lower bounds on how late the bends begin, and whether supported bends sit later than the fitted population is not resolved by these data. Fifteen of the 19 supported bends rose after the knot and four fell (G3 in GSE314817, G5 in GSE328206, G8 in GSE107038 and G7 in PXD040722).

To test whether the adjustment creates the bend, we refitted the cell without covariates in donors without liver disease. The healthy stratum of GSE61260 comprises 62 donors (38 Normal Control and 24 Healthy Obese) and the diseased stratum 72. Both frozen fits were reproduced exactly before refitting (unadjusted F = 1.2784; adjusted F = 7.9306). The decision rule was fixed in advance. Support for a bend in the healthy stratum would indicate that the adjustment removes confounding, a negative result with a wide interval would be indeterminate, and only an interval that excludes the adjusted post-bend slope would indicate that the adjustment creates the bend. In the healthy stratum, the G6α fit gave F = 5.821 (nominal p = 0.019; permutation p = 0.064), with the knot at 71 years. This is again the grid maximum of that stratum and therefore a lower bound, and the segment slopes were −0.0043 before and +0.0584 after the knot (95% CI +0.0120 to +0.1048). The permutation p does not reach 0.05, so the healthy stratum alone does not support the bend. The third outcome of the rule was not triggered either, because the full-cohort adjusted post-bend slope (+0.0222) lies 1.53 standard errors below the healthy-stratum estimate, well inside its interval. Removing the adjustment made the estimated late-life rise larger rather than smaller (+0.82 z over the 14 years from 71 to 85, compared with +0.31 z under the adjusted slope), the opposite of what an adjustment artefact would produce. This difference is directional rather than established, and knot selection biases the healthy-stratum estimate outward.

Two limitations apply. First, this is a re-specification rather than an independent replication. The 14 donors beyond the knot are all in the healthy stratum, and the same 14 donors determine the full-cohort adjusted post-bend slope, so every late-life claim in the human arm rests on them. Second, the diseased stratum cannot be used as a comparison, because its ages end at 70 years and it contains no donor beyond the knot. In the 38 Normal Control donors alone (ages 19–85, with no donors aged 54–58 or 60–63), the fit gave a knot at 71.8 years, F = 1.987 and permutation p = 0.386, with a post-knot slope of +0.0472 (95% CI −0.0098 to +0.1041) that contains the full-cohort adjusted slope. At n = 38, the power to detect the full-cohort effect is 0.30, and 0.11 for half of it (200 simulations), so this fit is indeterminate under the same rule rather than evidence against the bend (main-text Section 2.9).

#### S1.10 Gene-level results (main-text Section 3.2)

With per-gene Benjamini–Hochberg classification (main-text Section 2.3), the accelerator class was large where the data were strongest and empty elsewhere. In GSE314817, 955 of 20,580 fitted genes were accelerators (888 up, 67 down), which is 41.0% of the 2,332 hinge-significant genes and 9.7% of the 9,814 age-responsive genes. Their knots fell at 18 (334 genes), 21 (463) and 24 (158) months, with none at 12 months, and their median segment slopes rose from +0.0033 per month before the knot to +0.0496 after it, about 15-fold steeper. Age-permuted refits gave a mean of 0.1 accelerators (maximum 5 in 100 permutations), compared with 955 observed, so the class is not an artefact of knot selection in this dataset. The class was enriched for the inflammatory programme (G1, 28 of 196 genes; q = 1.2e-6), oxidative phosphorylation (G3, 26 of 182; q = 1.2e-6), both interferon arms (G6γ, 26 of 183, q = 1.2e-6; G6α, 13 of 88, q = 5.1e-4) and the developmental-methylation gene set (G8, 253 of 4,799; q = 0.021), and 418 of the 955 genes belong to at least one frozen programme. The top-ranked genes included late-accelerating inflammatory genes (for example Il4ra, and Tnfrsf11b, +0.004 to +0.078 per month) and accelerating declines of mitochondrial genes (Uqcrc1, −0.004 to −0.043; Cyc1, −0.005 to −0.046), which suggests that the downward trend of the oxidative-phosphorylation programme also steepens late.

In GSE132040 and GSE61260, the strict accelerator class was empty. GSE132040 resolves almost no per-gene age signal at any standard (64 linear-only genes of 51,125 fitted), and its permutation calibration is unstable (mean 0.8 and maximum 81 under permuted ages). GSE61260 resolves more linear signal (861 linear-only genes of 19,927 fitted), but no per-gene hinge survives correction (zero in all 100 permutations). Strict replication across datasets and species is not possible, because two of the three lists are empty. The nominal echoes of the 955 accelerators were enriched but few. Of 923 fitted genes in GSE132040, 9 were nominal accelerators (0.98% vs. a base rate of 0.26%; p = 5.9e-4; all 9 in the same direction), as were 8 of 767 orthologs in GSE61260 (1.04% vs. 0.50%; p = 0.039; 7 of 8 in the same direction).

On unit-free features, the sets of the two species showed the same trend. The mouse–mouse overlap, comprising genes that are trend accelerators in both mouse datasets in the same direction, was 23 genes, compared with 7.1 expected (0.69 under the linear benchmark). All 23 genes changed in the same direction, with a median relative knot of 0.667 in both datasets. Against a gene-set permutation null that reproduces the estimator, the empirical p was ≤ 0.005 (200 permutations). The hypergeometric value (6.6e-8) does not account for the same-sign geometry of the estimator and is not used. The overlap rests on the uncertified GSE132040 trend list. Because only one mouse dataset is count-certified, the 23-gene overlap has no certified-only counterpart, and the mouse–mouse replication is limited accordingly.

Of the 14,072 ortholog pairs fitted in both species, 17 were trend accelerators in both and 12 agreed in direction, compared with 5.1 expected under no association (linear benchmark, 0.70 overlapping and 0.42 concordant pairs, with 95% ranges of 0–3 and 0–2; main-text Section 2.9). The up arm gave 11 pairs vs. 4.7 expected (permutation p ≤ 0.005, in place of the hypergeometric 0.0043) and the down arm 1 vs. 0.4 (p = 0.32), and direction agreement across the 17 pairs was 70.6%. Both datasets in this comparison are count-certified. Ignoring direction, the 17 pairs vs. 11.8 expected did not reach significance (p = 0.073), so the concordance lies in the direction-matched comparison specified in advance. The 17 overlapping pairs exceeded all 100 replicates of the linear benchmark, and the expected size of the 20-gene intersection was zero, indicating that the cross-species agreement is not explained by linear trends misread as bends in both species. The overlap is, however, no larger than the myeloid content of the two lists predicts. Against gene sets matched to each list in myeloid specificity and expression level by stratified sampling (10,000 permutations), the 17 overlapping pairs lay at the 86.6th percentile of the null (mean 13.17; 95th percentile, 18; p = 0.134). The 12 concordant pairs gave p = 0.062 (mean 7.99; 95th percentile, 12) and the 11 up-arm pairs p = 0.070 (mean 7.36). The median myeloid specificity of the 17 overlapping genes did not differ from that of the trend lists as a whole. With the mouse list restricted to genes supported in GSE328206, the conclusion was unchanged, so the overlap does not depend on genes found only in GSE314817, where age and harvest batch coincide. It arises instead from membership of the myeloid module. The three baselines answer different questions. They are the no-association expectation (11.8 overlapping pairs), the linear benchmark (0.70) and the myeloid-matched null (13.17). They are complementary, because linear trends cannot produce the overlap, whereas two real lists overlap this much through their myeloid content alone. The concordance indicates that both lists favour late-rising myeloid genes. It does not show that the species share an ageing programme beyond that preference. The direction-aware statistics keep a tendency (p ≈ 0.06) that does not reach significance. The memo and null distributions are MYELOID_MATCHED_NULL.md and MYELOID_MATCHED_NULL.tsv.

The shapes were similar. Median relative knots were 0.778 (GSE314817), 0.667 (GSE132040) and 0.694 (GSE61260) across the full trend lists. Median steepening ratios, computed within each dataset’s trend list where the pre-knot segment exceeds the noise floor, were 7.4 (1,806 genes), 12.6 (42) and 6.9 (21). For the 12 core pairs, knot correspondence cannot be tested at this grid resolution (mouse knots centre at 0.778 [0.75, 0.81], and every human knot sits at 0.694, except MVP at 0.559). The agreement rests on direction, with steepening ratios on the same scale where they could be computed (mouse median 8.4 over 10 of 12 pairs; human median 6.0 over 4 pairs).

The fitted shape coordinates of the trend sets are shown in Supplementary Figure S4. The candidate sets were shifted rather than extreme. They knotted one grid position earlier than the median trend gene and steepened more, and both shifts increased with selection stringency. The share knotting at relative knot 0.667 rose from 33.5% of all 3,027 trend genes to 60.0% of the 110 human-pool genes and 75.0% of the 20 intersection genes, and the median steepening ratio rose from 7.4 (1,833 genes with a defined ratio) to 10.4 (86) and 12.6 (13). Because the sets are nested, the knot shift and the steepening shift reflect one selection seen on two features, and both lie well inside the trend-gene cloud. Set-mean trajectories show the same pattern. Averaged over all 2,793 mouse up-accelerators in GSE314817, the curve was nearly flat to 21 months (−0.65 at 6 months to 0.00) and then rose to +0.74 at 27 months, and the 156 down-accelerators mirrored it (+0.05 at 21 months to −0.76 at 27 months). In GSE61260, the 32 human up-accelerators rose late (+0.88 at 76.8 years and +1.52 at 85 years), and the 60 down-accelerators fell steeply at the same ages (+0.44 at 19 years to −1.72 at 85 years). The median knot of the set was 59 years, and the bend depended largely on the oldest donors. Removing the oldest 5 donors left the G6α programme cell supported (F = 6.66; permutation p = 0.020) but kept only 18 of the 92 trend genes, and removing the oldest 10 eliminated the cell (F = 1.04; p = 0.31) and kept 17. The human bend, and the human gene list built on it, therefore rest on the oldest donors of one cohort.

Tier B, the mouse-replicated tier, contains 23 genes, all up (median knot 18 months in GSE314817; full list in Supplementary Note 1), most of them immune-receptor and interferon-related genes. None is concordant between species by construction. Sixteen have a frozen 1:1 human ortholog that was fitted in GSE61260 but is not a trend accelerator there, and seven have no frozen 1:1 human ortholog. Tier B is thus a resource for mouse experiments and makes no claim about human liver, and because it rests on the uncertified GSE132040 trend list, its evidence is weaker than that for Tier A.

Tier C, the anchor-strong tier, contains 304 genes (275 up, 29 down), the strict accelerators in GSE314817 that belong to an enriched programme. Its top-ranked genes (Supplementary Note 1) again include both inflammatory and mitochondrial genes. No human ortholog of a Tier C gene is a trend accelerator (297 fitted but not accelerating, 6 not fitted and 1 without an ortholog), so at strict strength in the anchor dataset there is no cross-species echo, and Tier C is a within-mouse resource.

Across the tiers, the gene-level results mirror the programme results of main-text Section 3.1. The acceleration is overwhelmingly upward (core, 11 of 12 genes; Tier B, 23 of 23; Tier C, 275 of 304), and the upward genes are inflammatory and interferon genes. Every Tier C member of G1 (27 genes) and of the interferon arms (28 genes) is up. The downward minority is concentrated in one programme, with 23 of the 29 down genes in Tier C belonging to oxidative phosphorylation (G3), out of 26 G3 members in the tier. The developmental-methylation gene set (G8) is the largest single membership in Tier C (249 of 304 genes), but G8 is also by far the largest enriched set (4,799 fitted genes), so its prominence partly reflects its size.

From the 339 key genes, the two candidate pools were drawn (mouse, 159; human, 110; 49 in both), and the optimisation axes of Section S3 ranked the genes within each pool. On the human side, 37 genes passed at least two of the three axes (axes A and C together, 31 genes; all three axes, 5; axes A and B, 1). The five genes that passed all three axes, Btk, Nckap1l, Acvrl1, Kcnab2 and Spi1, head the ranking (Table S4). We report this as a ranking rather than a cut-off, because axes A and C are both computed in the discovery dataset, so the most common entry pattern reflects two views of the same data, and only the 13 genes passing axis B have out-of-sample human support. Genes whose human support was a linear effect only (stratum H3, 36 genes) contributed none to the leading ranking, as expected, because two of the human axes require a hinge. The core also did not survive the ranking as a group. Only 2 of its 12 genes (Kcnab2, all three axes; Pycard, axes A and C) appear among the 37, and the others have continuous values just below the thresholds. For example, MVP has a permutation p of 0.0699, a GSE107037 hinge p of 0.1297 in the agreeing direction and a bootstrap stability of 0.67, and these values are reported as borderline (Table S23). On the mouse side, 157 of the 159 pool genes passed at least two of axes E, F and G, which is expected when bends are tested on the dataset that selected them, so these axes do not support a comparison of bend strength between species.

Both out-of-sample axes were then tested against their chance baselines (Section S3), and neither was certified at count level. Axis B gave 13 passes against a null mean of 6.72 (95th percentile, 21.5; maximum, 39; 50 of 250 permutations reached the observed count; empirical p = 0.203). About half of the 13 passes would be expected by chance at this threshold. The null is strongly overdispersed because pass events of co-expressed genes move together under permutation, and failure on axis B at n = 33 is uninformative, because most true bends would not be detectable at that size. Axis F gave 61 passes against a null mean of 22.91 (95th percentile, 88.5; maximum, 129; empirical p = 0.139), above the null mean but within its long tail. This is consistent with the trend-rule calibration, because the trend list of GSE132040 was also not count-certified (null mean 57.1 and maximum 2,993 over 1,000 permutations, against 101 observed; empirical p = 0.104). Both out-of-sample axes thus provide only weak evidence.

#### S1.11 Intervention results (main-text Section 3.4)

We scored the frozen sets in three public intervention datasets that were not used for discovery or screening (main-text Section 2.8) and asked whether lifespan-extending interventions move the scores and whether the declining arm recovers. The analysis was exploratory and post hoc. Its interpretation rules, namely the floor rule, the obligatory composition adjustment and the ITP lifespan classification fixed before scoring, were set before the scores were examined. Full tables are in Section S8 and the arm-level pattern in main-text Figure 5. The largest single fall in the record came from candesartan, a drug that does not extend lifespan, and composition adjustment absorbed it completely. All comparisons in this section are of levels at the sampled ages and do not describe trajectories, and a design with a single time point cannot show whether an intervention moves the bend of the declining arm rather than its level at 20–23 months.

In GSE48333, all 69 animals were 25 months old, so the series has no young control group and no age gap can be computed within it. Lifelong rapamycin from 4 months lowered the myeloid marker score in females (Δ = −0.54) but lowered the intersection-20 score much less (Δ = −0.16; adjusted Δ = +0.29), and in males both scores changed little (+0.20 and +0.14; Table S17). This is the best-powered contrast in the record (21 treated vs. 16 control females), but it was measured on an array platform at an age well beyond the knot, and in females it departs from the coupling line of the 44 late arms. We therefore report it as a partial exception and did not include it in the 44-arm regression, which uses the two RNA-seq series sampled at 20–23 months. In terms of exposure, the score responses in this section were seen for interventions begun in mid-life (12 months) and sampled at 20 months, and for ITP compounds sampled at 22–23 months.

#### S1.12 Prediction detectability (main-text Section 3.5)

The 0.5 reference value was set after the discovery values had been seen, on the coefficient scale on which the ratio is defined. On this scale, the ratio of the composition-adjusted to the unadjusted post-knot slope increment was 0.249 in mouse (bootstrap 95% CI [−0.187, 0.680]) and 0.263 in human ([−0.150, 0.462]) (Table S15). On the F scale of main-text Section 3.3, the same adjustment retained about one third of the unadjusted bend statistic (33% in mouse and 38% in human), which is a different quantity and is reported here so that the two scales are not confused. The reference value was set above both discovery ratios, at one half, as a value that a composition-dominated bend should not exceed in a new cohort. It is a post hoc value, documented before any test, and not part of the prediction. If the gate passes and the ratio interval in a test cohort lies entirely above 0.5, our composition-first interpretation is wrong and the intrinsic component is larger than these data show. If the gate fails, the shared late-life bend does not transfer at the discovery effect size, and a smaller true effect would make failure the expected outcome.

The two parts of the prediction can be tested at the specified cohort size, but the reported ratio cannot. With the discovery effect size, an 80-donor cohort that meets the requirements passes the gate with a probability of 0.78. If the true effect is half the discovery estimate, the power of the gate falls to 0.26, and a gate failure is then expected and uninformative. Extending the simulation across cohort sizes shows where this changes. At half the discovery effect, gate power was 0.695 at N = 300, 0.780 at 320, 0.825 at 340, 0.830 at 350, 0.855 at 360 and 0.900 at 400 (200 replicates per size). Power crosses 0.8 at about N = 330. Linear interpolation between the bracketing sizes gives 329 and a probit fit across the grid 334, and both values lie within the Monte Carlo uncertainty (parametric-bootstrap 95% intervals of about 315 to 345), so we do not report a more precise value. The smallest tested size whose point estimate reaches 0.8 is 340, but the lower 95% bounds at 340 (0.772) and 350 (0.778) are both below 0.8, and the smallest size whose interval excludes power below 0.8 is 360 (lower bound 0.806). The similar estimates at 340 and 350 do not indicate a plateau, because the step between them is 0.13 standard errors of the difference, and a grid of this spacing and replicate number cannot distinguish a plateau from a curve that is still rising. A gate failure at half the effect becomes informative only in a cohort about four times the specified size, so the 80-donor requirement is calibrated to the discovery effect alone.

The ratio cannot be estimated precisely at 80 donors. The event that would decide it, the bootstrap interval of the ratio lying entirely above 0.5, has a probability of only about 0.09 at N = 80 even when the true ratio is 0.6, and this probability reaches 80% only at about N = 800. The difference arises because the gate tests a single large bend against a line, whereas the ratio divides one fitted increment by another and has a wide bootstrap distribution. An 80-donor cohort will therefore almost always leave the reported ratio undecided, and in the near term the prediction can be tested through its gate and its positive arm.

Power for the shape standard. Two-arm intervention studies were simulated with the control arm following the GSE328206 trajectory of the 20-gene score (hinge on age in months; knot 18.6 months). The treated arm had a delayed knot (τ = +3 or +6 months), a flatter post-knot slope (ρ = 0.7 or 0.5) or both, and a null arm in every design estimated the size of the tests (105 design cells × 1,000 trials). In each simulated study, τ and ρ were estimated in one joint fit. The smallest designs with 80% power were six ages × 12 animals per age and arm for τ = +6 months (144 animals; 0.802 [0.776, 0.826]) and five ages × 12 for ρ = 0.5 (120 animals; 0.858 [0.835, 0.878]). A delay of 3 months (at most 0.587 at 288 animals) and ρ = 0.7 (at most 0.754) did not reach 80% anywhere in the grid. For knot location, more ages helped more than more animals per age (six ages × 12, 0.802, against four ages × 24, 0.782). The simulations use the discovery effect sizes, a knot grid that limits the resolution of τ, and no batch, litter or sex structure. Memo and table: TAU_RHO_POWER_SIMULATION.md and .tsv.

### S2. The input resource in brief

The companion harmonised re-analysis assembled a census of the published liver-ageing multi-omics record (66 dataset accessions from 44 studies), froze ten programme definitions before scoring, and scored 37 datasets into 319 programme-by-dataset cells (200 direct, 119 indirect), each a donor- or animal-level age effect with a 95% confidence interval. Direction was called only when an interval excluded zero. The ten programmes are: G1 immune/inflammatory response (claimed up with age); G2 predominance of methylation gains at age-associated sites; G3 oxidative phosphorylation (down); G4 complement and coagulation (up); G5 broad metabolic processes (down); G6 interferon response, scored as type-I (G6α) and type-II (G6γ) arms (up); G7 unfolded-protein response / ER stress (up); G8 methylation gain at developmental genes; G9 Wnt-signalling epigenetic involvement (direction-free). The nuclear-receptor programme (G10) was untestable in the re-analysis. A gene-level pass scored the same definitions per gene in 30 datasets (149,020 gene-by-dataset rows), with cross-species mapping by a frozen strict reciprocal 1:1 ortholog map (68,376 pairs). Separately, 80 extracted literature claims were adjudicated against the scored cells of their own datasets: 12 reproduced, 1 not reproduced, 14 indeterminate and 53 untestable, mostly for structural reasons. The full claim map is part of the companion harmonised re-analysis. A correction layer of December 3, 2026 (identifier re-mapping for two proteome datasets whose cells had measured zero set proteins) is applied throughout. It changed the oxidative-phosphorylation tally and no verdict. Sample cards for every dataset (species, layer, platform, age encoding and pre-stated subsets) accompany the companion harmonised re-analysis. The datasets cited here are GSE314817, GSE132040, GSE328206, GSE61260, GSE107037, GSE107038, GSE61258, GSE48325, GSE223748, GSE210077, GTEx v8, GSE149590 (Tabula Muris Senis droplet), GSE243092 (baboon), PXD009160, PXD040722, PXD066108 [64], GSE185477, GSE131754, GSE48333 and GSE292884. GSE3150 (Ames dwarf [53]) and GSE207865 (early rapamycin [54]) entered only the trajectory probes (main-text Section 2.9; Figure S2). GSE152738 [65] was excluded for want of continuous ages, and GSE327303 entered only the replication attempt of main-text Section 2.9.

### **S3. Optimisation axes and their chance baselines**

Each pool gene was scored on three bend axes per species, computed with the frozen hinge machinery of Section 2.3 on the frozen loaders' matrices (permutation p = (1 + #{F_perm ≥ F_obs})/(1 + N), ages permuted with covariates fixed and the best knot recomputed per permutation; bootstrap resamples donors or animals with replacement on the observed knot grid, a resample counting when the hinge beats the line at nominal p < 0.05 with the post-knot slope in the required direction). Human axes, per gene on its human ortholog: A, bend credibility in GSE61260 (1,000-permutation p of the hinge F; threshold p ≤ 0.05); B, bend echo in GSE107037 (new hinge fits in the second exact-age human dataset; threshold nominal p < 0.05 with the post-knot slope sign equal to the mouse gene's direction; not computable for RUNX1, absent from that dataset's frozen matrix); C, bend stability in GSE61260 (200 donor bootstraps; threshold: mouse-direction stability of at least 0.80). The mouse support score served as a ranking prior only. Mouse axes, parallel: E, bend credibility in GSE314817 (permutation p ≤ 0.05); F, bend strength in GSE132040 (saved hinge nominal p < 0.05); G, bend stability in GSE314817 (200 animal bootstraps; threshold 0.80); a proteome bend-concordance annotation served as a prior only. Genes were ranked by the number of axes passed, and the leading ranking is the set passing at least two of the three axes. These thresholds and the two-of-three rule were fixed after the optimisation results were seen (December 3, 2026) and are recorded as post hoc in the Supplement (Section S10). Axis values are reported as continuous numbers throughout, never as pass/fail alone.

Two axes are out-of-sample (B against the human pool, F against the mouse pool). The other four are computed on the discovery datasets and measure internal robustness and not replication, a distinction the text keeps wherever the axes are used. After the rankings, the two out-of-sample axes were themselves tested against chance baselines: 250 age permutations per axis, each scored under the axis's own pass rule, giving a null distribution for the pass count (Supplement, Section S10).

### **S4. Candidate pools: construction in full**

Two candidate pools were then drawn from the 339 key genes, one per species, for the optimisation and composition analyses. Both definitions are recorded with their full provenance in the Supplement (Section S10), because neither count reconciles with the trend lists without it. The mouse pool (159 genes) is the set of key genes with a mouse support score of at least 5 of 6 mouse-only evidence items (a strict-pass accelerator call in GSE314817; a trend-accelerator call in each mouse dataset; a tier-level cell-type echo in GSE328206; a mouse proteome echo; enriched-programme membership): 157 genes score 5 and 2 score 6. Derivation is mouse-first by design, so human data filter candidates but never discover them. The human pool (110 genes) is the set of key genes with at least one grade of human data support for their frozen 1:1 ortholog, H1, the ortholog is a trend accelerator in GSE61260 in the same direction (12 genes); H2, its saved GSE61260 hinge fit is nominally significant and bends into the key direction late, the pre-knot sign unconstrained (62); H3, it has a same-direction linear age effect at nominal p < 0.05 in GSE61260 or GSE107037 (36); H4, a same-direction nominal association in GTEx liver, contributed no gene (all 124 nominally significant GTEx effects among key-gene orthologs here are opposite-direction, the documented GTEx behaviour in this resource). The human pool is not the 92-gene trend list of Section 2.4. The 92 genes are a discovery list inside GSE61260, whereas the 110 are a human-evidence gate over the mouse-derived key-gene universe. The Supplement (Section S10) works one gene, SLAMF8, through both definitions. The pools share 49 genes. They are candidate resources, published in full with continuous per-gene metrics (Supplement, Table S22). Pool membership, and any ranking within a pool, is not a finding on its own.

### S5. The composition test

The composition test (main-text Sections 2.6 and 3.3) follows the composition rules fixed on 3 December 2026 and deposited with the analysis record. The rules define the verdict, the marker panels, the confidence-interval criterion for within-cell wording and the three-way myeloid classification. They were fixed after the exploratory composition results had been seen. The mouse panel has 12 genes (Clec4f, Timd4, Vsig4, Adgre1, Cd68, Csf1r, Mertk, Cd163, Marco, Lyz2, Cd14 and Itgam) and the human panel 11 (CLEC4F, TIMD4, VSIG4, CD68, CD163, MARCO, CSF1R, CD14, LYZ, MERTK and SIGLEC1).

The rules document originally stated that a marker score understates true composition change, so that a bend surviving adjustment would set a lower bound on the composition explanation. We no longer use this bound. The marker genes are not age-invariant within Kupffer cells: 8 of the 12 show nominal within-Kupffer age trends, and the marker score falls within Kupffer cells (−0.217 per rank; p = 2.6e-4) while rising in whole liver (+0.260; p = 0.0021). The covariate therefore captures within-cell state change together with cell number, and adjusted residues neither bound nor measure the intrinsic component in either direction.

The verdict classes are intrinsic (both lines positive), composition (both lines negative, with at least 50% attenuation of F), mixed (the lines disagree) and indeterminate (the unadjusted bend is not nominally significant, a fit failed, or both lines are negative with less than 50% attenuation). The human arm (GSE61260) is used as corroboration only and never enters a verdict. ‘Recruited’ refers to the annotated non-resident myeloid population and does not imply a particular origin. We tabulate two versions of the test. In the pre-specified version, line 1 is evaluated in Kupffer cells. Under the carrier rule, it is evaluated in each gene’s carrier compartment, the compartment with the highest mean expression in GSE328206 (Section S11). The main text reports the carrier version (23 composition, 8 mixed, 0 intrinsic and 1 indeterminate of 32 genes), and the Kupffer version gives 21, 9, 1 and 1. Seven genes change verdict between the two, all of them with carrier compartments other than Kupffer cells (Tables S11, S14 and S16; main-text Figure 3).

The bulk covariate is a marker score. In GSE328206 it correlates with the counted myeloid fraction across 40 animals (r = 0.890 [0.801, 0.941]; Kupffer fraction, r = 0.878; non-resident fraction, r = 0.725), so we interpret it as total myeloid content with greater weight on Kupffer cells (main-text Section 2.9; Table S6; Figure S1). The verdicts rest on this single dataset. Replication attempts in GSE327303 and in the Tabula Muris Senis droplet liver data could not test them (main-text Section 2.9), and a human test in GSE210077, run under rules fixed before scoring, could not be run because the whole-liver score did not rise with age in that cohort. Two further analyses address the verdicts as a set, namely an equivalence-testing version of the within-carrier line (Table S5) and a probability sample of 30 genes from the trend set (main-text Section 2.9).

**Segmented decomposition.** To ask whether within-compartment change and composition change occur in sequence, the counterfactual decomposition was repeated separately for the segment before the knot (age-group ranks 1–3) and the segment after it (ranks 3–5), with the knot group as the reference for the later segment, 2,000 age-stratified bootstraps and differences between segments computed within the same replicates. The decision rule was fixed before the run. An arm was to be considered to follow a within-first, composition-later order only if its pre-knot change was mainly within compartments and its composition share increased after the knot with a 95% interval excluding zero. For the intersection-20 score, the total change before the knot was close to zero (−0.079, with an interval including zero), so pre-knot shares are undefined. After the knot, the composition term accounted for 86.4% of the rise and the within-compartment term for 23.1%, in line with the hinge-increment estimate of 24.8% (main-text Section 3.3). The full-span within-compartment share of 11.8% is lower because it includes the flat pre-knot segment. For the declining arm, the within-compartment share before the knot was 98.4%, although the total pre-knot change was not significant, and the composition share after the knot was 48.8%. The increase between segments was +47.0 percentage points (paired 95% interval −90.0 to +336.7), so the order was consistent in direction but not established. Cell composition moved only after the knot. The hepatocyte share changed by −0.014 before the knot (not significant) and by −0.291 after it, and the myeloid share was flat before the knot and rose after it. Per-segment estimates are deposited with the analysis record (REVIEW_C3_SEGMENTED).

**Positive-control calibration of line 1.** An intrinsic verdict requires two conditions, a positive within-Kupffer slope in GSE328206 (line 1) and a bulk hinge in GSE314817 that survives adjustment (line 2). The positive control calibrates line 1 only. We added within-Kupffer age slopes of known size to genes in the GSE328206 pseudobulk and recorded how often line 1 was positive. At zero slope, line 1 was positive in 3.4% of cases, close to the nominal level. Detection reached 50% at a slope of 0.050 and 80% at 0.083 logCPM per age-group rank, and slopes of 0.18–0.30, the size of the within-compartment decline of the declining arm, were detected in at least 99% of cases. Of the 32 judged genes, 27 lie below the 80% detection threshold, in a range where slopes of 0.03–0.08 are detected only partly and slopes below 0.03 are not detected. Of the five genes above the threshold, four triggered line 1 as expected, and the fifth, Pycard (p = 0.055), narrowly missed it, in line with the curve. Only 4 of the 32 genes passed line 2 (Hp, Msr1, Adhfe1 and Bace2), so the other 28 could not have received an intrinsic verdict whatever their line-1 result. Under Kupffer judging, Adhfe1 was the one intrinsic verdict, and the other three genes that passed line 2 had within-Kupffer slopes of +0.028, −0.014 and −0.104, at least threefold below the 80% detection threshold in the tested direction, so their verdicts do not reflect a large slope that was missed. The exception is Hp, whose within-Kupffer slope has a standard error of 0.073, so a moderate within-cell component cannot be excluded for this gene. The same test applied in hepatocytes calibrates the within-cell test in the compartment where the declining arm changes, but it does not affect any verdict, because line 1 is read in Kupffer cells. In summary, at n = 40 the intrinsic verdict is underpowered for within-Kupffer slopes below about 0.08 logCPM per rank, and slopes below about 0.05 are mostly missed. The absence of intrinsic verdicts therefore excludes large but not small within-cell components, and for the genes that passed line 2 the count is robust. The calibration memo and detection-curve table are deposited with the analysis record (POSITIVE_CONTROL_VERDICT_CALIBRATION).

**Published liver signatures.** The full-span and segmented decompositions were repeated, with the decision rule of the main analysis, on the four liver lists of the 2026 study (Supplementary Table 2 of Tyshkovskiy et al. [4]; age-up, 601 genes; age-down, 671; lifespan-up, 397; lifespan-down, 398; 381–629 of them present in GSE328206). Over the full span, the within-compartment shares were 45.7% [35.5, 55.5], 43.3% [6.9, 63.7], 88.2% [−90.9, 257.6] and 50.4% [−14.5, 81.2], and the lifespan-up list showed no detectable change (+0.040 [−0.031, +0.107] per rank). In the segmented decomposition, the post-knot within-compartment share of the age-up list was 27.5% [13.9, 37.0] against 79.1% [57.2, 116.5] before the knot, and the between-segment difference in composition share was +0.61 [0.31, 1.01] for the age-up, +1.10 [0.21, 6.75] for the age-down, +0.31 [0.03, 0.70] for the lifespan-up and +0.93 [−1.58, 5.66] for the lifespan-down list. The post-knot rise of the lifespan-up list lay 96.6% [76.9, 106.0] within compartments. In GSE292884, the lists were scored with the coupling coefficient estimated in pooled young and old controls (a) and in old controls only (b). Because the lists derive in part from the same animals, this part is descriptive. The published clocks of that study were not used, because their gene weights are not available in tabular form. Memo and tables: TYSHKOVSKIY_STANDARD_READOUT.md with the PARTA and PARTB tables.

**Line-2 replacement.** Because the bulk line of every verdict comes from GSE314817, where age and harvest batch coincide, line 2 was replaced by the classification from line 1 and the direct decomposition in GSE328206. This was possible for the 21 genes with a per-gene decomposition (the intersection-20 and Adhfe1), and the 11 other core genes were left unclassified. Compared with Kupffer judging, the tally went from 16 composition, 4 mixed, 1 intrinsic and 0 indeterminate to 16, 3, 0 and 2. Adhfe1 lost its intrinsic verdict (within-compartment term +0.047 [−0.104, +0.207]; share 0.132), consistent with its ambient-RNA explanation. Msr1 became composition, and Actn1 and Hp became indeterminate because their whole-liver change in GSE328206 was not significant (Hp, +0.093 [−0.073, +0.264]). A replacement by GSE132040 would have required new per-gene adjusted fits in a dataset whose trend list is not count-certified, and was not done. Memo and table: LINE2_REPLACEMENT_SENSITIVITY.md and .tsv.

**Sex calls and per-sex description.** Sex was called for each of the 40 animals of GSE328206 from its own pseudobulk, from Xist and the summed CPM of Ddx3y, Kdm5d, Eif2s3y and Uty, with thresholds fixed before calling. The two groups were separated by gaps of about 700-fold and 450-fold, no animal was ambiguous, and every age group contained four males and four females, as in the deposited design. The per-sex trajectories are descriptive (four animals per sex and group), and the pooled decomposition is unchanged. Tables: SEX_CALLS_GSE328206.tsv and PER_SEX_DESCRIPTIVES.tsv, with PER_SEX_DESCRIPTIVES.md.

**Human single-nucleus sensitivities and ambient RNA.** All frozen sensitivity analyses of the GSE210077 within-cell test are tabulated as numbers (HUMAN_SENSITIVITY_TABLE.tsv, with the gate-by-label cross-tabulation in HUMAN_SENSITIVITY_CROSSTAB.tsv). Across all analyses and compartments, every slope was at or below zero, the one exception being the gate-defined non-resident compartment in one analysis (+0.009; p = 0.861). No sensitivity analysis produced a rise in any compartment. Some cells of the full cross-tabulation cannot be recovered from the stored tables, and are marked as such. Ambient RNA was quantified from ALB, APOA1 and HP in the Kupffer pseudobulk (ALB median 7.74 logCPM [4.15, 9.21], about 1.1 below whole liver). In the 35 donors with an ambient index, adjusting for it moved the within-Kupffer slope of the 20-gene score from −0.050 [−0.118, +0.019] to −0.040 [−0.108, +0.028] per band, and the score–Kupffer-share coupling from +0.832 [0.690, 0.912] to +0.815 [0.659, 0.904] (HUMAN_AMBIENT_QUANTIFICATION.md and .tsv).

### **S6. Supporting and boundary analyses**

Four analyses from the same frozen outputs frame the main line. Each is described here in full and reported in Section S7. (i) Programme co-movement: pairwise Spearman correlations of direct-cell effects across datasets, within strata (all datasets; by layer; by species), Benjamini–Hochberg across the 45 pairs per stratum, with a direction-aligned sensitivity. (ii) Cell-type localisation: in the mouse single-nucleus dataset GSE328206 (295,364 nuclei, 40 animals, author cell-type annotations), per-animal-by-cell-type pseudobulk scores were computed with the frozen definitions and the identical ordinal estimator as the whole-liver cells. The human single-nucleus dataset could not be localised, because only raw unannotated matrices are on record. (iii) The pooled linear backbone: random-effects (REML) meta-analysis of the direct cells within homogeneous estimand classes (slope per standard deviation of age, ordinal trend, Hedges g, logit methylation-gain fraction, log odds ratio), never mixed, with one primary pool per programme designated in advance (the slope class where it exists); gene-level pooling for rows with at least three dataset effects. (iv) Boundary analyses: slope-level cross-species concordance of per-gene effects (median aggregate per species; the analysis whose weakness motivates the trend framing); dataset-level (ecological) coupling of methylation-side to expression-side per-gene effects; methylation-layer trajectory shapes (the four array datasets carrying the G8 promoter score); moderator meta-regression on the slope-class cells; and a ratio/contrast test, reported in the Supplement (it does not outperform its components in this resource).

### S7. Organisation and boundaries: the supporting analyses in full

This section gives in full the supporting and boundary analyses described in Section S6. Its interpretation is taken up in the Discussion of the main text (Section 4).

Co-movement. The programmes whose trajectories bend are not independent objects. Across datasets, the inflammatory programme and the two interferon arms move together almost as one quantity (G6α ~ G6γ: Spearman ρ = +0.99 [+0.97, +1.00], n = 18 datasets; G1 ~ G6γ: +0.94; G1 ~ G6α: +0.92), with complement/coagulation attached (G1 ~ G4: +0.71 [+0.41, +0.87], n = 22). In the all-datasets stratum, 12 of 45 programme pairs survive Benjamini–Hochberg correction (Table S24), and the module reappears in the expression-only and mouse-only strata. The two declining programmes co-move with each other (direction-aligned G3 ~ G5: ρ = +0.50) and against the inflammatory module (aligned G5 ~ G4: −0.67; G5 ~ G6α: −0.59; G5 ~ G6γ: −0.58). The negative correlations cannot be manufactured by shared dataset informativeness, though the positive ones partly can.

Localisation. In the mouse single-nucleus dataset, the inflammatory programme's rise is ubiquitous and compositional at once: G1 rises within all eight annotated cell types (per-age-rank effects from +0.080 in cholangiocytes to +0.129 in non-resident myeloid cells, all Benjamini–Hochberg q < 0.01). This ubiquity suggests a systemic or ambient component rather than eight separate cell-intrinsic programmes. Meanwhile, the immune compartments themselves expand (Kupffer cell fraction +0.0217 per rank [+0.0123, +0.0312]; T/ILC +0.0200; non-resident myeloid +0.0181; B cells +0.0113) and the hepatocyte fraction falls (−0.079 [−0.106, −0.053] per rank). The interferon programmes are hepatocyte-led (G6α +0.202 [+0.104, +0.300] per rank in hepatocytes; G6γ +0.182 [+0.095, +0.269]) with Kupffer cells flat, the within-cell signal is not an infiltration artefact for the interferon arms. The oxidative-phosphorylation decline localises nowhere cleanly (hepatocyte −0.106 [−0.215, +0.003] per rank; nominal p = 0.056, q = 0.287). The candidate down-arm is a different object from the G3 programme score, and it does localise. Its 22-gene score falls within hepatocytes at −0.205 per rank [−0.323, −0.087] (p = 0.0011), so the decline that the interventions fail to move is a within-hepatocyte decline (Section 3.4). A zonation sensitivity analysis tests the remaining mix explanation (Section S7): adjusting that within-hepatocyte slope for the zonation index, the pericentral minus periportal panel score, both panels measured in the same hepatocyte pseudobulk, retains 94.8% of it (−0.194 per rank, p = 0.0017), so the decline is not a shift in the hepatocyte pool's zonation mix. Adjusting for the two panel scores directly absorbs more of it (22.8% retained, not significant), but both panels also decline within hepatocytes with age, so that absorption reflects shared signal rather than composition.

The linear backbone. The shape results sit on the companion harmonised re-analysis's pooled linear estimates, reported in full in Supplement Table S25. Random-effects pooling within estimand classes confirms inflammation (G1), interferon-γ (G6γ), oxidative-phosphorylation decline at the boundary (G3), developmental methylation gain (G8) and Wnt involvement (G9 pooled log odds ratio +2.19 [+1.80, +2.65], k = 9, p ≤ 0.001). Five tally-supported programmes (G2, G4, G5, G6α, G7) remain unresolved once heterogeneity is priced in. The moderator analysis adds one systematic effect. Human cells sit lower than mouse cells (Supplement, Table S26 and its note), which also appears as interferon slopes that shrink with dataset age span, because the long-span datasets are the human ones. The GTEx inflammatory cell (signed z = −2.98) remains the record's single opposite G1 cell. Its indicator survives adjustment for species, estimand class and size (Supplement, Table S26 note) but is fully aliased with that dataset's unique features.

The cautionary comparison. At the level of raw per-gene effects, human and mouse agree weakly, with ρ = +0.18 [+0.13, +0.23] over 1,583 programme–gene rows (programme-level detail: Table S27), with sign concordance 0.50, at chance, and a mean-aggregate sensitivity weaker still (ρ = +0.02), because a few datasets have effect scales orders of magnitude larger than the rest. Only inflammation (q = 0.044) and broad metabolic (q = 0.015) survive correction per programme, and complement/coagulation is, if anything, anti-concordant (ρ = −0.08). Genes certified multi-supported are predominantly mouse-certified (the mouse aggregate sits in the claimed direction in 0.84 of 887 rows, the human aggregate in 0.57).

The methylation boundary. The methylation layer does not join the expression story, in shape or in coupling. Its trajectory fits exist for only four array datasets (the G8 promoter score is the only programme the layer contains), and they do not share a shape. The mouse pan-mammalian array (GSE223748, n = 613) steepens 3.4-fold after a knot at 12 months (+3.10e-04 → +1.07e-03 per month; F = 20.41; permutation p ≤ 0.001). The human Bacalini methylation arm (GSE107038, n = 40) rises to a knot at 77 years and then declines (+1.36e-04 → −4.45e-04 per year; F = 10.76; permutation p = 0.006), a late peak that rests on the oldest 9 donors. The other two human sets do not bend (GSE61258 [30]: linear slope +1.50e-04 per year, hinge F = 0.24, p = 0.624; GSE48325 [63] normal subgroup: F = 3.35, p = 0.087). At dataset level (an ecological comparison; no donor is shared between the sides), promoter-methylation age effects do not track expression age effects in any stratum (Table S28) (G8 slope against expression: ρ = −0.06 [−0.16, +0.03], n = 414 genes; methylation-gain fraction: ρ = +0.02, n = 1,098). The frozen 16-gene developmental panel shows this gene by gene, with a methylation-gain fraction of 1.00 for all 16 genes and positive aggregate promoter slopes for all 13 panel genes with a measurable slope, yet only 2 of the 16 have any measurable expression effect at all, both near zero (ANK1 +0.009; CTNND2 +0.001).

### S8. The intervention-response analysis

This section gives the full intervention-response analysis of main-text Sections 2.8 and 3.4, which is post hoc. The scores are the frozen scores of the main text, computed in three public datasets that were not used for discovery or screening. The lifespan classification of the ITP compounds was fixed before scoring. In females, the extending arms are rapamycin plus acarbose, middle-start rapamycin plus acarbose, late-start rapamycin and captopril, the detrimental arm is minocycline, and all other arms are neutral (the full classification is deposited with the analysis record). Class means weight arms equally rather than by size, so the single n = 7 arm (canagliflozin) counts once, like each n = 3 arm.

The young and pre-knot arms of GSE131754 (the 8-month arms, the 5-month genetic models and methionine restriction at 14 months) cannot show reversal and are not tabulated here. Their values are in the deposited effect table. When the 8-month arms were scored directly (main-text Section 2.9), the compounds moved the up-score in the ageing direction, so these arms are uninformative as reversal tests but not inert. Three checks were run after the intervention results had been seen and before the text was written, and they are recorded in the dated checks record (PREFREEZE_CHECKS_2026-12-03). Check 1 examined the residual of candesartan after adjustment (Table S19), check 2 the sex composition and per-sex bends of the discovery cohort (Table S20), and check 3 the robustness of the specificity ordering (Table S18). Permutation of class labels (10,000 labellings) gave D = 0.940 (p = 0.0019) for the separation between extending and detrimental arms, whereas the strict three-class ordering occurred in 25.3% of labellings and is reported only descriptively.

### **S9. Gene-level fits and the trend rule: dataset detail, calibration and concordance**

Dataset detail for Section 2.3. GSE314817 (mouse bulk RNA-seq; n = 101; ages 6, 12, 18, 21, 24 and 27 months), GSE132040 (mouse bulk RNA-seq, Tabula Muris Senis; n = 55; ages 1–27 months) and GSE61260 (human bulk RNA; n = 134; ages 19–85 years; disease-status adjusted). The linear effect implied by these fits reproduces the saved gene-pass per-gene effects to a maximum |Δ| of 5.58e-14 across the three datasets, so the fits run on exactly the frozen inputs. A 100-permutation age-shuffle calibration accompanied each dataset (a calibration of the accelerator count that was not part of classification).

Noise floors for Section 2.4. The steepening ratio's pre-knot noise floor, the median absolute pre-knot slope among fitted genes with hinge p > 0.5, is 0.00227 (GSE314817), 0.00166 (GSE132040) and 0.00259 (GSE61260) per age unit.

Calibration for Section 2.4. The identical rule was applied to age-permuted refits (1,000 permutations per dataset, ages permuted, covariates fixed, same knot grid), giving a null distribution for each dataset's trend-accelerator count. A dataset's list is called count-certified when its observed count is extreme against that null, the empirical p (one plus the number of permuted counts at or above the observed, over one plus the number of permutations) at or below 0.05, and the false-positive content is reported either way (mean-based: null mean divided by observed count; the null's 95th percentile gives the corresponding upper share).

The mouse set is the union of trend accelerators over the two mouse datasets, and the human set is the GSE61260 trend list. Cross-dataset concordance is tested on the stated universes, genes fitted in both mouse datasets (19,469), and frozen 1:1 ortholog pairs fitted on both sides (14,072), by hypergeometric tests against the list sizes, with direction-matched overlap as the primary comparison (the comparison the trend framing pre-specifies) and the direction-ignoring overlap reported alongside. Shape similarity is summarised by the per-species distributions of relative knots and steepening ratios.

### S10. Candidate pools: provenance, axes and chance baselines

This section records how the candidate pools of main-text Section 2.5 were derived, how the optimisation axes of Section S3 were defined and thresholded, and what their chance baselines say. The pool definitions were fixed during the December 3, 2026 list-building. The axis thresholds, the two-of-three ranking rule and every interpretation in this section were settled after the optimisation results were seen (post hoc), and are recorded as such in the dated rules-and-provenance record (optimisation/RULES_AND_PROVENANCE_2026-12-03).

**The 339 key genes** are the universe both pools are drawn from: the shape-consistency core (12 pairs: mouse trend accelerators whose frozen 1:1 human ortholog is a trend accelerator in GSE61260 in the same direction; 11 up, 1 down), the mouse-replicated tier (23 genes: trend accelerators in both mouse datasets, same direction, excluding the core; all up), and the anchor-strong tier (304 genes: Benjamini–Hochberg accelerators in GSE314817 carrying at least one membership in an enriched frozen programme, excluding the first two tiers).

**Mouse pool (159).** Key genes with a mouse support score of at least 5 of 6 mouse-only evidence items (strict-pass accelerator in GSE314817; trend accelerator in GSE314817; trend accelerator in GSE132040; tier-level cell-type echo in GSE328206; mouse proteome echo; enriched-programme membership): 157 genes score 5, and 2 (Abr, Ly9) score 6. Derivation is mouse-first by design, and human data only filter.

**Human pool (110), and why it is not the 92.** Key genes whose frozen 1:1 human ortholog has at least one grade of human data support: H1, the ortholog is a trend accelerator in GSE61260 in the same direction (12 genes); H2, the ortholog's saved GSE61260 hinge fit has nominal p < 0.05 and bends into the key direction late, with the pre-knot sign unconstrained (62); H3, the ortholog has a same-direction linear age effect at nominal p < 0.05 in GSE61260 or GSE107037 (36); H4, a same-direction nominal association in GTEx liver (0, all 124 nominally significant GTEx effects among key-gene orthologs in this resource are opposite-direction). The 110 is therefore the human-evidence-gated subset of the 339 key genes. It is not the manuscript's 92: the 92 are the genes passing the full trend rule inside GSE61260 alone, a per-dataset discovery list. The two numbers answer different questions, and the Methods define both so the counts reconcile. The two pools share 49 genes.

**Worked example, SLAMF8 / Slamf8.** Mouse side: Slamf8 is in the mouse-replicated tier (trend accelerator in both mouse datasets), direction up, mouse support score 5. In GSE61260, SLAMF8 was fitted (n = 134; saved hinge nominal p = 0.0142) but was not called a trend accelerator there, because its segment slopes are −0.01326 before the knot and +0.01871 after, of opposite sign, which fails the trend rule's same-sign steepening condition (its Benjamini–Hochberg shape class in that table is 'no age signal'; hinge q = 0.367). It is not one of the 92. Its only level of human support is H2, meaning that the saved hinge fit is nominally significant with the post-knot segment steeper and in the key direction, the pre-knot sign left free. SLAMF8 therefore enters the 110 through its tier membership plus H2 support, never through the 92-gene trend list. Its optimisation axes are A permutation p = 0.0370, B hinge p = 0.1337, C stability 0.83, two of three, placing it in the 37-gene ranking.

**Axes and the ranking rule.** Human axes (per gene, on its human ortholog): A, GSE61260 hinge permutation p (1,000 permutations; pass at p ≤ 0.05; 58 of 110 pass); B, new GSE107037 hinge fits (pass at nominal p < 0.05 with the post-knot slope in the mouse gene's direction; 13 of 110; not computable for RUNX1, absent from that dataset's frozen matrix); C, GSE61260 bootstrap stability (200 donor resamples; pass at mouse-direction stability ≥ 0.80; 36 of 110). Mouse axes: E, GSE314817 permutation p ≤ 0.05 (159 of 159, non-discriminating by construction, since the pool was selected on this dataset's hinge evidence; E certifies, it does not cut); F, saved GSE132040 hinge nominal p < 0.05 (61 of 159); G, GSE314817 bootstrap stability ≥ 0.80 (156 of 159). The leading ranking is the set passing at least two of the three axes: 37 human genes (entry patterns: A+C 31, A+B+C 5, A+B 1; the five triple-axis genes are Btk, Nckap1l, Acvrl1, Kcnab2, Spi1) and 157 mouse genes (entry patterns: E+G 96, E+F+G 60, E+F 1). The rankings are reported as rankings and are not used as cut-offs. Axes A, C, E and G are computed on the discovery datasets and measure internal robustness rather than replication. Only B and F are out-of-sample. Continuous axis values are reported for every gene (Tables S4, S22 and S23), never as pass/fail alone. Mvp/MVP, for example, sits at A permutation p = 0.0699, B hinge p = 0.1297 with the direction agreeing and C stability 0.67, borderline on every axis, and is reported as such. As a negative control, the H3 stratum (linear-only human support) contributes 0 of its 36 genes to the leading ranking, with axis C passing 0 of 36. Genes whose human evidence was a linear effect only have no stable human bend for the axes to find.

**Chance baselines for the out-of-sample axes** (250 age permutations each, frozen hinge framework, each axis scored under its own pass rule; per-permutation counts in the baselines file). Axis B: 13 observed passes against a null of mean 6.72, SD 7.41, median 4, 95th percentile 21.5, maximum 39. Of 250 permutations, 50 reached the observed count (empirical p = 0.203). Roughly half of the 13 passes are the expected chance content at this threshold (the naive independence expectation, 110 × 0.05 = 5.5 before the direction factor, is superseded by the permutation number). The count does not clear the null's upper tail, because pass events across co-expressed genes move together under permutation. Axis B therefore certifies neither the set at count level nor any individual gene. It is weak positive evidence for the genes passing it, and failing it at n = 33 is not evidence against a gene. Axis F: 61 observed passes against a null of mean 22.91, SD 29.74, median 8, 95th percentile 88.5, maximum 129. Of 250 permutations, 34 reached the observed count (empirical p = 0.139), so the count is above the null mean but inside its heavy tail, and it is not certified. For comparison, the set-level calibration of GSE132040's trend list (101 observed accelerators; 1,000-permutation null mean 57.1, maximum 2,993; empirical p = 0.104) also failed count certification, on its own terms. Both facts travel together wherever axis F or the GSE132040 list is used.

### S11. Carrier-compartment re-judging and equivalence testing of the composition verdicts

This section gives the carrier-compartment re-judging of the 32 composition verdicts (Table S10) and their equivalence-testing sensitivity (Table S5). The methods, and the other sensitivity and calibration analyses of this study, are described in main-text Sections 2.6 and 2.9.

### S12. The ratio/contrast test (a negative result)

A device borrowed from a recent immune-ageing study, combining two opposing states into one ratio so that shared noise cancels, was tested on this resource and does not transfer. At dataset level (slope class, complete-module units), the inflammatory-minus-metabolic contrast pools to +0.079 [-0.033, +0.192] (k = 6, I² = 0.86), weaker than inflammation alone on the same units (+0.141 [+0.048, +0.234]), with sign concordance 4 of 6 for the contrast against 6 of 6 for its components. At animal level in the one dataset with saved per-animal scores (GSE328206, n = 40), the contrast's correlation with age rank (ρ = +0.29) is below the inflammatory module's (ρ = +0.64) and below G1 alone (ρ = +0.73), and the bootstrap difference against the inflammatory module is Δρ = -0.343 [-0.579, -0.128]. The literal log-ratio is not computable at either level, because the module scores are signed quantities rather than strictly positive fractions, and nothing was shifted or transformed to force it. The device fails here for a structural reason. Its source application combines within-sample paired cell fractions, whereas here the arms are cross-dataset slope estimates, so differencing imports the weaker arm's noise instead of cancelling shared noise. The contrast is not used anywhere in the main text.

### S13. Analysis inventory

Every analysis in the main text and this supplement, with its saved output: programme trajectory shapes (88 cells, 16 datasets), shape-fit table and results file, pass 2, analysis 7; merged relative-age fits, figure scripts and captions in the figures folder; per-gene trajectory fits (three datasets), gene-trajectory results file, per-dataset fit tables and summary files; trend-rule sets, calibration and concordance, unit-free results file, set files (mouse set 3,027 genes; human set 92 genes), calibration files and the numbers file; key-gene tiers, key-gene table (339 genes) and summary; co-movement, analysis 2 results and pair table; cross-species slope concordance, analysis 3 results and tables; methylation–expression coupling, analysis 4 results and tables; pooled synthesis, pass 2, analysis 1 (group and gene pool tables); moderators, pass 2, analysis 5; cell-type localisation, pass 2, analysis 6; ratio/contrast test, ratio-test results and pool tables; methylation trajectory shapes, methylation figure and cell table in the figures folder; optimisation rankings, axes and chance baselines, optimisation memo, ranked pool tables, baselines file with per-permutation null distributions, and the rules-and-provenance record of December 3, 2026; composition test, composition memos (v1 and v2), verdict tables, within-cell-type and confidence-interval tables, set-level adjustment tables, the frozen composition rules of December 3, 2026, and the continuous-metrics master table (269 pool genes). The intervention-response analysis (main-text Sections 2.8 and 3.4) is saved as its own memo with per-sample scores, per-dataset effect tables, cohort-matched contrasts, specificity and direction-aware overlap tables, per-gene tables for the 32 judged genes, and the dated checks record (December 3, 2026) that fixed its wording. Added on 5 December 2026: the marker-score calibration against counted myeloid fractions (per-animal table, Table S6; Figure S1); the gate-power crossing check (main-text Section 2.9; B18_gate_crossing_2026-12-04.json); the Normal Control refit of GSE61260 with its power simulation; and the two replication attempts for the composition test, in GSE327303 and in the Tabula Muris Senis droplet liver, GSE149590, each run under rules frozen before scoring (replication_rules_GSE327303_TMS_2026-12-05.md and its addendum) and each saved with its identifiability tables. The frozen resource beneath all of these (combined pathway matrix, 319 cells; gene-level pass, 149,020 rows) is the companion harmonised re-analysis's output, unmodified except by its own stated correction layer.

### S14. Per-dataset rule output and the per-gene verdict table

Tables S8 and S11 stood in the main text of earlier drafts and are reproduced here in full, and the findings they display are stated in Sections 3.2 and 3.3.

**Supplementary Note 1.** Key-gene tiers B and C (the shape-consistency core is Table S3; the full 339-gene table is the saved key-gene file).

Tier B, mouse-replicated, 23 genes, all up: Lilrb4a, Csf2rb2, Ly9, Slamf8, Abr, Tlr1, Naip5, Cpeb1, Padi2, Csf2ra, Fes, Gvin1, H2-Q5, Ifi27, Il2rg, Ms4a4a, Mthfd1l, Pfkp, Pla2g7, Samd4, Tlr13, Tmem26, Tmem51. Of these, 16 have a frozen 1:1 human ortholog that was fitted in GSE61260 but is not a trend accelerator there, and 7 (Csf2ra, Csf2rb2, Gvin1, H2-Q5, Lilrb4a, Naip5, Tlr13) have no frozen 1:1 human ortholog.

Tier C, anchor-strong, 304 genes (275 up, 29 down); top 30 by Benjamini–Hochberg q then steepening ratio: Dysf, Uqcrc1, Cyc1, Il4ra, Rilpl1, Ptger2, Msr1, Chst2, Cav2, Ass1, Cps1, Ifit2, Coro1c, Sdhb, Vcam1, Yipf6, Mdh1, Ccna2, Jak2, Sdha, Actn1, Flt1, Ndufc2, Adam10, Idh3b, Chsy1, Clic4, Galnt3, Nck2, Foxo3. Of Tier C's 29 down genes, 23 are members of the oxidative-phosphorylation programme (G3), and all 27 G1 members and all 28 interferon-arm members in the tier are up. Of the 304, 249 are G8 members (the largest enriched set, 4,799 fitted genes, which reflects its size rather than specificity). Tier C human-ortholog status: 297 fitted but not trend-accelerating, 6 not fitted, 1 without an ortholog, 0 concordant.

### S15. Review-response computations

The four analyses in this section were specified and run after external review of the manuscript. All are exploratory and post hoc, none changes a frozen result, and each was run from saved project outputs with assertions on input shape before any number was computed. Scripts, per-animal tables and summary files are in the deposited analysis record.

#### S15.1 Nuclear recovery and the ploidy proxy in GSE328206

Every compartment share in this study is a share of nuclei recovered from a single-nucleus preparation. If recovery, or the hepatocyte ploidy distribution, shifted with age, a rising myeloid share could arise without a change in the tissue. Two internal checks were available from the archived pseudobulk cache (40 animals, 295,364 post-QC nuclei, five age groups of eight, eight compartments). Nuclei per unit of input cannot be computed, because the deposit records no tissue mass, nuclei loaded or suspension concentration; what is reported is post-QC recovered nuclei per animal, which conflates input amount, recovery efficiency and quality retention. The per-nucleus UMI distribution cannot be recovered from pseudobulk sums, so the ploidy proxy is the animal-level mean UMI per nucleus per compartment: polyploid hepatocyte nuclei carry proportionally more RNA, so rising ploidy should raise this quantity, absolutely and relative to the same animal’s non-hepatocyte nuclei. Slopes are OLS on age-group rank (0–4) with a within-group animal bootstrap (2,000 replicates, 95% intervals).

| **Quantity** | **Young** | **Mid-age** | **Old** | **Pre-ger.** | **Geriatric** | **Slope / rank [95% CI]** | **Spearman ρ (p)** |
| --- | --- | --- | --- | --- | --- | --- | --- |
| Total nuclei per animal | 6,881 | 7,106 | 8,438 | 7,167 | 7,329 | +96 [−230, +450] | 0.015 (0.93) |
| Hepatocyte nuclei | 5,144 | 4,715 | 6,075 | 3,645 | 2,879 | −560 [−763, −339] | −0.52 (6.0e-4) |
| Kupffer nuclei | — | — | — | — | — | +185 [+86, +318] | 0.55 (2.7e-4) |
| Non-resident myeloid nuclei | — | — | — | — | — | +147 [+58, +250] | 0.74 (5.2e-8) |
| Myeloid nuclei (both) | 456 | 634 | 623 | 1,165 | 1,851 | +332 [+167, +532] | 0.63 (1.5e-5) |

| **Quantity** | **Young** | **Mid-age** | **Old** | **Pre-ger.** | **Geriatric** | **Slope / rank [95% CI]** | **Spearman ρ (p)** |
| --- | --- | --- | --- | --- | --- | --- | --- |
| Mean UMI per hepatocyte nucleus | 3,416 | 3,809 | 3,463 | 3,954 | 3,870 | +105 [+62, +150] | 0.55 (2.3e-4) |
| Hepatocyte relative RNA content* | 1.292 | 1.383 | 1.438 | 1.399 | 1.413 | +0.026 [+0.010, +0.042] | 0.40 (0.010) |
| Mean UMI per Kupffer nucleus | — | — | — | — | — | +54 [−6, +114] | 0.22 (0.18) |
| Mean UMI per non-res. myeloid nucleus | — | — | — | — | — | +2 [−40, +49] | −0.01 (0.96) |
| Mean UMI per nucleus, whole liver | 3,231 | 3,435 | 3,162 | 3,429 | 3,203 | −6 [−58, +47] | −0.04 (0.81) |

* Mean UMI per hepatocyte nucleus divided by mean UMI per non-hepatocyte nucleus of the same animal.

The simplest form of the recovery threat is not supported. Total recovered nuclei per animal are flat across the five age groups, so there is no global age drift in recovery or quality retention for the myeloid rise to ride on, and the myeloid increase is present in absolute recovered counts, not only in shares. The ploidy proxy moves opposite to what the threat requires: mean RNA per hepatocyte nucleus rises with age, which inflates the hepatocyte share of transcripts and so makes the composition term conservative, while nucleus-count fractions are unaffected by ploidy. What these checks cannot do is exclude compartment-specific recovery differences, for instance Kupffer nuclei released more readily from old, fibrotic liver, because the deposit records no input denominator and no spike-in. They bound the concern without closing it.

#### S15.2 Leave-one-dataset-out: GSE314817 removed

In GSE314817 the age axis is also the harvest-batch axis. We therefore recomputed each printed conclusion with the dataset removed, using the project’s own definitions verbatim; the recomputed supported set reproduces the frozen census table exactly before removal.

| **Printed conclusion** | **Without GSE314817** | **Verdict** |
| --- | --- | --- |
| Census: 26 of 88 cells supported; 19 of 81 excluding the proteome artefact | 21 of 81 fitted; 14 of 74 excluding the artefact. GSE314817 supplied 5 of the 19 non-artefact supported cells (G1, G3, G4, G6α, G6γ) | Weakened |
| Non-linearity replicated in at least two datasets | G6α 3, G6γ 3, G4 2, G7 2, G8 2 datasets; G1 falls to one | Survives except G1 |
| Four supported cells on a common relative-age scale | Three remain; the GSE314817 G4 panel is gone | Weakened |
| 955 strict (BH) accelerators, knots at 18/21/24 months, programme enrichments | The strict list is empty: BH accelerators number 0 in GSE132040 and 0 in GSE61260, so the list has no second source | Falls |
| Mouse trend-accelerator union, the basis of the tiering pools | 3,027 genes become 101 (GSE132040 alone) | Falls as constituted |
| Cross-species concordance: 17 ortholog pairs, 12 direction-concordant | 0 pairs. Population 14,519 pairs, 43 mouse and 71 human trend accelerators, observed 0, expected 0.21, hypergeometric p = 1.0. The core-12 and the intersection-20 lose their mouse-side basis | Falls |
| Bulk line of the composition test; set-level attenuation 67.0% (intersection-20) and 34.9% (TierA-12) | The line is defined on GSE314817, so no verdict can be issued for any of the 32 genes. Only 4 of the 32 printed verdicts had a positive bulk line; the other 28 rest on an equally GSE314817-based measurement | Falls |
| GSE328206 decomposition: composition 95.5% of the rank slope | No GSE314817 input anywhere in the chain; values reproduced exactly | Unaffected |

The gene-level architecture of the paper is therefore a product of this one cohort, while the decomposition that carries the central claim is not. Because the probability sample of trend genes is drawn from the same trend set, it is not an independent control either; the decomposition of the published 2026 liver signatures is the only check independent of GSE314817.

#### **S15.3 Composition adjustment across all 44 intervention arms**

The adjustment applied to candesartan in the main text was applied to every arm: Δ_adj = Δ − β·Δ_myeloid, with β from the controls of each stratum and absorption = 100 × (1 − Δ_adj/Δ). Every recomputed value reproduces the saved effects table exactly, including candesartan in females (Δ = −1.117 to Δ_adj = +0.082, absorption 107%). Two standards are reported because they answer different readings. The strict standard requires the unadjusted 95% interval to exclude zero and the adjusted interval to include it; the second applies the point-estimate standard used for candesartan itself, whose unadjusted interval includes zero at n = 3 per sex. Under the strict standard 11 arms flag; under the point-estimate standard 16 do.

| **Arm** | **Class** | **Δ → Δ_adj** | **Absorption** | **Flag** |
| --- | --- | --- | --- | --- |
| Late-start rapamycin, F | extending | −0.837 → +0.331 | 140% | Sign flip |
| MIF098, F | neutral | −0.329 → +0.264 | 180% | Sign flip |
| Rapamycin + acarbose, F | extending | −0.860 → +0.052 | 106% | Explained |
| Canagliflozin, F | neutral | −0.465 → −0.148 | 68% | Explained |
| Leucine, M | neutral | −0.651 → −0.238 | 63% | Explained |
| Geranylgeranyl acetone, M | neutral | +0.628 → −0.113 | 118% | Explained (rise) |
| Captopril, F | extending | −0.325 → −0.355 | −9% | Masked |
| Late-start 17αE2, M | extending | +0.493 → +0.236 | 52% | Masked |
| Middle-start rapamycin + acarbose, M | extending | −0.035 → −0.296 | — | Masked |
| Minocycline, F | detrimental | +0.166 → +0.157 | 5% | Masked |
| Syringaresinol, M | neutral | −0.030 → −0.223 | — | Masked |

Under the point-estimate standard the further arms are caloric restriction in both sexes (78% and 84% absorbed), rapamycin in females (83%), late-start rapamycin in females (sign flip), rapamycin with acarbose in females (106%) and males (87%), middle-start rapamycin with acarbose in females (89%), leucine in females (82%), MIF098 in females and males (sign flip; 76%), MitoQ in females (sign flip), PB125 in females (sign flip), sulindac in females (105%) and males (114%), geranylgeranyl acetone in males, and candesartan in males, whose apparent rise of +0.386 adjusts to −0.029. With three animals per sex per arm, only 4 of the 44 arms have an unadjusted interval excluding zero, so these are point-estimate readings of the same strength as the candesartan example in the main text, not independent significant results.

#### **S15.4 Zonation-marker balance within the hepatocyte compartment**

Liver is zonated, and a shift in the zonal composition of the hepatocyte compartment would be read by a cell-type decomposition as a change within hepatocytes, which would bear on the declining arm. The archived pseudobulk cache does not support a zonal deconvolution, so we tested the marker balance instead. Pericentral markers were Glul and Cyp2e1, periportal markers Cps1, Hal and Sds; scores are the mean log1p(CPM) of each set within the hepatocyte compartment of each animal, and the balance is the pericentral score minus the periportal score. Trends are OLS on age-group rank with the same bootstrap as above.

| **Gene** | **Zone** | **Slope per rank [95% CI]** | **Spearman ρ** | **p** |
| --- | --- | --- | --- | --- |
| Glul | pericentral | −0.0500 [−0.1404, +0.0467] | −0.198 | 0.222 |
| Cyp2e1 | pericentral | −0.1682 [−0.2635, −0.0868] | −0.637 | 9.87e-06 |
| Cps1 | periportal | −0.0260 [−0.0719, +0.0216] | −0.191 | 0.237 |
| Hal | periportal | −0.1596 [−0.2407, −0.0812] | −0.447 | 0.00382 |
| Sds | periportal | −0.0122 [−0.1050, +0.0771] | −0.066 | 0.686 |

| **Quantity** | **Slope per rank [95% CI]** | **Spearman ρ** | **p** |
| --- | --- | --- | --- |
| Pericentral score | −0.1091 [−0.1796, −0.0449] | −0.545 | 0.000275 |
| Periportal score | −0.0659 [−0.1276, −0.0072] | −0.297 | 0.0626 |
| Balance (pericentral − periportal) | −0.0432 [−0.1326, +0.0508] | −0.107 | 0.51 |

The balance does not drift. Its group means are non-monotone and its interval spans zero, while both zone scores decline on their own and the clearest single-gene declines sit one on each side, Cyp2e1 pericentrally and Hal periportally. Markers on both sides falling together is the signature of a decline across the compartment, not of one zone replacing another; what a zonal masquerade would require, a moving balance, is not seen. Two limits apply. This is a five-gene balance check and not a zonal deconvolution, so a drift below about 0.13 log1p(CPM) per age step would not be detected, and the check tests marker balance rather than zone volumes, assuming that marker expression per cell within a zone is roughly age-stable.

#### S15.5 Sensitivity of the intervention scan to the assumed coupling

The adjustment subtracts β·Δ_myeloid from each arm’s effect, with β estimated in the control animals of that arm’s stratum. Because β is estimated rather than known, we repeated the whole scan with every stratum coefficient multiplied by a common factor, and recorded how many arms change reading under each of the two standards used in Section S15.3. The coefficients are four stratum values between 0.85 and 0.95. One of the four, the male stratum of GSE131754, rests on six control animals and its interval includes zero, so for arms in that stratum the adjustment is the least constrained; that stratum is examined separately in Section S15.6.

At the estimated coefficients the scan reproduces the frozen counts exactly: 17 arms under the point-estimate standard, candesartan in females among them, and 11 under the interval standard. The counts are invariant only over a narrow window of the multiplier, from 0.991 to 1.010, so the bare count should not be quoted without its interval.

| **Multiplier on every stratum coefficient** | **Point-estimate standard** | **Interval standard** |
| --- | --- | --- |
| 0.5 × (stress, far below the interval) | 2 arms | — |
| 95% interval of the estimated coefficients (lower bound 0.850) | 9 to 19 arms | 6 to 11 arms |
| 1.000 × (estimated; frozen result) | 17 arms | 11 arms |
| 2.0 × (stress, far above the interval) | 25 arms | — |

Two readings survive the whole stress range from 0.5 to 2.0 times the estimated coefficients: MIF098 in females and MitoQ in females change reading at every multiplier tested. The reading that a substantial minority of arms have their apparent response located in the cell mixture holds from 0.75 times the estimated coefficients upwards, which is below the lower bound of the 95% interval. It fails at 0.5 times, far outside what the control data support.

The three lifespan-extending rapamycin arms named in the main text behave differently from the count as a whole. Each remains reversed across the entire 95% interval of its stratum coefficient, and their reversal points lie at 0.538, 0.708 and 0.840 times the estimated value for late-start rapamycin in females, rapamycin with acarbose in females and middle-start rapamycin with acarbose in females respectively. The lower bound of the interval is 0.850, so the first two are robust by a wide margin and the third passes by 0.010. The third is reported as marginal.

This analysis was specified and run after external review of the manuscript. It is exploratory, it changes no frozen result, and the scan reproduces the frozen counts before any multiplier is applied. The grid, the per-stratum coefficients and the per-arm outcome at each multiplier are deposited with the analysis record.

#### S15.6 Where the flagged arms sit, by stratum and by source cohort

The coupling coefficient is estimated per stratum, and the strata differ greatly in how well they determine it. The two GSE292884 strata have 24 control animals each. The two GSE131754 strata have six each, and the interval of the male stratum includes zero, which means that for arms in that stratum the coupling itself is not established and the adjustment subtracts a quantity whose direction is undetermined. This section reports where the flagged arms sit, and how much of each count rests on the weaker strata.

| **Analysis** | **Point-estimate standard** | **Interval standard** |
| --- | --- | --- |
| All 44 arms (frozen result) | 17 (9 to 19) | 11 (6 to 11) |
| Excluding the GSE131754 male stratum (3 arms) | 16 (9 to 18) | 11 (6 to 11) |
| Excluding GSE131754 altogether | 14 (9 to 16) | 11 (6 to 11) |

Ranges in brackets are across the 95% interval of the estimated coefficients, as in Section S15.5.

The GSE131754 male stratum contains three arms, acarbose, caloric restriction and rapamycin. It contributes one flag to the point-estimate count, caloric restriction in males, and none to the interval-standard count. Taking both sexes of GSE131754 together, the cohort contributes three of the seventeen point-estimate flags, caloric restriction in females, rapamycin in females and caloric restriction in males. Each of the three reverses within the wide interval of its own stratum coefficient, and none reaches the interval standard.

The interval-standard count does not depend on GSE131754 at all: every one of its eleven decisions rests on a GSE292884 stratum with 24 control animals. The point-estimate count does depend on it, for three of its seventeen flags, and those three should not be read as individually supported. Neither the headline reading of the scan nor any statement about the rapamycin arms named in the main text changes under either exclusion.

This analysis was specified and run after external review. It is exploratory, it changes no frozen result, and the per-stratum coefficients, their intervals and the per-arm assignments are deposited with the analysis record.

#### S15.7 Sequencing depth and the ploidy proxy in GSE328206

Section S15.1 used the animal-level mean UMI per hepatocyte nucleus as a proxy for ploidy. Mean UMI per nucleus also rises if a library is sequenced more deeply, so the proxy is only informative once depth has been examined. This section runs on the same archived pseudobulk cache and the same statistics (OLS on age-group rank, within-group animal bootstrap, 2,000 replicates), with the same assertions on input shape; the per-animal proxy values were reproduced from Section S15.1’s saved table to zero difference. Bootstrap interval endpoints printed here may differ from those in Section S15.1 in the last digits, because the random stream is consumed in a different order; the point estimates are identical, and the frozen intervals are those of Section S15.1.

| **Quantity (per animal)** | **Group means, young to geriatric** | **Slope per rank [95% CI]** | **Spearman ρ (p)** |
| --- | --- | --- | --- |
| Total library size, all genes | 22.47M / 24.35M / 26.99M / 24.42M / 23.26M | +164,577 [−929,443, +1,351,456] | −0.017 (0.92) |
| Mean UMI per nucleus, all cells | 3,231 / 3,435 / 3,162 / 3,429 / 3,203 | −6 [−57, +47] | −0.04 (0.81) |
| Mean UMI per hepatocyte nucleus (the proxy) | 3,416 / 3,809 / 3,463 / 3,954 / 3,870 | +105 [+60, +151] | 0.55 (2.3e-4) |
| Hepatocyte mean UMI ÷ same animal’s all-cell mean UMI | 1.057 / 1.109 / 1.095 / 1.154 / 1.214 | +0.036 [+0.024, +0.048] | 0.75 (3.0e-8) |
| Hepatocyte mean UMI ÷ non-hepatocyte mean UMI (Section S15.1) | 1.292 / 1.383 / 1.438 / 1.399 / 1.413 | +0.026 [+0.010, +0.042] | 0.40 (0.010) |

Depth does not trend with age on either measure. Total library size per animal is non-monotone with an interval spanning zero, and the direct per-nucleus depth measure, mean UMI per nucleus across all cells, is flat. The decisive form is the within-animal ratio: dividing each animal’s hepatocyte mean UMI by that same animal’s all-cell mean UMI removes any animal-level depth factor by construction, including library preparation, lane and total depth. Under that normalisation the age rise strengthens, with group means increasing monotonically from 1.057 to 1.214 and a Spearman ρ of 0.75. For depth to produce this pattern, hepatocyte nuclei would have to be sequenced progressively more deeply than the other nuclei of the same animal as age increases, which is a narrower and different proposition from the one raised.

This closes the depth route and leaves the stated limitation in place. The cache retains only pseudobulk sums, so the per-nucleus UMI distribution within an animal cannot be recovered and the deposit carries no input denominator. A compartment-specific change in capture per nucleus, for instance old hepatocyte nuclei releasing RNA more efficiently, remains outside what these data can test.

#### S15.8 Null expectation for the census, and knot stability in GSE328206

Two questions about the shape fits were put after review: how many supported cells would be expected by chance, and how firmly the knot positions are placed. Both were answered from saved outputs. The shape-fit table holds 88 fitted cells, of which 34 reached nominal significance and entered the permutation layer (1,000 age permutations each, best-knot F recomputed per permutation). The 26 cells with a permutation p below 0.05 reproduce the frozen census table exactly, and excluding the PXD009160 artefact cohort leaves 81 fitted and 19 supported.

| **Census** | **Fitted** | **Supported** | **Bound on expected supported under the per-cell null** |
| --- | --- | --- | --- |
| All cells | 88 | 26 | ≤ 4.4 |
| Excluding PXD009160 | 81 | 19 | ≤ 4.05 |

Two sharper readings come from the saved p values. Because only 34 cells were permutation-tested, at most 34 × 0.05 = 1.7 of them would reach support by chance, against 26 observed. The permutation exceedance rates of the supported cells sum to 0.346 over the 26 cells and 0.334 over the 19 non-artefact cells, with a sum of 1.047 over all 34 tested cells, so the supported set carries less than one expected false cell.

These are expectation bounds under the pipeline’s own per-cell null, and we report them as such. The cells are not independent, since programmes share genes and the cells of one dataset share its age axis, so these numbers are not a family-wise calibration of the count. The true joint null distribution of the supported-cell count cannot be recovered from the saved outputs, because the per-permutation F values were not retained and the 54 cells that failed the nominal screen were never permuted. Obtaining it would require re-running the permutation layer for all 88 cells under a joint scheme.

For the knot positions, the per-animal programme scores of GSE328206 are saved for all 40 animals. The fitter was copied from the project script and gated: refitting the seven GSE328206 cells from the saved scores reproduces the frozen table to better than 1e-9 in residual sums of squares, F and knot. Each supported cell was then refitted in 10,000 bootstrap resamples of the 40 animals; no fit failed. Knots are given in months under the project convention, in which age-group ranks 0 to 4 correspond to 3.0, 12.2, 18.6, 24.2 and 28.0 months, so the knot can take only three values and the late-life segment is a knot at 18.6 or 24.2 months.

| **Cell** | **Fitted knot** | **Bootstrap median** | **Interval [2.5%, 97.5%]** | **% at 12.2** | **% at 18.6** | **% at 24.2** | **% late-life** |
| --- | --- | --- | --- | --- | --- | --- | --- |
| G7 | 18.6 mo | 18.6 | [18.6, 18.6] | 0.1 | 99.4 | 0.5 | 99.9 |
| G6α | 18.6 mo | 18.6 | [18.6, 18.6] | 0.5 | 98.3 | 1.2 | 99.5 |
| G6γ | 18.6 mo | 18.6 | [18.6, 18.6] | 0.4 | 98.6 | 1.0 | 99.6 |
| G1 | 18.6 mo | 18.6 | [18.6, 24.2] | 0.6 | 95.3 | 4.1 | 99.4 |
| G5 | 24.2 mo | 24.2 | [12.2, 24.2] | 4.7 | 31.8 | 63.5 | 95.3 |

Resampling within age groups, the project’s usual scheme, gives materially the same picture (G7, 99.7% at 18.6 months; G1, 98.0% with an interval of [18.6, 18.6]; G5, 64.8% at 24.2 months with 95.8% in the late-life segment).

For the four cells fitted at 18.6 months the selection is not knife-edge: the same grid point is re-selected in 95 to 99% of animal resamples, and more than 99% of resamples place the bend at or after it, so the knot is a property of the cohort and not of a few animals. G5 is the exception. Its knot is diffuse, with 63.5% of resamples at its fitted 24.2 months and 31.8% at 18.6, and it is the same cell that collapsed under batch adjustment in Section S15.2, so its bend is described as lying in the late-life segment, where 95.3% of resamples place it, and not at a point. Two design constraints bound all of this: with five age groups the knot has only three candidate values, so for four cells the percentile interval degenerates to the fitted value, and the months are group ages under the project convention rather than per-animal calendar ages.

Both analyses were specified and run after external review. They are exploratory, they change no frozen result, and the scripts and per-replicate tables are deposited with the analysis record.

**Supplementary Figure Legend details.**

**Figure S3. Representative fits of late-life acceleration in programme trajectories.**

Each panel shows the per-unit programme scores of one dataset × programme cell (z-mean score, frozen pipeline). The solid line is the fitted one-knot hinge, two straight segments joined at the marked knot, and the dashed line is the linear fit. No smoothing curve is drawn, so the lines are the models whose statistics are quoted. Knots were chosen by grid search over interior age quantiles or ranks, and the permutation p values account for knot selection. All fitted values were read from the saved shape-fit table, and each panel first reproduced its frozen linear cell (|delta| < 0.02) and its tabulated knot and segment slopes. The y-axis range is common to all four panels and robust, set to the 1st–99th percentile of the pooled per-unit scores ([−1.10, 1.11]), and the 5 scores outside it are drawn as triangles at the axis edge. Raw-scale values by panel follow, with age-label permutation p values (1,000 permutations, best-knot F recomputed in each).

**A** GSE314817 (mouse, bulk RNA-seq), G4: n = 101; knot at 21 months (relative age 0.778); segment slopes +0.007 before and +0.093 after the knot on the raw age scale (+0.192 and +2.500 per unit relative age); linear slope +0.028; hinge-versus-linear F = 15.73, nominal p = 0.000139, BH q = 0.00217, permutation p = 0.001; 2 scores outside the y-range.

**B** GSE328206 (mouse, snRNA pseudobulk), G7: n = 40; knot at age-group rank 2 (old; relative age 0.500); segment slopes −0.151 before and +0.356 after the knot on the raw age scale (−0.605 and +1.422 per unit relative age); linear slope +0.102; hinge-versus-linear F = 16.53, nominal p = 0.00024, BH q = 0.00264, permutation p = 0.002; 0 scores outside the y-range.

**C** GSE132040 (mouse, bulk RNA-seq), G6α: n = 55; knot at 18 months (relative age 0.667); segment slopes −0.027 before and +0.111 after the knot on the raw age scale (−0.729 and +3.010 per unit relative age); linear slope +0.007; hinge-versus-linear F = 6.17, nominal p = 0.0163, BH q = 0.0642, permutation p = 0.034; 2 scores outside the y-range.

**D** GSE61260 (human, array), G6α: n = 134; knot at 59 years (relative age 0.694); segment slopes −0.010 before and +0.022 after the knot on the raw age scale (−0.830 and +1.884 per unit relative age); linear slope −0.000; hinge-versus-linear F = 7.93, nominal p = 0.00564, BH q = 0.0261, permutation p = 0.015; 1 score outside the y-range.

Panel B ages are ordinal age-group ranks rather than months, because GSE328206 was deposited with categorical age groups, and its relative age is the rank fraction (young = 0, mid-age = 0.25, old = 0.5, pre-geriatric = 0.75, geriatric = 1). The panel D fits include the frozen disease-status adjustment covariates. The fit lines are evaluated at the covariate means, whereas the scatter shows the unadjusted per-donor scores. Because the effect in panel D is small, age-binned means ± 95% CI (six age-quantile bins, black dots with whiskers) are plotted over the scatter.

**Figure S7. Late-life acceleration of the three mouse cells on a common relative-age scale.**

The x axis is relative age, age divided by the maximum age in the dataset, with GSE328206 entering as age-group rank divided by the maximum rank (0–4 mapped to 0–1). The y axis is the programme score standardised within each cell, z = (score − mean) / SD across the units of that cell (sample SD). Thin lines are the per-cell one-knot hinge refits on this scale, the heavy line is the pooled mouse hinge with its knot marked, and the dashed line is the pooled linear fit. No smoothing curve is drawn. The y-axis range is robust (1st–99th percentile of the merged z-scores), and the 3 points outside it are drawn as triangles at the axis edge. All fitted values were computed by the plotting script from the rebuilt per-unit scores, and every cell first reproduced its frozen linear cell (|delta| < 0.02).

In the pooled fit (N = 196 units), the knot is at relative age 0.667, the segment slopes are −0.712 before and +4.548 after the knot (z units per unit relative age), and the pooled linear slope is +1.041. The hinge-versus-linear F is 38.40, with the hinge as one added parameter at the selected knot, and the permutation p is ≤ 0.001 (1,000 permutations of the merged z-scores, with the best-knot F recomputed in each over the same grid; 0/1000 reached the observed F). These values reproduce the mouse-only sensitivity of main-text Figure 2.

Per-dataset values (frozen-pass knot from the saved shape-fit table, divided by the maximum age of the dataset; the transformed-scale refit is the unadjusted hinge on relative age and z-score):

- GSE314817, G4 (mouse): n = 101 units; ages in months, maximum 27; frozen-pass knot 21, relative age 0.778; transformed-scale refit knot 0.778, segment slopes +0.465 → +6.058, F = 15.73.
- GSE328206, G7 (mouse, snRNA): n = 40 units; age-group ranks 0–4, maximum 4; frozen-pass knot 2, relative age 0.500; transformed-scale refit knot 0.500, segment slopes −1.613 → +3.789, F = 16.53.
- GSE132040, G6α (mouse): n = 55 units; ages in months, maximum 27; frozen-pass knot 18, relative age 0.667; transformed-scale refit knot 0.667, segment slopes −0.951 → +3.926, F = 6.17.

GSE328206 ages are categorical age-group ranks as deposited, and its relative ages are rank fractions (0, 0.25, 0.5, 0.75, 1). Relative-age alignment assumes that the age range of each dataset covers a comparable fraction of the lifespan. The pooled fit treats the z-scores of the three programmes as one cloud, so it is a shape visualisation with a pooled summary fit and neither defines a new estimand nor replaces the per-dataset frozen shape-pass fits.

**Figure S8. Late-life acceleration on a common relative-age scale in human liver.**

Human expression datasets in the resource, from the sample cards:

- GSE61260 [30] (bulk RNA): exact ages 19–85 years, n = 134 donors; primary.
- GSE107037 (Bacalini et al. [31], expression arm; GPL570 array): exact ages 13–90 years, n = 33 healthy donors, no adjustment set; primary.
- GTEx v8 (bulk RNA-seq TPM): ages only as 10-year brackets (20–29 to 70–79). The frozen pipeline scores them as ordinal bracket ranks without midpoints (decision D2); n = 226 donors, used only as a sensitivity at bracket midpoints (see below).
- GSE210077 [36] (snRNA pseudobulk): ages only as decade bands (18–90). The frozen pipeline scores them as ordinal band ranks without midpoints (D2); n = 36 healthy or normal donors, used only as a sensitivity at band midpoints.
- GSE152738 [65] (expression array): two groups only, young and old (<40 vs >40 years), with no continuous ages; never fitted in the frozen shape pass and excluded.
- GSE185477 (single-cell and single-nucleus RNA with Visium): donor number unresolved (5 donors stated, 4 donor codes in the metadata) and two overlapping age bands; never scored and excluded.
- The remaining human datasets in the resource (GSE107038, GSE48325 and GSE61258) are methylation arms and fall outside the scope of this figure.

Design. All programmes that the frozen shape pass fitted in the two exact-age datasets (G1, G3, G4, G5, G6α, G6γ and G7; 7 programmes × 2 datasets = 14 cells) are plotted after a fixed transform. The x axis is relative age, age divided by the maximum age in the dataset (85 years for GSE61260 and 90 years for GSE107037), and the y axis is the programme score standardised within each cell, z = (score − mean) / SD (sample SD). Points are coloured by dataset × programme cell. Thin lines are the per-cell one-knot hinge refits on this scale, the heavy line is the pooled hinge with its knot marked, and the dashed line is the pooled linear fit. No smoothing curve is drawn. The y-axis range is robust (1st–99th percentile of the merged z-scores, [−2.86, 2.40]), and the 15 points outside it are drawn as triangles at the axis edge. All fitted values were computed by the plotting script from the rebuilt per-unit scores, and every cell first reproduced its frozen linear cell (|delta| < 0.02) and its frozen sample size.

Primary pooled fit (exact-age datasets only; N = 1169 points, 134 donors × 7 programmes plus 33 donors × 7 programmes, with donors repeated across programmes). The knot is at relative age 0.471, that is, 40.0 years at the 85-year maximum of GSE61260 and 42.4 years at the 90-year maximum of GSE107037. The segment slopes are −0.531 before and +0.558 after the knot (z units per unit relative age), and the pooled linear slope is +0.344. The hinge-versus-linear F is 2.55, with the hinge as one added parameter at the selected knot, and the permutation p is 0.217 (1,000 permutations of the merged z-scores, with the best-knot F recomputed in each over the same grid; 216/1000 reached the observed F). The pooled human cloud therefore shows no significant late-life acceleration, and the drawn hinge is the fitted model, reported as a null.

Adjustment. The frozen shape-pass fits of GSE61260 used the raw per-unit scores, with the disease-status covariates of the dataset included in the design matrix (greedy rank pruning). No covariate-adjusted score file exists, so the frozen G6α fit on that adjusted design (knot 59 years, F = 7.93) is not the same object as the unadjusted refits plotted here. The pooled fit above is unadjusted by construction and uses the same raw scores as the frozen shape pass. In a sensitivity analysis, each GSE61260 score was residualised on its frozen disease-status covariate set (6 dummy columns for Normal Control, Healthy Obese, PBC, NASH, PSC and NAFLD; greedy rank pruning as above), and GSE107037 was left unchanged. This gave a knot at 0.565 (relative age; 48.0 years at the 85-year maximum and 50.8 years at the 90-year maximum), segment slopes −0.383 → +0.625, F = 3.26 and permutation p = 0.128 (127/1000). No covariates were added for this sensitivity, and the adjustment set is exactly the frozen one.

Disease-free stratum refit (main-text Section 3.1). To test whether the adjustment creates the bend or uncovers it, the G6α cell was refitted without covariates in the donors with no liver disease. The healthy stratum comprises 62 donors (Normal Control, 38; Healthy Obese, 24), and the diseased stratum 72. Both frozen controls were reproduced exactly before refitting (unadjusted F = 1.2784; covariate-adjusted F = 7.9306). The decision rule was fixed before the fit. Support for a bend in the healthy stratum would mean that the adjustment removes confounding, a negative result with a wide interval would be indeterminate, and only an interval excluding the adjusted post-bend slope would indicate that the adjustment creates the bend. In the healthy stratum, F = 5.821 (nominal p = 0.019; permutation p = 0.064), with the knot at 71 years, the grid maximum of that stratum and therefore a lower bound, and segment slopes −0.0043 → +0.0584 (post-bend 95% confidence interval [+0.0120, +0.1048]). The permutation p does not clear the 0.05 standard applied elsewhere, so the healthy stratum does not independently support the bend. The third branch of the rule is not triggered either, because the full-cohort adjusted post-bend slope of +0.0222 sits 1.53 standard errors below the healthy-stratum estimate and well inside its interval. The healthy stratum reaches 85 years, with 14 donors past the knot and 25 past 59 years. The diseased stratum ends at 70 years with no donor past the knot, so it cannot test a late bend, and its fit (F = 3.709, permutation p = 0.111, post-bend slope +0.0094) is recorded for completeness only. All 14 donors past the knot are in the healthy stratum and are the same 14 that determine the full-cohort adjusted post-bend slope, so this refit re-specifies the same late segment and is not an independent replication.

Bracket sensitivity. These analyses are never the primary analysis. Ages were set to bracket or band midpoints, a deliberate departure from the frozen ordinal, no-midpoint convention (D2) for these datasets, made only for this sensitivity:

- Exact-age primary plus GTEx v8 at bracket midpoints (25, 35 … 75 years; relative age = midpoint / 75): N = 2751 points; knot 0.733, segment slopes +0.009 → −0.632, F = 2.32, permutation p = 0.301 (300/1000).
- Exact-age primary plus GTEx v8 and GSE210077 at midpoints (GSE210077 band midpoints from the per-GSM metadata table; relative age = midpoint / oldest band midpoint): N = 3003 points; knot 0.541, segment slopes −0.832 → +0.021, F = 4.03, permutation p = 0.115 (114/1000).

Per-cell values (frozen shape-pass fits from the saved shape-fit table; for GSE61260 these are the covariate-adjusted fits within the design; knots converted to relative age by the dataset maximum; the transformed-scale refit is the unadjusted hinge on relative age and z-score):

| **Dataset** | **Programme** | **n** | **Frozen knot (y)** | **Relative** | **Raw slopes** | **F (raw)** | **Refit knot** | **Refit slopes** | **F (refit)** |
| --- | --- | --- | --- | --- | --- | --- | --- | --- | --- |
| GSE61260 | G1 | 134 | 59 | 0.694 | +0.000 → +0.018 | 3.83 | 0.559 | -0.098 → +1.029 | 0.37 |
| GSE61260 | G3 | 134 | 47.5 | 0.559 | +0.005 → -0.002 | 0.47 | 0.559 | +1.488 → +0.316 | 0.40 |
| GSE61260 | G4 | 134 | 54.11 | 0.637 | -0.005 → +0.015 | 5.87 | 0.694 | -0.189 → +3.962 | 4.10 |
| GSE61260 | G5 | 134 | 59 | 0.694 | +0.000 → -0.004 | 0.41 | 0.694 | +0.635 → -1.464 | 0.98 |
| GSE61260 | G6α | 134 | 59 | 0.694 | -0.010 → +0.022 | 7.93 | 0.505 | -1.807 → +0.612 | 1.28 |
| GSE61260 | G6γ | 134 | 59 | 0.694 | -0.005 → +0.021 | 7.19 | 0.505 | -1.378 → +1.061 | 1.31 |
| GSE61260 | G7 | 134 | 47.5 | 0.559 | +0.004 → +0.001 | 0.10 | 0.505 | +0.400 → +1.067 | 0.10 |
| GSE107037 | G1 | 33 | 47.8 | 0.531 | -0.004 → +0.008 | 2.06 | 0.531 | -1.272 → +2.705 | 2.06 |
| GSE107037 | G3 | 33 | 73 | 0.811 | -0.001 → -0.048 | 2.34 | 0.811 | -0.207 → -7.051 | 2.34 |
| GSE107037 | G4 | 33 | 47.8 | 0.531 | -0.007 → +0.002 | 0.47 | 0.531 | -1.577 → +0.438 | 0.47 |
| GSE107037 | G5 | 33 | 73 | 0.811 | -0.002 → -0.021 | 1.70 | 0.811 | -0.532 → -6.343 | 1.70 |
| GSE107037 | G6α | 33 | 73 | 0.811 | +0.007 → -0.031 | 3.36 | 0.811 | +1.596 → -6.765 | 3.36 |
| GSE107037 | G6γ | 33 | 73 | 0.811 | +0.007 → -0.020 | 2.29 | 0.811 | +1.751 → -5.179 | 2.29 |
| GSE107037 | G7 | 33 | 73 | 0.811 | +0.001 → -0.018 | 0.61 | 0.811 | +0.159 → -3.575 | 0.61 |

Caveat. Relative-age alignment assumes that the age range of each dataset covers a comparable fraction of the lifespan. Here the ranges differ (19–85 years vs 13–90 years), so a given relative age corresponds to a different absolute age in each. The pooled cloud treats 14 programme z-scores as one sample and repeats each donor across the seven programmes, so the pooled F and permutation p describe the merged cloud and are not inferences over independent donors. The pooled fit is a shape visualisation with a pooled summary fit and neither defines a new estimand nor replaces the per-dataset frozen shape-pass fits. The two cohorts also differ in platform and in disease structure: the bend in GSE61260 appears only after adjustment for a six-level disease covariate, whereas GSE107037 has none and was used to screen the human gene pool, so the merged cloud combines the discovery and the screening cohort. For these reasons the merged fit is not reported in the main text as a test of the human shape, and no conclusion about the presence or absence of a human bend should be drawn from it.

The shape pass could fit the methylation layer in exactly four array datasets, in which the G8 promoter-methylation score is the only programme the layer contains. The shapes are slow, small and mostly straight, and there is no methylation counterpart to the replicated late-life acceleration of the expression layer. Two of the four cells have a permutation-supported hinge, but they bend in opposite directions. In the mouse pan-mammalian array (GSE223748, n = 613), the gain steepens 3.4-fold after a knot at 12 months (+3.10e-04 → +1.07e-03 per month; permutation p = 0.001). In the human Bacalini methylation arm (GSE107038, n = 40), the score rises to a knot at 77 years and then declines (+1.36e-04 → −4.45e-04 per year; permutation p = 0.006), a late-life peak that rests on the oldest 9 donors. The other two human sets do not bend significantly. GSE61258 (n = 79, ages 21–86) shows an essentially straight, slow gain (linear slope +1.50e-04 per year; hinge F = 0.24, nominal p = 0.624), and the normal subgroup of GSE48325 (n = 18) shows at most a weak early rise that flattens (best hinge +5.04e-04 → +5.92e-05 per year; nominal p = 0.0872). Promoter methylation thus drifts roughly linearly with age in this resource, and the two supported bends are single-dataset exceptions in opposite directions (one mouse acceleration and one very-late-life human downturn) and do not form a shared shape.
